# Reversible and covalent Bromo-dTAG heterodimerizers for chemical genetic exploration of induced proximity concepts

**DOI:** 10.64898/2026.12.22.776187

**Authors:** Ria Spallek, Matylda Izert-Nowakowska, Calum McLaughlin, Luciana S. Paradela, Simone Montagna, Adam L. Pinto, Francesco Berterame, Jin-Feng Zhao, Maria Rodriguez-Rios, Conner Craigon, Mark Dorward, Mark A. Nakasone, Andreas Holmqvist, Robert E. Arnold, Graham P. Marsh, Alba Gil-Rivas, Joel O. Cresser-Brown, Hannah J. Maple, Gary J. Tarver, Mark Field, Millie Sheridan, Adrian T. Saurin, Alessio Ciulli, Gopal Sapkota, Manu De Rycker, William Farnaby

## Abstract

Chemical induced proximity (CIP) is now an integral part of the chemical biology repertoire. When testing new CIP hypotheses, it is rarely clear at the outset which heterodimerizer design will productively recruit the proteins of interest, and this uncertainty stalls early proof-of-concept work. To address this, we generated a structurally diverse set of heterodimerizers targeting BromoTag, BromoCatch and dTAG recruitment tags, and profiled them head-to-head across a battery of biophysical and cellular assays. These compounds induce ternary complexes between tagged fusion proteins in mammalian cells and in the protozoan parasite *Leishmania donovani*, extending CIP to a system where genetic tools are limited. Many are also functionally active, driving targeted dephosphorylation of the transcription factor TFEB, with the extent of dephosphorylation and its phospho-site specificity depending on which phosphatase is recruited. Notably, using the BromoTag and BromoCatch tags interchangeably, we show that covalent recruitment of a single partner markedly enhances ternary complex formation in vitro and in cells. Guided by the combined dataset, we then nominated three compounds, named as BDPIC, BDPIC-Ar and BCPIC, to represent an essential toolkit and starting point for the community to test future CIP concepts.

## Introduction

Clinical validation of targeted protein degradation underlines the power of controlling the fate of a specific target protein via chemically induced proximity (CIP)^1, 2^. This has motivated considerable effort to define both the scope and the limitations of CIP^3, 4^. Work to date spans new proteasomal^5,6^ and lysosomal^7, 8^ degradation approaches, as well as control over diverse post-translational modifications such as deubiquitylation^9^, phosphorylation^10^, dephosphorylation^11^, acetylation^12^ and O-GlcNAcylation^13^. Transcriptional chemical inducers of proximity (TCIPs)^14^, Domain Alteration Chimeras (DALTACs)^15^ and Regulated Induced Proximity Chimeras (RIPTACs)^16^, have likewise emerged as strategies for controlling gene expression and protein activity in tumour cells.

The ever-widening spectrum of CIP concepts suggests few limitations to the creativity of researchers in this sphere. However, a lack of high-quality ligands for chosen effectors or target proteins can often be a limitation in establishing early proof-of-concept. To tackle this, several broadly applicable chemical genetic approaches have been developed, which combine the use of a genetically modified protein (or pair of proteins) with a small molecule that controls the proximity of the proteins of interest^17–21^. A commonly employed example is the use of the Rapamycin analogue AP21967, which selectively dimerises a non-natural mTOR FKBP12-rapamycin-binding (FRB) domain containing a T2098L mutation with the naturally occurring FKBP12 protein^17^. By engineering two proteins to be expressed in cells as FRB^T2098L^ and FKBP12 fusions, AP21967 can be used to produce dose and time-dependent dimerization. HaloTag, based on a bacterial dehalogenase, is an alternative tagging system, whereby a ligand for one target protein is functionalised with a chloroalkane moiety to enable irreversible covalent recruitment of any secondary proteins expressed as HaloTag fusions^22^. Whilst these systems are widely and successfully employed for many purposes, their architectures do not allow for ready manipulation of the thermodynamics, kinetics and geometry of binary and ternary protein engagement, and a wider menu of chemical genetics tools for CIP has more recently emerged^21^.

Heterobifunctional compounds, by contrast, offer simultaneous control over each of these parameters, as well as over cellular uptake. The breadth of available design variables, however, makes it difficult to know which combination of tags and probes to select at the outset of a project. BromoTag is an engineered protein tag, specifically a mutant of the second bromodomain of BRD4, for which a selective ligand was developed^20, 23, 24^. This has been used as a degron system whereby target proteins of interest can be expressed as BromoTag fusions. Under the control of a heterobifunctional molecule that recruits the BromoTag domain and the von Hippel-Lindau E3 ligase, BromoTag-target fusion protein degradation is induced in cells. Analogously, dTAG is an engineered protein tag based on an FKBP12 mutant, which is selectively recruitable by a specially designed ligand and has likewise been commonly employed as a degron tool^19^. Whilst initially designed as degron tools, they can also be used for recruiting tagged proteins for alternative fates in cells. The BromoTag-dTAG heterodimerizer molecule BDPIC^25, 26^, for example, can induce the proximity of the BromoTag and dTAG recruitment tags in cells. BDPIC was shown to be able to recruit the BromoTag-fused phosphatases PPP2Ca to dephosphorylate a dTAG-fused transcription factor EB (TFEB)^25^ and BromoTag fused phosphatase PPM1H to dephosphorylate dTAG fused SMAD3^26^. The specificity and affinity of the ligands, combined with the potential to tune thermodynamics and geometries of engagement, make this tagging strategy an attractive approach when exploring new CIP concepts. More recently, a covalent version of BromoTag, called BromoCatch^27^, has been developed that enables protein manipulation and visualisation in cells. BromoCatch thereby opens opportunities to combine reversible and irreversible recruitment tags when exploring CIP hypotheses.

Here, we define an essential toolkit of reversible and covalent BromoTag/Catch-dTAG heterodimerizers for the chemical biology community. Guided by our own and others’ experience of the design features that govern heterobifunctional molecule performance, we assembled a compound set varying the exit vector at each ligand, the mode of engagement (reversible vs. irreversible) and linker topology and rigidity. We profiled this set across a battery of in vitro and cellular assays in both mammalian and non-mammalian systems, allowing us to nominate a small number of tool molecules as a starting point for new CIP projects. We further illustrate their application to a specific biological endpoint: profiling multiple phosphatases for their capacity to dephosphorylate TFEB.

## Results

### Synthesis of a diverse hetero-bifunctional probe library targeting dTAG and BromoTag

The ability of a heterobifunctional molecule to enter cells, induce the formation of a stable and cooperative ternary complex, and consequently elicit the intended biological function, is dependent on its molecular structure. The choice of target and effector ligands, their respective exit vectors, and the composition and geometry of the connecting linker are all critical design considerations^28^. Furthermore, structural modifications can substantially influence physicochemical properties^29^, including solubility and permeability, as well as target selectivity^30^. However, structure-activity relationships (SARs) for heterobifunctional molecules are often complex and difficult to predict, necessitating multiple iterative design-make-test-analyse (DMTA) cycles to identify compounds that promote productive ternary complex formation for a given system. With these considerations in mind, we sought to generate a structurally diverse library of heterobifunctional probes that would allow the systematic exploration of CIP chemical space.

Harnessing the established dTAG and BromoTag degron systems, we selected well-characterised ligands for recruitment of the respective tagged proteins. For the dTAG system, we selected *ortho*-AP1867, which selectively engages FKBP12^F36V^ over FKBP12^WT^ when incorporated into heterobifunctional molecules^19^. For the BromoTag system, we employed (+)-Et-JQ1, which binds to Brd4BD2^L387A^, and has been previously functionalised to linkers through its carbonyl exit vector^20^. We initially designed and synthesised a focused library of dTAG-BromoTag heterobifunctional molecules employing the carbonyl exit vector of (+)-Et-JQ1, *ortho*-AP1867 and incorporating three principal classes of linkers: poylethylene glycol (PEG), alkyl and rigid linkers (Fig. 1). A series of PEG-based linkers of varying lengths (**1a**-**1e**) was designed to investigate the influence of linker length and accessible interprotein distances on ternary complex formation, which included the previously studied molecule BDPIC (**1c**) as a benchmark. Similarly, alkyl linkers of varying lengths (**1f**-**1i**) and rigid structural motifs (**1j**-**1m**) were incorporated to explore linker polarity/solvation properties and the impact of conformational restriction respectively. Given that heterobifunctional molecules typically occupy beyond-rule-of-five (bRO5) chemical space, we were also motivated to investigate the influence of hydrogen-bond donors (HBDs) on their properties. To this end, matched molecular pairs incorporating either amide or ester functionalities were prepared (**1a** vs **1b**, **1h** vs **1i**). The synthesis of the carbonyl exit vector series followed a general three-step strategy employing Boc-protected amino alcohol linkers: esterification to conjugate the linker to (+)-Et-JQ1, acid-mediated removal of the Boc protecting group, and subsequent amide coupling with *ortho*-AP1867 (Figure S1, top panel). Given the importance of exit vector selection in governing the SAR of heterobifunctional molecules, we next sought to exploit the *para*-chloro substituent of (+)-Et-JQ1 as an alternative exit vector, enabling linker attachment through the aryl ring. Functionalisation at this position has previously been exploited in the development of JQ1-based bifunctional molecules^31^ and molecular glues^32^. We envisaged that replacement of the *para*-chloro substituent with an azide would provide a versatile synthetic handle for the rapid incorporation of alkyne-functionalised linkers via copper-catalysed azide–alkyne cycloaddition (CuAAC). Accordingly, the *para*-chloro substituent of (+)-Et-JQ1 was readily converted to the corresponding aryl azide in three steps through (i) Buchwald-Hartwig amination with tert-butyl carbamate, (ii) Boc-deprotection and (iii) diazotization–azidation. The azide building block could be subsequently utilised in a two-step amidation-CuAAC sequence to quickly access the bifunctional probes without the need for any deprotection steps (Figure S1, lower panel). This modular synthetic strategy facilitated the expedient preparation of a focused library, incorporating PEG, alkyl and rigid linkers conjugated to *ortho*-AP1867 (**2a**-**2g**), enabling us to investigate the influence of BromoTag ligand exit vector on ternary complex formation.

**Figure 1.**
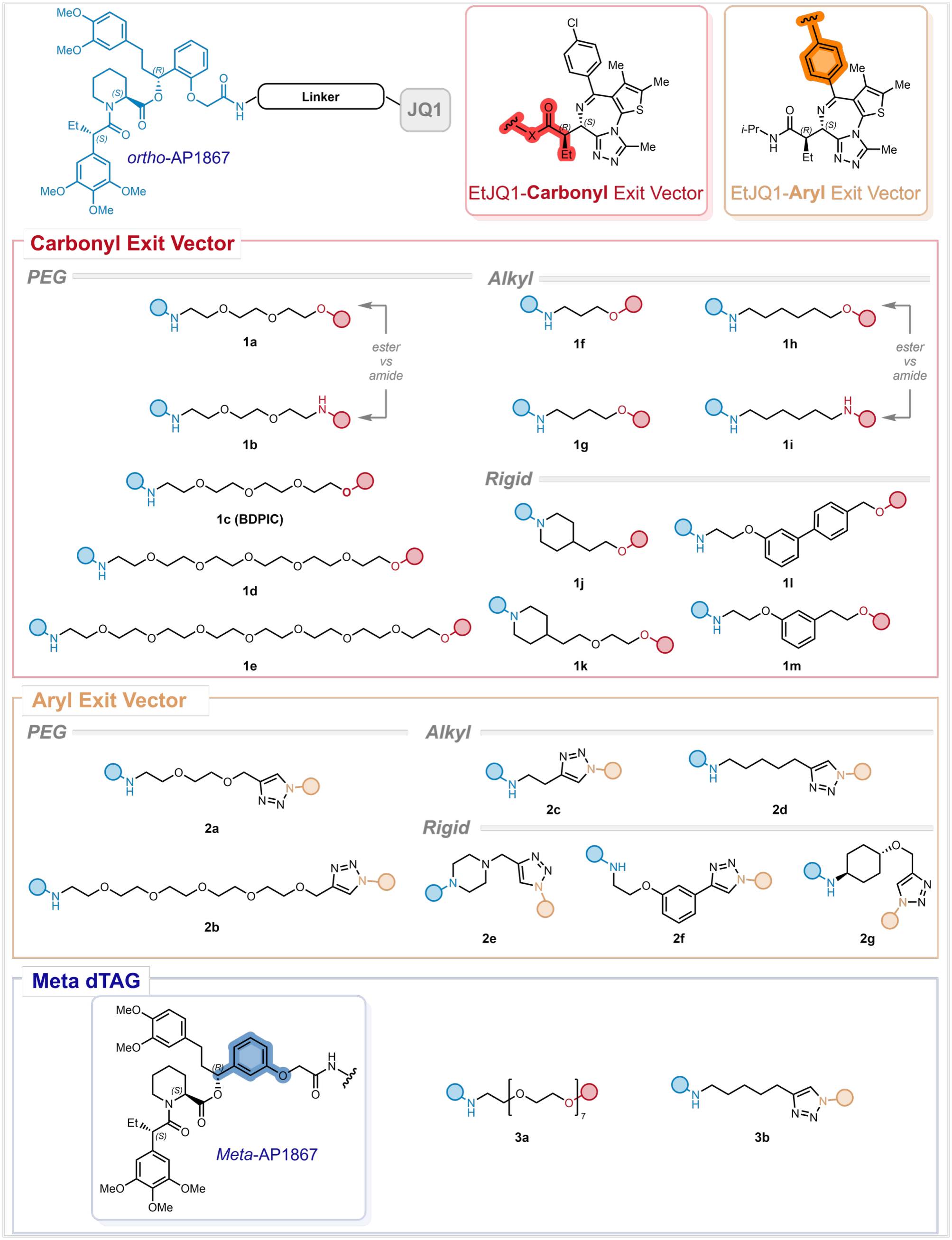
A diverse hetero-bifunctional molecule library targeting dTAG and BromoTag. This library samples different exit vectors on the BromoTag and dTAG ligands, a selection of PEG-based, alkyl and rigidified linkers, as well as ester versus amide matched pairs.

We next sought to investigate the influence of the AP1867 ligand regioisomer. *Meta*-AP1867 has previously been successfully employed in the development of potent targeted protein degraders^19^. However, despite their potent engagement of FKBP12^F36V^, heterobifunctional molecules incorporating *meta*-AP1867, such as dTAG-48, have been reported to exhibit appreciable affinity for wild-type FKBP12, resulting in reduced selectivity relative to their *ortho*-substituted counterparts^19^. To investigate the impact of this regiochemical modification within our system, we synthesised compounds **3a** (carbonyl exit vector series) and **3b** (aryl exit vector series), the corresponding *meta*-AP1867 analogues of compounds **1e** and **2d**, respectively.

### Biophysical evaluation of binary and ternary interactions induced by BromoTag-dTAG probes

With a set of BromoTAG-dTAG compounds synthesised, we quantified binary affinity of compounds for recombinant BromoTag and their ability to form ternary complexes between BromoTag and dTAG in vitro. We tested series 1 and 2 in a fluorescence polarisation (FP) assay by measuring displacement of a BromoTag-bound fluorescent tracer by tested molecules in absence or in presence of saturating concentrations of dTAG protein. This enabled us to calculate binary and ternary affinities and thus derive compound cooperativity (Fig. 2A, Fig S3-S8). Most of the tested compounds showed some degree of positive cooperativity except for compound **2b** which had negative cooperativity. In the first series of compounds, we observed that compounds with rigid linkers (**1j**, **1k**, **1l**, and **1m**) did not effectively bind BromoTag protein in the absence of dTAG protein. For compounds with PEG linkers (**1a**, **1c**, **1d** and, **1e**), we observed that longer PEG linkers promote binary affinity for BromoTag, however the opposite trend was observed for ternary binding and cooperativity (i.e. compounds with short PEG linkers showed the highest cooperativity). Compound **1a** with PEG2 linker was the most cooperative compound (α = 18) in series 1 for which we could confidently calculate both binary and ternary K_d_. When comparing matched compounds with amide vs. ester bonds on the BromoTag exit vector, we observed that in both pairs (compounds **1a** and **1b** with PEG2 linkers and compounds **1i** and **1h** with C6 linkers), the compounds with amide bond showed at least 2-fold decrease in affinity towards BromoTag protein in binary and 10-fold decrease in ternary binding mode.

**Figure 2.**
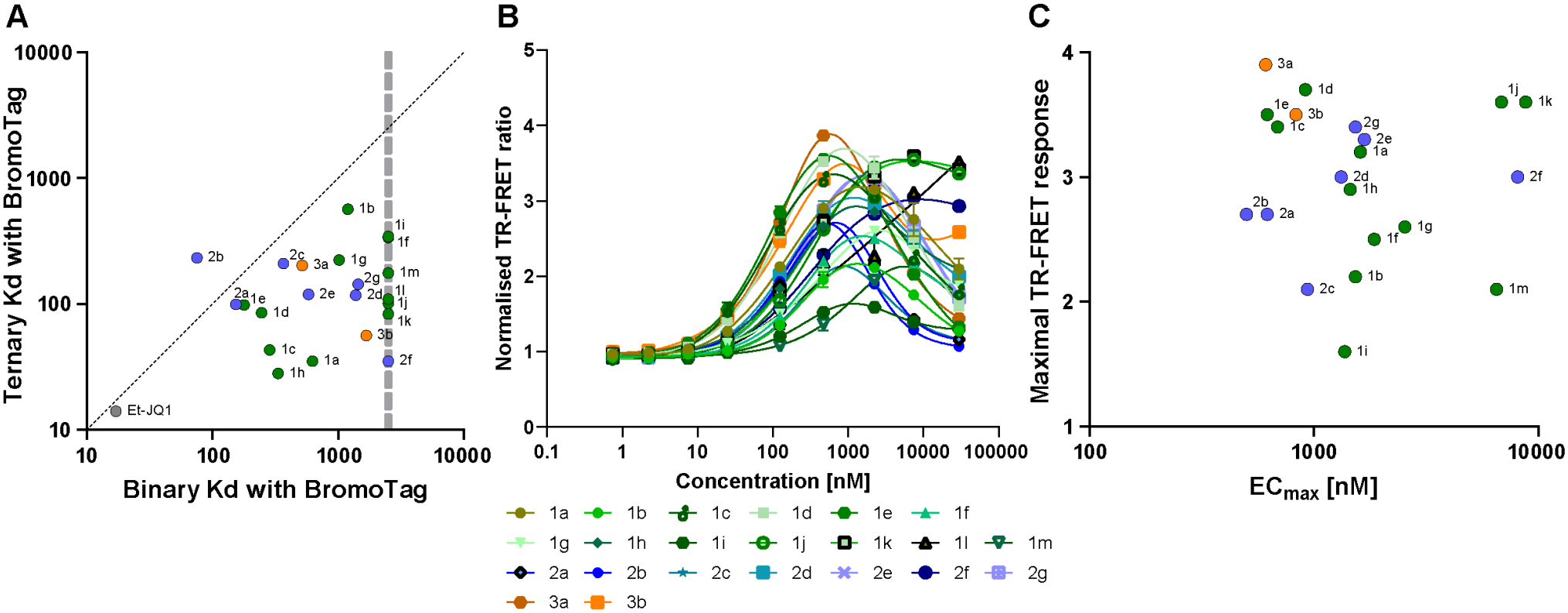
Biophysical characterisation of BromoTag-dTAG probes. **(A)** Binary and ternary affinities for BromoTAG (Brd4 BD2 (333-459) L387A) measured by BromoTag fluorescence polarisation displacement assay +/-dTAG. The dotted diagonal line indicates cooperativity factor α = 1. The vertical dashed line indicates a limit, above which an accurate Kd value could not be ascertained. The plotted values are the average of 3 biological replicates, all in technical duplicate (except compounds 1h, 1i, 1l, 1m, for which we obtained two biological replicates in both binary and ternary binding modes, 2b and 2e for which we obtained two replicates in ternary binding mode, and compounds 1e, 2d and control compound Et-JQ1 which was measured in 6 biological replicates). **(B)** Dose-response curves of BromoTag (His-Brd4 BD2 (333-459) L387A)-dTAG TR-FRET ternary complex formation assay, the panel shows a representative single biological replicate out of three biological replicates (except compounds 1a, 3a and 3b for which we obtained two biological replicates), with technical duplicate (the error bars represent SD). **(C)** Comparison of maximal TR-FRET response in BromoTag-dTAG ternary complex formation assay and the concentrations at which the maximal response was achieved. The plotted values are the average of 3 biological replicates (except compounds 1a, 3a and 3b for which we obtained two biological replicates).

In the second series of compounds, we observed that compounds with PEG linkers showed the best binary binding of BromoTag, however with poorer cooperativity. Longer alkyl linkers, such as **2d** with a C5 linker, showed much higher cooperativity (α = 12) than shorter alkyl linkers such as **2c (**with C2 linker, α = 1.8). Compound **2f,** with a rigid benzyl linker, had the best ternary affinity however the cooperativity could not be calculated with high confidence due to poor binary binding in the measured concentration range.

We next tested the compounds in a TR-FRET ternary complex formation assay. We compared the highest response over background (TR-FRET max) and the concentration at which it was achieved (EC_MAX_). All tested compounds induced measurable ternary complex formation and showed a bell-shaped binding curve characteristic of bifunctional molecules, with the exception of **1l** for which binding saturation was not achieved in the tested concentration range and **2f** for which we did not observe a hook effect (Fig. 2B and C, Fig. S9-S13).

In series 1, compounds with rigid linkers (**1j**, **1k**, and **1m**) required higher concentrations for efficient ternary complex formation than compounds with flexible linkers (EC_MAX_ > 6000 nM). Compounds with alkyl linkers (**1f**, **1g**, and **1h**) did not show any clear correlation between linker length and ternary complex formation, however, consistent with FP results, compound **1h** performed best among the three with the highest signal and lowest EC_MAX_. Compounds with PEG linkers (**1a**, **1c**, **1d**, and **1e**) showed overall the best performance in series 1. Substituting the ester with an amide bond on the BromoTag exit vector negatively affects ternary complex formation, as evidenced by a reduced assay window, which is consistent with the trends observed in the FP assay.

In series 2, compounds with PEG linkers (**2a** and **2b**) showed very similar behaviour and induced ternary complex at the lowest concentrations, albeit with lower response than compounds with rigid linkers. Among compounds with alkyl linkers, **2c** with C2 linker showed lower response at slightly lower concentration than **2d** with C5 linker which is consistent with the trends observed in fluorescence polarisation experiments. We did not observe a difference in EC_MAX_ between **1e** and its match compound **3a** with the meta-dTAG ligand, although **3a** had a higher TR-FRET response. In series 2, however, this resulted in improvement in both TR-FRET response and EC_MAX_ when comparing **2d** vs **3b**.

The biophysical assays gave strong indications that series 1 compounds with PEG linkers (**1c**, **1d**, and **1e**) are the most efficient in forming ternary complexes between BromoTag and dTAG proteins, with positive cooperativity. In series 2 compounds with PEG linkers (**2a**, **2b**) stood out as the best BromoTag binders, albeit with low or negative cooperativity and were also the most efficient in ternary complex formation in TR-FRET assays. It was noted that the cooperativity measured in the FP assay does not have a straightforward correlation with the efficiency of ternary complex formation.

### Assessment of cellular target engagement, permeability and ternary complex formation

To quantify dTAG engagement and cellular bioavailability of the compounds, we employed a NanoBRET target engagement displacement assay in live and permeabilised HEK293 cells (Fig. 3A and 3B, Fig. S14-S20). We calculated relative bioavailability (RBA) for each compound as the ratio of its IC_50_ in live versus permeabilised cells^33^. Most compounds showed similar RBA to the control compound (**1g-ve**), which is a molecular matched pair of **1g,** but lacking the BromoTag ligand (Fig. S2). In series 1, we observed that compounds with rigid linkers (**1j**, **1k**, **1l**, and **1m**) failed to engage dTAG in the measured concentration range. This also suggests that the presence of the piperidine moiety at dTAG exit vector of **1j** and **1k** disturbs compound binding to dTAG. For compounds with alkyl linkers (**1f**, **1g**, and **1h**) we observed decreasing dTAG engagement potency in both live and permeabilised modes with increasing linker length. Among compounds with PEG linkers, we observed that compound **1a** (with the shortest linker) had worse potency than compounds with longer linkers (**1c, 1d**, and **1e**). Increasing the length of the PEG linkers correlated with improved dTAG binding but also slightly lower RBA of the compounds (Fig. 3A and 3B). Unexpectedly, swapping the BromoTag exit vector for an amide instead of an ester (**1a/1b**, **1i/1h**), appeared to improve dTAG engagement in both cases, with **1i** being one of the best performing compounds within series 1.

**Figure 3.**
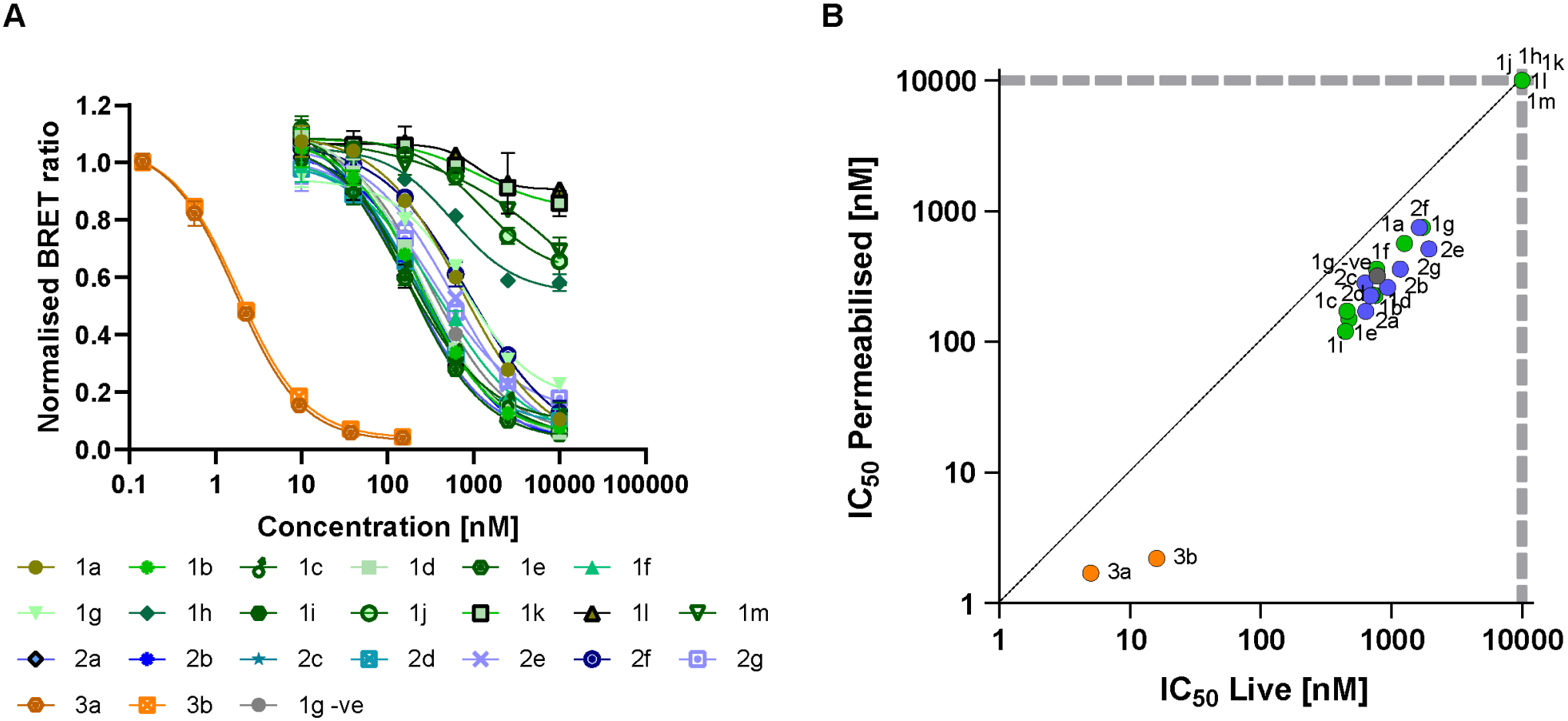
Cellular dTAG target engagement. **(A)** Tracer displacement curves in permeabilised mode. Plots represent a single biological experiment from a total of 3 biological replicates (except for compound **1g-ve** measured in 4 biological replicates); the error bars represent SD of 2 technical replicates. **(B)** IC_50_ values of probes determined in a dTAG displacement target engagement assay in live vs. permeabilised mode. The dotted diagonal line indicates relative bioavailability (RBA) = 1. The vertical dashed line indicates the maximum IC_50_ value that could be accurately quantified. The plotted values are the average of 3 biological replicates (except for **1f**, **1g**, **1h**, **2g** for which live IC_50_ was calculated based on 4 biological replicates, and **1g-ve** for which 4 biological replicates was used to calculate both live and permeabilised IC_50_). Compounds that did not produce full tracer displacement curves are plotted at IC_50_ = 10 µM.

Most compounds from series 2 showed similar potency to the control compound (**1g-ve**) in both live and permeabilised cells except those with rigid linkers (**2e**, **2f**, and **2g**), which had IC_50_ values above 1 µM. In comparison to compounds from series 1, most series 2 compounds showed worse cellular bioavailability. **2c** showed the best dTAG engagement and cellular bioavailability of the series.

The largest differences by far were observed when sampling the *meta*-dTAG exit vector, with compounds **3a** and **3b** showing dramatically improved engagement to dTAG. We determined the affinities of the compounds to be >40-fold more potent than their matched pair compounds (**1e** and **2d**). We also observed that **3b** had decreased RBA in comparison to **2d**, although we did not observe a significant difference between **3a** and **1e,** suggesting that this effect may be specific to this matched pair.

Next, we tested all series 1 and 2 compounds, together with the **1g–ve** control, for ternary complex formation in cells. All orientations of dTAG and BromoTag fused to either Halo-Tag or Nano-Luciferase (NanoLuc) were expressed in HEK293 cells. The cells were then treated with each compound at 10-1000 nM for 24 hrs, and ternary complex between dTAG and BromoTAG was measured by NanoBRET (Fig. 4A). At 100 and 1000 nM all compounds yielded BRET signals above background (DMSO and **1g-ve** controls), indicating dTAG-BromoTAG ternary complex formation. At 1000 nM, the cell lines expressing the BromoTAG-HaloTAG fusion with either NanoLuc-dTAG or dTAG-NanoLuc (cell lines 4 and 6) produced remarkably higher maximal signals compared to the average signal. Cell line 1 (HaloTAG-dTAG / NanoLuc-BromoTag) produced a much lower maximal BRET signal overall but retained high sensitivity, as 10 nM compound treatments also led to detectable BRET signals above background for all compounds except **1b** and **1c**. The intensity of BRET signals did not coincide with the high Halo-Tag or NanoLuciferase expression (Fig. S21A).

**Figure 4.**
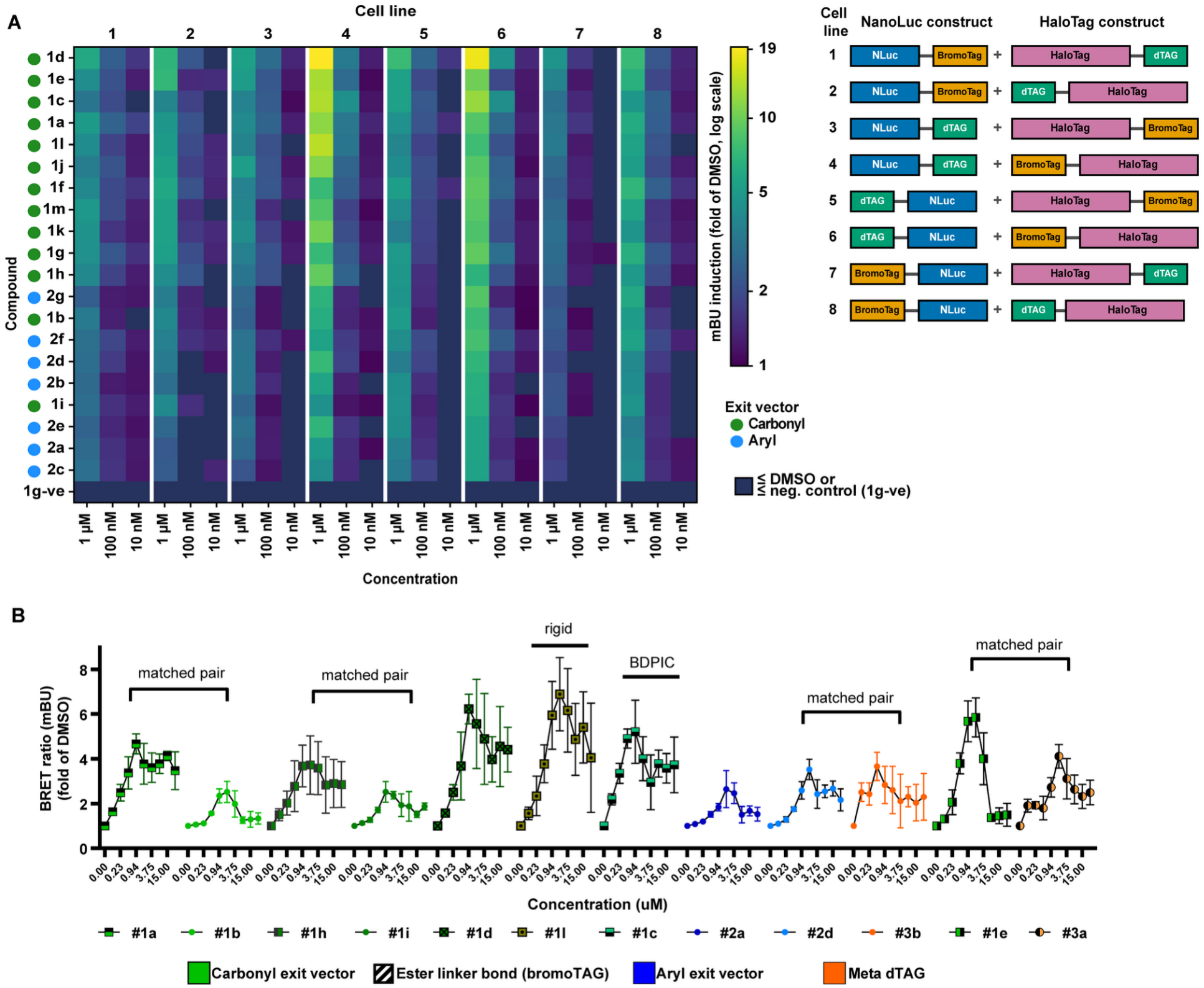
In cellulo dTAG-BromoTAG ternary complex formation in human HEK293 cells. **(A)** Heatmap showing relative NanoBRET signal intensities induced by the indicated compounds at 10, 100 and 1000 nM. Cell line numbers denote HEK293 cells expressing dTAG and BromoTAG fusions to NanoLuc and HaloTAG in the indicated (right) configurations, following transient transfections. BRET signals are shown as fold difference in signal over DMSO. **(B)** Side-by-side comparison of dose-response curves of BromoTag-dTAG NanoBRET ternary complex formation assay using a subset of probes selected from panel A in cell line 4. The plotted values are the average of 3 biological replicates. mBU = milliBRET units.

With respect to compound performance, series 1 compounds generally induced a higher maximal BRET signal than series 2. There was a preference for longer PEG linkers (**1d**, **1e** and **1c**), whilst **1l** is an example of an excellent ternary complex inducer with a rigid linker. Compound **1d** at 100 nM induced a 2.4-fold BRET signal over background when taken as a geometric mean across all cell lines, qualifying it as a versatile compound even at low doses (Fig. 4A and S21B). None of the tested compounds were cytotoxic at the concentrations employed in this initial NanoBRET screen (Fig. S21C).

Guided by the initial three-dose screen, we ran dose-response experiments (0.115 to 30 µM) with compounds that shown highest signal in the initial screen together with some of their matched pairs, namely: **1a**, **b**, **c**, **d**, **e, h, i** and **l**, **2a** and **d** and **3a** and **b** using cell line 4 (Fig. 4B). All compounds profiled showed characteristic bell-shaped dose response curves, the characteristic hook-effect of heterobifunctional molecules, and reproduced the rank order evident in our initial experiment. The maximal BRET ratio for most compounds was observed at 94 - 375 nM concentration range (Fig. 4B).

A recent study, published whilst we were writing this manuscript, reported 10 new BromoTAG-dTAG proximity-inducing compounds^34^, all with amide based substitution on the carbonyl exit vector of the BromoTag ligand. The matched pair compounds that we evaluated (**1a** vs **1b**, **1h** vs **1i**) showed that substituting amide for ester negatively affected ternary complex formation both in vitro (Fig. 2) and in cell-based assays (Fig. 4B) and where we were able to fully quantify, we also observed improved relative bioavailability for the ester matched pair (Fig 3b). Additionally, when comparing ortho vs meta substitution of the phenolic exit vector of the dTAG ligand (**1e** vs **3a** and **2d** vs **3b**), despite observing a drastic increase in dTAG affinity for the meta substituted compounds, this did not translate to a similar increase in cellular ternary complex formation. Of note, cells treated with compounds **1b** and **1e** at concentrations at or above 7.5 µM were the only ones that showed signs of reduced cellular fitness (Fig. S21D).

Encouragingly, although both the structure of the compounds and tag orientation impacted maximal signal in cellular nanoBRET ternary complex read-outs, all compounds tested in this assay induced a ternary complex in cells at 1 µM or above.

### Comparison of ternary complex formation in mammalian vs *Leishmania* cell models

Whilst to date CIP approaches have largely focussed on applications in mammalian systems, there is no reason in principle why such approaches cannot be employed more broadly. To explore the scope for use in a non-mammalian system, we chose the kinetoplastid parasite *L. donovani,* the causative agent of visceral leishmaniasis. In this organism, target validation is constrained rather than enabled by the available genetics, and most critically, the RNAi machinery is lost from most *Leishmania* species. A dose-controlled and rapidly reversible chemical means of perturbing a protein of interest would therefore address a specific and well-documented gap rather than simply transfer a mammalian technology into a new organism.

Like HEK293 cells, a panel of eight *L. donovani* promastigote cell lines was generated, comprising all orientations of dTAG and BromoTag fused to either Halo-Tag or Nano-Luciferase (Fig. 5). Constructs were stably integrated at the ribosomal locus, clonal lines isolated, and expression of both fusion partners was confirmed by Western blot (Fig. S22A).

**Figure 5.**
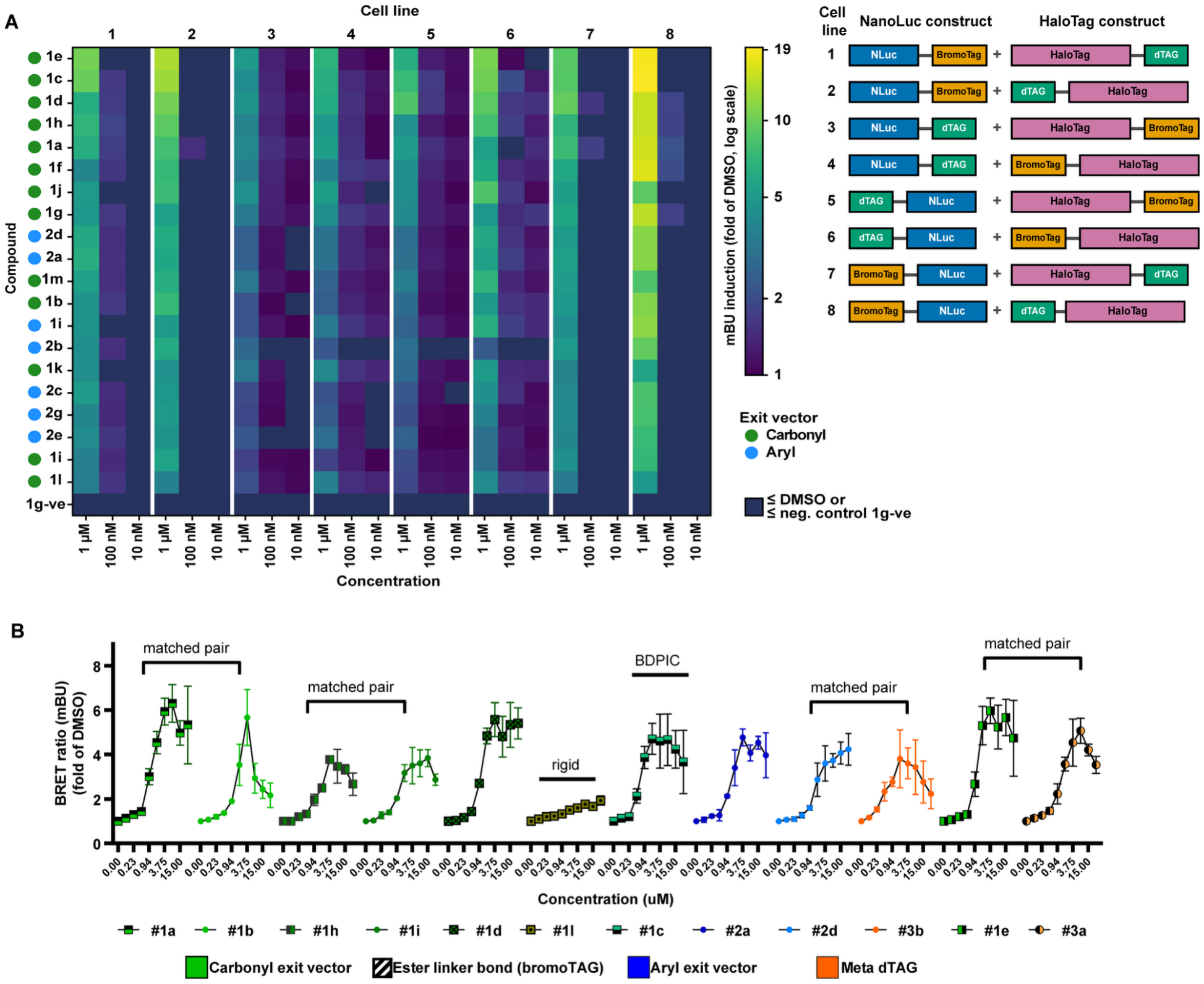
Ternary complex formation by BromoTag-dTAG probes in *Leishmania*. **(A)** Heatmap showing ternary complex formation by the dTAG-BromoTAG probes at 10, 100 and 1000 nM using a NanoBRET assay. Cell line numbers indicate *Leishmania* strains stably expressing differently oriented dTAG and bromoTAG overexpression constructs. Cell lines are numbered in the same orientation sequence as in the HEK293 systems. Results are shown as fold signal over DMSO. **(B)** Side-by-side comparison of dose-response curves of BromoTag-dTAG NanoBRET ternary complex formation assay using a subset of probes selected from panel A in cell line **8**. The plotted values are the average of 3 biological replicates.

At 1 µM, every compound of series 1 and 2 produced a BRET signal above both the DMSO baseline and the control compound (**1g-ve**) in all eight cell lines, indicating ternary complex formation in all cases (Fig. 5A). Assay windows differed markedly between configurations, with cell line 8 producing by far the largest window, with a geometric mean induction across compounds of approximately 11-fold over background. Induction fell considerably as the compound concentration was reduced, as neither 100 nM nor 10 nM produced a distinguishable response over background in any configuration (Fig S22B).

As in HEK293 cells, series 1 compounds generally produced higher BRET signals than series 2, with respective geometric means at 1 µM, across all eight cell lines, approximately 6.4 and 4.6-fold over background. Overall, the longer PEG-linked compounds **1e**, **1c** and **1d** were the three best performers. At the other extreme, the rigid-linker compound **1l** and the amide-linked compound **1i** were the weakest BRET signal-inducing compounds in the set and ranked in the bottom two in every cell line. None of the compounds reduced parasite growth at any of the three concentrations over 72 h (Fig S22C). As in HEK293 cells, we then ran the dose-response experiments (0.115 to 30 µM) on the same set of 12 differentially ranked and matched-pair compounds in *Leishmania* cell line 8 after overnight incubation (Fig. 5B). Except for compound **1l**, all compounds produced the characteristic bell-shaped dose-response, with maximal BRET signal reached at 3.75 to 7.5 µM for most compounds. Two compounds behaved atypically: **2d** increased BRET signals monotonically across the whole dose range and **1l** did not exceed beyond 2-fold induction at any concentration, suggesting its rigid linker does not support complex formation in the parasite, which was in contrast to observations in HEK293 cells. When comparing the human and *Leishmania* cellular data, some quantitative differences were observed with respect to tag configurations that produced the highest average BRET signal. Specifically, cell line 4 in HEK293 produced the largest average response (8.9-fold over DMSO), whereas cell line 8 in *Leishmania* (11-fold over DMSO) was the best at the 1 µM dose. Nevertheless, series 1, 2 and 3 were, in the main, capable of inducing detectable ternary complexes above background against all tag configurations in both the mammalian and *Leishmania* systems. We did note that 100 nM doses of the compounds induced robust BRET signals in HEK293 cells, while *Leishmania* needed an approximately 10x higher dose for a reliable signal above noise (Fig. 4A vs Fig. 5A). Across all cell lines of a given organism, the compound performance correlated moderately (Pearson r = 0.68, excluding the negative control **1g-ve**) with three heterobifunctional molecules with a carbonyl exit vector and PEG linkers (**1c**, **1d** and **1e**) inducing the strongest BRET response across both organisms (Fig. 6B). In both organisms, the ester-linked compounds **1a** and **1h** again outperformed their amide counterparts **1b** and **1i** (Fig. 4B and 5B). Compound **1b** was toxic in both organisms at higher concentrations (Fig S21D, S22D).

**Figure 6.**
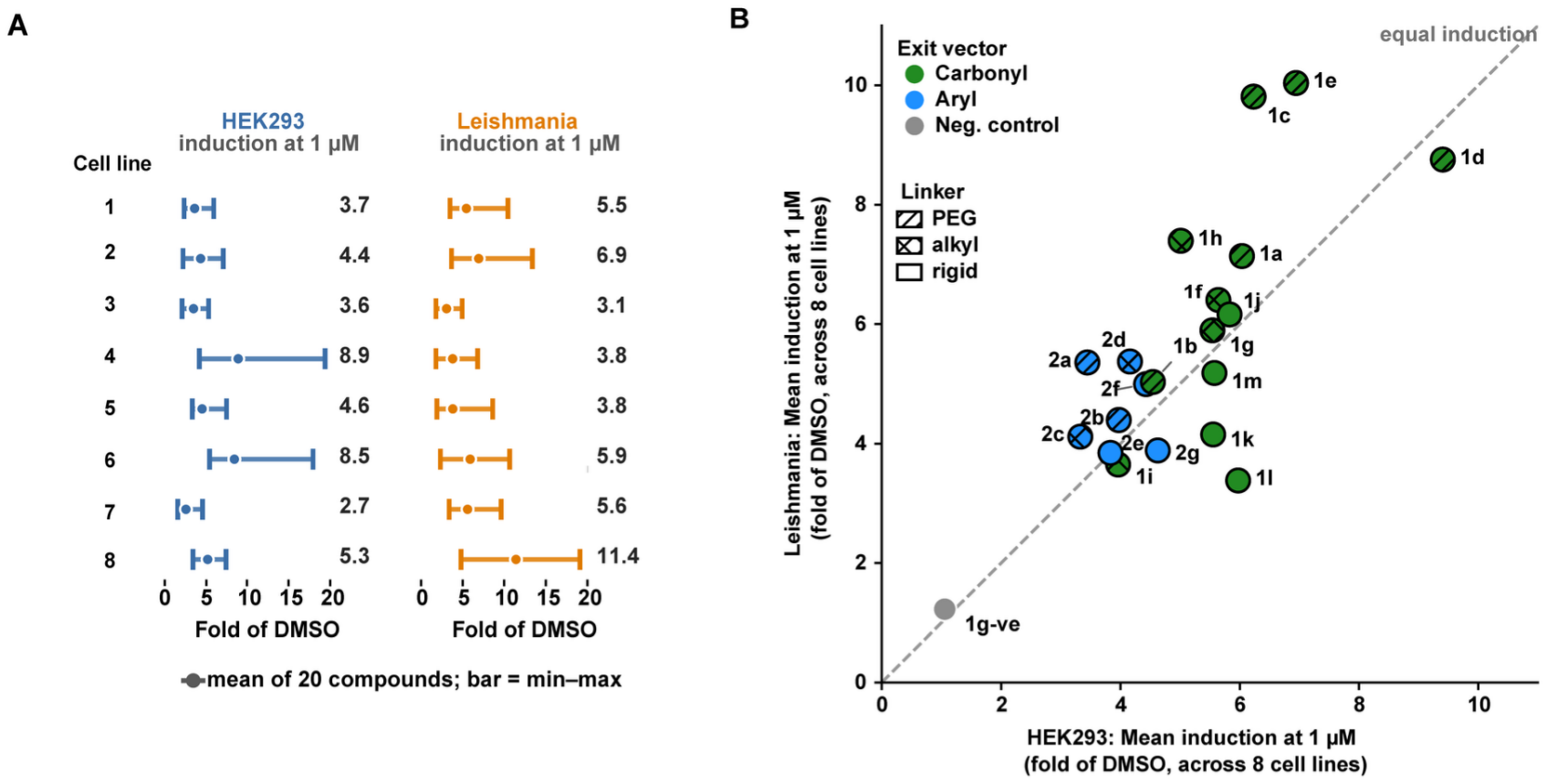
Ternary complex induction comparison across compounds in HEK293 and *Leishmania*. **(A)** Average BRET induction across all 20 compounds of Series 1 and Series 2 at 1 µM (excluding **1g-ve**, negative control) in HEK293 (blue) and *Leishmania* (yellow) cells. **(B)** Correlation between mean BRET signal induction at 1 µM of each compound in HEK293 and *Leishmania,* across all eight cell lines. The point colours indicate the exit vector (green - carbonyl; blue - aryl; grey-negative control) and the fill pattern the linker-type (diagonal stripes - PEG; crossed stripes – alkyl; plain - rigid. The dashed diagonal marks equal induction in the two organisms; points above it induce more strongly in *Leishmania*.

Overall, we saw good concordance between ternary complex induction in mammalian cells and *Leishmania*. It should be noted that whilst all compounds are able to form detectable cellular ternary complexes in both mammalian and *Leishmania* settings, higher compound concentrations were required in *Leishmania* to obtain a reliable BRET signal above background, and that the rank order of the active compounds was not identical between both species. These are complex systems and several factors may contribute, such as differences in intracellular compound concentration, reporter protein expression levels and cell size. In addition, in both systems we used Bromo/dTAG-NanoLuc/Halo fusions as a reporter and we cannot be sure that when the recruitment tags are fused to a given protein of interest, trends observed here will always hold true for every compound.

Nevertheless, overall, our data support that this class of BromoTag-dTAG dimerizers can be applied robustly to explore new CIP approaches, broadly comparably, in both mammalian and non-mammalian systems, specifically in the context of kinetoplastid parasites.

### Evaluating BromoTag-dTAG proximity inducers for targeted dephosphorylation of TFEB-BromoTag by various dTAG-tagged protein phosphatases

Using a system we have previously benchmarked, we sought to test the biological activity of our heterobifunctional compounds by using targeted dephosphorylation of the transcription factor TFEB as a readout^25^. We tested all compounds from series 1, 2 and 3 in CRISPR-genome edited U2OS cells harbouring homozygous insertion of the BromoTAG at the C-terminus of the TFEB gene (TFEB^BromoTag/BromoTag^) that were retrovirally transduced to stably express either dTAG alone or one of three different dTAG-tagged phosphatases (dTAG-PPP2Ca, -PPP4C or -PPP5C). None of the compounds induced dephosphorylation of TFEB at S122 or S211 in TFEB^BromoTag/BromoTag^ U2OS cells expressing the dTAG protein alone (Fig. S23).

As observed previously, BDPIC (**1c**) induced dephosphorylation of TFEB-bromoTAG via recruitment of dTAG-PPP2Ca^25^. In addition, here we also demonstrated that dTAG-PPP4C and dTAG-PPP5C can induce dephosphorylation of TFEB upon treatment of cells with several compounds (**1a, 1d, 1f, 1i** and **3a**), as indicated by the characteristic downward mobility shift of TFEB as well as a reduction in levels of the two analysed TFEB phosphosites (S122 and S211) upon immunoblotting (Fig. 7). Of note, some compounds displayed phosphatase-specific TFEB dephosphorylation effects (e.g. **2b** with PPP4C, **2d** with PPP5C) or TFEB phospho-site specific effects (e.g. **1c** and **3b** with PPP2Ca) (Fig. 7B-D). Furthermore, in NanoBRET HEK293 cell lines 2 and 5, which share the tag configurations of the dephosphorylation model (i.e. C-terminal BromoTAG, N-terminal dTAG), compound **1f** ranked among the three best ternary complex inducing compounds and performed well in all three dTAG-phosphatase cell lines. This suggests that tag configuration may matter when choosing a compound for a specific biological application, however BRET signal alone did not predict TFEB dephosphorylation. Compound **1e** induced a robust BRET signal at 1 µM and 100 nM across all NanoBRET HEK293 cell lines but caused only a marginal dephosphorylation activity, whereas **1b** and **2c** scored lower in cellular ternary complex assay and yet showed clear dephosphorylation of TFEB via PPP2Ca and PPP4C but not dTAG-PPP5C.

**Figure 7.**
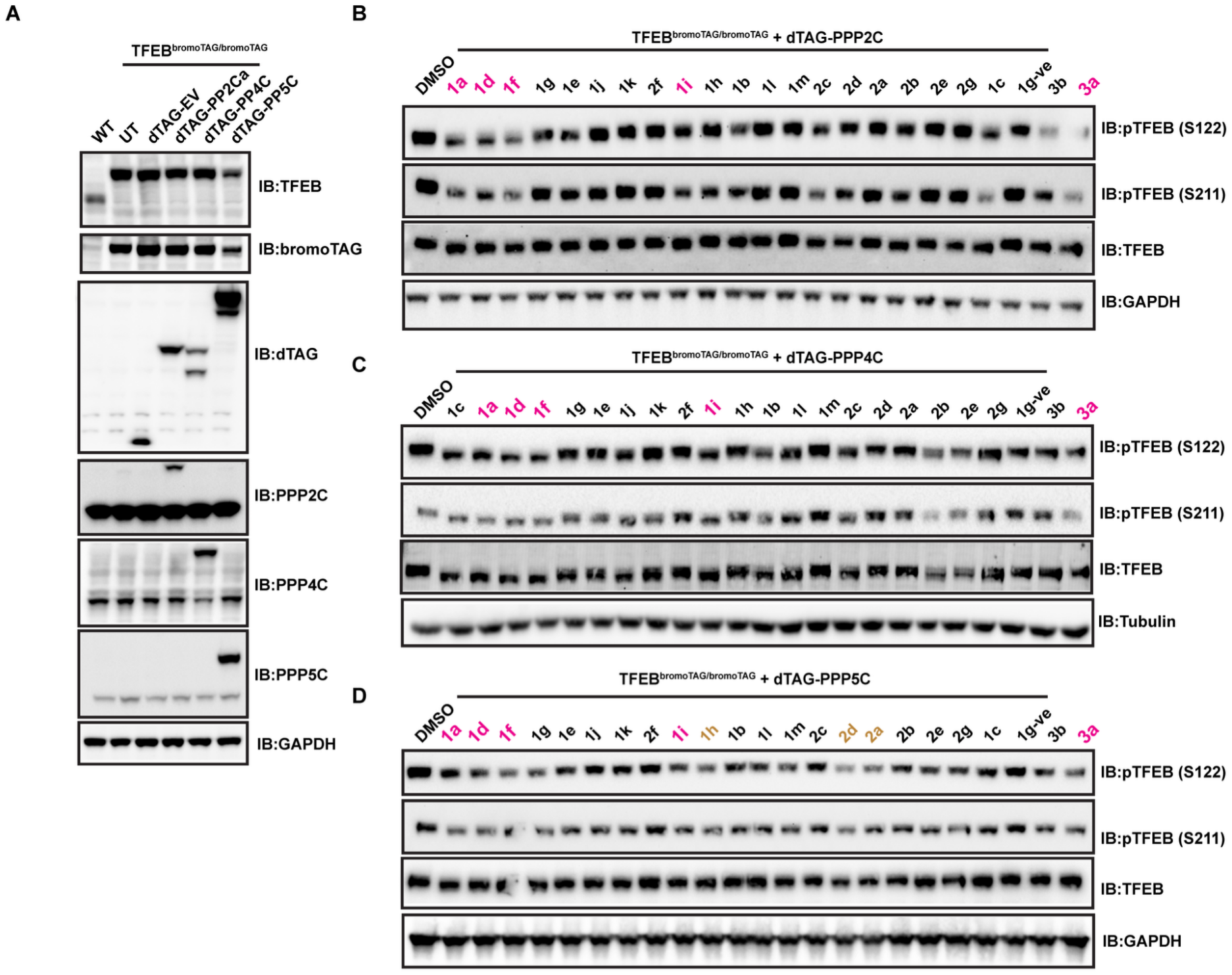
Targeting TFEB-BromoTAG for dephosphorylation via recruitment of three different dTAG-phosphatases through different BromoTAG-dTAG dimerizers. **(A)** Immunoblot overview of U2OS *TFEB^BromoTag/BromoTag^* knock-in cells expressing dTAG-fused phosphatases or EV-control that were used in panel (B). **(B-D)** Immunoblot analysis of the different cells treated with the indicated compounds at 200 nM for 24 hrs prior to lysis. One representative image of three biological replicates is shown. Highlighted**: Magenta** – Compounds leading to the dephosphorylation of TFEB with all three phosphatases; Brown– Compounds leading to the dephosphorylation of TFEB with PPP5C only.

### Exploring the impact of covalent tag recruitment on heterodimerizer performance

Finally, we sought to extend our investigation to covalent target engagement by exploiting BromoCatch^27^. This allowed us to explore the extent to which covalent engagement of one protein binding partner influenced the performance of the bivalent molecule. Accordingly, employing an analogous synthetic strategy to that described above, we prepared BromoCatch-containing compounds **4a** and **4b** (Fig. 8A), whereby 4a is a direct matched pair of **1i** and **4b** is a structurally related analogue of **1b** and BDPIC (**1c)**. This enabled a comparison between covalent and non-covalent recruitment strategies. We chose these matched pairs because **1b** and BDPIC (**1c**) had performed consistently well across assays in this series, whereas **1i** was one of the worst performing in ternary complex assays. This pair therefore gave us an opportunity to judge if covalent recruitment could enhance and/or rescue performance.

**Figure 8.**
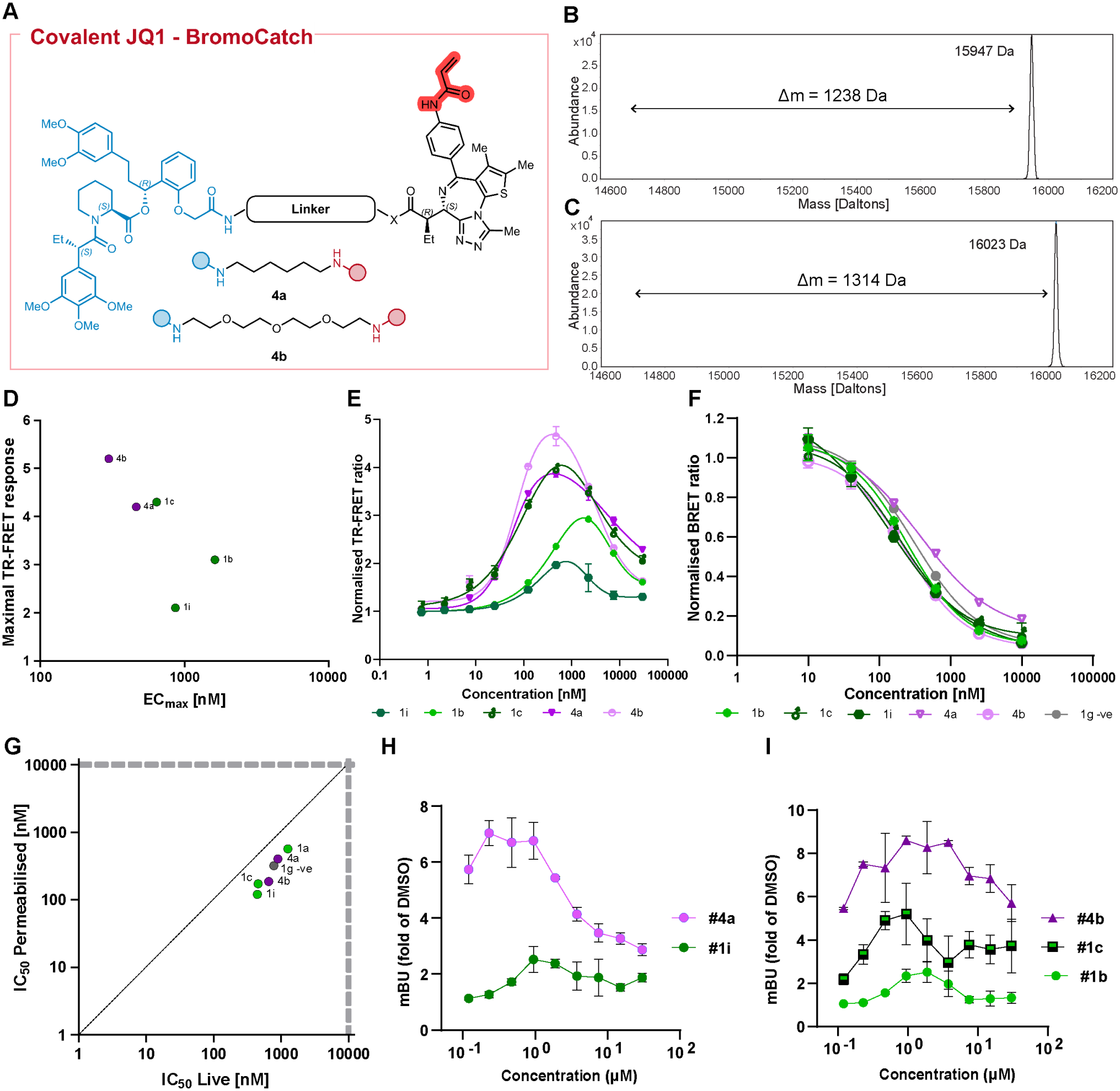
Covalent BromoCatch-dTAG probes enhance ternary complex formation in vitro and in cells. **(A)** Schematic representation of BromoCatch–dTAG probes. **(B** and **C)** Intact mass spectrometry of recombinant BromoCatch (Brd4 BD2 (333-459) L387A/E438C) (theoretical mw = 14708 Da, observed mw = 14709 Da) **(B)** after 1 h conjugation with **4a** (mw = 1238 Da) and **(C)** after 1 h conjugation with **4b** (mw = 1314 Da). **(D)** Dose-response curves of BromoCatch (His-Brd4 BD2 (351-459) L387A/E438C)-dTAG TR-FRET ternary complex formation assay after 3 h incubation, the panel shows a representative single biological replicate out of 2 biological replicates performed with technical duplicate. **(E)** Comparison of maximal TR-FRET response in BromoCatch-dTAG ternary complex formation assay and the concentrations at which the maximal response was achieved after 3 h incubation. The plotted values are the average of 2 biological replicates. **(F)** Tracer displacement curves in permeabilised mode target engagement. The plots represent a single biological experiment out of 3 biological replicates (4 replicates for **1g-ve**), and the error bars represent SD of 2 technical replicates. **(G)** IC_50_ values of probes determined in a dTAG displacement target engagement assay in live vs. permeabilised mode. The dotted diagonal line indicates relative bioavailability RBA = 1. The vertical dashed line indicates a limit, above which IC_50_ value cannot be determined in the assay. The plotted values are the average of 3 biological replicates (except for **4a** for which live IC_50_ was calculated based on 4 biological replicates, and **1g-ve** for which was performed with 4 biological replicates for both live and permeabilised IC_50_). **(H)** and **(I)** Dose-response curves of BromoCatch-dTAG NanoBRET ternary complex formation assay in transiently transfected HEK293 cells for **4a (H)** and **4b (I)** plotted in comparison with their non-covalently binding counterparts from Fig. 4B. Values shown are averaged from three biological replicates, with technical triplicates using the same tagging combination/orientation as cell line 4 (BromoCatch-HaloTAG/NanoLuc-dTAG).

After confirming efficient covalent labelling by intact mass spectrometry (Fig 8B, C, S24) we compared performance of **4a** and **4b** to their non-electrophilic comparitors in the TR-FRET assay (Fig. 8D and 8E, Fig. S25). Both tested compounds markedly improved the maximum TR-FRET response and EC_MAX_. The most significant improvement was observed for **4a**, the matched pair of **1i**, where incorporating irreversible engagement of BromoCatch led to a dramatic improvement in ternary complex formation.

Next, we tested dTAG engagement in live and permeabilised HEK293 cells by compounds **4a** and **4b** (Fig. 8F, G). Overall, both **4a** and **4b** showed very similar dTAG engagement performance in comparison to their most similar analogues, indicating that BromoCatch dimerizers can engage dTAG as efficiently as non-covalent BromoTag-binder compounds.

We also evaluated **4a** and **4b** for cellular ternary complex formation in HEK293 cells (Fig. 8 H, I). Both compounds induced a ternary complex at the lowest concentration tested (115 nM). **4b** produced an overall higher BRET signal and showed the onset of the characteristic hook-effect at high concentrations (Fig. S26). As observed in vitro, the covalent compounds outperformed their non-covalent counterparts. At the lowest concentration, **4a** produced a clear, near-maximal BRET signal while its counterpart **1i** did not produce any, and the maximal BRET signal induced by **4a** was 2.7-fold higher than that by **1i**. Similarly, **4b** produced more potent overall BRET signals and at lower concentrations compared to the most similar non-covalent counterparts **1b** and **1c**. (Fig. 8I).

## Discussion

Our study has benchmarked and surveyed molecules with different topologies, mechanisms of recruitment (i.e. reversible vs covalent) and physicochemical properties (e.g. esters vs amides). We have also exemplified the application of CIP to both mammalian HEK293 cells and the kinetoplastid parasite, *L. donovani*. Currently, drug discovery efforts for this globally important pathogen almost solely focus on standard small molecule inhibitors, an approach limited by druggable space and selectivity challenges. Our toolbox therefore offers a path for understanding the application of targeted protein degradation and modulation of protein post-translational code through induced proximity as alternative therapeutic modalities, extending druggable space and offering additional opportunities to achieve selectivity^35^.

The mechanisms of action of CIP molecules share essential requirements; they must engage their target proteins in binary complexes and then induce a ternary complex, and they must reach a certain threshold of cellular bioavailability when used in cells. We have therefore focused our in vitro and cellular profiling on these general properties. Whilst meeting the abovementioned requirements is necessary, it may not be sufficient to deliver the functional endpoint of a specific CIP concept in cells.

This was exemplified in our TFEB dephosphorylation experiments, whereby certain compounds that perform very well in our in vitro and cellular profiling assays do not produce detectable dephosphorylation with any of the three phosphatases sampled. By sampling new phosphatases, PPP4C and PPP5C, in addition to PPP2Ca, we could also observe some compounds induced dephosphorylation of TFEB only through one phosphatase. This supports a context-dependent manner of CIP and molecule performance, pointing us to the conclusion that in an ideal setting one would profile the full range (and maybe even an expanded range) of BromoTAG-dTAG proximity-inducing molecules to maximise the likelihood of success when setting out to test a new CIP hypothesis.

However, for practical reasons, such as assay throughput or access to required chemistry, this is rarely realistic. We have therefore summarised and ranked the performance of our series 1 (table 1, table S1) and 2 (table 2, table S2) molecules towards recommending an essential toolbox of a minimum number of probes with which to start. This does not suggest the chosen compounds would always be optimal, but rather is a logical, minimal selection of compounds that performed well against the essential CIP requirements.

**Table 1.** Summary of biophysical and cellular evaluation of compounds from series 1. The reported values are mean values ± SD. Compounds were ranked from 1-13 for binary K_d_, α, TR-FRET max, EC_max_, TE IC_50_ live, RBA, and HEK293 nanoBRET, high scoring being the best. Scores were then totalled to yield an overall fitness score within the series (max possible score of 91 if best in every category. Where exact value could not be determined, the score was counted as 0).

| # | K<sub>d</sub> binary [nM] | K<sub>d</sub> ternary [nM] | α | TR-FRET max | EC<sub>max</sub> [nM] | TE IC<sub>50</sub> live [nM] | TE IC<sub>50</sub> permeabilised [nM] | RBA | HEK293 nanoBRET | Score |
|---|---|---|---|---|---|---|---|---|---|---|
| 1a | 620 ± 110 | 35 ± 4 | 18 | 3.1 ± 0.1 | 1700 ± 250 | 1300 ± 300 | 570 ± 110 | 2.2 | 11.7 ± 1.3 | 65 |
| 1b | 1200 ± 380 | 570 ± 29 | 2.1 | 2.2 ± 0.1 | 1500 ± 150 | 710 ± 34 | 230 ± 10 | 3.1 | 6.4 ± 1.1 | 48 |
| **1c** | **280 ± 40** | **43 ± 6** | **6.5** | **3.4 ± 0.2** | **690 ± 51** | **460 ± 83** | **170 ± 21** | **2.7** | **13.6 ± 1.5** | **76** |
| 1d | 250 ± 11 | 89 ± 7 | 2.8 | 3.7 ± 0.2 | 920 ± 78 | 750 ± 110 | 230 ± 29 | 3.3 | 19.4 ± 2.7 | 74 |
| 1e | 180 ± 28 | 98 ± 16 | 1.8 | 3.5 ± 0.1 | 620 ± 51 | 470 ± 78 | 150 ± 15 | 3.2 | 13.1 ± 1.8 | 72 |
| 1f | > 2500 | 340 ± 95 | > 5.0 | 2.5 ± 0.1 | 1900 ± 440 | 770 ± 110 | 360 ± 39 | 2.1 | 7.4 ± 0.9 | 36 |
| 1g | 1000 ± 240 | 220 ± 15 | 4.6 | 2.6 ± 0.1 | 2500 ± 350 | 1700 ± 260 | 750 ± 21 | 2.3 | 7.3 ± 0.8 | 49 |
| 1h | 330 ± 21 | 28 ± 3 | 12 | 2.9 ± 0.1 | 1500 ± 130 | > 10 000 | > 10 000 | ND | 9.5 ± 1.2 | 44 |
| 1i | > 2500 | 340 ± 90 | > 5.0 | 1.6 ± 0.1 | 1400 ± 140 | 450 ± 130 | 120 ± 19 | 3.7 | 4.4 ± 0.5 | 32 |
| 1j | > 2500 | 100 ± 39 | > 20 | 3.6 ± 0.2 | 6900 ± 1300 | > 10 000 | > 10 000 | ND | 11.3 ± 1.5 | 22 |
| 1k | > 2500 | 83 ± 35 | > 20 | 3.6 ± 0.2 | 8800 ± 3200 | > 10 000 | > 10 000 | ND | 10.4 ± 1.1 | 21 |
| 1l | > 2500 | 110 ± 5 | > 10 | ND | ND | > 10 000 | > 10 000 | ND | 14.3 ± 1.4 | 12 |
| 1m | > 2500 | 180 ± 24 | > 10 | 2.1 ± 0.1 | 6500 ± 690 | > 10 000 | > 10 000 | ND | 8.6 ± 1.8 | 12 |

**Table 2.** Summary of biophysical and cellular evaluation of compounds from series 2. The reported values are mean values ± SD. Compounds were ranked from 1-7 for binary K_d_, α, TR-FRET max, EC_max_, TE IC_50_ live, RBA, and HEK293 nanoBRET, high scoring being the best. Scores were then totalled to yield an overall fitness score within the series (max possible score of 49 if best in every category. Where exact value could not be determined, the score was counted as 0).

| # | K<sub>d</sub> binary [nM] | K<sub>d</sub> ternary [nM] | α | TR-FRET max | EC<sub>max</sub> [µM] | TE IC<sub>50</sub> live [nM] | TE IC<sub>50</sub> permeabilised [nM] | RBA | HEK293 nanoBRET | Score |
|---|---|---|---|---|---|---|---|---|---|---|
| 2a | 150 ± 9 | 99 ± 10 | 1.5 | 2.7 ± 0.1 | 620 ± 70 | 640 ± 40 | 170 ± 20 | 3.7 | 4.9 ± 0.7 | 27 |
| 2b | 75 ± 9 | 230 ± 18 | 0.32 | 2.7 ± 0.1 | 500 ± 28 | 940 ± 72 | 260 ± 27 | 3.6 | 5.7 ± 0.9 | 30 |
| 2c | 370 ± 53 | 210 ± 14 | 1.8 | 2.1 ± 0.1 | 940 ± 84 | 630 ± 31 | 280 ± 110 | 2.2 | 4.3 ± 0.5 | 29 |
| **2d** | **1400 ± 480** | **120 ± 28** | **12** | **3.0 ± 0.1** | **1300 ± 110** | **690 ± 71** | **230 ± 18** | **3.1** | **7.3 ± 1.1** | **36** |
| 2e | 580 ± 190 | 120 ± 20 | 4.9 | 3.3 ± 0.1 | 1700 ± 120 | 1900 ± 210 | 510 ± 79 | 3.8 | 7.0 ± 0.8 | 25 |
| 2f | > 2500 | 35 ± 2 | > 50 | 3.0 ± 0.1 | 8100 ± 600 | 1600 ± 290 | 750 ± 98 | 2.2 | 5.5 ± 0.7 | 17 |
| 2g | 1400 ± 950 | 140 ± 24 | 10 | 3.4 ± 0.2 | 1500 ± 110 | 1200 ± 410 | 360 ± 26 | 3.3 | 6.8 ± 0.7 | 30 |

To provide the greatest topological diversity of our selections, we have scored series 1 and 2 separately and not included their performance in TFEB dephosphorylation assays (to avoid context-specific bias) or ternary complex performance in *Leishmania* (as we only tested cellular bioavailability in mammalian cells). Based on this assessment, the original BDPIC (**1c**) is the best-performing compound in series 1 and **2d** is the best in series 2. We therefore rename **2d, BDPIC-Ar**, where Ar denotes its aryl exit vector.

Finally, we investigated the impact of covalent tag recruitment at one end of the bifunctional molecule, via replacing BromoTag with BromoCatch. A stand-out finding of this study was that covalent engagement gave remarkable enhancements in in vitro and in cellulo ternary complex formation. BromoCatch was able to rescue a compound that barely formed detectable ternary complex to one that outperformed BromoTag molecules (**1i** vs **4a**). We also saw improvements when incorporated into already well performing molecules (**1b/c** vs **4b**). We also confirmed that non-covalent, BromoTag-targeting molecules can still form ternary complexes in vitro with BromoCatch-dTAG pairings just as well as BromoTag-dTAG pairings. Taken together, this led us to two key outcomes; firstly, here we nominate the BromoCatch-dTAG chimera **4b**, that we name **BCPIC**, as an additional priority probe compound. Secondly, we see little reason to default to BromoTag fusions in future CIP validation campaigns. BromoCatch fusions support both BromoTag-dTAG and BromoCatch-dTAG chimeras from a single cell line and additionally unlock the enhanced ternary complex formation that only covalent recruitment provides. BromoCatch therefore offers a strictly broader starting point.

In summary we present a comprehensive biophysical and cellular assessment of a diverse set of reversible and covalent heterodimerizers for new CIP concept testing, and from this, nominate compounds **BDPIC (1c)**, **BDPIC-Ar (2d)** and **BCPIC (4b)** as qualified molecular starting points in combination with dTAG and BromoTag/Catch target protein fusion expression. To support the translation of these findings into broader research applications, **BDPIC** (Tocris, Cat. No. 9024) and **BCPIC** (available as BromoCatch dTAG dimerizer, Tocris, Cat. No. 9046) are commercially available, allowing researchers to further explore CIP technologies.

## Acknowledgements

This project received funding from Wellcome Trust Awards 226943/Z/23/Z (W.F., M.I.) and 204672/Z/16/Z (M.D.R, M.C.F.), from UKRI Biotechnology and Biological Sciences Research Council (BBSRC) grant number BB/T00875X/1 (A.H.) and from a EN & MN Lindsay Scholarship (A.L.P.), UKRI Medical Research Council (MRC) grant number MC_UU_00038/6 (G.S.); C.M. and R.S. are supported via funding from Amgen awarded jointly to A.C., G.S. and A.S. (Dundee University); C.C. and M.R.R. were supported via funding from Tocris (Bio—Techne) awarded to A.C. (Dundee University); A.G-R. acknowledges CEINDO-CEU and Banco Santander and the “Ayudas a la Movilidad Internacional 24/25 for financial support; We acknowledge the technical and research staff of the University of Dundee’s CeTPD for the set-up and upkeep of chemistry, protein expression and purification, and biophysics and structural biology facilities and infrastructure. We are thankful to the University of Dundee’s National Phenotypic Screening Centre and especially Dr Alistair Langlands for enabling training and access to liquid handling systems; the Dundee Drug Discovery Unit Compound Management Team; the Tocris (Bio-Techne) chemistry team, including for discussions on synthesis including Toby Nash, Anthony Edmonds for scale-up of key intermediates for BCPIC; Tocris (Bio-Techne) for the kind gift of CoraFluor 1 amine reactive reagent (cat. #7920); the MRC tissue culture facility staff (E. Allen, A. Muir, S. Dalglish, E. Webster and J. Stark), the staff at the DNA Sequencing services (Faculty of Life Sciences, University of Dundee), the cloning, antibody, inhibitor and protein production teams within the MRC PPU Reagents & Services (University of Dundee) coordinated by J. Hastie for their technical and reagents support.

## Author Contributions

R.S., M.I., C.M. and L.S.P. contributed equally and will be putting their name first on the citation in their curriculum vitae. W.F., G.S., A.C. and M.D.R. conceived the idea, acquired research funds and directed the project. M.F. advised on application of probes to *Leishmania* models. W.F., C.M., S.M., A.H., M.S., A.G-R., G.T., R.E.A, G.P.M., and A.L.P. designed and/or synthesised compounds. M.I., R.S. and L.S.P. designed and performed cellular profiling experiments. M.I., M.R.R., M.D. and M.N. designed expression constructs, and recombinantly expressed and purified proteins. M.I. designed and performed intact MS, FRET and FP experiments. J.F.Z. generated the TFEB-bromoTAG KI cell lines via CRISPR/Cas9. R.S. designed and generated the BRET constructs for mammalian cells, L.S.P. designed and generated the BRET constructs for *Leishmania* cells, F.B. designed and generated the phosphatase constructs, and R.S. and F.B. performed TFEB dephosphorylation assays. M.R.R. and C.C. provided the BromoCatch FP probes and early intermediates and input on BromoCatch probe profiling. J.O.C-B., H.M., G.P.M., A.T.S., A.C., G.S., M.D.R. and W.F. supervised and provided input on experiment and/or reagent design. R.S., M.I., C.M., L.S.P. and W.F. wrote the manuscript with input from all other authors.

## Competing interests

A.C. is a scientific founder and shareholder of Amphista Therapeutics, a company that is developing targeted protein degradation therapeutic platforms. A.C. is on the Scientific Advisory Board of ProtOS Bio and TrimTech therapeutics. The Ciulli laboratory receives or has received sponsored research support from Almirall, Amgen Inc., Amphista Therapeutics, Boehringer Ingelheim, Eisai, GlaxoSmithKline, Merck KGaA, Nurix Therapeutics, Ono Pharmaceutical and Tocris (Bio-Techne). The Farnaby laboratory receives or has received sponsored research support from Tocris (Bio-Techne) and Promega Corporation. The Sapkota laboratory receives or has received sponsored research support from Amgen Inc., Boehringer Ingelheim, GlaxoSmithKline and Johnson & Johnson.

BDPIC is commercially licensed to Tocris (Bio-Techne; Cat #9024) by the University of Dundee. BromoTag ® is a registered trademark of the University of Dundee and is sold by Bio-Techne Corp. / R&D systems under exclusive license from the University of Dundee. BromoCatch™ is a trademark of Bio-Techne Corp. and is commercially sold under exclusive licence from the University of Dundee.

## Lead Contact

Requests for materials and reagents can be directed in the first instance to Dr William Farnaby. ORCID ID: 0000-0001-8610-932X.

## Methods

Details and supporting analytics for the synthesis of all novel compounds are included in Supplementary File.

### Protein purification

#### Purification of recombinant BromoTag and BromoCatch proteins

Brd4 BD2 (333-459) L387A and Brd4 BD2 (333-459) L387A/E438C, His-Brd4 BD2 (333-459) L387A, and His-Brd4 BD2 (351-459) L387A/E438C were purified as described before^27^. Briefly, *E. coli* BL21(DE3) transformed with plasmids encoding the proteins (Addgene #257844, #257845 or #257846) were grown in LB media supplemented with 50 µg/mL kanamycin at 37°C until they reached OD600 = 0.8-0.9. The expression was induced by adding 0.25 mM IPTG and 1 mM MgCl_2_ and the cultures were grown overnight at 18°C. After harvesting, the bacteria were resuspended in Ni buffer A (50 mM HEPES pH 7.5, 500 mM NaCl, 20 mM Imidazole, 0.5 mM TCEP), lysed using cell disruptor homogeniser (Constant Systems) and centrifuged at 4°C for 45 min at 50000 xg. The lysate was then filtered through a 0.45 µm syringe filter, loaded on HisTrap FF 5 mL column (Cytiva) and eluted with Ni buffer B (50 mM HEPES pH 7.5, 500 mM NaCl, 500 mM Imidazole, 0.5 mM TCEP). For purification of untagged proteins, proteases were added at 1:100 ratio (TEV protease for addgene #257844 and Ulp1 protease for #257846) and the eluate was then dialysed overnight at 4°C against buffer containing 20 mM HEPES pH 8.0, 200 mM NaCl. The next day the cleaved tag was removed by passing the protein through HisTrap FF 5 mL column and collecting the unbound fraction. The uncleaved proteins (addgene #257844 and #257845) were dialysed after HisTrap purification against IEX buffer A containing 20mM HEPES pH 7.5, 20mM NaCl, loaded on HiTrapQ 5 mL column (Cytiva) and eluted with a gradient of IEX buffer B (50 mM HEPES pH 7.5, 500 mM NaCl, 0.5 mM TCEP). Both tagged and cleaved proteins were further purified on size exclusion column 16/600 GL Superdex 75 (Cytiva) equilibrated with SEC buffer (20 mM HEPES pH 7.5, 100 mM NaCl, 1 mM TCEP). The protein containing fractions were pooled, concentrated, snap frozen in liquid nitrogen, and stored at −80°C

#### Purification of FKBP12 F36V

FKBP12 F36V (dTAG) was purified based on a published protocol^19^. pGEX-6P-FKBP12 F36V plasmid was generated by PCR amplification of FKBP12 F36V and Gibson cloning into pGEX-6P vector digested with BamHI and XhoI restriction enzymes. The resulting construct was transformed in *E. coli* BL21(DE3), plated on LB agar plates with 100 µg/mL carbenicillin and incubated overnight at 37°C. The following day a single colony was inoculated in LB with 100 µg/mL carbenicillin and incubated overnight at 37°C with shaking at 180 rpm. The cultures were then diluted 1:50 in fresh LB with carbenicillin and grew at 37°C with shaking at 180 rpm until the culture reached OD_600_ = 0.9. Then IPTG was added to the cultures to a final concentration of 0.1 mM, and the culture was continued for another 3 h. The bacteria were then collected by centrifugation for 20 min at 4200 xg. The pellet was resuspended in GST buffer (HEPES pH 8.0 25 mM, NaCl 250 mM, TCEP 1 mM) with cOmplete EDTA-free protease inhibitors cocktail (Roche, # 4693132001) and stored at −20°C until further processing. Before purification the pellets were thawed and incubated for 30 minutes with benzonase. The bacteria were lysed using cell disruptor homogeniser (Constant Systems) and centrifuged at 4°C for 45 min at 50000 xg. The lysate was then filtered through a 0.45 µm syringe filter and incubated for 3 h in a gravity column with Glutathione agarose preequilibrated in GST buffer. The resin was then washed twice with 20 CV of GST buffer and resuspended in 4 CV of GST buffer with 1 mg of GST-PreScission protease and incubated overnight at 4 °C with agitation. The following day, a protein flowthrough containing cleaved FKBP12 F36V was collected and concentrated with Amicon Ultra Centrifugal Filter 3 kDa MWCO (Merck, #UFC9003) to 2 mL and further purified on Superdex S75 16/600 column in SEC buffer (HEPES pH 8.0 25 mM, NaCl 150 mM, TCEP 1 mM). The protein containing fractions were pooled, concentrated, snap frozen in liquid nitrogen and stored at −80 °C.

#### Cy5 protein labelling

Recombinant FKBP12 F36V was labelled with sulfono-Cy5 based on previously published protocol^36^. Briefly, 300 µg of purified protein was mixed with sodium bicarbonate at 100 mM and 75 µg of sulfono-Cy5-NHS ester (MedChemExpress #HY-D0819) in DMSO at final DMSO concentration of 10% and molar ratio 4:1 dye to protein. The sample was incubated for 1 hour at room temperature. The sample buffer was then exchanged to HEPES pH 8.0 25 mM, NaCl 150 mM, TCEP 1 mM using a Zeba Spin Desalting Column (Thermo Scientific, #89882) according to manufacturer’s instructions to remove un-reacted dye. The degree of labelling (DOL = 0.4) was calculated based on absorbance measurement at 280 nm (for protein concentration) and 650 nm (Cy5 concentration). The sample was then aliquoted, flash frozen in liquid nitrogen and stored at −80 °C.

#### CoraFluor 1 antibody labelling

Antibody labelling with CoraFluor 1 was performed according to the published protocol^37^. Anti-6X His tag antibody (Abcam, #ab18184) was buffer exchanged into antibody reaction buffer (100 mM sodium carbonate, 0.05% Tween-20) using a Zeba Spin Desalting Column (Thermo Scientific, #89882) according to manufacturer’s instructions. Then 100 µg of the antibody was added directly to a vial containing 20 µg of CoraFluor 1 amine reactive reagent (Biotechne Tocris #7920)^35^ and the sample was incubated for 1 h at room temperature. The sample was then exchanged on a Zeba Spin Desalting Column into the storage buffer (PBS, 0.05% Tween-20). The degree of labelling (DOL = 2.8) was calculated based on antibody absorbance at 280 nm and CoraFluor 1 absorbance at 340 nm measured with Nanodrop spectrophotometer as described^37^. The glycerol was added to the sample to the final concentration of 50%, the antibody was aliquoted, flash frozen in liquid nitrogen and stored at −80 °C.

#### Fluorescence Polarisation assay

Fluorescence polarisation assay was performed based on previously published protocols^27^. The protein concentration for the displacement assay was established by titrating Brd4 BD2 (333-459) L387A (#addgene 257845, TEV-cleaved) against 10 nM concentration of tracer MR133 (ET-JQ1-PEG₃-sCy5)^27^. The titration curve was plotted in GraphPad Prism (Fig S27). Based on the titration curve, tracer K_d_ was calculated using 4-parameter sigmoidal curve fitting and protein concentration corresponding to EC_60_ was used for following displacement experiments. For displacement experiments, 150 nM Brd4 BD2 (333-459) L387A (BromoTag) was mixed with 10 nM tracer in FP buffer (20 mM HEPES pH 7.5, 150 mM NaCl, 0.1 mM TCEP, 1 mg/mL BSA and 0.1% Tween-20). The reaction mix for determination of ternary affinity contained additionally 30 µM of FKBP12 F36V (dTAG). The reaction mix was then dispensed in a 384-well black plate at 10 µL per well. Each plate contained control wells with free tracer (10 nM tracer in buffer with or without 30 µM of FKBP12 F36V). Compounds were dispensed in the plates using Echo 550 liquid handler at 9 concentrations ranging from 30 µM to 0.75 nM and DMSO was backfilled to the final concentration of 2%. Each experiment included ET-JQ1-OMe ligand as a positive control for tracer displacement and DMSO only wells. The plate was centrifuged and after 30 minutes of incubation at room temperature in darkness, fluorescence polarisation was measured in PheraStar FSX plate reader (BMG LABTECH) with excitation and emission wavelength of 590 nm and 675 nm respectively and settling time of 0.2 s. The gain was adjusted against wells with free tracer. The experiment was performed in 3 biological replicates with technical duplicates for each datapoint (except for compounds **1e**, **2d**, and **EtJQ1** quantified from 6 replicates, **1h**, **1i**, **1l**, **1m** which were quantified from 2 biological replicates and **2b** and **2g** where 2 biological replicates were analysed in ternary binding mode). The data was plotted in GraphPad Prism, and IC_50_ values were determined using 4-parameter sigmoidal curve fitting. The values were then converted to K_d_ using a displacement binding model as described previously^38^. The compound cooperativity factor α was calculated as ratio of binary and ternary K_d_ values.

#### TR-FRET ternary complex formation assay

TR-FRET ternary complex formation assay was developed based on previously published protocol^32^. Briefly, 50 nM of His_6_-Brd4 BD2 (333-459) L387A (addgene #257845) or His_6_-Brd4 BD2 (351-459) L387A/E438C (addgene #257844) was mixed with 50 nM sulfo-Cy5-labelled FKBP12 F36V and 2 nM CoraFluor1-labelled anti-His antibody in a TR-FRET buffer (20 mM HEPES pH 7.5, 100 mM NaCl, 0.1 mM TCEP, 0.5 mg/mL BSA and 0.05% Tween-20). The reaction mix was then dispensed in a 384-well black plate at 10 µL per well. Compounds were dispensed in plates using Echo 550 liquid handler at 9 concentrations ranging from 30 µM to 0.75 nM and DMSO was backfilled to the final concentration of 1%. The plate was centrifuged, incubated for 30 min at room temperature in darkness and measured in PheraStar FSX plate reader (BMG LABTECH) with fluorescence excitation wavelength of 337 nm and dual emission at 620/650 nm, with integration time between 100 and 500 µs. The plates with BromoCatch protein were read at 30, 60, 120, 180, and 240 minutes incubation times, until the signal stabilisation was observed. The experiment was performed as 3 biological replicates (except for compounds **3a**, **3b**, and BromoCatch experiments for which 2 biological replicates were quantified) with technical duplicates for each datapoint. Data was plotted as TR-FRET ratio normalised to signal from wells containing DMSO control and analysed in GraphPad Prism. The maximal signal (TR-FRET max) and the concentration of compound at which maximal signal was observed (EC_MAX_) were calculated by fitting a bell-shaped curve equation into data points.

#### Detection of covalent labelling by intact mass spectrometry

Brd4-BD2 (333-459) L387A/E438C (addgene #257846, Ulp1-cleaved) was incubated at 20 µM with 20 µM of MR116^27^ or **4a**, or **4b**, or with 2% DMSO. The incubation was carried out in a buffer containing 25 mM HEPES pH 7.5 and 150 mM NaCl and 0.1 mM TCEP for 1 h at room temperature. The samples were then transferred to 4 °C, separated on a ZORBAX 300SB-C3 column in 10-95% gradient of acetonitrile with 0.05% TFA for 25 minutes, and analysed using Agilent 6135C single quadrupole InfinityLab Pro iQ Series Mass Detect. Fragmentor voltage was 220 V, and the capillary voltage was 4000 V. The mass spectrometer acquired full scan spectra at m/z 700-2500 in positive scan mode. Protein spectra were deconvoluted using Agilent LC/MSD OpenLab software.

### Cell Culture

#### Mammalian

Human embryonal kidney cells 293 (ATCC, Cat #CRL-1573) and human osteosarcoma U2OS (ATCC, Cat# HTB-96) cells were cultured in DMEM (Life Technologies) with 10% FBS (Thermo Fisher Scientific), 2 mM L-glutamine (Lonza) and 1% streptomycin/penicillin (Lonza). All cell lines were maintained at 37°C and under 5% CO_2_ in a humidified tissue culture incubator. All cell lines were verified to be free of mycoplasma contamination before conducting any experiment.

#### Leishmania

A clonal *Leishmania donovani* line, *Ld*BOB (derived from MHOM/SD/62/1S-CL2D), was used throughout this study. Promastigotes were maintained at 28 °C in M199 medium supplemented with 10% (v/v) heat-inactivated foetal bovine serum, adjusted to pH 7.4. Cultures were maintained in logarithmic growth phase (1 to 2 × 10⁷ cells/mL) by routine passage, as previously described^39^. Wild-type *Ld*BOB promastigotes were used as the parental line for all transfections reported here. Engineered lines were maintained in the same medium supplemented with 10 µg/mL nourseothricin (Jena Bioscience).

#### Plasmids

For production of retroviral vectors, the following were cloned into pBABED-puromycin plasmids: FLAG-5Gly-dTAG (DU77483), HA-5Gly-dTAG-5Gly-PP5C (DU79159), HA-5Gly-dTAG-5Gly-PPP2CA (77920), FLAG-5Gly-dTAG-5Gly-PPP4C (DU76996). For the NanoBRET and target engagement assay in mammalian cells, the following constructs were cloned into pcDNA5: NanoLuciferase(NanoLuc)-5Gly-dTAG (DU83499), NanoLuc-5Gly-BromoTAG (DU83500), dTAG-5Gly-NanoLuc (DU83490), BromoTAG-5Gly-NanoLuc (DU83503), HaloTAG-5Gly-dTAG (DU83502), HaloTAG-5Gly-BromoTAG (DU83501), dTAG-5Gly-HaloTAG (DU83504), BromoTAG-5Gly-HaloTAG (DU83491), BromoCatch-HaloTag (DU79688). For CRISPR/Cas9 gene editing, the following guide RNAs (gRNA) and donor cDNAs were used: single gRNA (DU69426), bromoTAG-IRES2-GFP donor (DU74450). For the NanoBRET assay in *Leishmania* cells, the NanoLuc- and HaloTAG-fusion constructs listed above were subcloned into the pIR1-SAT vector (kindly provided by Professor Susan Wyllie), via XmaI/XbaI and NheI/AflII sites. All primers used to generate the Leishmania related constructs are listed in Table S4A-D. The eight resulting dual-cassette constructs were sequenced-verified in full. Constructs were then linearised with SwaI prior to transfection to direct integration at the ribosomal RNA locus to generate parasite lines that stably express both fusion partners. Mammalian constructs including information regarding their cloning strategy are available to request from the MRC-PPU Reagents and Services webpage (http://mrcppureagents.dundee.ac.uk), if the unique identifier (DU) numbers are provided or are available upon direct request

#### Retroviral generation of stable cell lines

Stable cell lines were generated by retroviral transduction, as described previously^25, 26^. Briefly, a pBabeD vector carrying the cDNA of interest (6 μg) was co-transfected with pCMV5-GAG/POL (3.8 μg) and pCMV5-VSV-G plasmids (2.2 μg) (Clontech) in a 10-cm dish of ∼60% confluent 293FT cells using PEI. 24h post-transfection, media was changed and retroviral particles harvested 48 h post-transfection. After passage through a 0.45 µm filter, this supernatant was added to target cells together with 10 μg/mL polybrene (Sigma-Aldrich). Transduced cells were selected with 2 μg/mL puromycin (Sigma-Aldrich) for 48 h after retroviral particle addition.

#### Generation of CRISPR knock in cell lines

The CRISPR/Cas9 genome editing system was used to generate KI TFEB^bromoTAG/bromoTAG^ U2OS cells, as described previously^26^. In brief, U2OS cells were transfected with the single gRNA vector (1 μg) and donor plasmid carrying the bromoTAG-IRES2-GFP KI cassette flanked by TFEB homology arms (3 μg) indicated above. Cells were selected with 2 μg/mL puromycin for 48 hrs, one day post transfection. To acquire single-cell clones, singular GFP-positive cells were plated in 96 well plates coated with 1% (w/v) gelatin by fluorescence-activated cell sorting (FACS) using an Influx cell sorter (Becton Dickinson). Isolated clones were expanded, and successful knock in of bromoTAG cDNA confirmed by both Western blotting and genomic DNA sequencing.

#### Generation of stable *Leishmania* cell lines

For each transfection, 2 × 10⁷ logarithmic-phase promastigotes were pelleted at 1,912 g for 5 min at room temperature, resuspended in 100 µL Nucleofector solution (Amaxa Human T Cell Nucleofector kit, Lonza) and combined with 10 µL linearised DNA (approximately 4 µg). Cells were electroporated using programme V-033 and transferred immediately into 12 mL pre-warmed medium at 28 °C. A mock transfection receiving sterile water in place of DNA was processed in parallel. Nourseothricin was added to 10 µg/mL 24 h after transfection, and resistant populations were expanded and cloned by limiting dilution at 0.33 cells per well.

### Cell lysis

#### Mammalian

Cells were harvested by washing twice with PBS and scraping into ice-cold lysis buffer containing 50mM TrisHCl (pH 7.4), 1 mM EDTA, 1mM EGTA, 270mM Sucrose, 1% NP-40, 1 mM PMSF, 10 mM β-glycerophosphate, 1 mM sodium fluoride, 1 mM sodium orthovanadate and 1x complete protease inhibitor cocktail (Roche). After 20 min on ice, lysates were clarified by centrifugation at 20,000 x g for 15 min at 4°C. Protein concentrations were determined using Bradford protein assay.

#### Leishmania

Promastigotes in logarithmic growth phase were counted and harvested by centrifugation at 1,912 g for 10 min at 4 °C, washed in 1 ml PBS and recentrifuged. After complete removal of the supernatant, pellets were resuspended in PBS and lysed by addition of an equal volume of 2× LI-COR sample buffer, giving a final composition of 250 mM TRIS (pH 8.5), 1% (w/v) SDS, 0.4 mM EDTA, 10% (w/v) glycerol, 0.05% (w/v) Orange G and 100 mM DTT, at 5 × 10^5^ cell equivalents per 20 µL. Lysates were vortexed, heated at 50 °C and stored at −20 °C. Before electrophoresis, samples were reheated at 50 °C for 20 min and treated with 0.2 µL DNase per sample to reduce viscosity. Samples were normalised by cell number rather than protein concentration, as parasites were lysed directly into SDS-containing buffer.

### Immunoblotting

#### Mammalian

Denatured and reduced cellular lysates containing equal amounts of protein were subjected to SDS-PAGE and Western blotting onto nitrocellulose membranes. After blocking in 5% (w/v) milk in TBS-T (20 mM Tris, 150 mM NaCl, 0.1% Tween-20), membranes were incubated with the indicated primary antibodies overnight at 4°C. Membranes were then washed 3 × 10 min in TBS-T subsequently incubated with HRP-conjugated secondary antibody followed by 3 × 10 min washes in TBS-T. Signal detection via chemiluminescence or fluorescence detection was performed using ChemiDoc imaging system (Bio-Rad).

#### Leishmania

Denatured and reduced lysates were resolved on NuPAGE 4 to 12% Bis-Tris gels in 1× MOPS SDS running buffer at 200 V for 50 min, alongside Precision Plus Protein All Blue standards (Bio-Rad), and transferred onto nitrocellulose membranes by dry transfer using the iBlot 2 system (Thermo Fisher Scientific) at 25 V for 7 min. Membranes were blocked for 30 min in LI-COR blocking buffer (50 mM Tris-HCl pH 7.4, 150 mM NaCl, 0.25% (w/v) BSA, 0.05% (w/v) Tween-20, 0.05% (w/v) sodium azide, 2% (w/v) fish skin gelatin), with blocking and wash steps performed using the SNAP i.d. 2.0 vacuum system (Merck Millipore). Each membrane was incubated with the indicated primary antibodies overnight at 4 °C. Membranes were then washed 3 × in PBS-T (PBS, 0.1% Tween-20), incubated with IRDye-conjugated secondary antibodies and washed a further 3 × in PBS-T. Signal detection via near-infrared fluorescence was performed using the Odyssey imaging system (LI-COR Biosciences). Antibodies, dilutions and incubation conditions are listed in Table S2.

#### NanoBRET target engagement assay

HEK293 cells (ATCC) were grown in DMEM GlutaMAX (High glucose; Gibco) supplemented with 10% fetal bovine serum (FBS; Thermo Fisher) and kept in a humidified incubator at 37°C and 5% CO_2_. Cells were STR profiled and routinely tested for mycoplasma contamination and all the procedures were performed in a microbiological safety cabinet. For tracer titration experiments (Fig. S28), cells were transiently transfected with NanoLuc-dTAG or dTAG-NanoLuc construct and promoterless carrier DNA in 1:9 ratio. The following day the media was changed, and the experiment was performed 48 h after transfection. Cells were replated at 1.2·10^4^ cells per well in a white non-binding 96-well plates (Corning #3600) in phenol-free OptiMem (Gibco) with or without compound **1g –ve** added to the final concentration of 30 µM. Then dTAG-tracer (T1) (Fig. S2) was added in a 4-fold dilution series from 10 µM to 2.4 nM. The cells for live mode measurement were kept in an incubator protected from light for 2 h. For permeabilised mode measurement, digitonin was added to the wells to final concentration of 200 µg/mL and the cells were kept for 2 h at room temperature protected from light.

NanoBRET substrate and inhibitor (Promega #N2161) were prepared according to manufacturer’s instruction and added to the cells. Cells were incubated for 5 minutes with shaking and donor and acceptor signals were measured using Pherastar FSX (BMG LABTECH) in a dual luminescence detection mode at 450 and 610 nm. The BRET ratio was calculated by dividing acceptor signal by donor signal and normalising to DMSO control wells. The EC_80_ was calculated using 4-parameter sigmoidal curve fitting into the data acquired in three biological replicates, and the resulting concentrations were used in a tracer displacement experiments. dTAG-NanoLuc construct was selected for the following experiments based on the higher assay window (Fig. S28). For tracer displacement experiments, compounds were stamped in white non-binding 96-well plates using Echo 550 liquid handler at 4-fold dilution titration series from 10 µM to 9 nM and the DMSO was backfilled to 200 nL. After dispensing the compounds, 5 µL of 20x concentrated tracer was added to the wells so that the final concentration was 670 nM and 200 nM for live and permeabilised mode measurement respectively and the final DMSO concentration was 1.2%. Cells transfected with dTAG-NanoLuc construct were then dispensed into the plates at 1.2·10^4^ cells per well using Combi liquid dispenser (Thermo Fisher Scientific). For permeabilised mode measurement digitonin was added to the cells to 200 µg/mL. Cells incubation and signal detection were performed as described above. The BRET ratio was normalised to DMSO-treated control. The IC_50_ values were calculated using 4-parameter sigmoidal curve fitting using GraphPad Prism. All compounds were measured in technical duplicates and three biological triplicates (n = 3) except for compounds **1f**, **1g**, **1h**, **2g** and **4a** where 4 biological replicates were analysed in live mode, and **1g-ve** with 4 biological replicates in both live and permeabilised modes. The relative bioavailability (RBA) was calculated as ratio of live vs. permeabilised mode IC_50_ values^33^.

### NanoBRET Ternary Complex Assay

#### HEK293 cells

For the NanoBRET assay in mammalian cells, HEK293 were transiently transfected with the indicated combinations of pcDNA5 constructs encoding either a NanoLuficerase- (0.125ug DNA/6 well) or HaloTAG-fusion protein (1.25ug DNA/6 well) using Lipofectamine2000 (Thermo). Transfected cells were used the following morning.

#### Leishmania cells

For the nanoBRET assay in *Leishmania* cells, stable cell lines constitutively expressing both a NanoLuciferase- and a HaloTAG-fusion protein generated above were used.

#### General Assay procedure

Cells of the indicated lines were supplemented either with Halo-618-Ligand or DMSO as per the manufacturer’s instructions (Promega, N1821). 0.8 × 10^4^ mammalian cells or 4 × 10^6^ *Leishmania cells* per well were seeded into 384-well assay plates. Test compounds or DMSO control were stamped using the Echo dispensing system into the assay plates (Greiner 781080) prior to cell plating. The next day, NanoBRET substrate was added according to the manufacturer’s instructions and the luminescence/fluorescence was detected within 10 min of substrate addition (BMG Labtech Pherastar FSX, LUM 450-80 610 LP). The BRET ratio was then calculated and transformed to mBU.

#### Initial 3-point screen

For this initial screen, the compound library layout was stamped twice per plate in technical triplicate, with one cell line analysed per plate. Using the Viafill dispensing system (INTEGRA), one side of the plate was then seeded with cells that were supplemented with Halo-618-Ligand (experimental condition), while the other was used as a noLigand control where the cells were supplemented with DMSO to account for potential interference with the fluorescence or luminescence signal by the compounds. The BRET ratio was then calculated, the noLigand control ratio subtracted, and the values plotted as a fold of DMSO using Excel.

#### Dose-response curves

For the dose-response curves, selected compounds were analysed in the best-performing cell lines only (HEK293: cell line 4; *Leishmania*: cell line 8). The noLigand control condition was not included. The compound concentrations ranged from 30 to 0.115 µM plus DMSO control in technical duplicates. Cells were added manually using a multichannel pipette. BRET ratios were calculated as described above and are shown as averages of three biological replicates. Data were analysed in Excel and GraphPad Prism.

#### Cell viability assay

Cells of the indicated lines were seeded into 384-well assay plates in 50 µL assay medium (Opti-MEM I Reduced Serum Medium, no phenol red, 4% FBS) and incubated with test compounds, DMSO or MG132 at the indicated concentrations. Resazurin was added to each well to a final concentration of 50 µM and fluorescence measured after a further 3 to 4 h incubation (BMG Labtech Pherastar FSX, excitation 528 nm, emission 590 nm). Values are expressed as growth % of DMSO.

For the 72h initial library screen, 0.2 × 10^4^ mammalian cells/well or 1 × 10⁵ *Leishmania* cells/well were seeded and exposed to compound in technical quadruplicate. For viability determined alongside NanoBRET, 0.8 × 10^4^ mammalian cells/mL or 4 × 10⁶ *Leishmania* cells/mL were seeded and incubated with compound for 24 h, and resazurin was added directly to the assay plates once the NanoBRET readout had been captured. Two (mammalian) and three (Leishmanis) biological replicates were performed on plates that had received NanoLuciferase substrate, and a third/fourth without prior substrate addition.

