## Supplementary File for "Reversible and covalent Bromo-dTAG heterodimerizers for chemical genetic exploration of induced proximity concepts"

Email: w.farnaby@dundee.ac.uk; g.sapkota@dundee.ac.uk; a.ciulli@dundee.ac.uk; m.derycker@dundee.ac.uk

#### Contents

Supplementary Figures and Data ... 3

- Figure S1. Synthetic strategy for generation on BromoTAG-dTAG compounds. ... 3
- Figure S2. Chemical structures of dTAG negative control (1g -ve) and dTAG tracer (T1) compounds. ... 4
- Figure S3. BromoTag fluorescence polarisation tracer displacement experiment in binary and ternary mode, compounds 1a-1d. ... 5
- Figure S4. BromoTag fluorescence polarisation tracer displacement experiment in binary and ternary mode, compounds 1e-1h. ... 6
- Figure S5. BromoTag fluorescence polarisation tracer displacement experiment in binary and ternary mode, compounds 1i-1m. ... 7
- Figure S6. BromoTag fluorescence polarisation tracer displacement experiment in binary and ternary mode, compounds 2a-2d. ... 8
- Figure S7. BromoTag fluorescence polarisation tracer displacement experiment in binary and ternary mode, compounds 2e-3b. ... 9

Figure S8. BromoTag fluorescence polarisation tracer displacement experiment in binary and ternary mode of Et-JQ1-OMe. ... 10

Figure S9. TR-FRET assay measuring ternary complex formation between BromoTag and dTAG, compounds 1a-e. ... 11

Figure S10. TR-FRET assay measuring ternary complex formation between BromoTag and dTAG, compounds 1f-1j. ... 12

Figure S11. TR-FRET assay measuring ternary complex formation between BromoTag and dTAG, compounds 1k-2b. ... 13

Figure S12. TR-FRET assay measuring ternary complex formation between BromoTag and dTAG, compounds 2c-2g. ... 14

Figure S13. TR-FRET assay measuring ternary complex formation between BromoTag and dTAG, compounds 3a and 3b. ... 15

Figure S14. dTAG target engagement experiment in live and permeabilised modes with tracer displacement, compounds 1a-1d. ... 16

Figure S15. dTAG target engagement experiment in live and permeabilised modes with tracer displacement, compounds 1e-1g. ... 17

Figure S16. dTAG target engagement experiment in live and permeabilised modes with tracer displacement, compounds 1h-1k. ... 18

Figure S17. dTAG target engagement experiment in live and permeabilised modes with tracer displacement, compounds 1l-2c. ... 19

Figure S18. dTAG target engagement experiment in live and permeabilised modes with tracer displacement, compounds 2c-2g. ... 20

Figure S19. dTAG target engagement experiment in live and permeabilised modes with tracer displacement, compounds 3a-4b. ... 21

Figure S20. dTAG target engagement experiment in live and permeabilised modes with tracer displacement by 1g –ve. ... 22

Figure S23. Recruitment of TFEB-dTAG alone does not lead to the dephosphorylation of TEB-bromoTAG. ... 25

Figure S25. TR-FRET assay measuring ternary complex formation between BromoCatch (His-Brd4 BD2 (351-459) L387A/E438C and dTAG induced by compounds 1b, 1c, 1i, 4a and 4b. ... 27

Figure S26. Direct comparison of cellular ternary complex formation of the BromoCatch-dTAG probes. ... 28

Figure S27. Optimisation of fluorescence polarisation experiment. ... 28

Table S1. Scoring of series 1 compounds ... 29

Table S2 Scoring of series 2 compounds. ... 29

Table S3. List of antibodies used ... 30

Tables S4A-D. Oligonucleotide primers used in this study ... 31

Synthesis Experimental ... 33

Synthesis References ... 72

NMR Spectra ... 72

### Supplementary Figures and Data

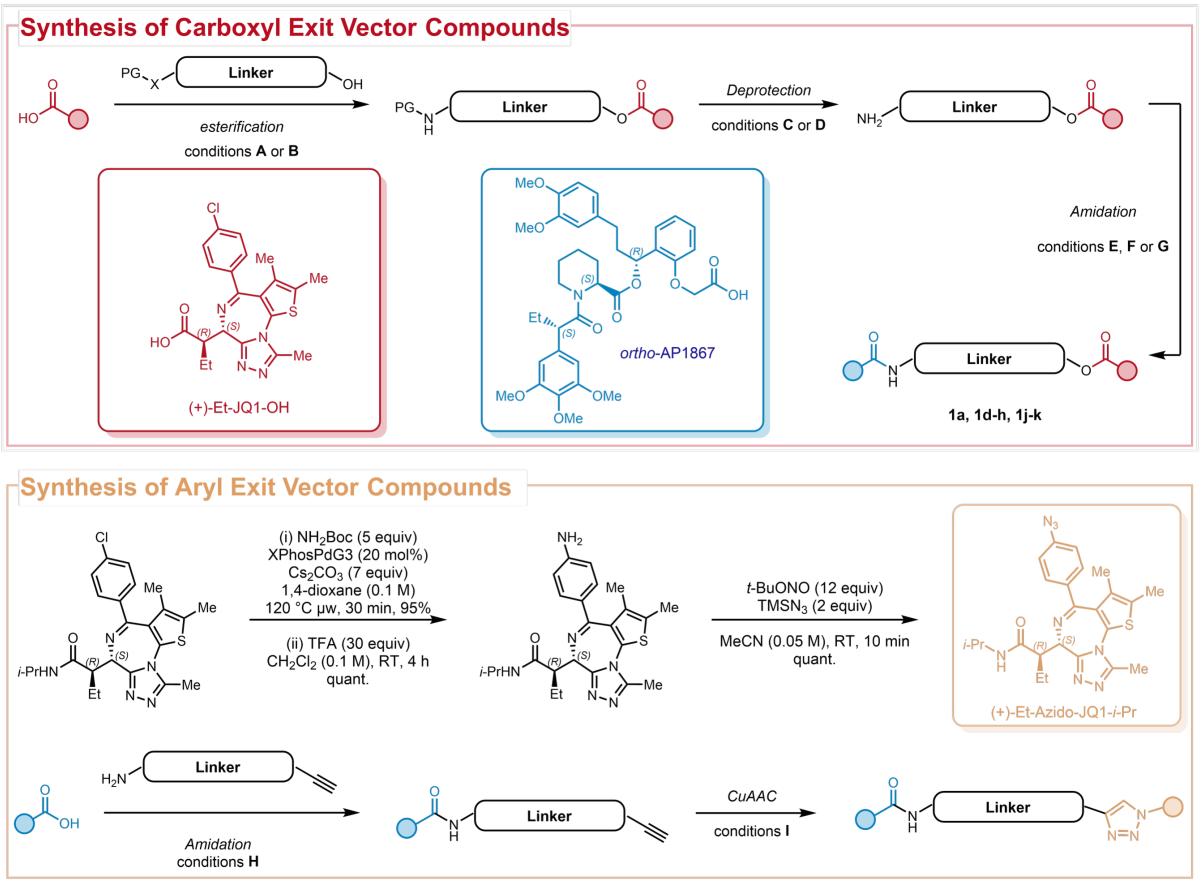

**Figure S1. Synthetic strategy for generation on BromoTAG-dTAG compounds.**

**Conditions A:** (+)-Et-JQ1 carboxylic acid, linker (1-4 equiv), DMAP (1.3 equiv), DIC (4 equiv), $CH_2Cl_2$ (0.035-0.05 M), 40 ºC, 16 h. **Conditions B:** (i) (+)-Et-JQ1 carboxylic acid, $SOCl_2$ (1.5 equiv), THF (0.05 M), RT, 3 h, (ii) linker (1-4 equiv), DMAP (1.3 equiv), DIC (4 equiv), $CH_2Cl_2$ (0.035-0.05 M), 40 ºC, 16 h. **Conditions C:** formic acid (0.02 M), RT, 16 h. **Conditions D:** 4 M HCl in 1,4-dioxane (2 equiv), $CH_2Cl_2$ (0.05 M), RT, 1 h. **Conditions E:** T3P (5 equiv), *i*-$Pr_2NEt$ (10 equiv), $CH_2Cl_2$ (0.025 M), RT, 16 h. **Conditions F:** *ortho*-AP1867 (1.0 equiv), HATU (1.75 equiv), *i*-$Pr_2NEt$ (5 equiv), DMF (0.025 M), RT, 16 h. **Conditions G:** (i) EDCI·HCl (1 equiv), NHS (1.1 equiv), DMAP (10 mol%), DMF (0.024 M), RT, 16 h, (ii) linker (2.8 equiv), *i*-$Pr_2NEt$ (3.1 equiv), DMF (0.01 M), RT, 16 h. **Conditions H:** HATU (1.5 equiv), *i*-$Pr_2NEt$ (3 eq.), DMF (0.1-0.25 M), RT, 1.5 h. **Conditions I:** $CuSO_4$ (0.5 equiv), THPTA (5 equiv), sodium ascorbate (25 equiv), DMSO/H2O (4:1, 0.05 M), RT, 16 h.

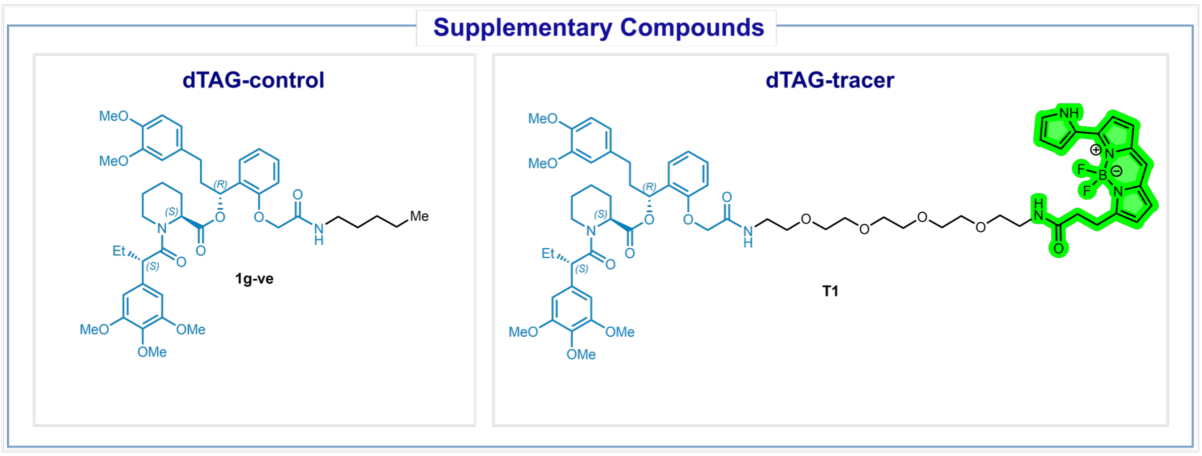

**Figure S2. Chemical structures of dTAG negative control (1g -ve) and dTAG tracer (T1) compounds.**

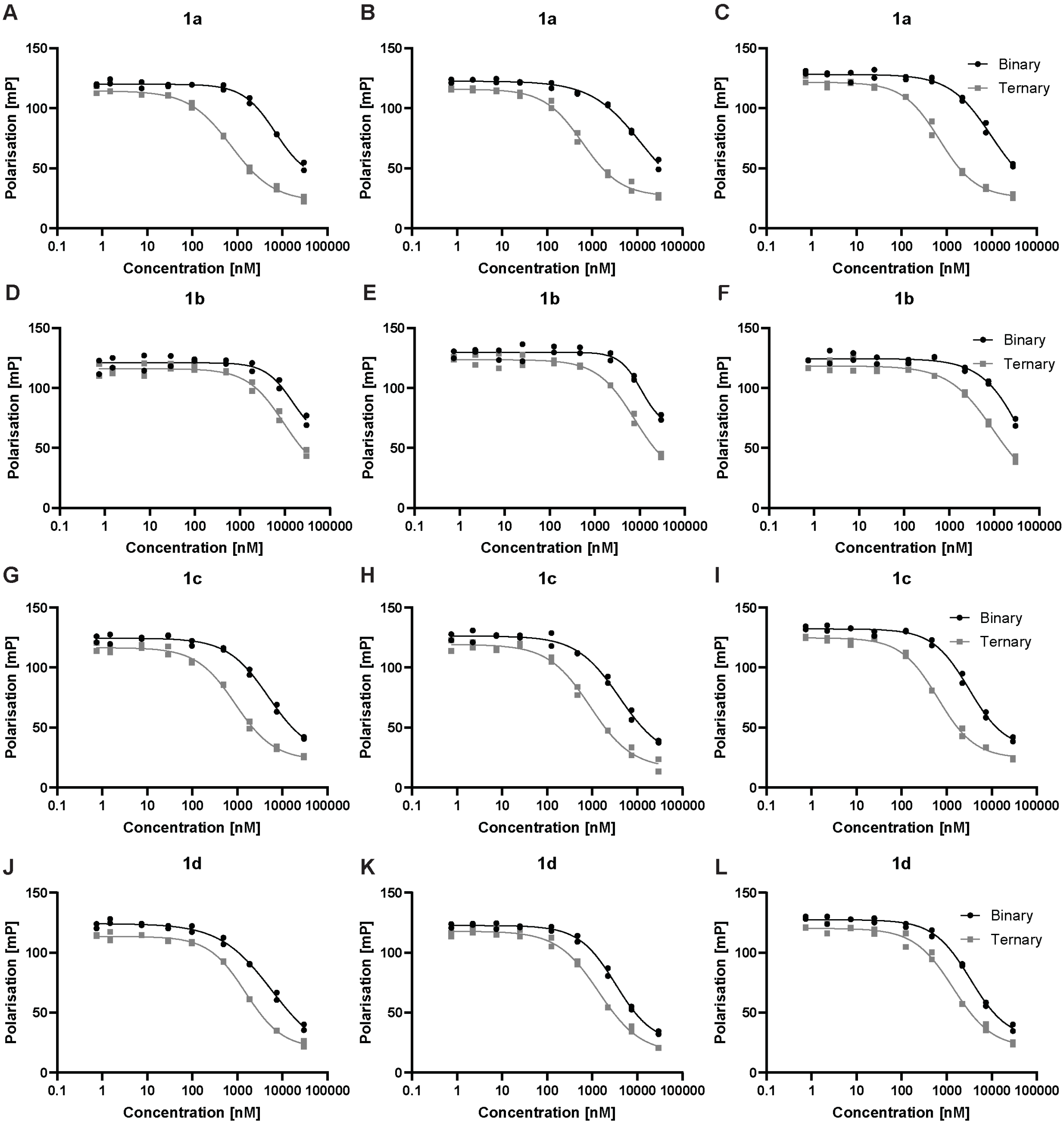

**Figure S3. BromoTag fluorescence polarisation tracer displacement experiment in binary and ternary mode, compounds 1a-1d. 1a (A - C)**, **1b (D - F)**, **1c (G - I)**, and **1d (J - L)**. Each graph represents a separate biological replicate used for $K_d$ determination and calculation of cooperative factor α. The experiments were performed with technical duplicates and each point represents a single data point acquired in the experiment. 30 µM dTAG used for ternary mode.

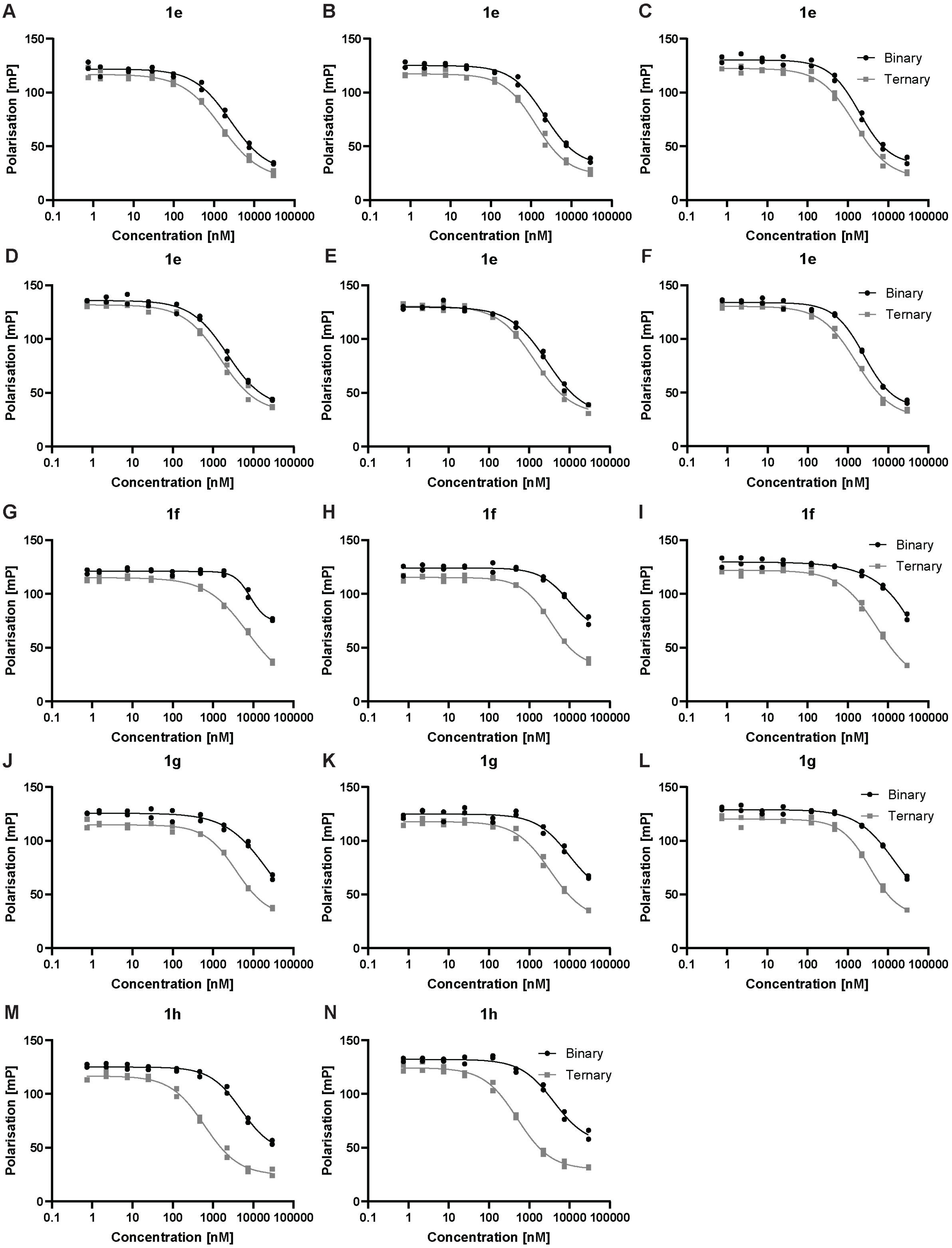

**Figure S4. BromoTag fluorescence polarisation tracer displacement experiment in binary and ternary mode, compounds 1e-1h. 1e (A - F)**, **1f (G - I)**, **1g (J - L)**, and **1h (M - N)**. Each graph represents a separate biological replicate used for $K_d$ determination and calculation of cooperative factor α. The experiments were performed with technical duplicates and each point represents a single data point acquired in the experiment. 30 µM dTAG used for ternary mode.

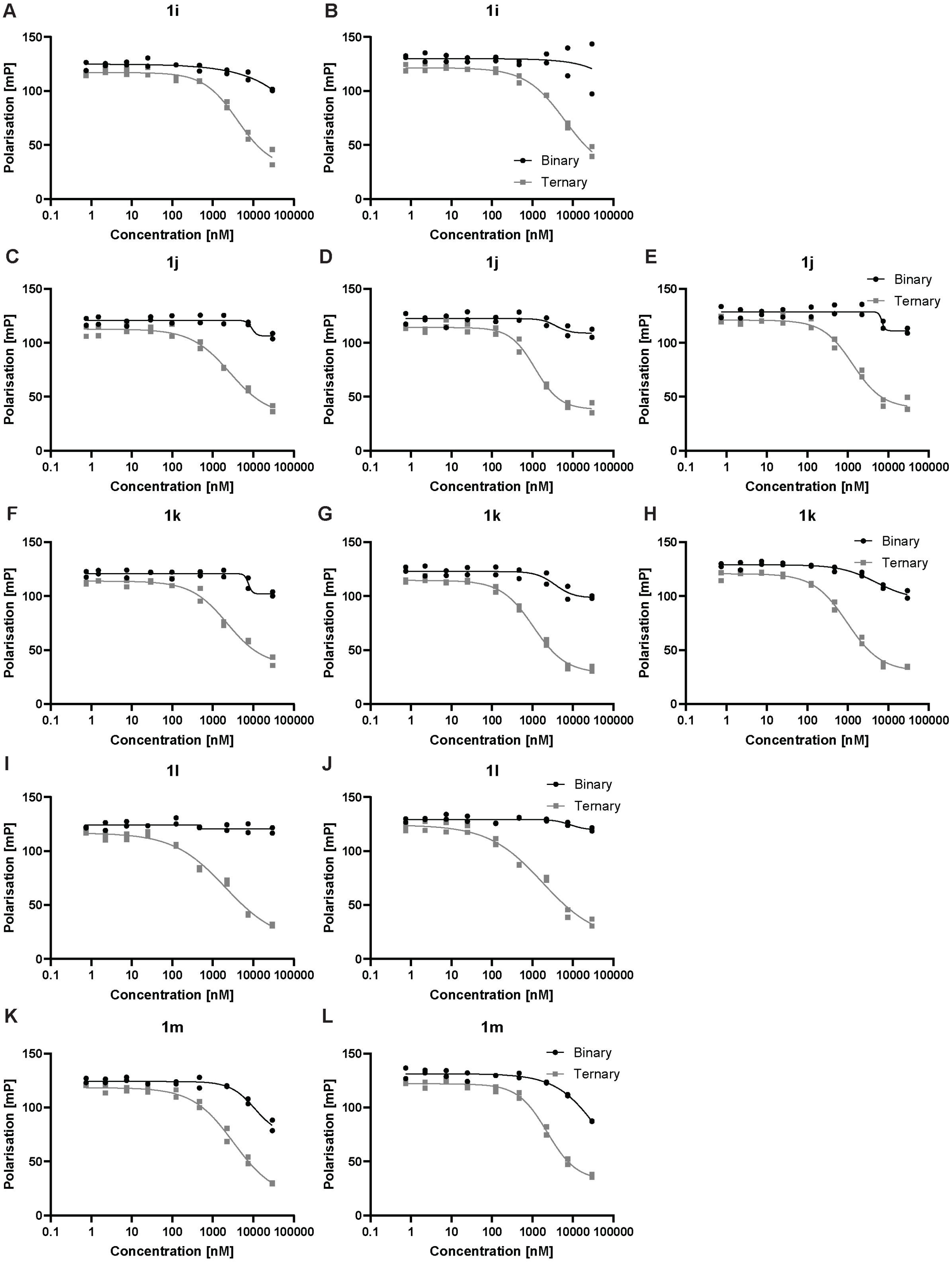

**Figure S5. BromoTag fluorescence polarisation tracer displacement experiment in binary and ternary mode, compounds 1i-1m. 1i (A - B)**, **1j (C - E)**, **1k (F - H)**, **1l (I - J)** and **1m (K - L)**. Each graph represents a separate biological replicate used for $K_d$ determination and calculation of cooperative factor α. The experiments were performed with technical duplicates and each point represents a single data point acquired in the experiment. 30 µM dTAG used for ternary mode.

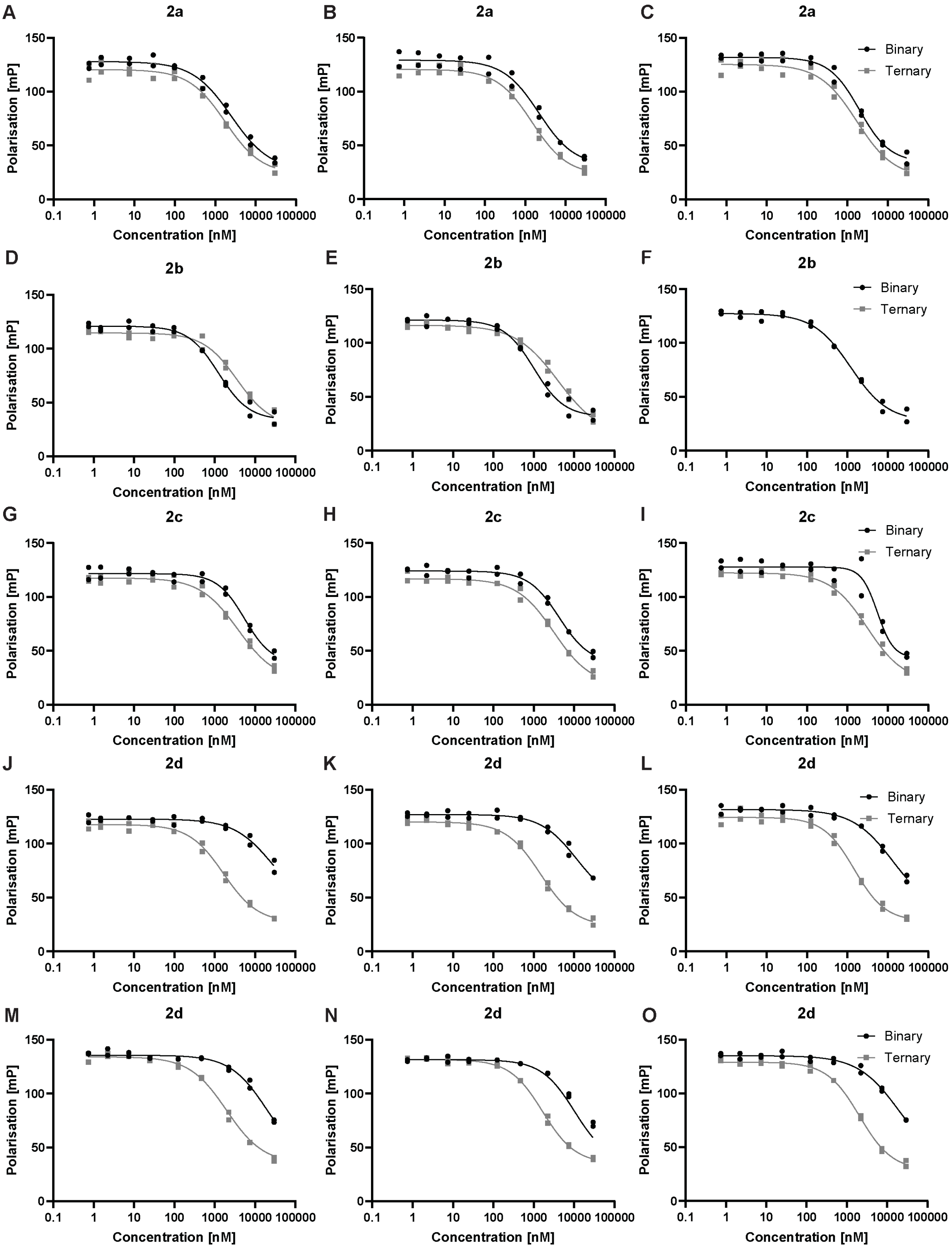

**Figure S6. BromoTag fluorescence polarisation tracer displacement experiment in binary and ternary mode, compounds 2a-2d. 2a (A - C)**, **2b (D - F)**, **2c (G - I)**, and **2d (J - O)**. Each graph represents a separate biological replicate used for $K_d$ determination and calculation of cooperative factor α. The experiments were performed with technical duplicates and each point represents a single data point acquired in the experiment.

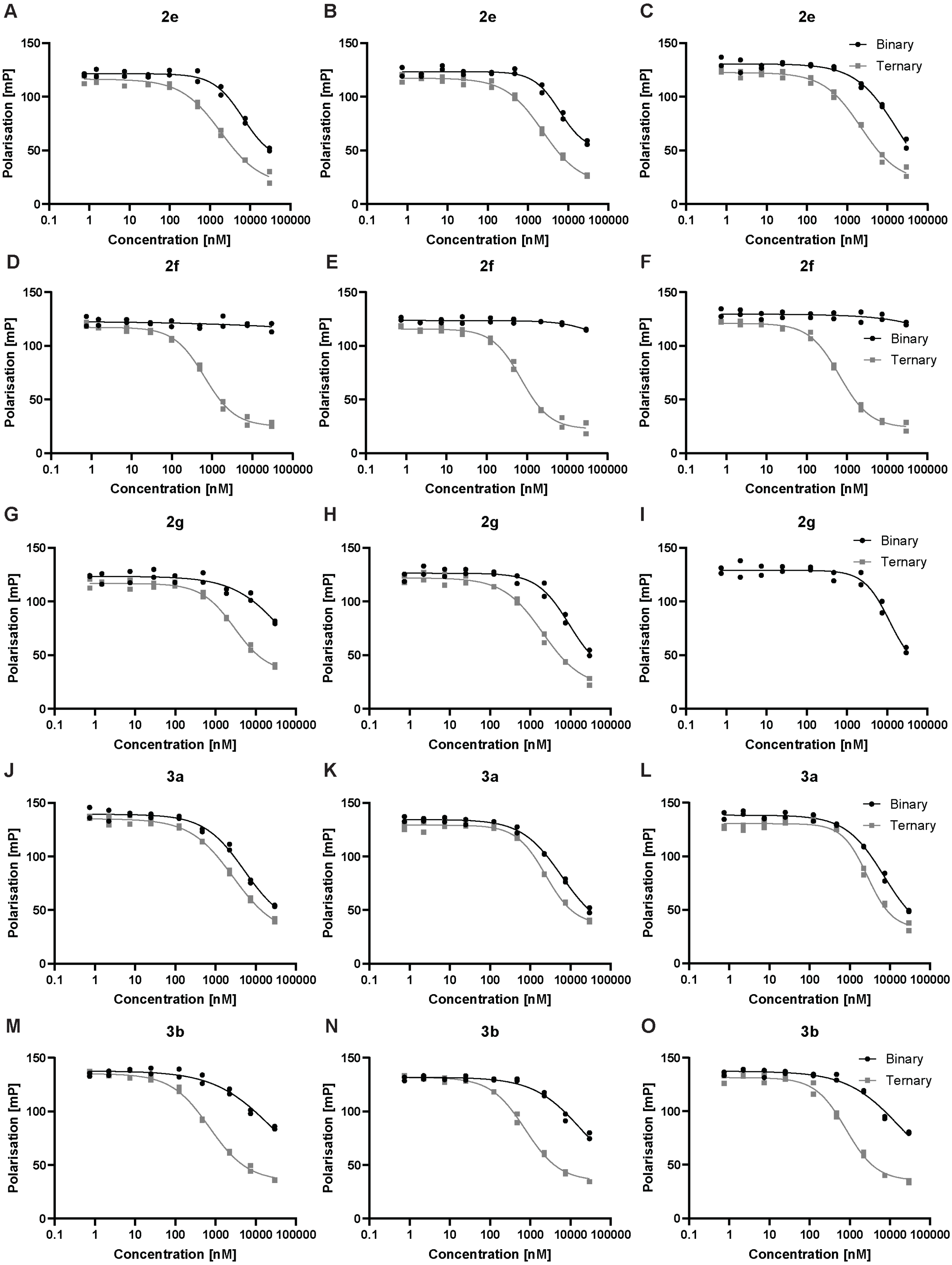

**Figure S7. BromoTag fluorescence polarisation tracer displacement experiment in binary and ternary mode, compounds 2e-3b. 2e (A - C)**, **2f (D - F)**, **2g (G - I)**, **3a (J - L)**, and **3b (M - O)**. Each graph represents a separate biological replicate used for $K_d$

determination and calculation of cooperative factor α. The experiments were performed with technical duplicates and each point represents a single data point acquired in the experiment.

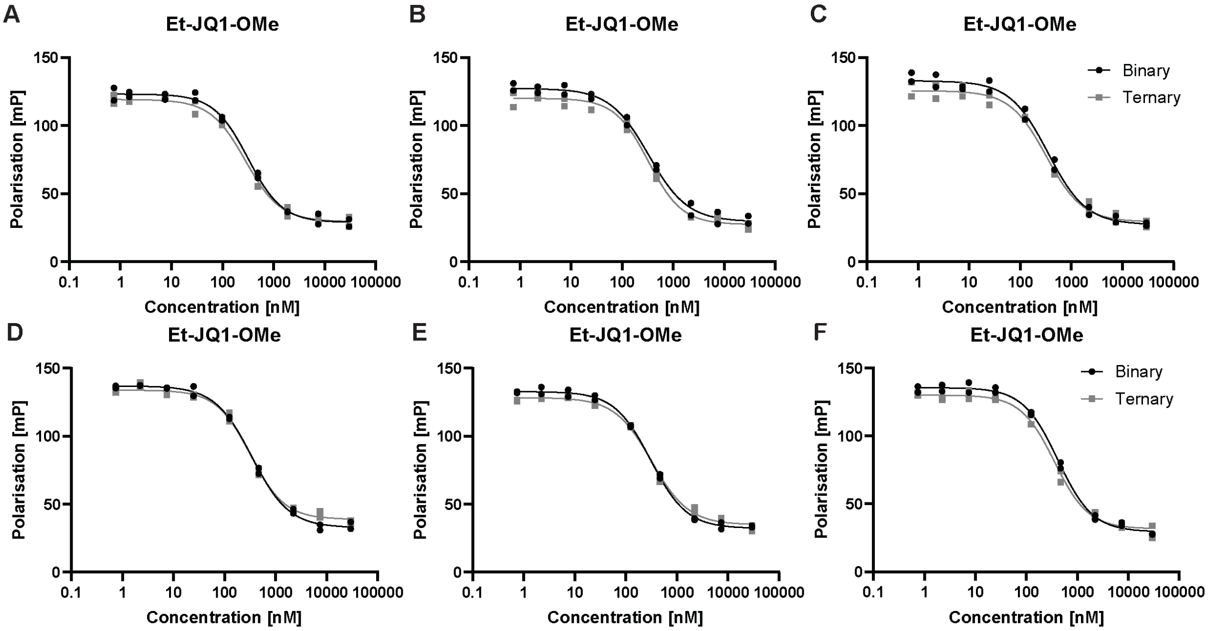

**Figure S8. BromoTag fluorescence polarisation tracer displacement experiment in binary and ternary mode of Et-JQ1-OMe.** Each graph **(A - F)** represents a separate biological replicate used for $K_d$ determination and calculation of cooperative factor α. The experiments were performed with technical duplicates and each point represents a single data point acquired in the experiment. 30 μM dTAG used for ternary mode.

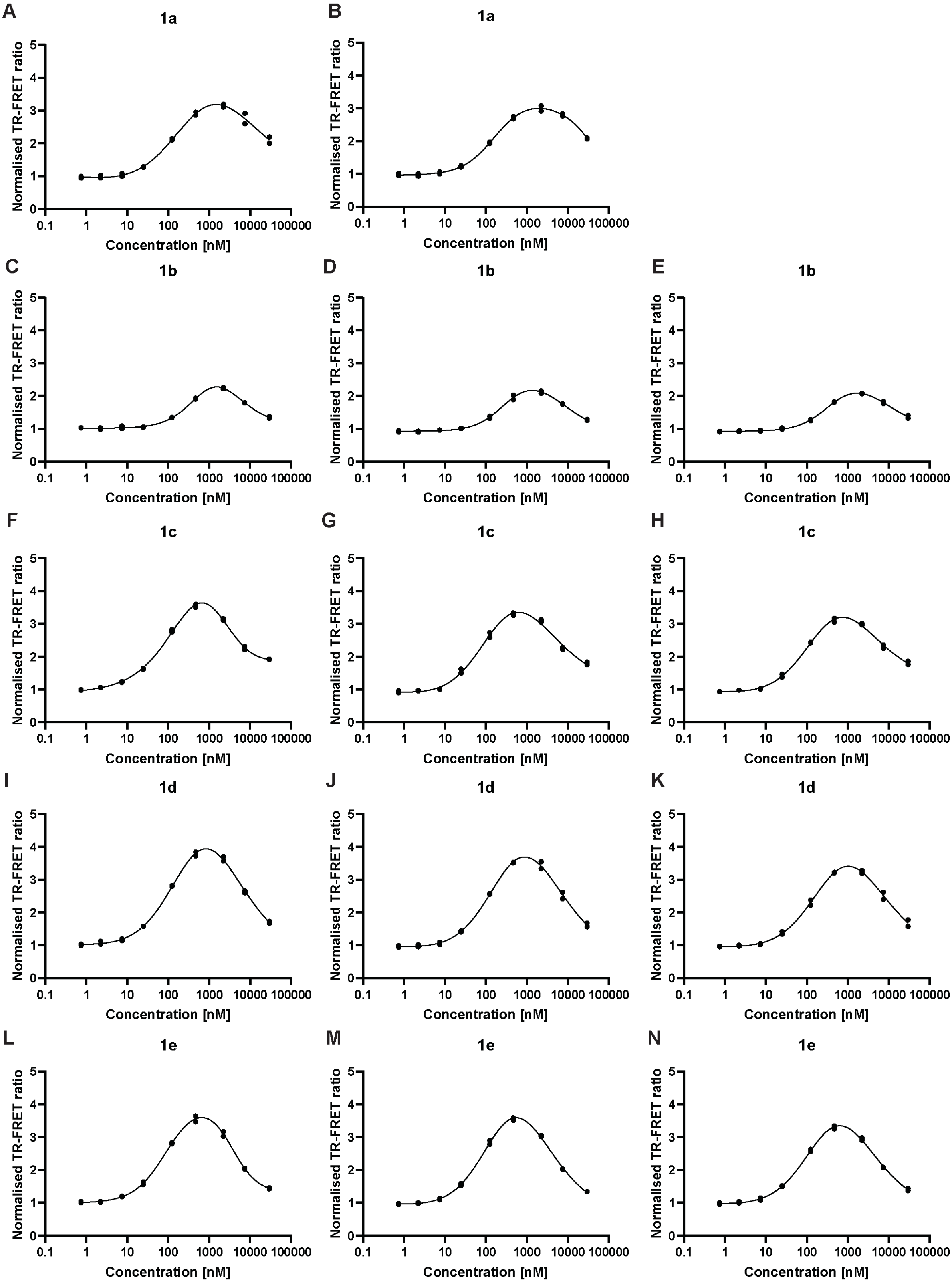

**Figure S9. TR-FRET assay measuring ternary complex formation between BromoTag and dTAG, compounds 1a-e. 1a (A - B)**, **1b (C - E)**, **1c (F - H)**, **1d (I – K)**, and **1e (L - N)**. Each graph represents a separate biological replicate used for determination of $EC_{MAX}$ and maximal TR-FRET response from bell-shape curve fitting. The experiments were performed with technical duplicates and each point represents a single data point acquired in the experiment.

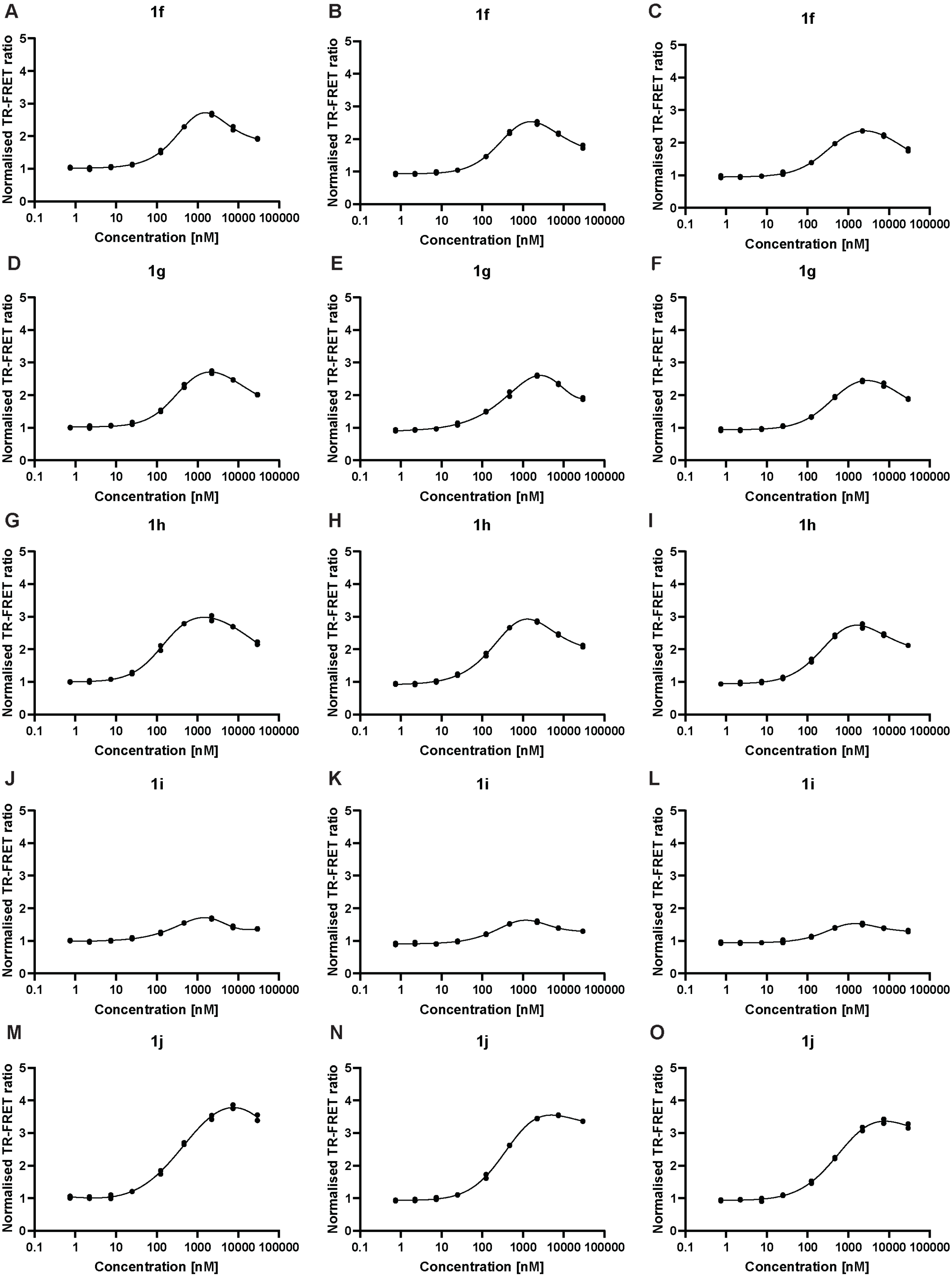

**Figure S10. TR-FRET assay measuring ternary complex formation between BromoTag and dTAG, compounds 1f-1j. 1f (A - C)**, **1g (D - F)**, **1h (G - I)**, **1i (J – L)**, and **1j (M - O)**. Each graph represents a separate biological replicate used for determination of $EC_{MAX}$ and maximal TR-FRET response from bell-shape curve fitting. The experiments were performed with technical duplicates and each point represents a single data point acquired in the experiment.

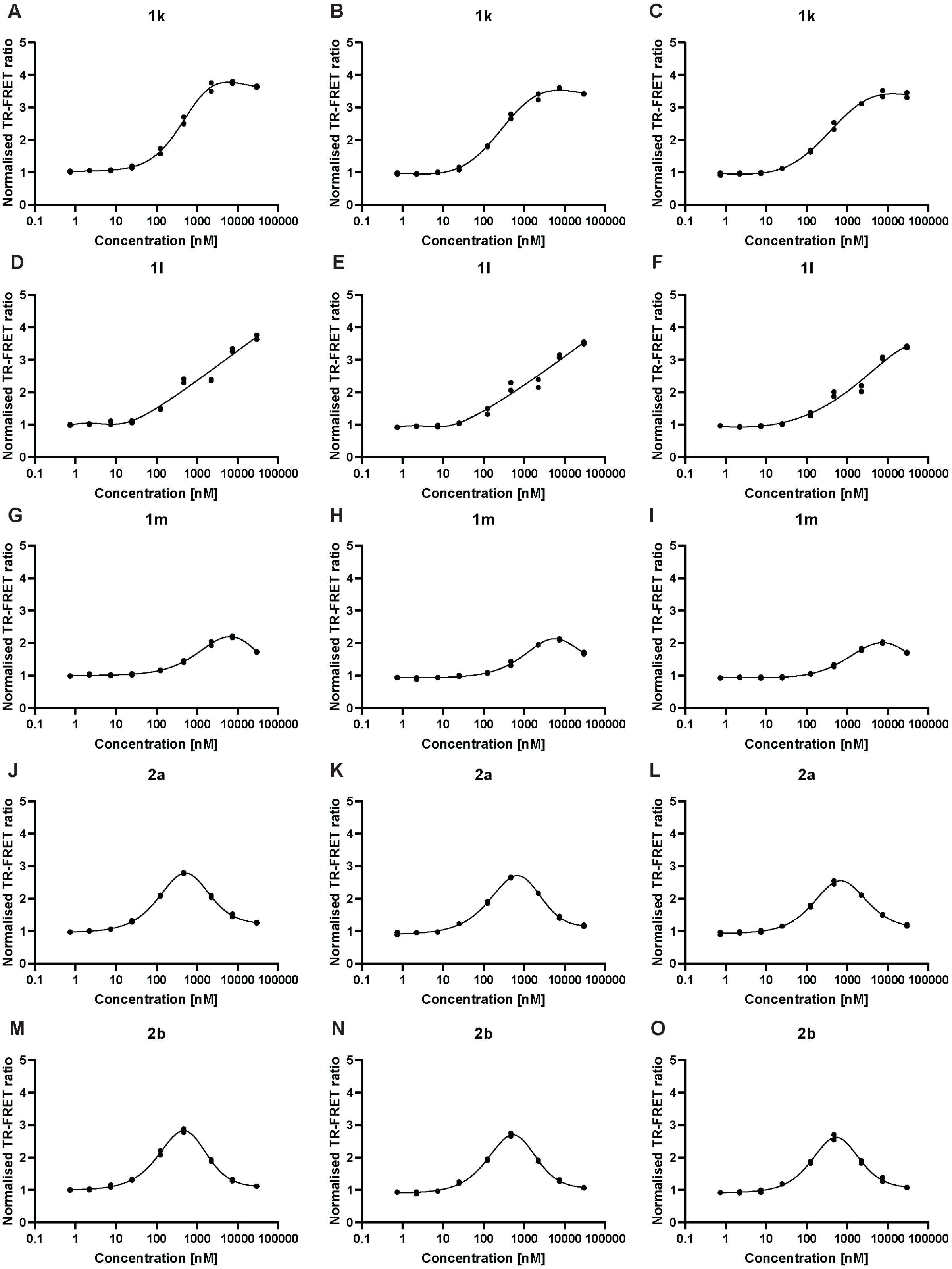

**Figure S11. TR-FRET assay measuring ternary complex formation between BromoTag and dTAG, compounds 1k-2b. 1k (A - C)**, **1l (D - F)**, **1m (G - I)**, **2a (J – L)**, and **2b (M - O)**. Each graph represents a separate biological replicate used for determination of $EC_{MAX}$ and maximal TR-FRET response from bell-shape curve fitting. The experiments were performed with technical duplicates and each point represents a single data point acquired in the experiment.

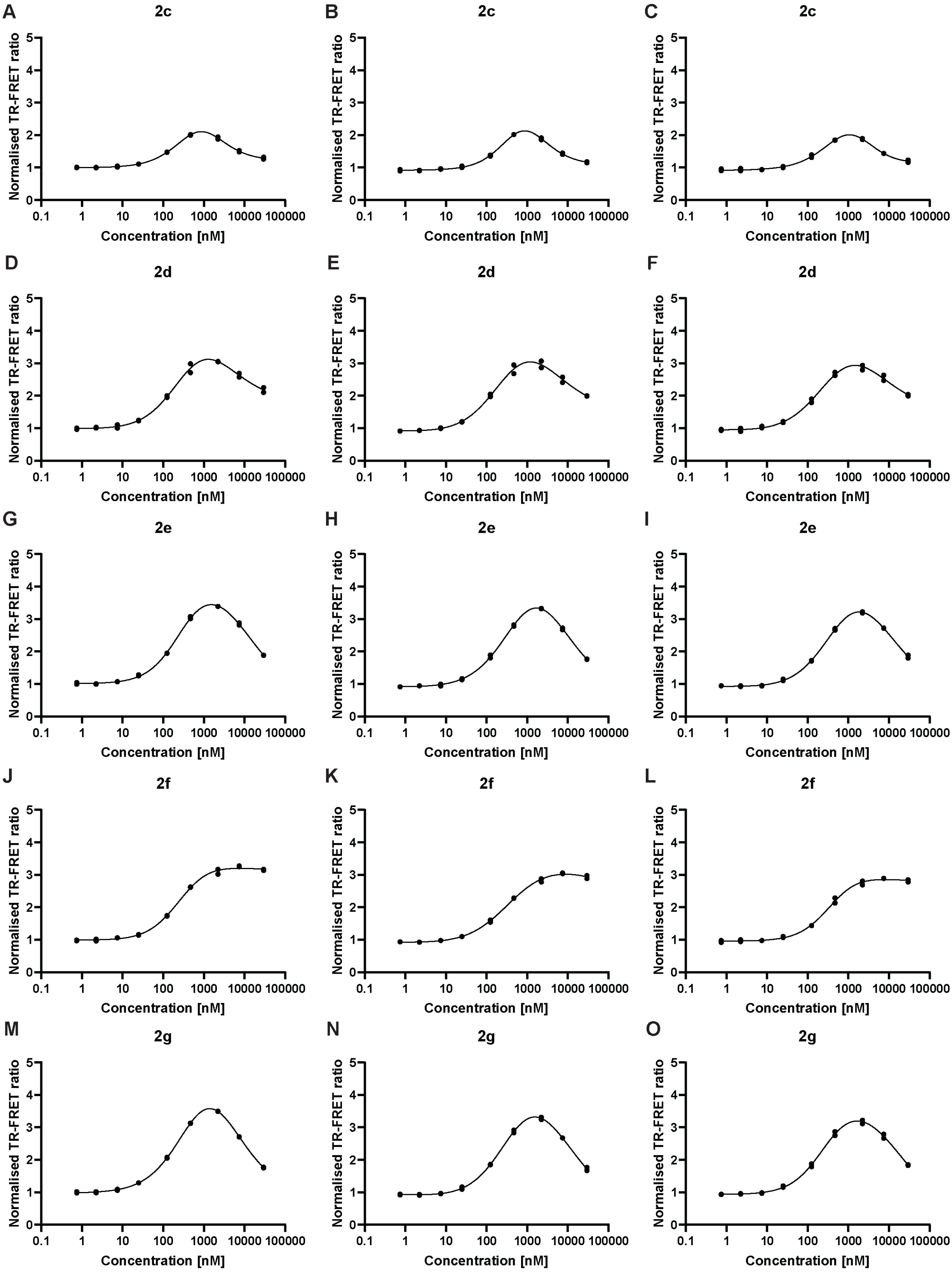

**Figure S12. TR-FRET assay measuring ternary complex formation between BromoTag and dTAG, compounds 2c-2g. 2c (A - C)**, **2d (D - F)**, **2e (G - I)**, **2f (J – L)**, and **2g (M - O)**. Each graph represents a separate biological replicate used for determination of $EC_{MAX}$ and maximal TR-FRET response from bell-shape curve fitting. The experiments were performed with technical duplicates and each point represents a single data point acquired in the experiment.

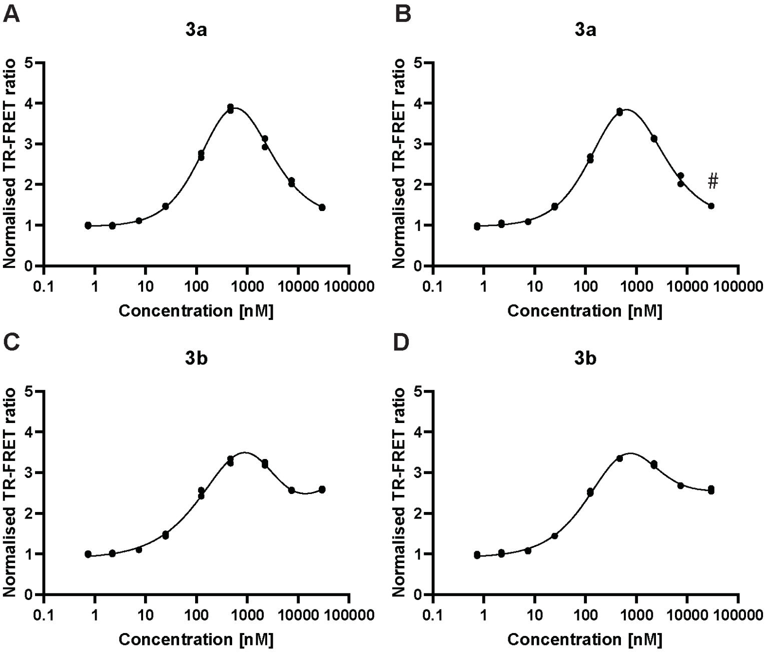

**Figure S13. TR-FRET assay measuring ternary complex formation between BromoTag and dTAG, compounds 3a and 3b. 3a (A - B)** and **3b (C - D)**. Each graph represents a separate biological replicate used for determination of $EC_{MAX}$ and maximal TR-FRET response from bell-shape curve fitting. The experiments were performed with technical duplicates and each point represents a single data point acquired in the experiment. The # symbol was used to mark a data point where one of the two technical duplicates was excluded due to dispensing error and only one point was used to determine the response at the indicated concentration within the biological repeat.

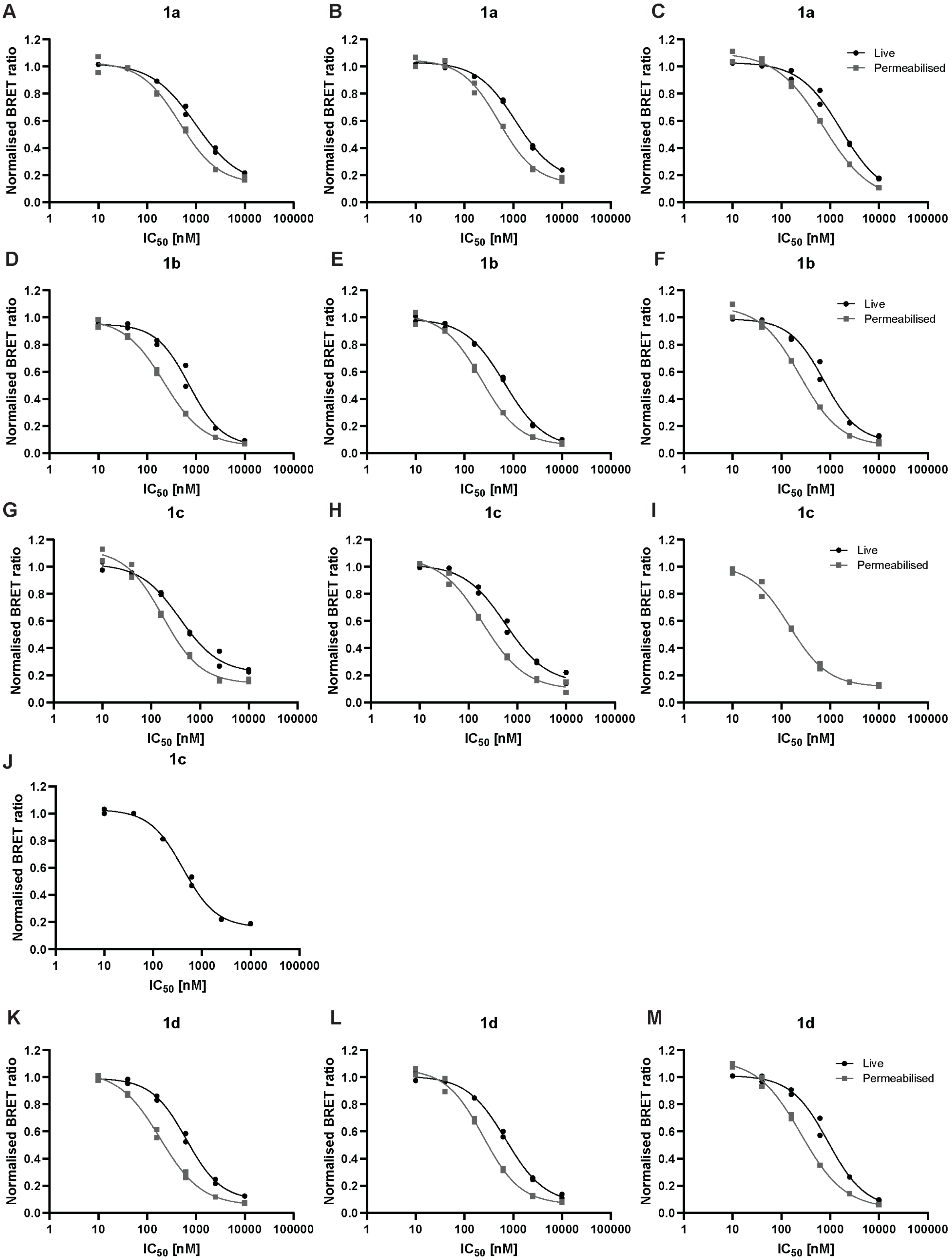

**Figure S14. dTAG target engagement experiment in live and permeabilised modes with tracer displacement, compounds 1a-1d. 1a (A - C)**, **1b (D - F)**, **1c (G - J)**, and **1d (K - M)**. Each graph represents a separate biological replicate used for determination of live and permeabilised $IC_{50}$. The experiments were performed with technical duplicates and each point represents a single data point acquired in the experiment.

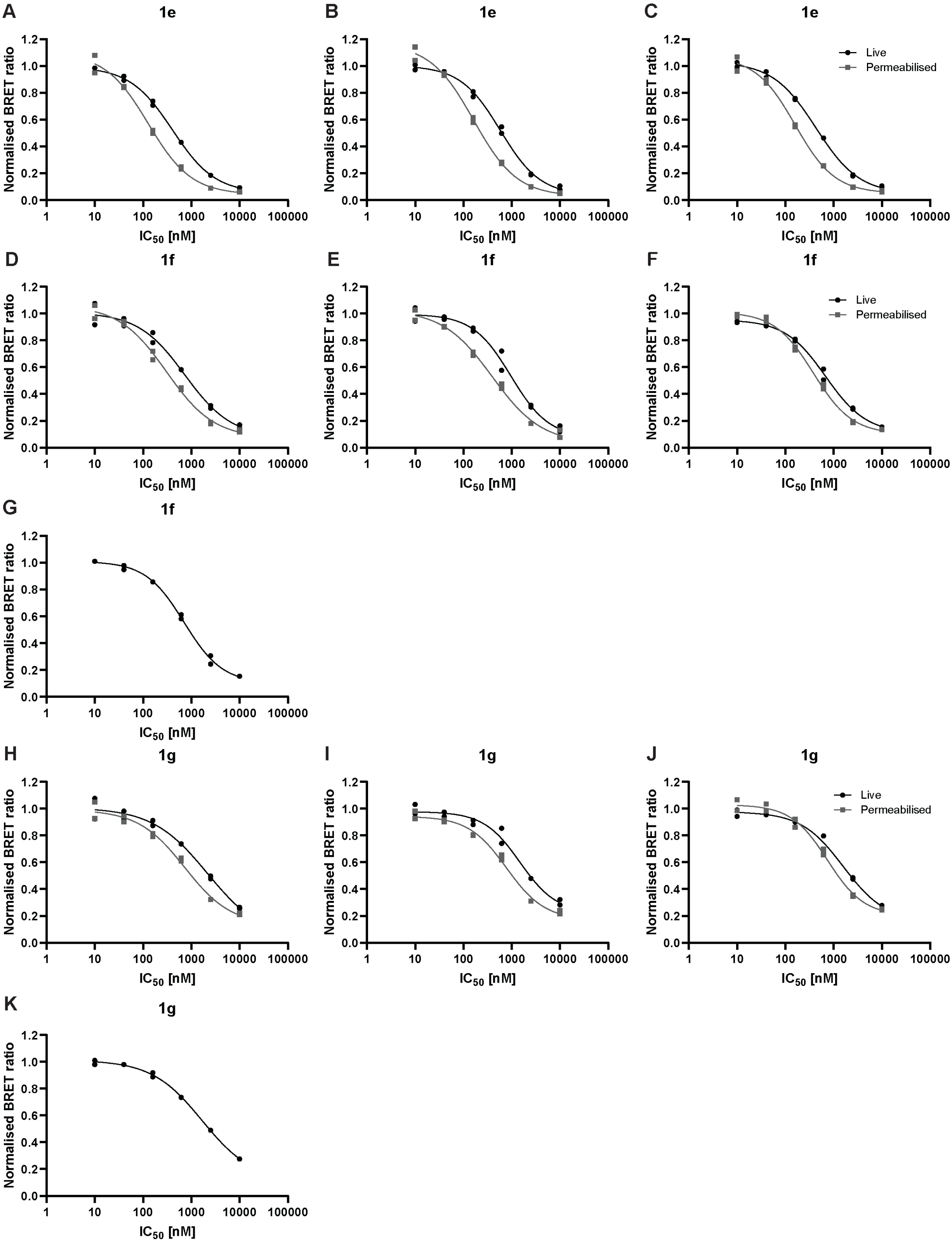

**Figure S15. dTAG target engagement experiment in live and permeabilised modes with tracer displacement, compounds 1e-1g. 1e (A - C)**, **1f (D - G)**, and **1g (H - K)**. Each graph represents a separate biological replicate used for determination of live and permeabilised $IC_{50}$. The experiments were performed with technical duplicates and each point represents a single data point acquired in the experiment.

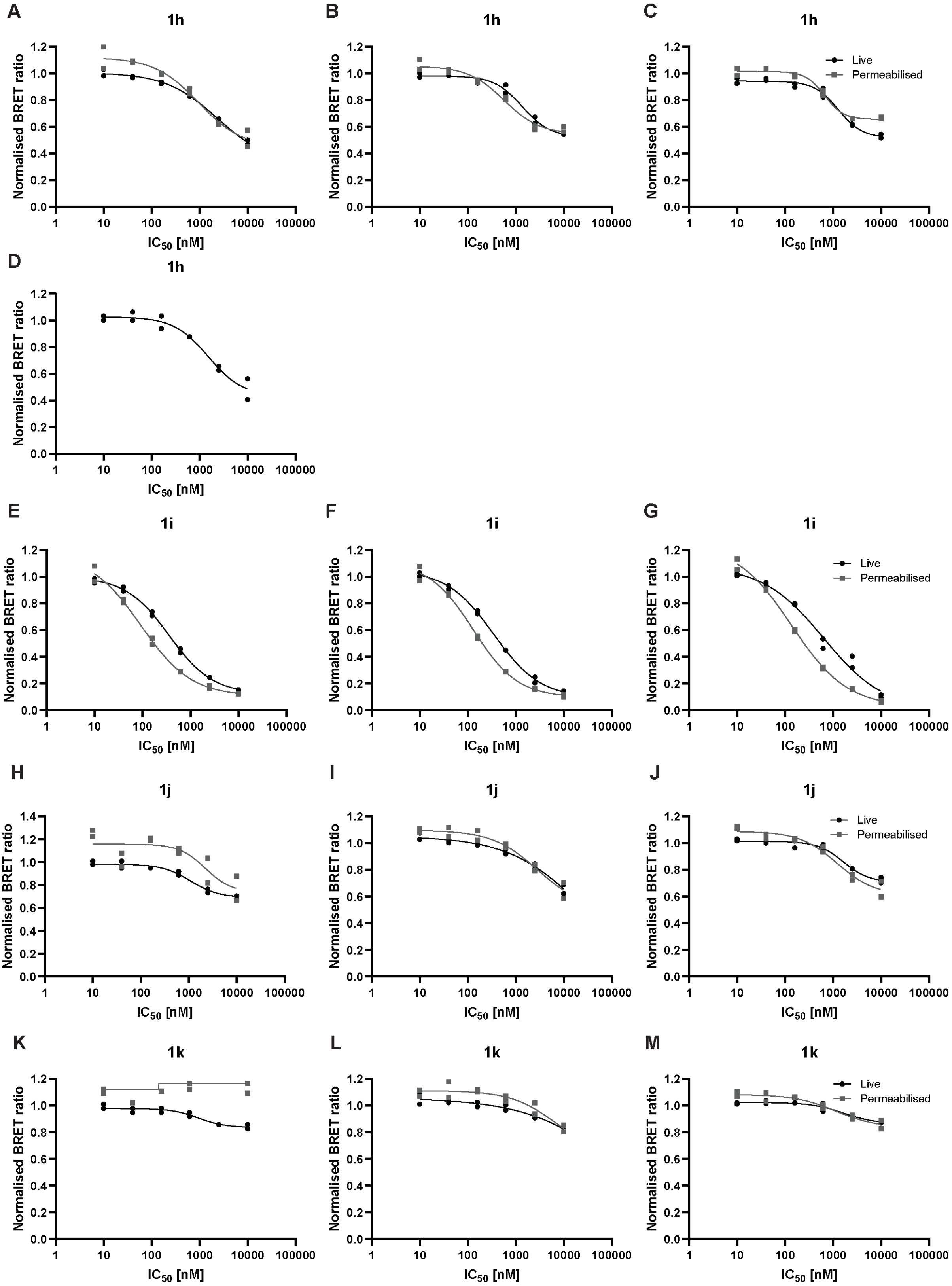

**Figure S16. dTAG target engagement experiment in live and permeabilised modes with tracer displacement, compounds 1h-1k. 1h (A - D)**, **1i (E - G)**, **1j (H - J)**, and **1k (K - M)**. Each graph represents a separate biological replicate used for determination of live and permeabilised $IC_{50}$. The experiments were performed with technical duplicates and each point represents a single data point acquired in the experiment.

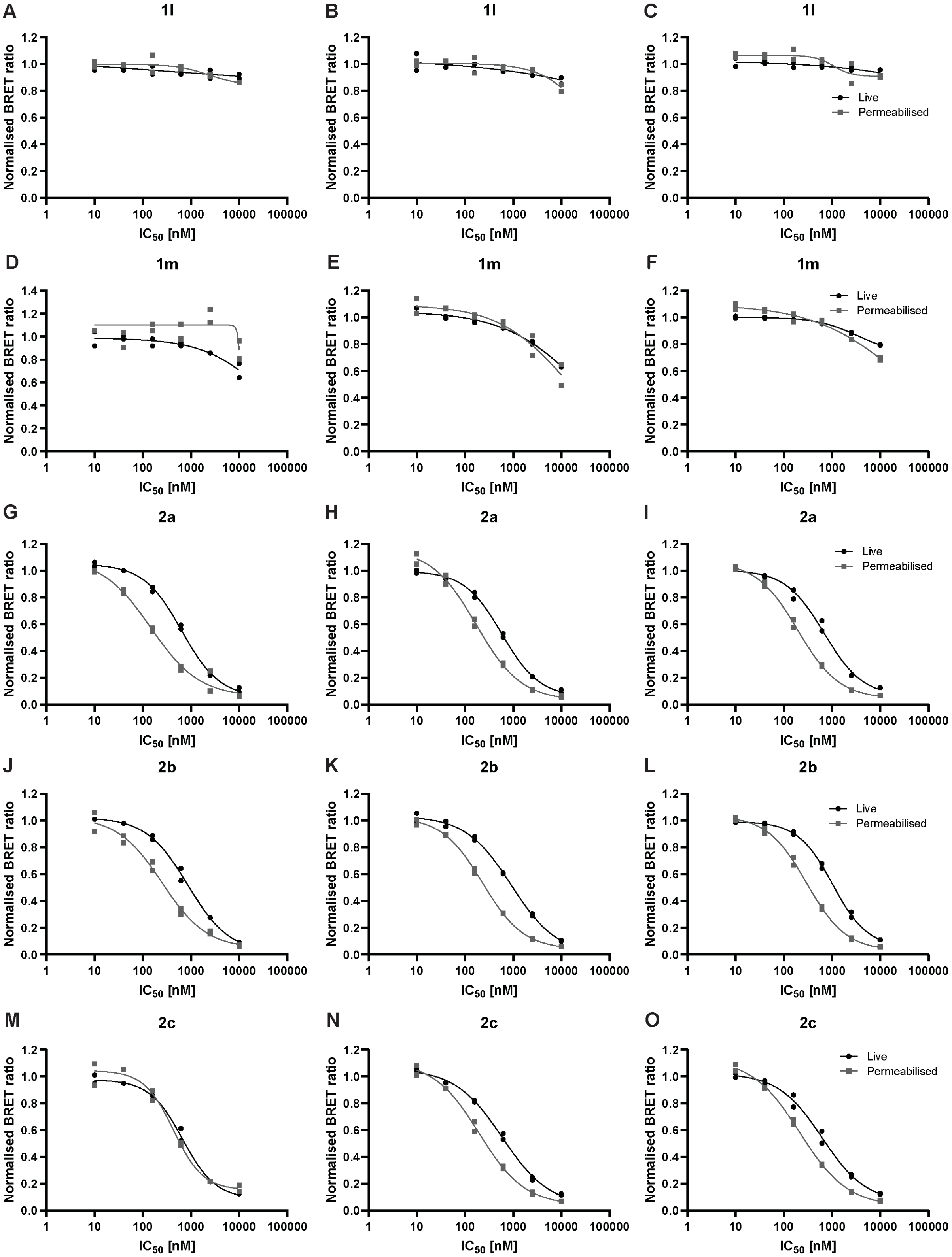

**Figure S17. dTAG target engagement experiment in live and permeabilised modes with tracer displacement, compounds 1l-2c. 1l (A - C)**, **1m (D - F)**, **2a (G - I)**, **2b (J – L)**, and **2c (M - O)**. Each graph represents a separate biological replicate used for determination of live and permeabilised $IC_{50}$. The experiments were performed with technical duplicates and each point represents a single data point acquired in the experiment.

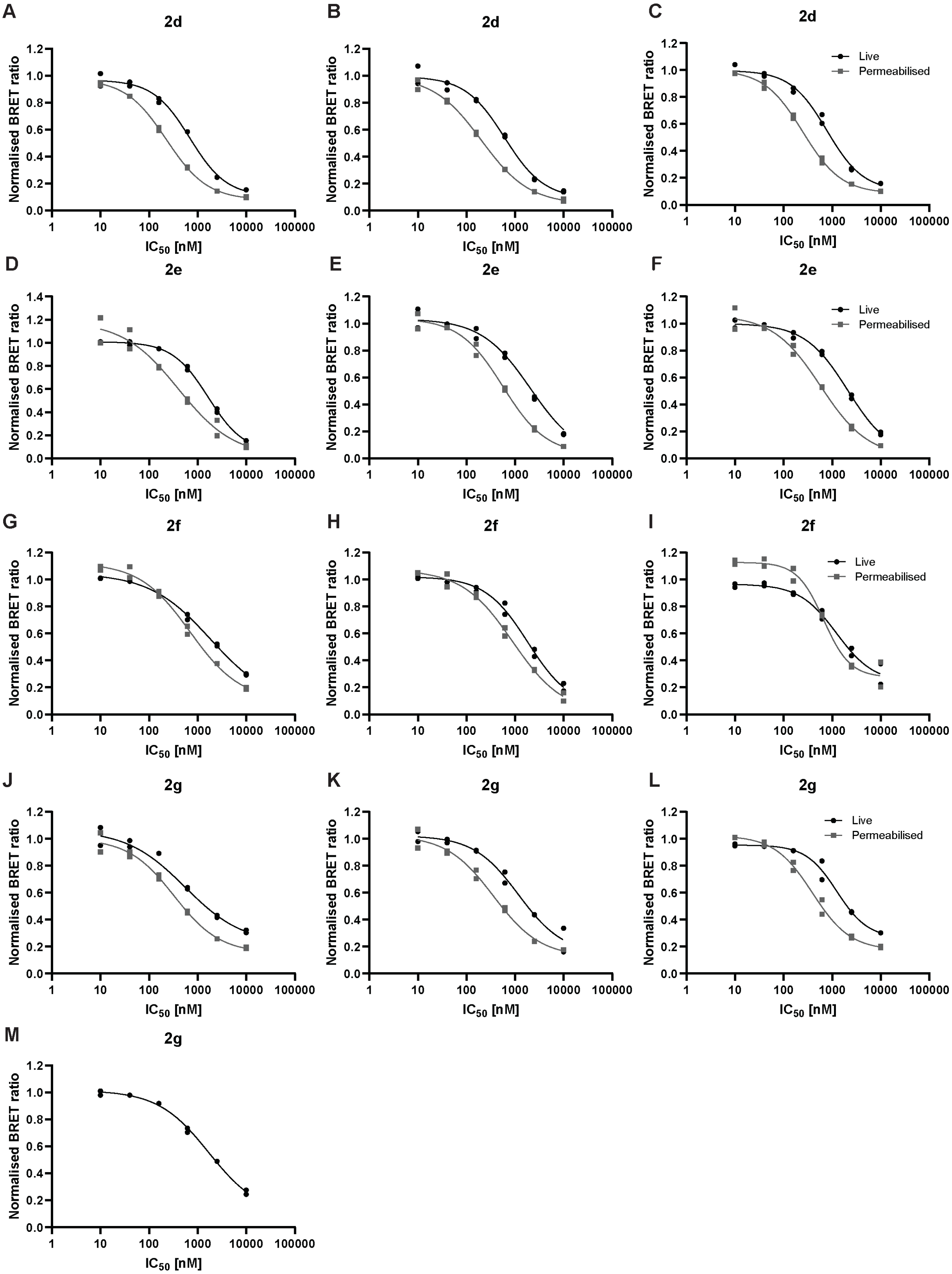

**Figure S18. dTAG target engagement experiment in live and permeabilised modes with tracer displacement, compounds 2c-2g. 2d (A - C)**, **2e (D - F)**, **2f (G - J)**, and **2g (K – M)**. Each graph represents a separate biological replicate used for determination of live and permeabilised $IC_{50}$. The experiments were performed with technical duplicates and each point represents a single data point acquired in the experiment.

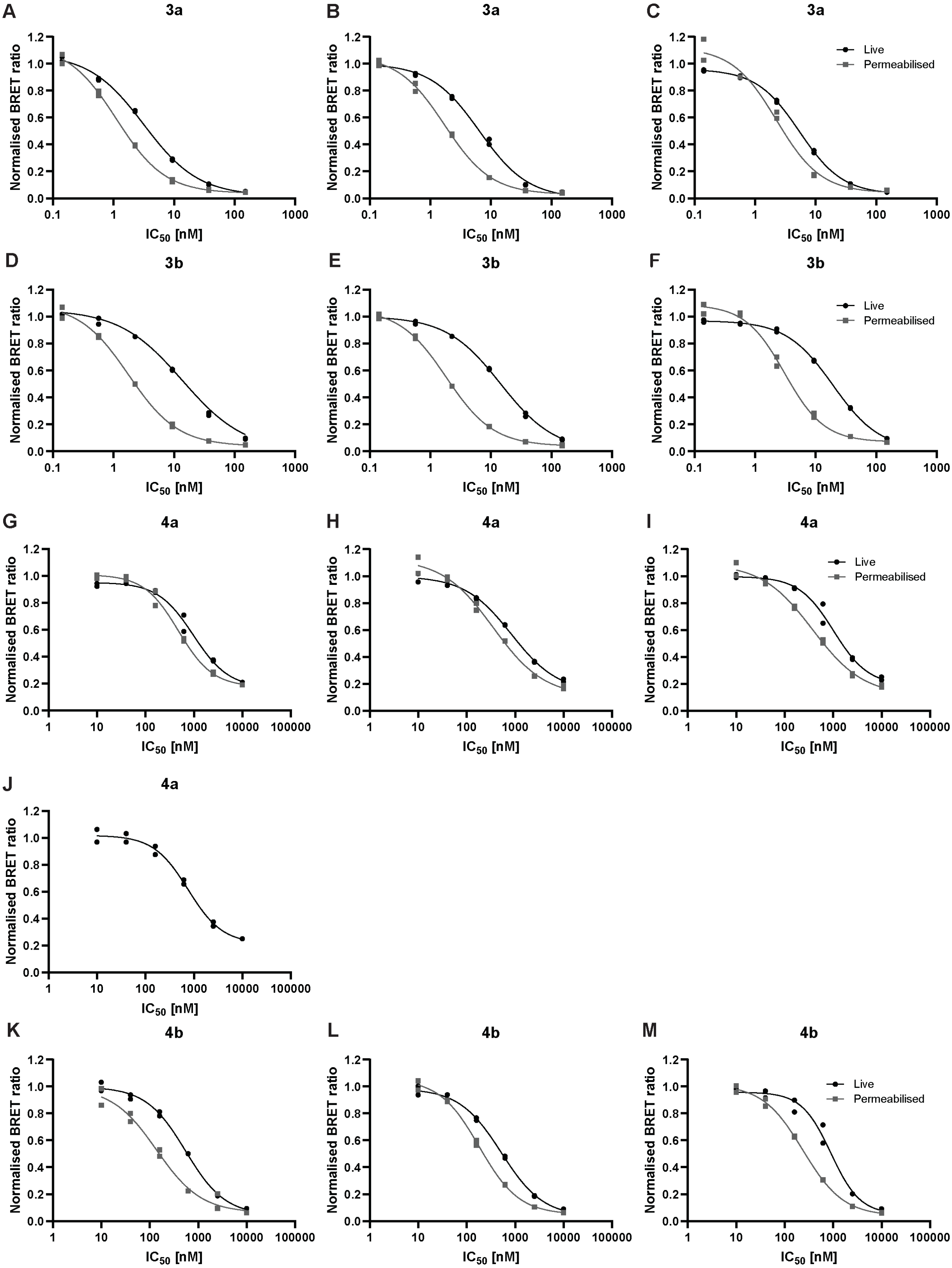

**Figure S19. dTAG target engagement experiment in live and permeabilised modes with tracer displacement, compounds 3a-4b. 3a (A - C)**, **3b (D - F)**, **4a (G - J)**, and **4b (K - M)**. Each graph represents a separate biological replicate used for determination of live and permeabilised $IC_{50}$. The experiments were performed with technical duplicates and each point represents a single data point acquired in the experiment.

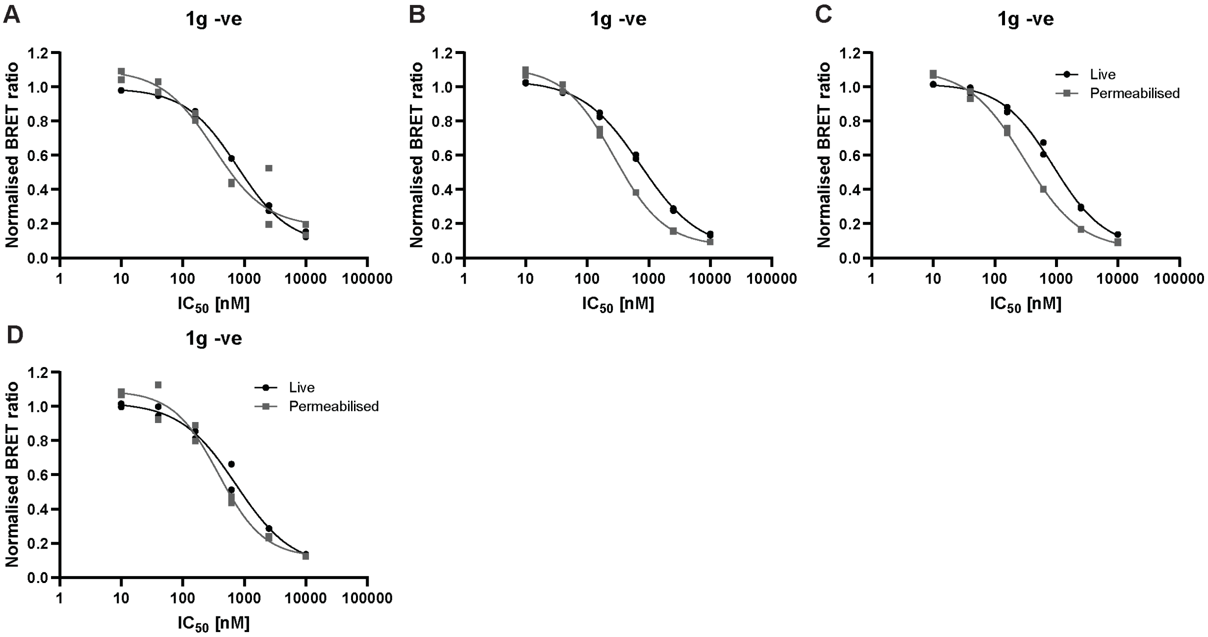

**Figure S20. dTAG target engagement experiment in live and permeabilised modes with tracer displacement by 1g –ve.** Each graph **(A - D)** represents a separate biological replicate used for determination of live and permeabilised $IC_{50}$. The experiments were performed with technical duplicates and each point represents a single data point acquired in the experiment.

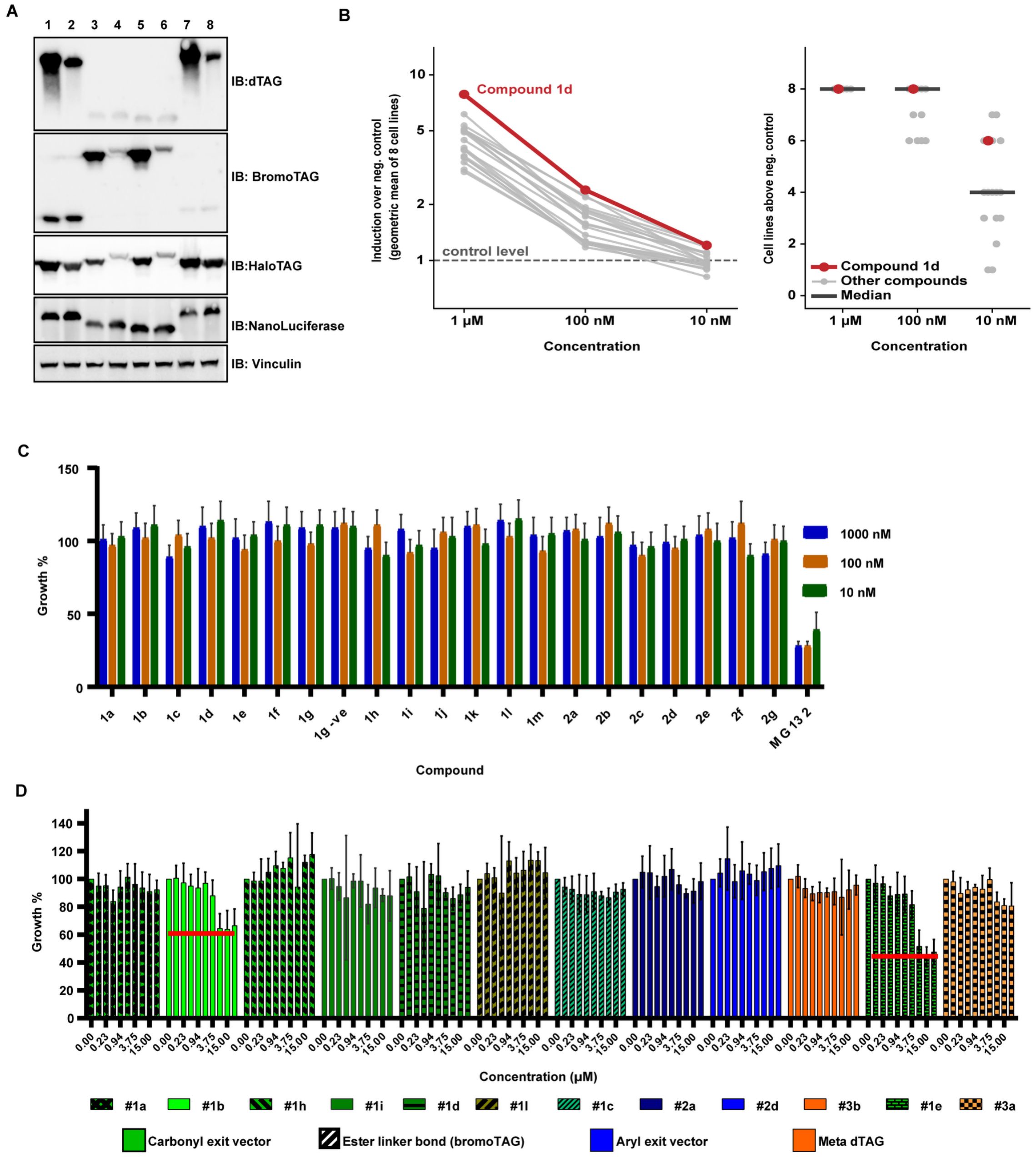

**Figure S21: BromoTAG-dTAG library screening system validation in HEK293 (A)** Immunoblot analysis of HEK293 cells transfected with the different NanoLuciferase and HaloTAG construct combinations. Cells not plated in the NanoBRET assay from Fig.4 were collected, lysed and analysed by immunoblot using the indicated antibodies. **(B)** Induction over background falls to control level by 10 nM for most compounds. Analysis of the relative NanoBRET signal data from Figure 4 in which the signal for every compound was divided by its respective negative control value (1g-ve). Left: Geometric mean of the NanoBRET induction ratios across 8 cell lines per compound plotted against the respective concentration. Compound 1d is highlighted in red due to its highest signal ratio over background at very concentration. Right: Amount of cell lines, in which a compound induced a signal above the negative control (1g-ve) at the indicated concentration. A point indicates a compound, with the median marked. 14 of 20 compounds cleared the control in all eight lines at 100 nM, none at

10 nM. **(C) and (D)** Resazurin-based cell viability analysis. Values are shown as fold of DMSO. **C)** HEK293 cells were grown in the presence of compounds of the bromoTAG-dTAG library, DMSO or MG132 at the indicated concentrations in technical quadruplicates for 72 hrs. MG132 was included as a cytotoxic control compound. Cell viability was analysed using resazurin reduction as a read out. **D)** Resazurin reagent was added after the NanoBRET dose response readout depicted in Figure 4B was captured (N=1, 2) and the resazurin reduction analysed 4 hours post addition. The third biological replicate (N=3) was performed without prior NanoLuciferase substrate addition.

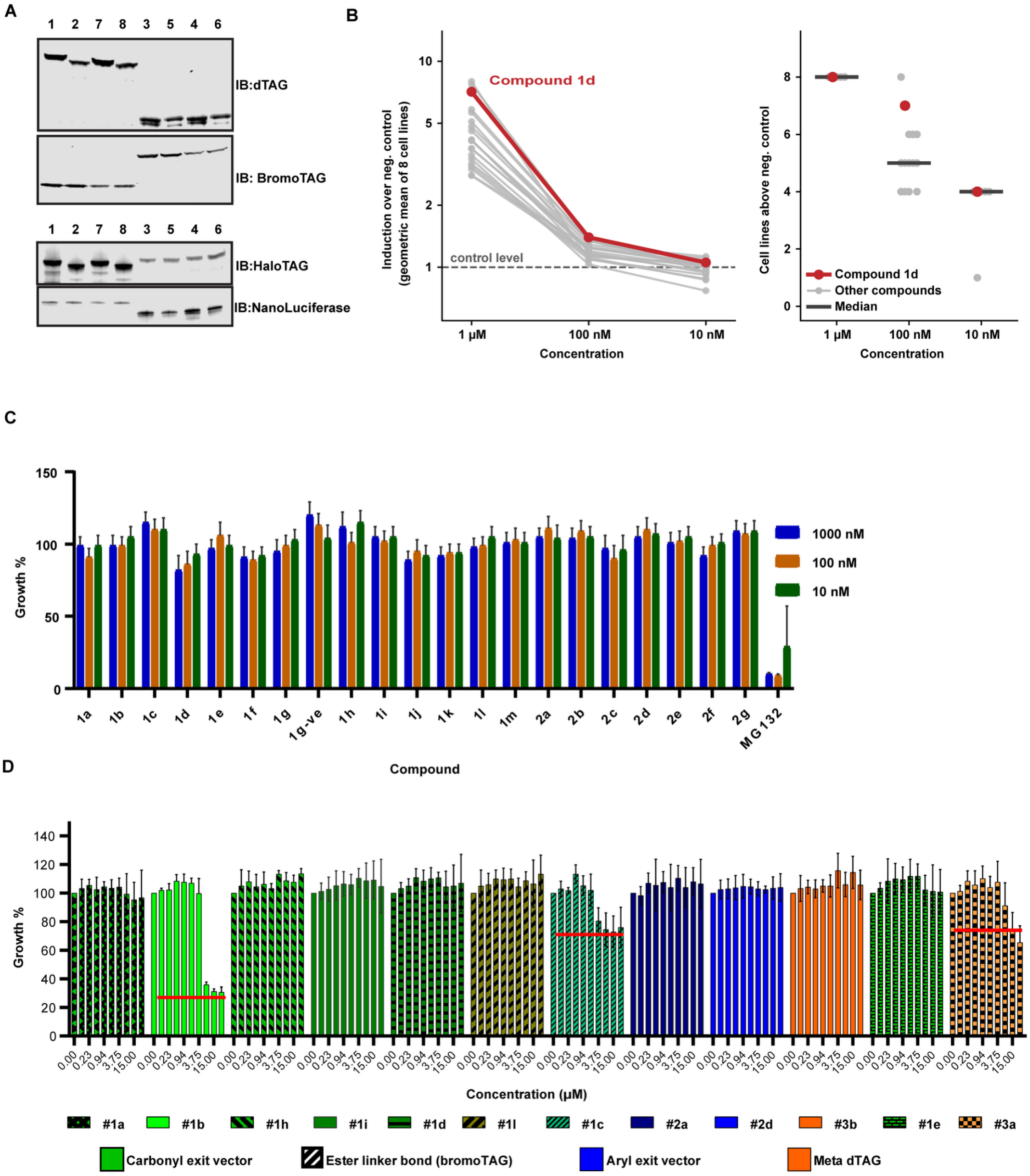

**Figure S22: BromoTAG-dTAG library screening system validation in L. donovani. (A)** Immunoblot analysis of *Leishmania* cell lines transfected with the different NanoLuciferase and HaloTAG construct combinations. Cells were lysed and analysed by immunoblot using the indicated antibodies. Upper panel – polyclonal cell line, lower panel – clonal lines derived from the multiclonal lines depicted above **(B)** Induction over background falls to control level by 10 nM for the majority of compounds. Analysis of the relative NanoBRET signal data from Figure 4 in which the signal for every compound was divided by its respective negative control value (1g-ve). Left: Geometric mean of the NanoBRET induction ratios across 8 cell lines per compound plotted against the respective concentration. Compound 1d is highlighted in red due to its highest signal ratio over background at very concentration. Right: Amount of cell lines, in which a compound induced a signal above the negative control (1g-ve) at the indicated concentration. A point indicates a compound, with the median marked. Only 1 of 20 compounds cleared the control in all eight lines at 100 nM, none at 10 nM. **(C) and (D)** Resazurin-based cell viability analysis. Values are shown as fold of DMSO. **(C)** *L. donovani* cells were grown in the presence of compounds of the bromoTAG-dTAG library, DMSO or MG132 at the indicated concentrations in technical quadruplicates for 72 hrs. MG132 was included as a cytotoxic control compound. Cell viability was analysed using resazurin reduction as a readout. **(D)** Resazurin reagent was added after the NanoBRET dose response readout depicted in Figure 4B was captured (N=1, 2, 3) and the resazurin reduction analysed 4 hours post-addition. The fourth biological replicate (N=4) was performed without prior NanoLuciferase substrate addition.

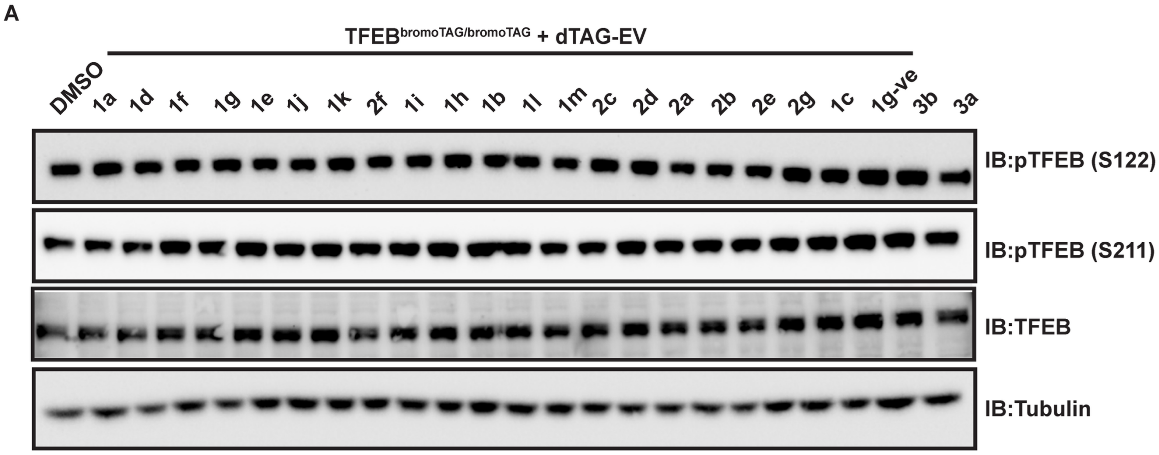

**Figure S23. Recruitment of TFEB-dTAG alone does not lead to the dephosphorylation of TEB-bromoTAG.** Immunoblot overview of U2OS $TFEB^{bromoTAg/bromoTAG}$ knock in cells expressing dTAG-EV-control that were treated with the indicated compounds at 200nM for 24 hrs prior to lysis. One representative example of 3 biological replicates is shown.

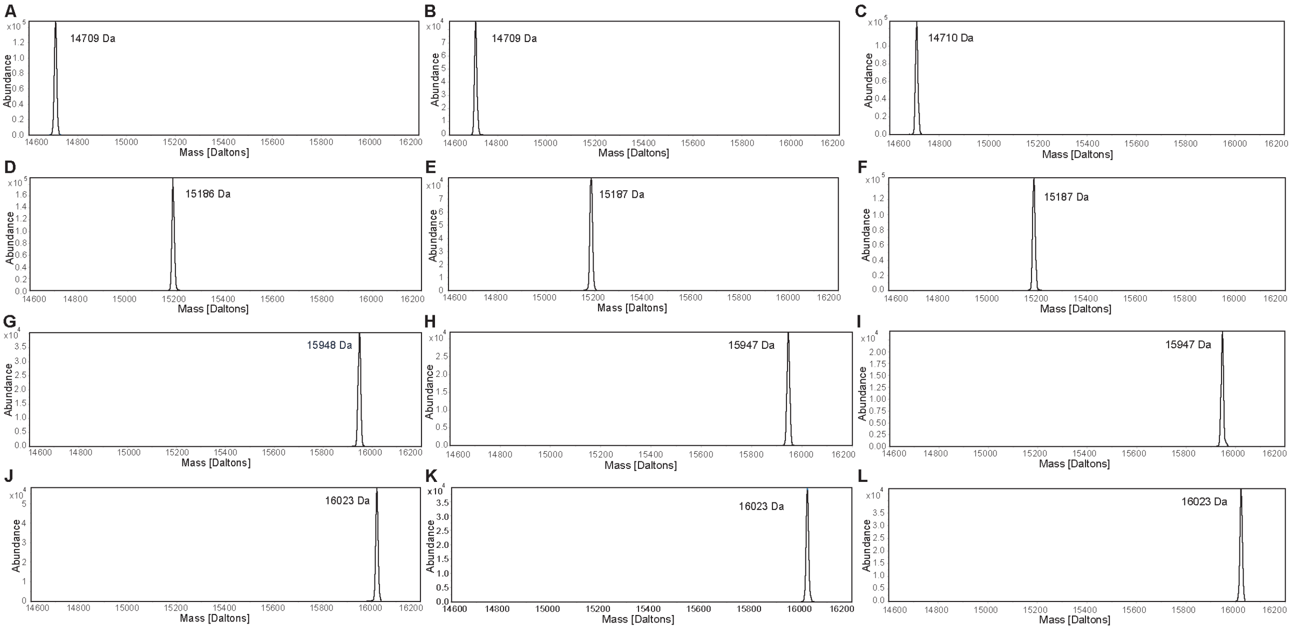

**Figure S24. Deconvoluted mass spectra of recombinant BromoCatch protein (Brd4 BD2 (333-459) L387A/E438C).** 1 h incubation with **(A – C)** 2% DMSO, **(D – F)** MR116, **(G – I) 4a**, and **4b (J – L)** measured by intact mass spectrometry. Each graph represents an independent replicate.

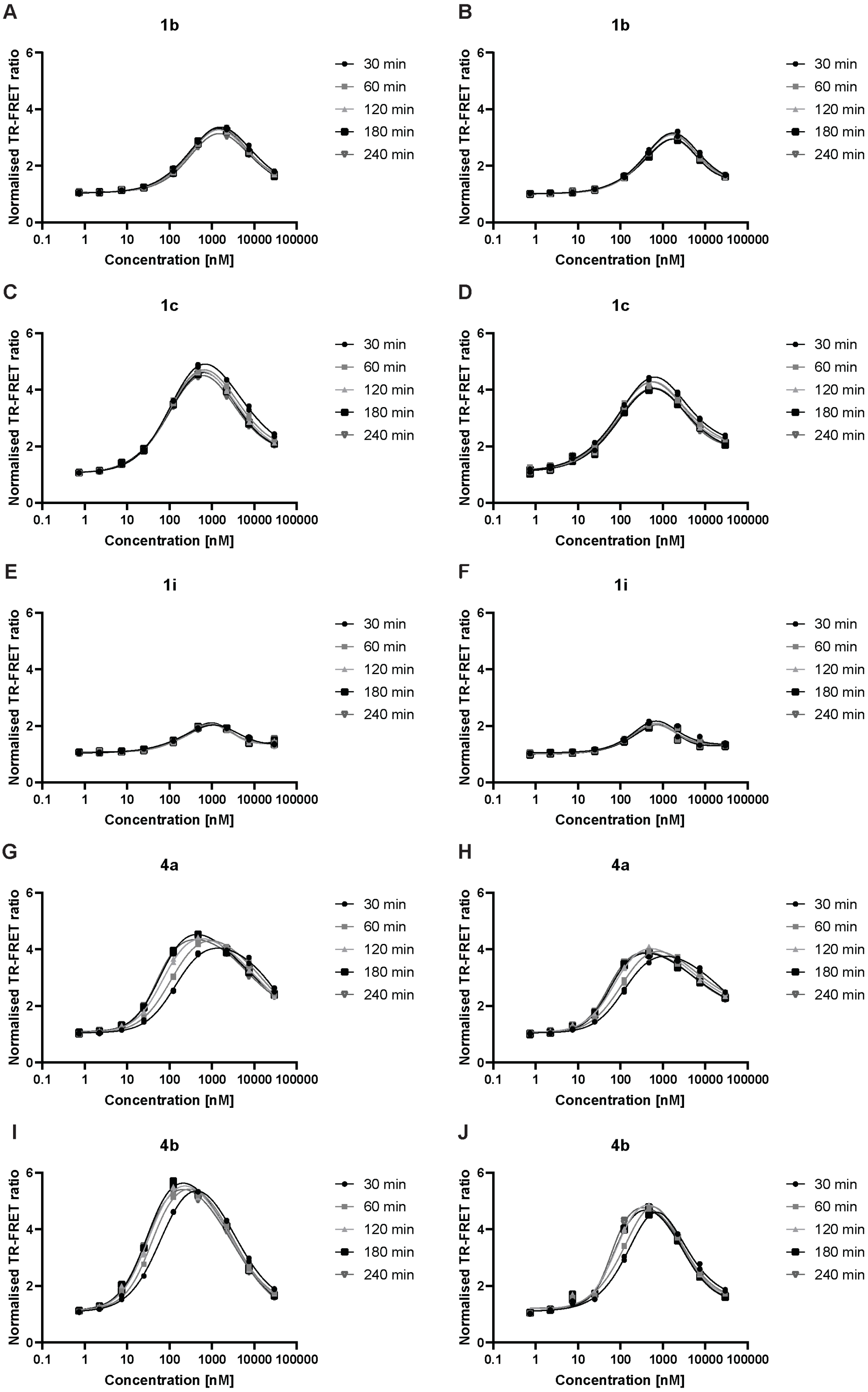

**Figure S25. TR-FRET assay measuring ternary complex formation between BromoCatch (His-Brd4 BD2 (351-459) L387A/E438C and dTAG induced by compounds 1b, 1c, 1i, 4a and 4b. 1b (A - B)**, **1c (C - D)**, **1i (E - F)**, **4a (G - H)**, and **4b (I - J)** at different incubation time. Each graph represents a separate biological replicate used for determination of $EC_{MAX}$ and maximal TR-FRET response from bell-shape curve fitting. The experiments were performed with technical duplicates and each point represents a single data point acquired in the experiment.

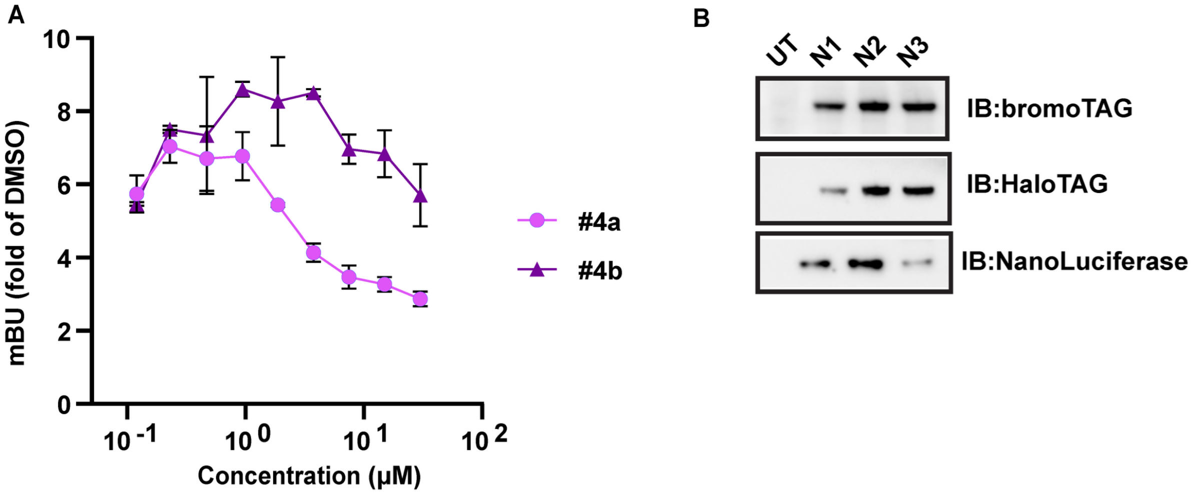

**Figure S26. Direct comparison of cellular ternary complex formation of the BromoCatch-dTAG probes. A)** As depicted in Fig. 8H and 8I. B) Immunoblot analysis of HEK293 cells transiently transfected with Bromo**Catch-**HaloTAG and NanoLuc-dTAG using the indicated antibodies. BromoCatch tag was visualized using the bromoTAG antibody.

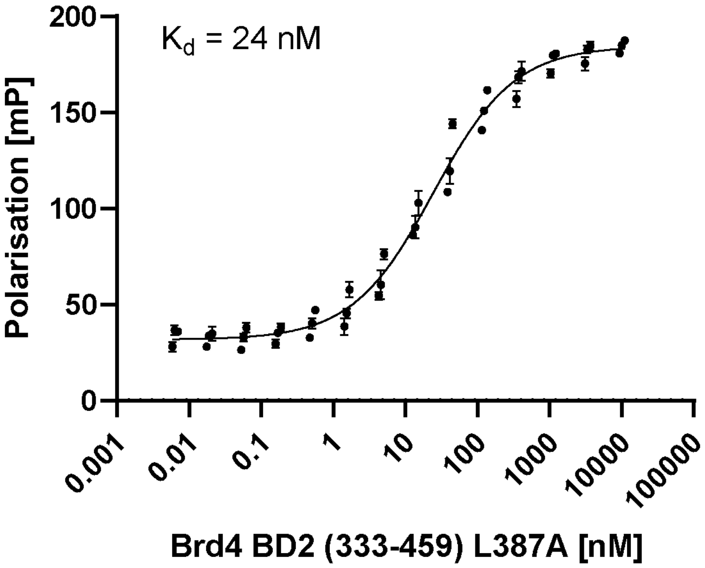

**Figure S27. Optimisation of fluorescence polarisation experiment.** BromoTag (Brd4 BD2 (333-459) L387A) was titrated against 10 nM of fluorescent tracer MR133. The experiment was performed in 3 biological replicates, each of them was performed in technical triplicate. The plotted points represent mean value from a biological replicate and error bars represent standard deviation of the technical replicates.

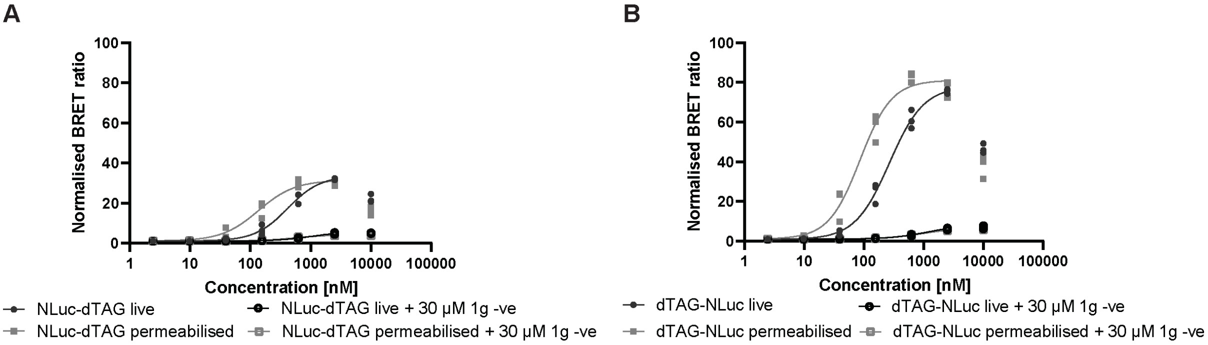

**Figure S28. Optimisation of target engagement experiment.** Fluorescent tracer was titrated in cells transiently transfected with **(A)** NanoLuc-dTAG or **(B)** dTAG-NanoLuc constructs in presence or absence of 30 µM of **1g –ve.** The experiment was performed in 3 biological replicates. The plotted points represent a mean value from each biological replicate.

**Table S1. Scoring of series 1 compounds** .Based on binary $K_d$ towards BromoTag (lowest $K_d$ earning highest rank), cooperativity factor α (highest cooperativity earning highest score), TR-FRET max (highest value earning highest rank), $EC_{max}$ (lowest value earning highest rank), TE $IC_{50}$ live (lowest value earning highest rank), bioavailability RBA (lowest value earning highest rank), NanoBRET ternary complex formation in HEK293 cells at 1000 nM treatment (highest value earning highest rank). Where exact value could not be determined, the compound scored 0 in a given category.

| # | $K_d$ binary score | α score | TR-FRET max score | $EC_{max}$ score | TE $IC_{50}$ live score | RBA score | HEK ternary score | Total score |
|---|---|---|---|---|---|---|---|---|
| 1a | 9 | 13 | 8 | 7 | 7 | 12 | 9 | 65 |
| 1b | 7 | 8 | 4 | 8 | 10 | 9 | 2 | 48 |
| **1c** | **11** | **11** | **9** | **12** | **12** | **10** | **11** | **76** |
| 1d | 12 | 9 | 13 | 11 | 9 | 7 | 13 | 74 |
| 1e | 13 | 7 | 10 | 13 | 11 | 8 | 10 | 72 |
| 1f | 0 | 0 | 5 | 6 | 8 | 13 | 4 | 36 |
| 1g | 8 | 10 | 6 | 5 | 6 | 11 | 3 | 49 |
| 1h | 10 | 12 | 7 | 9 | 0 | 0 | 6 | 44 |
| 1i | 0 | 0 | 2 | 10 | 13 | 6 | 1 | 32 |
| 1j | 0 | 0 | 11 | 3 | 0 | 0 | 8 | 22 |
| 1k | 0 | 0 | 12 | 2 | 0 | 0 | 7 | 21 |
| 1l | 0 | 0 | 0 | 0 | 0 | 0 | 12 | 12 |
| 1m | 0 | 0 | 3 | 4 | 0 | 0 | 5 | 12 |

**Table S2 Scoring of series 2 compounds.** Based on binary $K_d$ towards BromoTag (lowest $K_d$ earning highest rank), cooperativity factor α (highest cooperativity earning highest score), TR-FRET max (highest value earning highest rank), $EC_{max}$ (lowest value earning highest rank), TE $IC_{50}$ live (lowest value earning highest rank), bioavailability RBA (lowest value earning highest rank), NanoBRET ternary complex formation in HEK293 cells at 1000 nM treatment (highest value earning highest rank). Where exact value could not be determined, the compound scored 0 in a given category.

| # | $K_d$ binary score | alpha score | TR-FRET max score | $EC_{max}$ score | TE IC50 live score | RBA score | HEK ternary score | Total score |
|---|---|---|---|---|---|---|---|---|
| 2a | 6 | 3 | 2 | 6 | 6 | 2 | 2 | 27 |
| 2b | 7 | 2 | 3 | 7 | 4 | 3 | 4 | 30 |
| 2c | 5 | 4 | 1 | 5 | 7 | 6 | 1 | 29 |
| **2d** | **3** | **7** | **5** | **4** | **5** | **5** | **7** | **36** |
| 2e | 4 | 5 | 6 | 2 | 1 | 1 | 6 | 25 |
| 2f | 0 | 0 | 4 | 1 | 2 | 7 | 3 | 17 |
| 2g | 2 | 6 | 7 | 3 | 3 | 4 | 5 | 30 |

**Table S3. List of antibodies used**

| **Antibodies** | | |
|---|---|---|
| Mouse anti-HaloTAG | Promega | Cat#G9211 |
| Mouse anti-NanoLuciferase | Promega | Cat#N7000 |
| Rabbit anti-Vinculin | ProteinTech | Cat#26520-1-AP |
| Rabbit monoclonal anti-TFEB p-S211 | Cell Signaling Technology | Cat#37681 |
| Rabbit monoclonal anti-TFEB p-S122 | Cell Signaling Technology | Cat#87932 |
| Sheep polyclonal anti-TFEB | MRC PPU Reagents & Services | Cat#DA316 |
| Rat monoclonal anti-alpha-tubulin | Invitrogen | Cat#MA1-80189 |
| anti-GAPDH-HRP conjugate | ProteinTech | Cat#HRP-60004 |
| Rabbit polyclonal anti-PPP5 | Cell Signaling Technology | Cat#2289 |
| Sheep polyclonal anti-PPP4C | MRC PPU Reagents & Services | Cat#S179B |
| Sheep polyclonal anti-PP2CA/B | MRC PPU Reagents & Services | Cat#S274B |
| Sheep polyclonal anti-dTAG | MRC PPU Reagents & Services | Cat#DA179 |
| Sheep polyclonal anti-bromoTAG | MRC PPU Reagents & Services | Cat#DA599 |
| horse anti-mouse IgG (H + L)-HRP | Cell Signaling Technology | Cat#7076 |
| goat anti-Rabbit IgG (H + L)-HRP | Cell Signaling Technology | Cat#7074 |
| Goat anti-Rat IgG (H + L)-HRP | Thermo Fisher Scientific | Cat#31470 |
| rabbit anti-sheep IgG (H + L)-HRP | Thermo Fisher Scientific | Cat#31480 |
| IRDye® 800CW Donkey Anti-Goat IgG | LICORbio | Cat#926-32214 |
| IRDye® 800CW Donkey anti-Mouse IgG | LICORbio | Cat#926-32212 |
| IRDye® 680RD Donkey anti-Mouse IgG | LICORbio | Cat#926-68072 |

| | | |
|---|---|---|
| mouse anti-6X His tag antibody | Abcam | #ab18184 |

**Table S3.** List of reagents used for biophysical experiments

| **Reagents** | | |
|---|---|---|
| CoraFluor™ 1, amine reactive | Tocris | #7920 |
| Cy5 NHS Ester | MedChemExpress | #HY-D0819 |

#### Tables S4A-D. Oligonucleotide primers used in this study

##### A. Cloning primers for integration into *Leishmania* pIR1-SAT

| Construct | Fusion | Template | Primer | Sequence (5′→3′) | Site appended | Product | $T_a$ (°C) |
|---|---|---|---|---|---|---|---|
| 1 | NanoLuciferase-BromoTAG | DU74764 | KP_182F | TTAGTACCCGGGATGGTCTTCACACTCGAA | XmaI | 951 bp | 71 |
| Site A | | | KP_183R | TACTAATCTAGATCACTCGTCCGGCATCTT | XbaI | | |
| 2 | BromoTAG-NanoLuciferase | DU79143 | KP_184F | TTAGTACCCGGGATGAAGGACGTGCCC | XmaI | 939 bp | 72 |
| Site A | | | KP_185R | TACTAATCTAGATCACGCCAGAATGCGTTCGCA | XbaI | | |
| 3 | NanoLuciferase-dTAG | DU74763 | KP_190F | TTAGTAGCTAGCATGGTCTTCACACTCGAA | NheI | 888 bp | 69 |
| Site B | | | KP_191R | TACTAACTTAAGTCATTCCAGTTTTAGAAGCTCCAC | AflII | | |
| 4 | HaloTAG-dTAG | DU74781 | KP_194F | TTAGTAGCTAGCATGGCAGAAATCGGTACT | NheI | 1263 bp | 69 |
| Site B | | | KP_191R | TACTAACTTAAGTCATTCCAGTTTTAGAAGCTCCAC | AflII | | |
| 5 | dTAG-NanoLuciferase | DU79140 | KP_192F | TTAGTAGCTAGCATGGGAGTGCAGGTGGAA | NheI | 879 bp | 71 |
| Site B | | | KP_193R | TACTAACTTAAGTCACGCCAGAATGCGTTC | AflII | | |
| 6 | dTAG-HaloTAG | DU79141 | KP_192F | TTAGTAGCTAGCATGGGAGTGCAGGTGGAA | NheI | 1254 bp | 72 |
| Site B | | | KP_197R | TACTAACTTAAGTCAGCCGGAAATCTCGAGCGT | AflII | | |
| 7 | HaloTAG-BromoTAG | DU74779 | KP_186F | TTAGTAGGTCTCCCCGGGATGGCAGAAATCGGTACT | BsaI + XmaI | 1332 bp | 72 |
| Site A | | | KP_187R | TACTAATCTAGATCACTCGTCCGGCATCTTGGCAAA | XbaI | | |
| 8 | BromoTAG-HaloTAG | DU79142 | KP_198F | TTAGTAGGTCTCCCCGGGATGAAGGACGTG | BsaI + XmaI | 1317 bp | 72 |

| | | | | | |
|---|---|---|---|---|---|
| Site A | | | KP_189R | TACTAATCTAGATCAGCCGGAAATCTCTAGCGTAGACAG | XbaI |

**B. Homology-assembly primers for *Leishmania* constructs 7 and 8.**

| Construct | Primer | Sequence (5′→3′) | Product | $T_a$ (°C) |
|---|---|---|---|---|
| 7 | KP_198F_HaloBrTag_60_Fw [b] | TGAGCCGTCCACCGTAGCCCTCCCCCTGTCTCTAGAATGGCAGAAATCGGTACTGGCTTTCCATTC | 1368 bp | 72 |
| HaloTAG-BromoTAG | KP_199R_HaloBrTag_60_Rev | CAAGGGCACACACACCTCCGATCCTCTAGATCACTCGTCCGGCATCTTGGCAAAGCGCAT | | |
| 8 | KP_201F_BrTagHalo_60_Fw | GTCCACCGTAGCCCTCCCCCTGTCTCTAGAATGAATGACGTGCCCGACTCTCAGCAGCAC | 1353 bp | 72 |
| BromoTAG-HaloTAG | KP_202R_BrTagHalo_60_Rev | CAAGGGCACACACACCTCCGATCCTCTAGATCAGCCGGAAATCTCTAGCGTAGACAGCCAG | | |

**C. *Leishmania c*olony screening and sequencing primers.**

| Primer | Use | Sequence (5′→3′) | $T_a$ (°C) |
|---|---|---|---|
| KP_025F_pIR1-site-A | Site A screening and sequencing | TTTCAAGGCTTCCCGAACG | 55 |
| KP_026R_pIR1-site-A | Site A screening | TCTTCCTCTGCCTCACATC | 55 |
| KP_027F_pIR1-site-B | Site B screening and sequencing | TCATTGCTTCCTTCTGTTCCCCTCG | 60 |
| KP_028R_pIR1-site-B | Site B screening | TGGTCGTAGAAATCAGCCAGTACAT | 60 |

**D. Generation of pGEX-6P-FKBP12 F36V expression vector.** Uppercase indicate nucleotides complementary to the amplified sequence and lower-case letters indicate overhangs complementary to the destination vector pGEX-6P.

| Construct | Primer | Sequence (5′→3′) | Product | $T_a$ (°C) |
|---|---|---|---|---|
| pGEX-6P-FKBP12 F36V | P097_dTAG_pGEX_Fw | tccaggggcccctgggatccGGAGTGCAGGTGGAAACC | 363bp | 72 |
| | P098_dTAG_pGEX_Rev | CACGATGCGGCCGCTCGAGTTAttccagttttagaagctccac | | |

### Synthesis Experimental

#### Abbreviations

| | |
|---|---|
| BODIPY | boron-dipyrromethene |
| DIC | N,N′-Diisopropylcarbodiimide |
| DMAP | 4-(dimethylamino)pyridine |
| DMF | Dimethylformamide |
| DMSO | Dimethylsulfoxide |
| EDCI | 1-Ethyl-3-(3-dimethylaminopropyl)carbodiimide |
| HATU | Hexafluorophosphate Azabenzotriazole Tetramethyl Uronium |
| HPLC | High-performance liquid chromatography |
| HRMS | High-Resolution Mass Spectrometry |
| LCMS | liquid chromatography–mass spectrometry |
| NHS | N-hydroxysuccinimide |
| NMR | Nuclear magnetic resonance |
| SCX | Strong Cation Exchange |
| T3P | Propanephosphonic acid anhydride |
| TLC | Thin layer chromatography |
| TFA | 2,2,2-Trifluoroacetic acid |
| THF | Tetrahydrofuran |
| THTPA | tris-hydroxypropyltriazolylmethylamine |
| XPhos | 2-dicyclohexylphosphino-2′,4′,6′-triisopropylbiphenyl |

### General Experimental

All reagents and solvents were obtained from commercial suppliers and were used as received without further purification unless otherwise stated. Anhydrous solvents for reactions, $CH_2Cl_2$, DMF, 1,4-dioxane, MeCN, MeOH, and THF, were purchased from Thermo Scientific. Solvents for work-up, purification and preparative HPLC were HPLC grade.

*Experimental details*

Reactions were carried out in glassware under either an aerobic atmosphere or under an inert atmosphere ($N_2$) using standard vacuum line techniques where stated. Room temperature (RT) refers to 20-25 °C. Temperatures of 0 °C and were obtained using an ice/water. Reactions involving heating were performed using DrySyn blocks, sand, and a contact thermocouple. Under reduced pressure refers to the use of a rotary evaporator, heating bath and vacuum controller connected with a dry ice condenser. Microwave reactions were carried out in a Biotage microwave reactor.

*Purification of products*

Purification was carried out according to standard laboratory methods. Analytical TLC was performed on pre-coated aluminium plates and visualisation was achieved using ultraviolet light (254 and/or 365 nm) and/or staining with aqueous $KMnO_4$ solution followed by heating. Purification by flash column chromatography was conducted using Teledyne Isco Combiflash systems with prepacked Redisep RF Normal phase disposable columns (230 – 400 mesh, 40 – 63 mm: SiliCycle). Preparative HPLC was performed on a Waters Preparative HPLC System with a Waters XBridge C18 column (100mm x 19 mm; 5 µm particle size) or by using a Teledyne ACCQ-Prep system.

*Analysis of products*

NMR spectra were recorded at ambient temperature on a Bruker Ascend 500 MHz spectrometer or a Bruker Avance III HD spectrometer, operating at 500 MHz and 400 MHz for $^1H$ NMR, respectively, and 126 MHz and 101 MHz for $^{13}C$ NMR. $^1H$ NMR and $^{13}C$ NMR chemical shifts ($\delta$) are reported in parts per million (ppm) and are referenced to residual protium in solvent (7.26 ppm for $CDCl_3$ and 2.50 ppm for d-DMSO) and to the carbon resonances of the residual solvent peak (77.16 ppm for $CDCl_3$ and 39.52 ppm for d-DMSO) respectively. DEPT and correlation spectra were run in conjunction to aid assignment. Coupling constants ($J$) are given in Hertz (Hz). Signal splitting patterns are described with the following abbreviations to report multiplicty: singlet (s), doublet (d), doublet of doublets (dd), double doublet of doublets (ddd), triplet (t), quartet (q), doublet of triplets (dt), triplet of doublets (td), multiplet (m), broad (br) or a combination thereof.

LCMS was carried out on a Shimadzu HPLC/MS 2020 equipped with a Hypersil Gold column (50mm x 2.1 mm; 1.9 µm particle size), photodiode array and ESI detectors, or by using Agilent InfintiyLab LC/MSD systems. Samples were eluted with either a 3 min or 5 min gradient of 5–95% acetonitrile:water containing 0.1% formic acid at a flow rate of 0.7 mL/min.

HRMS was performed on a Bruker MicroTOF II focus ESI mass spectrometer connected in parallel to a Dionex Ultimate 3000 RSLC system with a diode array detector and a Waters XBridge C18 column (50mm x 2.1 mm; 3.5 µm particle size). Samples were eluted with a 6 min gradient of 5–95% acetonitrile: water containing 0.1% formic acid at a flow rate of 0.6 mL/min.

All compounds are >95% pure by HPLC unless stated otherwise.

### General Procedures

#### General Procedure A: Esterification of (+)-Et-JQ1 carboxylic acid via acid chloride formation

Thionyl chloride (1.5 equiv) was added to a solution of (+)-Et-JQ1 carboxylic acid (1 equiv) in THF (0.07 M) under nitrogen and the reaction was allowed to stir at room temperature for 3 h. The reaction mixture was concentrated under reduced pressure, and the crude acid chloride was carried forward to the next step. A mixture of the acid chloride (1 equiv) and amine linker (3 equiv) in $CH_2Cl_2$ (0.11 M) was allowed to stir at room temperature for 16 h. The reaction mixture was concentrated under reduced pressure and the residue was purified by preparative HPLC.

#### General Procedure B: Boc deprotection using hydrogen chloride

4 M HCl in 1,4-dioxane (20 equiv) was added to a solution of the Boc amine (1 equiv) in $CH_2Cl_2$ (0.05 M) and the reaction was allowed to stir at room temperature for 1 h. The reaction mixture was concentrated under reduced pressure, and the crude material was dissolved in MeOH, loaded on an SCX-2 cartridge, primed with MeOH, and washed repeatedly with MeOH. The product was eluted with a solution of 7M $NH_3$ in MeOH.

#### General Procedure C: Amidation of *ortho*-AP1867 via NHS ester formation

EDCI.HCl (1 equiv), 1-hydroxy-2,5-pyrrolidinedione (1.1 equiv) and DMAP (10 mol%) were added to a solution of *ortho*-AP1867 (1 equiv) in DMF (0.02 M) and the reaction was allowed to stir at room temperature for 16 h. The reaction mixture was diluted with a 1:1 brine/water solution and the organics were extracted with EtOAc (3x). The combined organic extracts were washed successively with water (x4), sat. aq. $NaHCO_3$ (x2), and brine before drying and concentrating under reduced pressure to afford the *ortho*-AP1867 NHS ester. The *ortho*-AP1867 NHS ester (1 equiv) was added to a solution of the amine-linker-EtJQ1 intermediate (2.8 equiv) and *i*-$Pr_2NEt$ (3.1 equiv) in DMF (0.01 M) and the reaction was allowed to stir at room temperature for 16 h. The reaction mixture was concentrated under reduced pressure and the residue was purified by preparative HPLC.

#### General Procedure D: Amidation using HATU

*ortho*-AP1867 or (+)-Et-JQ1 carboxylic acid (1 equiv) was added to a solution of the respective amine (1.7 equiv), HATU (1.1 equiv) and *i*-$Pr_2NEt$ (3 equiv) in DMF (0.22 M) and the reaction was allowed to stir at room temperature for 16 h. The reaction mixture was concentrated under reduced pressure and the residue was purified by preparative HPLC.

#### General Procedure E: Esterification of (+)-Et-JQ1 carboxylic acid using DIC

(+)-Et-JQ1 carboxylic acid (1.0 equiv), DIC (4.0 equiv) and DMAP (1.3 equiv) were combined in $CH_2Cl_2$ (0.035 M) and the reaction was allowed to stir at room temperature for 30 min. A solution of the respective alcohol (4 equiv) in $CH_2Cl_2$ (0.5 mL) was then added and the reaction was allowed to stir at 40 °C for 4 h. The reaction mixture was concentrated under reduced pressure, and the residue was purified by flash column chromatography.

#### General Procedure F: Boc deprotection using TFA

TFA (30 equiv) was added to a stirred solution of the Boc-Amine substrate (1.0 equiv) in $CH_2Cl_2$ (0.05 M) at 0 °C and the reaction was allowed to stir at room temperature for 2 h. The reaction mixture was concentrated under reduced pressure to give the fdesired product, which was used in the next step without further purification.

#### General Procedure G: Boc deprotection using formic acid

The respective Boc-Amine intermediate (1.0 equiv) was allowed to stir in formic acid (0.023 M) at room temperature for 16 h. The reaction mixture was concentrated under reduced pressure to afford the deprotected intermediate, which was either used in the next step without further purification or purified by column chromatography.

#### General Procedure H: Two step *ortho*-AP1867 amidation / CuAAC with BromoTag Azide

A solution of the requisite amino-alkyne linker (1.2 equiv) was added to a solution of *ortho*- or *meta*-AP1867 (1 equiv), HATU (1.5 equiv) and *i*-$Pr_2NEt$ (3 equiv) in DMF (0.1-0.3 M). The reaction mixture was stirred at room temperature for 4 h, then concentrated under reduced pressure and purified by flash column chromatography. Product containing fractions were combined, concentrated under reduced pressure and used directly in the following reaction. 1 M aq. $CuSO_4$ (0.5 equiv) and 1 M aq. THPTA (aq.) (5 equiv), followed by sodium ascorbate (25 equiv) were added to a solution of **Et-JQ1-azide** (1 equiv) and the amide intermediate from above (1 equiv) in DMSO (0.05 M). The reaction mixture was stirred at room temperature for 16 h, then diluted with 1:1 MeCN/$H_2O$ and purified by preparative HPLC.

### Synthesis of Series 1 Compounds

#### Synthesis of compound 1a

**2,2-Dimethyl-4-oxo-3,8,11-trioxa-5-azatridecan-13-yl (2*R*)-2-((6*S*)-4-(4-chlorophenyl)-2,3,9-trimethyl-6H-thieno[3,2-f][1,2,4]triazolo[4,3-a][1,4]diazepin-6-yl)butanoate (int-1a-a)**

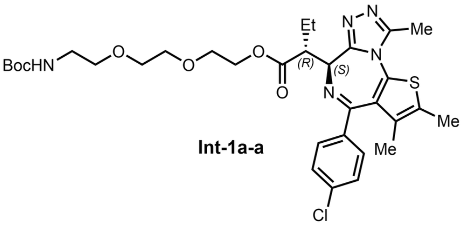

**Int-1a-a**

Prepared according to **general procedure A**: (+)-Et-JQ1 carboxylic acid (100 mg, 0.23 mmol), thionyl chloride (0.025 mL, 0.35 mmol) in THF (5 mL), then Et-JQ1 acid chloride (50 mg, 0.11 mmol) tert-Butyl (2-(2-(2-hydroxyethoxy)ethoxy)ethyl)carbamate (84 mg, 0.34 mmol) in $CH_2Cl_2$ (1 mL). HPLC purification (ACCQ-Prep, C18, 5-95% MeCN in $H_2O$ + 0.1% formic acid) gave the title compound (35 mg, 45%) as a yellow oil. **$^1$H NMR** (400 MHz, $CDCl_3$): 7.34 (q, 4H, J = 6.4 Hz), 5.03-4.93 (brs, 1H), 4.51-4.37 (m, 2H), 4.28 (d, 1H, J = 11.3 Hz), 4.02 (dt, 1H, J = 10.5, J = 2.9 Hz), 3.87-3.79 (m, 2H), 3.72-3.68 (m, 2H), 3.64-3.60 (m, 2H), 3.58-3.52 (m, 2H), 3.36-3.30 (m, 2H), 2.69 (s, 3H), 2.44 (s, 3H), 2.28-2.15 (m, 1H), 1.77-1.67 (m, 1H), 1.71 (s, 3H), 1.46 (s, 9H), 1.06 (t, 3H, J = 7.5 Hz).

**(1*R*)-1-(2-(((14*R*)-14-((6*S*)-4-(4-Chlorophenyl)-2,3,9-trimethyl-6H-thieno[3,2-f][1,2,4]triazolo[4,3-a][1,4]diazepin-6-yl)-2,13-dioxo-6,9,12-trioxa-3-azahexadecyl)oxy)phenyl)-3-(3,4-dimethoxyphenyl)propyl (2*S*)-1-((*S*)-2-(3,4,5-trimethoxyphenyl)butanoyl)piperidine-2-carboxylate (1a)**

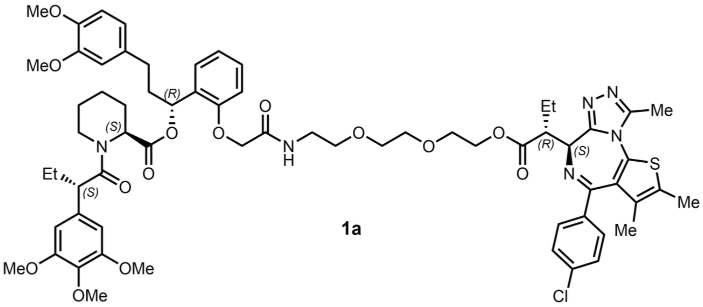

**1a**

Prepared according to **general procedures B and C**. Following **general procedure B**: **int-1a-a** (35 mg, 0.053 mmol) and 4 M HCl in 1,4-dioxane (0.27 mL, 1.06 mmol) in $CH_2Cl_2$ (1 mL) gave crude **int-1a-b** 2-(2-(2-aminoethoxy)ethoxy)ethyl (2R)-2-((6S)-4-(4-chlorophenyl)-2,3,9-trimethyl-6H-thieno[3,2-f][1,2,4]triazolo[4,3-a][1,4]diazepin-6-yl)butanoate (25 mg, 84%) as a yellow oil. Following **general procedure C**: *ortho*-AP1867 (50 mg, 0.072 mmol), EDCI.HCl (14 mg, 0.072 mmol), 1-hydroxy-2,5-pyrrolidinedione (9 mg, 0.079 mmol) and DMAP (1 mg, 0.007 mmol) in DMF (3 mL) then **int-1a-b** (25 mg, 0.045 mmol), *i*-$Pr_2NEt$ (0.007 mL, 0.050 mmol), the *ortho*-AP1867 NHS ester (13 mg, 0.016 mmol) in DMF (1.5 mL). Purification by HPLC (AccQPrep, C18, 5-95% 5-95% MeCN in $H_2O$ + 0.1% formic acid) gave the title compound (18 mg, 84%) as a yellow oil. **$^1$H NMR** (400 MHz, $CDCl_3$): 7.39-7.30 (4H), 7.25-7.16 (1H), 6.92-6.86 (1H), 6.83-6.76 (2H), 6.73-6.66 (2H), 6.49 (1H), 6.43-6.37 (1H), 6.19-6.14 (1H), 5.53-5.49 (1H), 4.69-4.20 (5H), 4.04-3.95 (1H), 3.91-3.83 (9H), 3.80 (2H), 3.77-3.67

(6H), 3.65-3.41 (9H), 2.68 (3H), 2.67-2.46 (3H), 2.43 (3H), 2.34 -2.04 (4H), 2.04-1.90 (4H), 1.80-1.68 (5H), 1.67-1.53 (2H), 1.50-1.37 (1H), 1.33-1.16 (2H), 1.07-1.00 (3H), 0.94-0.78 (3H). **HRMS** (ESI/TOF) m/z [M+H]+ calcd. for $C_{65}H_{80}ClN_6O_{14}S$: 1235.5141; found: 1235.5163.

#### Synthesis of compound 1b

**(1*R*)-1-(2-(((14*R*)-14-((6*S*)-4-(4-Chlorophenyl)-2,3,9-trimethyl-6H-thieno[3,2-f][1,2,4]triazolo[4,3-a][1,4]diazepin-6-yl)-2,13-dioxo-6,9-dioxa-3,12-diazahexadecyl)oxy)phenyl)-3-(3,4-dimethoxyphenyl)propyl (2*S*)-1-((*S*)-2-(3,4,5-trimethoxyphenyl)butanoyl)piperidine-2-carboxylate (1b)**

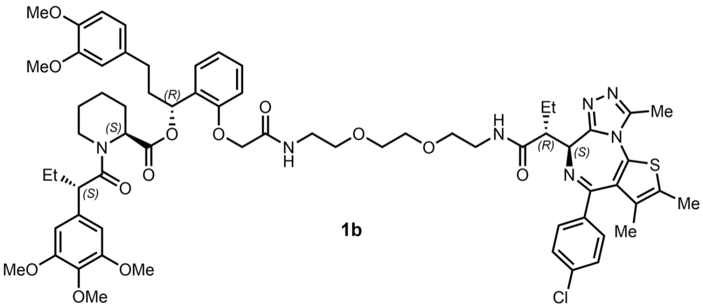

Prepared according to **general procedures D** and **F**. Following **general procedure D**: *ortho*-AP1867 (72 mg, 0.10 mmol, 1.0 equiv), *tert*-butyl (2-(2-(2-aminoethoxy)ethoxy)ethyl)carbamate (38.4 mg, 0.15 mmol, 1.5 equiv), HATU (67 mg, 0.175 mmol, 1.75 equiv) and *i*-$Pr_2NEt$ (35 µL, 0.20 mmol, 2.0 equiv) in DMF (1 mL, 0.1 M) at room temperature for 16 h. The reaction mixture was concentrated under reduced pressure, diluted with $H_2O$ and extracted with EtOAc (3Ï). The combined organic layer was washed with brine, dried over $Na_2SO_4$, filtered and concentrated under reduced pressure. The crude residue was purified by flash column chromatography ($SiO_2$, 0-20% MeOH in $CH_2Cl_2$) and then (0-100% EtOAc in n-heptane) to afford **int-1b-a** (R)-3-(3,4-dimethoxyphenyl)-1-(2-((2,2-dimethyl-4,15-dioxo-3,8,11-trioxa-5,14-diazahexadecan-16-yl)oxy)phenyl)propyl (S)-1-((S)-2-(3,4,5-trimethoxyphenyl)butanoyl)piperidine-2-carboxylate (93 mg, quant.) as a colourless oil. **LCMS** ($ESI^+$) $C_{49}H_{70}N_3O_{14}+^+$ $[M+H]^+$ found 924.5, expected 924.5. Following **general procedure F**: TFA (0.23 mL, 3.0 mmol, 30 equiv), **int-1b-a** (92 mg, 0.100 mmol, 1.0 equiv) in $CH_2Cl_2$ (2 mL, 0.05 M) at room temperature for 2 h. The reaction mixture was concentrated under reduced pressure to afford **int-1b-b** 2-(2-(2-(2-(2-((R)-3-(3,4-dimethoxyphenyl)-1-(((S)-1-((S)-2-(3,4,5-trimethoxyphenyl)but-anoyl)piperidine-2-carbonyl)oxy)propyl)phenoxy)acetamido)ethoxy)ethoxy)ethan-1-aminium 2,2,2-trifluoroacetate, which was used in the next step without further purification. **LC-MS** ($ESI^+$) $C_{44}H_{62}N_3O_{12}^+$ $[M+H]^+$ found 824.4, expected 824.4. Following **general procedure D**: (+)-Et-JQ1 carboxylic acid (29 mg, 0.0675 mmol, 1.5 equiv), **int1-b-b** (42 mg, 0.045 mmol, 1.0 equiv), HATU (30 mg, 0.0788 mmol, 1.75 equiv) and *i*-$Pr_2NEt$ (39 µL, 0.225 mmol, 5.0 equiv) in DMF (0.9 mL, 0.05 M) at room temperature for 16 h. The reaction mixture was diluted with EtOAc and successively washed with $H_2O$ and brine. The organic layer was dried over $Na_2SO_4$, filtered and concentrated under reduced pressure. The crude residue was purified by flash column chromatography ($SiO_2$, 0-20% MeOH in $CH_2Cl_2$) to afford the desired product as a white solid. **$^1H$ NMR** (500 MHz, $CDCl_3$) $\delta_H$: 7.36 – 7.31 (m, 3H), 7.30 – 7.27 (m, 2H), 7.23 – 7.20 (m, 1H), 7.17 – 7.11 (m, 1H), 6.88 – 6.82 (m, 1H), 6.78 – 6.63 (m, 4H), 6.46 (s, 2H), 6.14 (dd, J = 8.0, 5.9 Hz, 1H), 5.51 – 5.46 (m, 1H), 4.60 – 4.44 (m, 2H), 4.25 (dd, J = 9.9, 3.1 Hz, 1H), 3.88 – 3.80 (m, 12H), 3.78 (s, 2H), 3.68 (s, 5H), 3.65 – 3.49 (m, 15H), 2.65 (s, 3H), 2.61 – 2.50 (m, 2H), 2.40 (s, 3H), 2.29 – 2.19 (m, 1H), 2.14 – 1.99 (m, 2H), 1.79 – 1.68 (m, 1H), 1.68 – 1.65 (m, 3H), 1.65 – 1.62 (m, 1H), 1.57 – 1.50 (m, 1H), 1.46 – 1.33 (m, 1H), 1.27 – 1.18

(m, 2H), 1.02 (t, J = 7.4 Hz, 4H), 0.87 (t, J = 7.3 Hz, 3H). **HRMS** ($ESI^+$) $C_{65}H_{81}ClN_7O_{13}S+$ $[M+H]^+$ found 1234.53258, expected 1234.52961 (+2.4 ppm)

#### Synthesis of compound 1c

Compound **1c** (BDPIC) has been previously described.[1]

#### Synthesis of compound 1d

**2,2-Dimethyl-4-oxo-3,8,11,14,17,20-hexaoxa-5-azadocosan-22-yl (2*R*)-2-((6*S*)-4-(4-chlorophenyl)-2,3,9-trimethyl-6H-thieno[3,2-f][1,2,4]triazolo[4,3-a][1,4]diazepin-6-yl)butanoate (int-1d-a)**

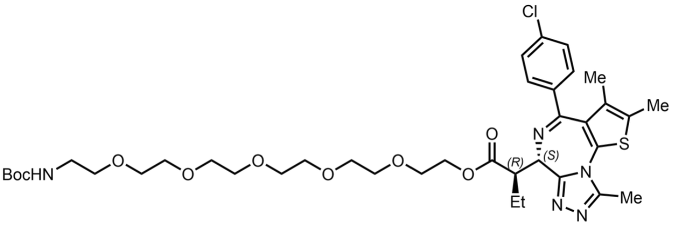

**Int-1d-a**

Prepared according to **general procedures A**: (+)-Et-JQ1 carboxylic acid (100 mg, 0.23 mmol), thionyl chloride (0.025 mL, 0.35 mmol) in THF (5 mL), then Et-JQ1 acid chloride (50 mg, 0.11 mmol) and *N*-Boc-PEG6-alcohol (128 mg, 0.34 mmol) in $CH_2Cl_2$ (1 mL). HPLC purification (ACCQ-Prep, C18, 5-95% 5-95% MeCN in $H_2O$ + 0.1% formic acid) gave the title compound (32 mg, 34%) as a yellow oil. **$^1$H NMR** (400 MHz, $CDCl_3$): 7.35 (q, 4H, J = 6.4 Hz), 5.09-4.99 (brs, 1H), 4.51-4.35 (m, 2H), 4.28 (d, 1H, J = 11.1 Hz), 4.02 (dt, 1H, J = 10.7 Hz, 2.7 Hz), 3.84-3.79 (m, 2H), 3.74-3.61 (m, 16H), 3.56 (t, 2H, J = 5.4 Hz), 3.36-3.30 (m, 2H), 2.69 (s, 3H), 2.44 (s, 3H), 2.27-2.16 (m, 1H), 1.80-1.68 (m, 1H), 1.71 (s, 3H), 1.47 (s, 9H), 1.06 (t, 3H, J = 7.1 Hz).

**(1*R*)-1-(2-(((23*R*)-23-((6*S*)-4-(4-Chlorophenyl)-2,3,9-trimethyl-6H-thieno[3,2-f][1,2,4]triazolo[4,3-a][1,4]diazepin-6-yl)-2,22-dioxo-6,9,12,15,18,21-hexaoxa-3-azapentacosyl)oxy)phenyl)-3-(3,4-dimethoxyphenyl)propyl (2*S*)-1-((*S*)-2-(3,4,5-trimethoxyphenyl)butanoyl)piperidine-2-carboxylate (1d)**

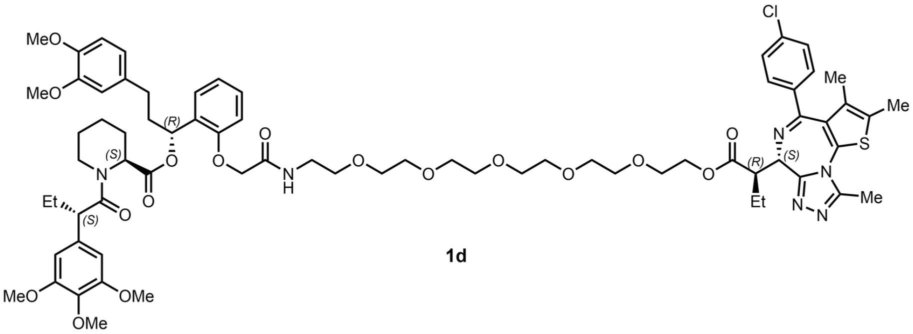

**1d**

Prepared according to **general procedures B and C**. Following **general procedure B**: **int-1d-a** (32 mg, 0.040 mmol) and 4 M HCl in 1,4-dioxane (0.202 mL, 0.808 mmol) in $CH_2Cl_2$ (1 mL) gave crude **int-1d-b** 2-[2-[2-[2-[2-(2-aminoethoxy)ethoxy]ethoxy]ethoxy]ethoxy]ethyl (2R)-2-[(9S)-7-(4-chlorophenyl)-4,5,13-trimethyl-3-thia-1,8,11,12-tetrazatricyclo[8.3.0.02,6]trideca-2(6),4,7,10,12-pentaen-9-yl]butanoate (23 mg, 82%) as a yellow oil. Following **general procedure C**: *ortho*-AP1867 (50 mg, 0.072 mmol), EDCI HCl (14 mg, 0.072 mmol), 1-hydroxy-2,5-pyrrolidinedione (9 mg, 0.079 mmol) and DMAP (1 mg, 0.007 mmol) in DMF (3 mL), then **int-1d-b** (23 mg, 0.033 mmol) , *i*-$Pr_2NEt$ (0.007 mL, 0.049

mmol), the *ortho*-AP1867 NHS ester (13 mg, 0.016 mmol) in DMF (1.5 mL). Purification by HPLC (AccQPrep, C18, 5-95% MeCN in $H_2O$ + 0.1% formic acid) gave the title compound (18 mg, 76%) as a yellow oil. **$^1H$ NMR** (400 MHz, $CDCl_3$): 7.40-7.30 (4H), 7.24-7.15 (1H), 6.92-6.86 (1H), 6.84-6.76 (2H), 6.71-6.66 (2H), 6.48 (1H), 6.44-6.36 (1H), 6.20-6.14 (1H), 5.53-5.48 (1H), 4.68-4.33 (4H), 4.27 (1H), 4.05-3.97 (1H), 3.90-3.83 (8H), 3.82-3.77 (4H), 3.72-3.68 (6H), 3.65-3.57 (11H), 3.56-3.51 (5H), 3.50-3.36 (2H), 2.72-2.46 (6H), 2.43 (3H), 2.34-1.90 (7H), 1.84-1.53 (11H), 1.50-1.36 (1H), 1.30-1.18 (1H), 1.09-1.02 (3H), 0.94-0.77 (3H). **HRMS** (ESI/TOF) m/z [M+H]+ calcd. for $C_{71}H_{92}ClN_6O_{17}S$: 1367.5928; found: 1367.5953.

<u>Synthesis of compound 1e</u>

**2,2-Dimethyl-4-oxo-3,8,11,14,17,20,23,26-octaoxa-5-azaoctacosan-28-yl (2*R*)-2-((6*S*)-4-(4-chlorophenyl)-2,3,9-trimethyl-6H-thieno[3,2-f][1,2,4]triazolo[4,3-a][1,4]diazepin-6-yl)butanoate (int-1e-a)**

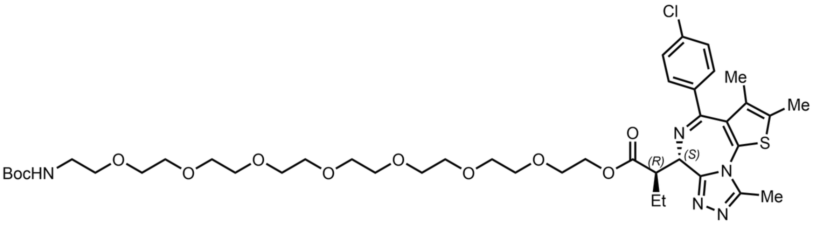

**Int-1e-a**

Prepared according to **general procedures A**: (+)-Et-JQ1 carboxylic acid (100 mg, 0.23 mmol), thionyl chloride (0.025 mL, 0.35 mmol) in THF (5 mL), then Et-JQ1 acid chloride (50 mg, 0.11 mmol) and tert-Butyl (23-hydroxy-3,6,9,12,15,18,21-heptaoxatricosyl)carbamate (157 mg, 0.335 mmol) in $CH_2Cl_2$ (1 mL). HPLC purification (ACCQ-Prep, C18, 5-95% MeCN in $H_2O$ + 0.1% formic acid) gave the title compound (30 mg, 29%) as a yellow oil. **$^1H$ NMR** (400 MHz, $CDCl_3$): 7.38-7.31 (m, 4H), 5.13-5.00 (brs, 1H), 4.49-4.35 (m, 2H), 4.27 (d, 1H, J = 10.5 Hz), 4.01 (dt, 1H, J = 10.1 Hz, 2.8 Hz), 3.84-3.78 (m, 2H), 3.74-3.60 (m, 23H), 3.58-3.53 (m, 2H), 3.37-3.30 (m, 2H), 2.68 (s, 3H), 2.42 (s, 3H), 2.25-2.14 (m, 1H), 1.86 -1.64 (m, 2H), 1.70 (s, 3H), 1.46 (s, 9H), 1.05 (t, 3H, J = 7.4 Hz).

**(1*R*)-1-(2-(((29*R*)-29-((6*S*)-4-(4-Chlorophenyl)-2,3,9-trimethyl-6H-thieno[3,2-f][1,2,4]triazolo[4,3-a][1,4]diazepin-6-yl)-2,28-dioxo-6,9,12,15,18,21,24,27-octaoxa-3-azahentriacontyl)oxy)phenyl)-3-(3,4-dimethoxyphenyl)propyl (2*S*)-1-((*S*)-2-(3,4,5-trimethoxyphenyl)butanoyl)piperidine-2-carboxylate (1e)**

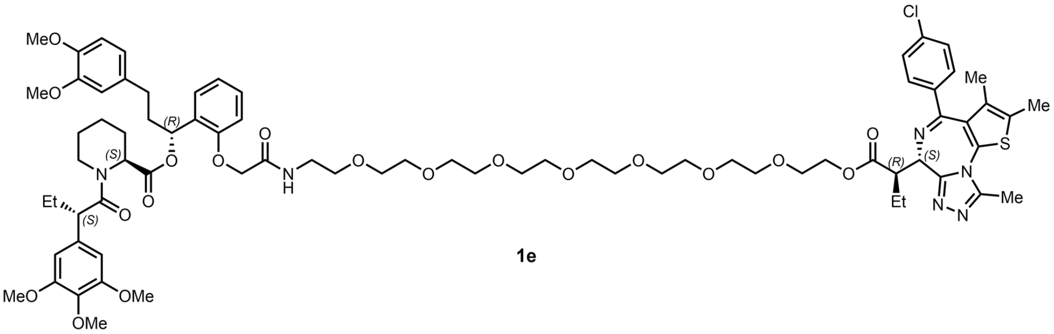

**1e**

Prepared according to **general procedures B and C**. Following **general procedure B**: **Int-1e-a** (30 mg, 0.034 mmol) and 4 M HCl in 1,4-dioxane (0.170 mL, 0.68 mmol) in $CH_2Cl_2$ (1 mL) gave crude **int-1e-b** 2-[2-[2-[2-[2-[2-[2-(2-aminoethoxy)ethoxy]ethoxy]ethoxy]ethoxy]ethoxy]ethoxy]ethyl (2R)-2-[(9S)-7-(4-chlorophenyl)-4,5,13-trimethyl-3-thia-1,8,11,12-tetrazatricyclo[8.3.0.02,6]trideca-2(6),4,7,10,12-pentaen-9-yl]butanoate (25 mg, 89%) as a yellow oil. Following **general procedure C**: *ortho*-AP1867 (50 mg, 0.072 mmol), EDCI.HCl (14 mg, 0.072 mmol), 1-hydroxy-2,5-pyrrolidinedione (9 mg, 0.079 mmol) and DMAP (1 mg, 0.007 mmol) in DMF (3 mL) then **int-1e-b** (14 mg, 0.018 mmol), *i*-$Pr_2NEt$ (0.007 mL, 0.053 mmol), the *ortho*-AP1867 NHS ester (25 mg, 0.032 mmol) in DMF (1 mL). Purification by HPLC (AccQPrep, C18, 5-95% MeCN in $H_2O$ + 0.1% formic acid) gave the title compound (10 mg, 37%) as a yellow oil. **$^1H$ NMR** (400 MHz, $CDCl_3$): 7.40-7.31 (4H), 7.25-7.15 (1), 6.92-6.86 (1H), 6.84-6.75 (2H), 6.72-6.66 (2H), 6.49 (1H), 6.43 (1H), 6.20=6.15 (1H), 5.53-5.48 (1H), 4.68-4.59 (1H), 4.58-4.51 (1H), 4.49-4.43 (1H), 4.42-4.34 (1H), 4.30-4.24 (1H), 4.05-3.97 (1H), 3.90-3.84 (8H), 3.83-

3.78 (4H), 3.73-3.69 (6H), 3.68-3.57 (20H), 3.56-3.52 (4H), 3.52-3.42 (2H), 2.68 (3H), 2.66-2.47 (2H), 2.44 (3H), 2.31-2.00 (4H), 1.80-1.73 (1H), 1.73-1.68 (4H), 1.59 (9H), 1.50-1.37 (1H), 1.32-1.18 (2H), 1.10-1.01 (3H), 0.94-0.80 (3H). **HRMS** (ESI/TOF) m/z [M+H]+ calcd. for $C_{75}H_{100}ClN_6O_{19}S$: 1455.6453; found: 1455.6479.

#### Synthesis of compound 1f

##### 3-((*tert*-Butoxycarbonyl)amino)propyl (2*R*)-2-((6*S*)-4-(4-chlorophenyl)-2,3,9-trimethyl-6H-thieno[3,2-f][1,2,4]triazolo[4,3-a][1,4]diazepin-6-yl)butanoate (Int-1f-a)

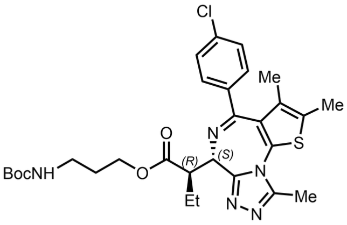

**Int-1f-a**

Prepared according to **general procedure A**: (+)-Et-JQ1 carboxylic acid (100 mg, 0.23 mmol), thionyl chloride (0.025 mL, 0.35 mmol) in THF (5 mL), then Et-JQ1 acid chloride (50 mg, 0.11 mmol) and 3-(boc-amino)-1-propanol (59 mg, 0.34 mmol) in $CH_2Cl_2$ (1 mL). HPLC purification (ACCQ-Prep, C18, 5-95% MeCN in $H_2O$ + 0.1% formic acid) gave the title compound (45 mg, 65%) as a white solid. **$^1$H NMR** (400 MHz, CDCl3): 7.34 (s, 4H), 4.84-4.73 (br s, 1H), 4.34 (t, 2H, J = 6.0 Hz), 4.27 (s, 1H, J = 10.8 Hz), 3.99 (dt, 1H, J = 10.5 Hz, J = 2.2 Hz), 3.31-3.23 (m, 2H), 2.69 (s, 3H), 2.44 (s, 3H), 2.25-2.15 (m, 1H), 2.00-1.92 (m, 2H), 1.77-1.67 (m, 1H), 1.71 (s, 3H), 1.46 (s, 9H), 1.06 (t, 3H, J = 7.3 Hz).

#### (1*R*)-1-(2-(2-((3-(((2*R*)-2-((6*S*)-4-(4-Chlorophenyl)-2,3,9-trimethyl-6H-thieno[3,2-f][1,2,4]triazolo[4,3-a][1,4]diazepin-6-yl)butanoyl)oxy)propyl)amino)-2-oxoethoxy)phenyl)-3-(3,4-dimethoxyphenyl)propyl (2*S*)-1-((*S*)-2-(3,4,5-trimethoxyphenyl)butanoyl)piperidine-2-carboxylate (1f)

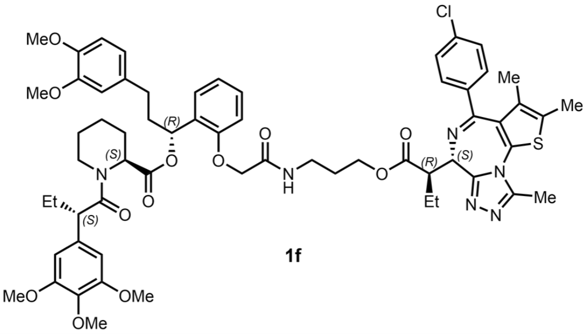

**1f**

Prepared according to **general procedures B and C**. Following **general procedure B**: **Int-1f-a** (45 mg, 0.077 mmol) and 4 M HCl in 1,4-dioxane (0.38 mL, 1.54 mmol) in $CH_2Cl_2$ (1 mL) gave crude **int-1f-b** 3-aminopropyl(2R)-2-[(9S)-7-(4-chlorophenyl)-4,5,13-trimethyl-3-thia-1,8,11,12-tetrazatricyclo[8.3.0.02,6]trideca-2(6),4,7,10,12-pentaen-9-yl]butanoate (32 mg, 86%) as a yellow oil. Following **general procedure C**: *ortho*-AP1867 (50 mg, 0.072 mmol), EDCI.HCl (14 mg, 0.072 mmol), 1-hydroxy-2,5-pyrrolidinedione (9 mg, 0.079 mmol) and DMAP (1 mg, 0.007 mmol) in DMF (3 mL) then **int-1f-b** (16 mg, 0.033 mmol), $i\text{-}Pr_2NEt$ (0.007 mL, 0.049 mmol), the *ortho*-AP1867 NHS ester (13 mg, 0.016 mmol) in DMF (1.5 mL). Purification by HPLC (AccQPrep, C18, 5-95% MeCN in $H_2O$ + 0.1% formic acid) gave the title compound (15 mg, 75%) as a yellow oil. **$^1H$ NMR** (400 MHz, $CDCl_3$): 7.38-7.30 (4H), 7.25-7.18 (1H), 6.91-6.85 (1H), 6.82-6.64 (4H), 6.51 (1H), 6.41 (1H), 6.21-6.16 (1H), 5.53-5.48 (1H), 4.69-4.42 (2H), 4.28-4.17 (3H), 3.99-3.80 (11H), 3.72 (4H), 3.61-3.55 (1H), 3.46-3.25 (2H), 2.68 (3H), 2.63-2.45 (2H), 2.43 (3H), 2.29-1.87 (10H), 1.85-1.73 (1H), 1.71-1.49 (9H), 1.47-1.14 (2H), 1.07-0.99 (3H), 0.93-0.76 (3H). **HRMS** (ESI/TOF) m/z [M+H]+ calcd. for $C_{62}H_{74}ClN_6O_{12}S$: 1161.4774; found: 1161.4779.

<u>Synthesis of compound 1g</u>

**4-((*tert*-Butoxycarbonyl)amino)butyl (2*R*)-2-((6*S*)-4-(4-chlorophenyl)-2,3,9-trimethyl-6H-thieno[3,2-f][1,2,4]triazolo[4,3-a][1,4]diazepin-6-yl)butanoate (Int-1g-a)**

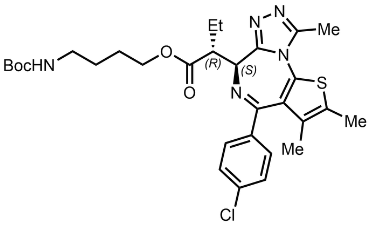

**Int-1g-a**

Prepared according to **general procedure A**: (+)-Et-JQ1 carboxylic acid (100 mg, 0.23 mmol), thionyl chloride (0.025 mL, 0.35 mmol) in THF (5 mL), then Et-JQ1 acid chloride (50 mg, 0.11 mmol) and 4-(boc-amino)-1-butanol (63 mg, 0.34 mmol) in $CH_2Cl_2$ (1 mL). HPLC purification (ACCQ-Prep, C18, 5-95% MeCN in $H_2O$ + 0.1% formic acid) gave the title compound (50 mg, 71%) as a white solid. **$^1H$ NMR** (400 MHz, $CDCl_3$): 7.38-7.32 (m, 4H), 4.60-4.49 (brs, 1H), 4.33-4.23 (m, 3H), 3.98 (dt, 1H, J = 10.4 Hz, J = 2.9 Hz), 3.24-3.16 (m, 2H), 2.68 (s, 3H), 2.44 (s, 3H), 2.26-2.15 (m, 1H), 1.84-1.74 (m, 2H), 1.71 (s, 3H), 1.70-1.59 (m, 3H), 1.47 (s, 9H), 1.05 (t, 3H, J = 7.3 Hz).

**(1*R*)-1-(2-(2-((4-(((2*R*)-2-((6*S*)-4-(4-Chlorophenyl)-2,3,9-trimethyl-6H-thieno[3,2-f][1,2,4]triazolo[4,3-a][1,4]diazepin-6-yl)butanoyl)oxy)butyl)amino)-2-oxoethoxy)phenyl)-3-(3,4-dimethoxyphenyl)propyl (2*S*)-1-((*S*)-2-(3,4,5-trimethoxyphenyl)butanoyl)piperidine-2-carboxylate (1g)**

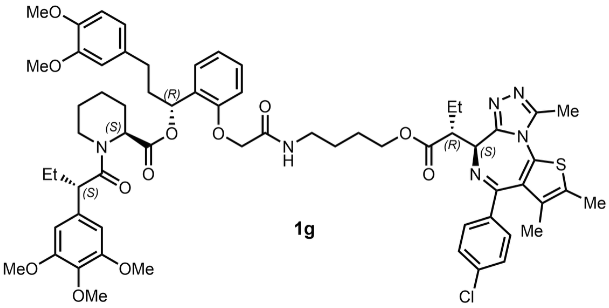

**1g**

Prepared according to **general procedures B and C**. Following **general procedure B**: **Int-1g-a** (50 mg, 0.083 mmol) and 4 M HCl in 1,4-dioxane (0.42 mL, 1.67 mmol). in $CH_2Cl_2$ (1 mL) gave crude **int-1g-b** 4-aminobutyl (2R)-2-[(9S)-7-(4-chlorophenyl)-4,5,13-trimethyl-3-thia-1,8,11,12-tetrazatricyclo[8.3.0.02,6]trideca-2(6),4,7,10,12-pentaen-9-yl]butanoate (36 mg, 86%) as a yellow oil. Following **general procedure C**: *ortho*-AP1867 (50 mg, 0.072 mmol), EDCI.HCl (14 mg, 0.072 mmol), 1-hydroxy-2,5-pyrrolidinedione (9 mg, 0.079 mmol) and DMAP (1 mg, 0.007 mmol) in DMF (3 mL) then **int-1g-b** (16 mg, 0.033 mmol), *i*-$Pr_2NEt$ (0.007 mL, 0.049 mmol), the *ortho*-AP1867 NHS ester (13 mg, 0.016 mmol) in DMF (1.5 mL). Purification by HPLC (AccQPrep, C18, 5-95% MeCN in $H_2O$ + 0.1% formic acid) gave the title compound (15 mg, 74%) as a yellow oil. **$^1H$ NMR** (400 MHz, $CDCl_3$): 7.38 -7.32 (4H), 7.26-7.17 (1H), 6.91-6.85 (1H), 6.82-6.74 (2H), 6.72-6.65 (2H), 6.51 (1H), 6.44-6.38 (1H), 6.21-6.13 (1H), 5.52-5.49 (1H), 4.66-4.44 (2H), 4.29-4.13 (3H), 3.99-3.90 (1H), 3.89-3.79 (10H), 3.73 (4H), 3.62-3.56 (1H), 3.35-3.20 (2H), 2.68 (3H), 2.63-2.49 (2H), 2.43 (3H), 2.28-1.74 (10H), 1.73-1.50 (11H), 1.49-1.08 (3H), 1.07-0.97 (3H), 0.94-0.75 (3H). **HRMS** (ESI/TOF) m/z [M+H]+ calcd. for $C_{63}H_{75}ClN_6O_{12}S$: 1175.4930; found: 1175.4943.

<u>Synthesis of compound 1h</u>

**6-((*tert*-Butoxycarbonyl)amino)hexyl (2*R*)-2-((6*S*)-4-(4-chlorophenyl)-2,3,9-trimethyl-6H-thieno[3,2-f][1,2,4]triazolo[4,3-a][1,4]diazepin-6-yl)butanoate (int-1h-a)**

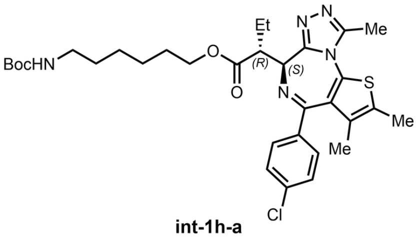

**int-1h-a**

Prepared according to **general procedure E**: Et-JQ1carboxylic acid (30 mg, 0.07 mmol, 1.0 equiv), DIC (43 µL, 0.28 mmol, 4.0 equiv), DMAP (11 mg, 0.091 mmol, 1.3 equiv) and *tert*-butyl (6-hydroxyhexyl)carbamate (61 mg, 0.28 mmol, 4 equiv) in $CH_2Cl_2$ (2mL, 0.035 M). Purification by flash column chromatography (C18, 5-95% MeCN in $H_2O$ + 0.1% formic acid) afforded the title compound (14.4 mg, 33%) as a colourless oil. **$^1H$ NMR** (500 MHz, $CDCl_3$) $\delta_H$: 7.36 – 7.28 (m, 4H), 4.51 (s, 1H), 4.35 – 4.12 (m, 3H), 3.95 (td, J = 10.7, 3.7 Hz, 1H), 3.10 (q, J = 6.7 Hz, 2H), 2.66 (s, 3H), 2.41 (s, 3H), 2.25 – 2.10 (m, 1H), 1.82 – 1.59 (m, 6H), 1.54 – 1.20 (m, 15H), 1.02 (t, J = 7.4 Hz, 3H). **LCMS** ($ESI^+$) $C_{32}H_{43}ClN_5O_4S^+$ $[M+H]^+$ found 628.0, expected 628.3.

#### (1*R*)-1-(2-(2-((6-(((2*R*)-2-((6*S*)-4-(4-Chlorophenyl)-2,3,9-trimethyl-6H-thieno[3,2-f][1,2,4]triazolo[4,3-a][1,4]diazepin-6-yl)butanoyl)oxy)hexyl)amino)-2-oxoethoxy)phenyl)-3-(3,4-dimethoxyphenyl)propyl (2*S*)-1-((*S*)-2-(3,4,5-trimethoxyphenyl)butanoyl)piperidine-2-carboxylate (1h)

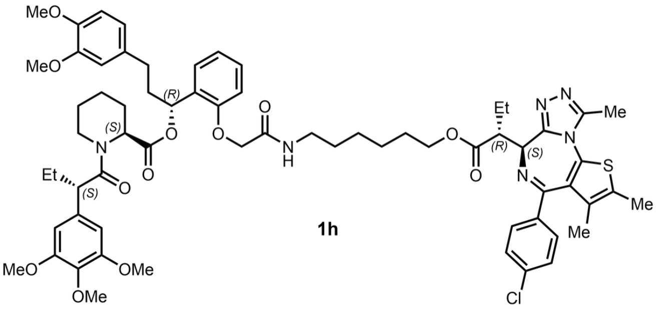

**1h**

Following **general procedure G**: **int-1h-a** (14 mg, 0.023 mmol, 1.0 equiv) in formic acid (1 mL, 0.023 M) at room temperature for 16 h. The mixture was concentrated under reduced pressure to afford **int-1h-b** 6-(((2R)-2-((6S)-4-(4-chlorophenyl)-2,3,9-trimethyl-6H-thieno[3,2-f][1,2,4]triazolo[4,3-a][1,4]diazepin-6-yl)butanoyl)oxy)hexan-1-aminium formate, which was used in the next step without further purification. **LCMS** ($ESI^+$) $C^{27}H^{35}ClN^5O^2S^+$ $[M+H]^+$ found 528.0, expected 528.2. $i\text{-}Pr_2NEt$ (44 µL, 0.25 mmol, 10 equiv) and T3P (40 mg, 0.125 mmol, 5.0 equiv) were added to a solution of *ortho*-AP1867 (17 mg, 0.025 mmol, 1.0 equiv) and **int-1h-b** (14 mg, 0.025 mmol, 1.0 equiv) in $CH_2Cl_2$ (1 mL, 0.025 M) at room temperature and the reaction was allowed to stir for 16 h. The reaction mixture was diluted with $H_2O$ and extracted with EtOAc (3Ï). The combined organic layer was washed with brine, dried over $Na_2SO_4$, filtered and concentrated under reduced pressure. The crude residue was purified by HPLC (C18, 5-95% MeCN in $H_2O$ + 0.1% formic acid) to give the title compound (5.9 mg, 20%) as a white solid after freeze-drying. **$^1H$ NMR** (500 MHz, $CDCl_3$) $\delta_H$: 7.35 – 7.28 (m, 4H), 7.19 (ddd, J = 9.0, 7.5, 1.7 Hz, 1H), 7.14 (t, J = 5.9 Hz, 1H), 6.85 (ddd, J = 7.5, 5.5, 2.0 Hz, 1H), 6.79 – 6.71 (m, 2H), 6.69 – 6.63 (m, 2H), 6.48 (s, 2H), 6.14 (dd, J = 8.0, 6.2 Hz, 1H), 5.57 – 5.46 (m, 1H), 4.62 – 4.41 (m, 2H), 4.29 – 4.10 (m, 2H), 3.94 (ddd, J = 12.1, 9.9, 3.7 Hz, 1H), 3.88 – 3.81 (m, 9H), 3.79 (s, 2H), 3.69 (s, 4H), 3.57 (t, J = 7.2 Hz, 1H), 3.28 – 3.16 (m, 2H), 2.66 (d, J = 1.2 Hz, 3H), 2.61 – 2.49 (m, 1H), 2.46 – 2.38 (m, 3H), 2.25 – 2.01 (m, 3H), 1.92 (ddd, J = 13.6, 9.6, 6.7 Hz, 1H), 1.76 (dq, J = 14.6, 7.3 Hz, 1H), 1.70 – 1.65 (m, 3H), 1.65 – 1.17 (m, 20H), 1.01 (t, J = 7.4 Hz, 3H), 0.93 – 0.83 (m, 3H). **HRMS** ($ESI^+$) $C_{65}H_{80}ClN_6O_{12}S^+$ $[M+H]^+$ found 1203.52620, expected 1203.52380 (+2.0 ppm).

<u>Synthesis of compound 1i</u>

**(1*R*)-1-(2-(2-((6-((2*R*)-2-((6*S*)-4-(4-Chlorophenyl)-2,3,9-trimethyl-6H-thieno[3,2-f][1,2,4]triazolo[4,3-a][1,4]diazepin-6-yl)butanamido)hexyl)amino)-2-oxoethoxy)phenyl)-3-(3,4-dimethoxyphenyl)propyl (2*S*)-1-((*S*)-2-(3,4,5-trimethoxyphenyl)butanoyl)piperidine-2-carboxylate (1i)**

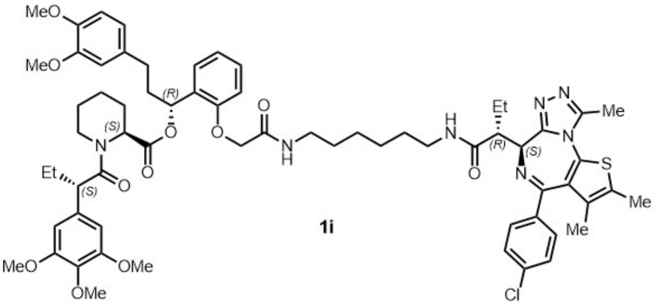

**1i**

Prepared according to **general procedures D** and **F**. Following **general procedure D**: *ortho*-AP1867 (72 mg, 0.10 mmol, 1.0 equiv), *tert*-butyl (6-aminohexyl)carbamate (32 mg, 0.15 mmol, 1.5 equiv), HATU (67 mg, 0.175 mmol, 1.75 equiv) and *i*-$Pr_2NEt$ (35 µL, 0.20 mmol, 2.0 equiv) in DMF (1 mL, 0.1 M). The reaction mixture was concentrated under reduced pressure, diluted with $H_2O$ and extracted with EtOAc (3Ï). The combined organic layer was washed with brine, dried over $Na_2SO_4$, filtered and concentrated under reduced pressure. Purification by flash column chromatography ($SiO_2$, 0-20% MeOH in $CH_2Cl_2$) and then (0-100% EtOAc in n-heptane) afforded **int-1i-a** (R)-1-(2-(2-((6-((tert-butoxycarbonyl)-amino)hexyl)amino)-2-oxoethoxy)phenyl)-3-(3,4-dimethoxyphenyl)propyl (S)-1-((S)-2-(3,4,5-trimethoxyphenyl)butanoyl)piperidine-2-carboxylate (90 mg, quant.) as a colourless oil. **LCMS** ($ESI^+$) $C_{49}H_{70}N_3O_{12}^+$ $[M+H]^+$ found 892.5, expected 892.5. Following **general procedure F**: TFA (0.23 mL, 3.0 mmol, 30 equiv), **int-1i-a** (89 mg, 0.100 mmol, 1.0 equiv) in $CH_2Cl_2$ (2 mL, 0.05 M) afforded **int-1i-b** 6-(2-(2-((R)-3-(3,4-dimethoxyphenyl)-1-(((S)-1-((S)-2-(3,4,5-trimethoxyphenyl)-butanoyl)piperidine-2-carbonyl)oxy)propyl)phenoxy)acetamido)hexan-1-aminium 2,2,2-trifluoroacetate, which was used in the next step without further purification. **LCMS** ($ESI^+$) $C_{44}H_{62}N_3O_{10}^+$ $[M+H]^+$ found 792.5, expected 792.4. Following **general procedure D**: (+)-Et-JQ1 carboxylic acid (29 mg, 0.0675 mmol, 1.5 equiv), **int-1i-b** (41 mg, 0.045 mmol, 1.0 equiv), HATU (30 mg, 0.0788 mmol, 1.75 equiv) and *i*-$Pr_2NEt$ (39 µL, 0.225 mmol, 5.0 equiv) in DMF (0.9 mL, 0.05 M) at room temperature for 16 h. The reaction mixture was diluted with EtOAc and successively washed with $H_2O$ and brine. The organic layer was dried over $Na_2SO_4$, filtered and concentrated under reduced pressure. The crude residue was purified by flash column chromatography (C18, 5-95% MeCN in $H_2O$ + 0.1% formic acid) to afford the title compound (17 mg, 31%) as a white solid. **$^1H$ NMR** (500 MHz, $CDCl_3$) $\delta_H$: 7.34 (dd, J = 8.6, 1.9 Hz, 2H), 7.31 – 7.27 (m, 2H), 7.18 (ddd, J = 8.4, 7.4, 1.7 Hz, 1H), 7.12 (t, J = 5.9 Hz, 1H), 6.88 – 6.83 (m, 1H), 6.79 – 6.71 (m, 2H), 6.69 – 6.62 (m, 2H), 6.47 (s, 2H), 6.17 – 6.09 (m, 1H), 4.68 – 4.39 (m, 2H), 4.24 (dd, J = 9.6, 3.4 Hz, 1H), 3.92 – 3.75 (m, 17H), 3.69 (s, 5H), 3.56 (t, J = 7.4 Hz, 1H), 3.53 – 3.45 (m, 1H), 3.44 – 3.35 (m, 1H), 3.33 – 3.13 (m, 3H), 2.65 (d, J = 2.4 Hz, 3H), 2.60 – 2.47 (m, 2H), 2.40 (s, 3H), 2.26 – 2.18 (m, 1H), 2.18 – 1.99 (m, 4H), 1.91 (ddt, J = 13.2, 9.5, 6.5 Hz, 1H), 1.83 – 1.70 (m, 2H), 1.68 – 1.64 (m, 3H), 1.59 – 1.12 (m, 10H), 1.03 (td, J = 7.4, 2.2 Hz, 3H), 0.87 (t, J = 7.3 Hz, 3H). **HRMS** ($ESI^+$) $C_{65}H_{81}ClN_7O_{11}S^+$ $[M+H]^+$ found 1202.54184, expected 1202.53978 (+1.7 ppm).

<u>Synthesis of compound 1j</u>

#### ***tert*-Butyl 4-(2-(((2*R*)-2-((6*S*)-4-(4-chlorophenyl)-2,3,9-trimethyl-6H-thieno[3,2-f][1,2,4]triazolo[4,3-a][1,4]diazepin-6-yl)butanoyl)oxy)ethyl)piperidine-1-carboxylate (int-1j-a)**

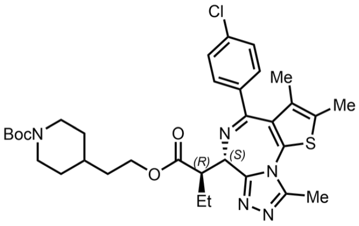

**Int-1j-a**

Prepared according to **general procedure A**: (+)-Et-JQ1 carboxylic acid (100 mg, 0.23 mmol), thionyl chloride (0.025 mL, 0.35 mmol) in THF (5 mL), then Et-JQ1 acid chloride (52 mg, 0.12 mmol) and N-Boc-4-Piperidine ethanol (53 mg, 0.23 mmol) in $CH_2Cl_2$ (1.5 mL). HPLC purification (ACCQ-Prep, C18, 5-95% MeCN in $H_2O$ + 0.1% formic acid) gave the title compound (21 mg, 27%) as a white solid.

**(1*R*)-1-(2-(2-(4-(2-(((2*R*)-2-((6*S*)-4-(4-Chlorophenyl)-2,3,9-trimethyl-6H-thieno[3,2-f][1,2,4]triazolo[4,3-a][1,4]diazepin-6-yl)butanoyl)oxy)ethyl)piperidin-1-yl)-2-oxoethoxy)phenyl)-3-(3,4-dimethoxyphenyl)propyl (2*S*)-1-((*S*)-2-(3,4,5-trimethoxyphenyl)butanoyl)piperidine-2-carboxylate (1j)**

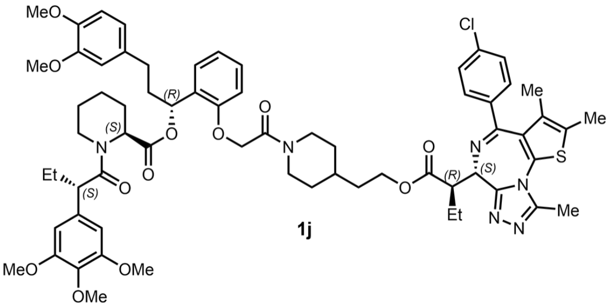

**1j**

Prepared according to **general procedures B and D**. Following **general procedure B**: **Int-1j-a** (74 mg, 0.12 mmol) and 4 M HCl in 1,4-dioxane (0.14 mL, 0.58 mmol). in $CH_2Cl_2$ (1 mL) gave crude **int-1j-b** 2-(4-piperidyl)ethyl (2R)-2-[(9S)-7-(4-chlorophenyl)-4,5,13-trimethyl-3-thia-1,8,11,12-tetrazatricyclo[8.3.0.02,6]trideca-2(6),4,7,10,12-pentaen-9-yl]butanoate.

Following **general procedure D**: *ortho*-AP1867 (15 mg, 0.022 mmol), **int-1j-b** (20 mg, 0.037 mmol), HATU (9 mg, 0.024 mmol) and *i*-$Pr_2NEt$ (0.009 mL, 0.065 mmol) in DMF (1 mL) .Purification by HPLC (AccQPrep, C18, 5-95% MeCN in $H_2O$ + 0.1% formic acid) gave the title compound (11 mg, 40%) as a yellow oil. **$^1H$ NMR** (400 MHz, $CDCl_3$): 7.38-7.31 (4H), 7.18-7.15 (1H), 6.97-6.83 (2H), 6.82-6.67 (3H), 6.45 (1H), 6.20-6.10 (1H), 5.57-5.52 (1H), 4.77-4.48 (3H), 4.38-4.18 (3H), 4.03-3.92 (1H), 3.90-3.83 (10H), 3.79-3.75 (2H), 3.69-3.60 (5H), 2.99-2.81 (1H), 2.73-2.66 (3H), 2.66-2.48 (3H), 2.46-2.41 (3H), 2.38-2.28 (1H), 2.24-2.08 (3H), 2.06-1.99 (3H), 1.82-1.54 (14H), 1.51-1.26 (3H), 1.24-1.11 (2H), 1.08-1.00 (3H), 0.97-0.82 (3H). **HRMS** (ESI/TOF) m/z [M+H]+ calcd. for $C_{66}H_{80}ClN_6O_{12}S$: 1215.5243; found: 1215.5262.

#### Synthesis of compound 1k

***tert*-Butyl 4-(2-(2-(((2*R*)-2-((6*S*)-4-(4-chlorophenyl)-2,3,9-trimethyl-6H-thieno[3,2-f][1,2,4]triazolo[4,3-a][1,4]diazepin-6-yl)butanoyl)oxy)ethoxy)ethyl)piperidine-1-carboxylate (int-1k-a)**

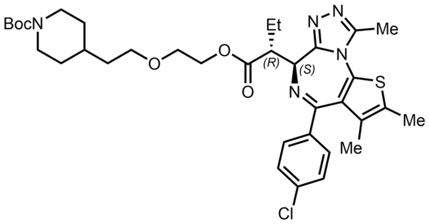

**Int-1k-a**

Prepared according to **general procedure A**: (+)-Et-JQ1 carboxylic acid (100 mg, 0.23 mmol), thionyl chloride (0.025 mL, 0.35 mmol) in THF (5 mL), then Et-JQ1 acid chloride (52 mg, 0.12 mmol) and *tert*-butyl 4-(4-hydroxybutyl)piperidine-1-carboxylate (60 mg, 0.23 mmol) in $CH_2Cl_2$ (1.5 mL). The reaction mixture was concentrated under reduced pressure to give the title compound (24 mg, 29%).

**(1*R*)-1-(2-(2-(4-(2-(2-(((2*R*)-2-((6*S*)-4-(4-Chlorophenyl)-2,3,9-trimethyl-6H-thieno[3,2-f][1,2,4]triazolo[4,3-a][1,4]diazepin-6-yl)butanoyl)oxy)ethoxy)ethyl)piperidin-1-yl)-2-**

**oxoethoxy)phenyl)-3-(3,4-dimethoxyphenyl)propyl (2*S*)-1-((*S*)-2-(3,4,5-trimethoxyphenyl)butanoyl)piperidine-2-carboxylate (1k)**

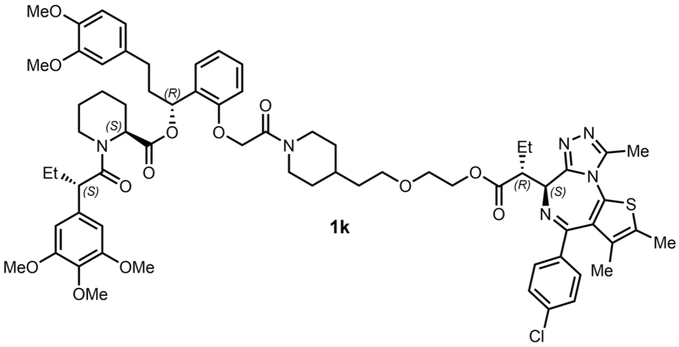

**1k**

Prepared according to **general procedures B and D**. Following **general procedure B**: **int-1k-a** (77 mg, 0.12 mmol) and 4 M HCl in 1,4-dioxane (0.14 mL, 0.58 mmol). in $CH_2Cl_2$ (1 mL) gave crude **int-1k-b** 4-(4-piperidyl)butyl (2R)-2-[(9S)-7-(4-chlorophenyl)-4,5,13-trimethyl-3-thia-1,8,11,12-tetrazatricyclo[8.3.0.02,6]trideca-2(6),4,7,10,12-pentaen-9-yl]butanoate (24 mg, 35%). Following **general procedure D**: *ortho*-AP1867 (15 mg, 0.022 mmol), **int-1k-b** (25 mg, 0.043 mmol), HATU (9 mg, 0.024 mmol) and $i\text{-}Pr_2NEt$ (0.009 mL, 0.065 mmol) in DMF (1 mL) .Purification by HPLC (AccQPrep, C18, 5-95% MeCN in $H_2O$ + 0.1% formic acid) gave the title compound (7 mg, 25%) as a yellow oil. **$^1H$ NMR** (400 MHz, CDCl3): 7.38-7.30 (4H), 7.22-7.15 (1H), 6.96-6.75 (3H), 6.74-6.66 (2H), 6.49-6.41 (2H), 6.20-6.10 (1H), 5.57-5.51 (1H), 4.76-4.61 (2H), 4.59-4.47 (1H), 4.31-4.18 (3H), 4.04-3.93 (1H), 3.91-3.81 (10H), 3.80-3.75 (2H), 3.71-3.64 (4H), 3.05-2.78 (2H), 2.71-2.66 (3H), 2.65-2.48 (3H), 2.47-2.40 (3H), 2.38-1.99 (5H), 1.79-1.61 (11H), 1.59-1.53 (4H), 1.52-1.21 (7H), 1.12-1.01 (5H), 0.95-0.80 (3H). **HRMS** (ESI/TOF) m/z [M+H]+ calcd. for $C_{68}H_{84}ClN_6O_{12}S$: 1243.5556; found: 1243.5571.

#### Synthesis of compound 1l

##### *tert*-Butyl (2-((4'-(hydroxymethyl)-[1,1'-biphenyl]-3-yl)oxy)ethyl)carbamate (Int-1l-a)

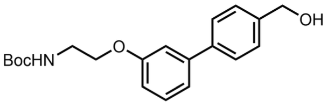

**int-1l-a**

*tert*-Butyl (2-(3-bromophenoxy)ethyl)carbamate (316 mg, 1.0 mmol, 1.0 equiv), (4-(hydroxymethyl)phenyl)boronic acid (182 mg, 1.2 mmol, 1.2 equiv), Tetrakis(triphenylphosphine)palladium(0) (58 mg, 0.05 mmol, 5 mol%), sodium carbonate (318 mg, 3.0 mmol, 3.0 equiv) and 3:1 1,4-dioxane/$H_2O$ (6.5 mL, 0.15 M) were combined in a microwave vial. The reaction was allowed to stir at 90 °C for 48 h. The reaction mixture was diluted with EtOAc and filtered through a celite pad and subsequently concentrated under reduced pressure. The crude residue was purified by flash column chromatography ($SiO_2$, 0-100% EtOAc in n-heptane) to afford the title compound (353 mg, quant.) as a yellow oil **$^1H$ NMR** (500 MHz, $CDCl_3$) $\delta_H$: 7.58 (d, *J* = 8.2 Hz, 2H), 7.44 (d, *J* = 8.3 Hz, 2H), 7.35 (t, *J* = 7.9 Hz, 1H), 7.19 (ddd, *J* = 7.7, 1.7, 0.9 Hz, 1H), 7.12 (t, *J* = 2.1 Hz, 1H), 6.88 (ddd, *J* = 8.2, 2.6, 0.9 Hz, 1H), 5.02 (s, 1H), 4.75 (d, *J* = 5.9 Hz, 2H), 4.08 (t, *J* = 5.1 Hz, 2H), 3.56 (q, *J* = 5.5 Hz, 2H), 1.71 (t, *J* = 5.9 Hz, 1H), 1.45 (s, 9H).

##### (3'-(2-((*tert*-Butoxycarbonyl)amino)ethoxy)-[1,1'-biphenyl]-4-yl)methyl (2*R*)-2-((6*S*)-4-(4-chlorophenyl)-2,3,9-trimethyl-6H-thieno[3,2-f][1,2,4]triazolo[4,3-a][1,4]diazepin-6-yl)butanoate (int-1l-b)

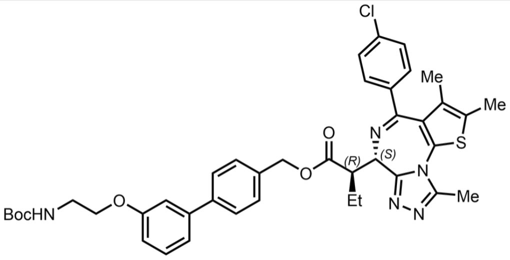

**int-1l-b**

**General Procedure E**: Et-JQ1carboxylic acid (28 mg, 0.065 mmol, 1.0 equiv), DIC (40 µL, 0.26 mmol, 4.0 equiv), DMAP (10 mg, 0.084 mmol, 1.3 equiv) **int-1l-a** (89 mg, 0.26 mmol, 4.0 equiv) in $CH_2Cl_2$ (0.8 mL) at room temperature for 30 min then at 40 °C for 16 h. Purification by flash column chromatography (C18, 5-95% MeCN in $H_2O$ + 0.1% formic acid) afforded the title compound (23.5 mg, 48%) as a colourless oil. **$^1H$ NMR** (500 MHz, $CDCl_3$) $\delta_H$: 7.56 (d, J = 8.3 Hz, 2H), 7.51 (d, J = 8.3 Hz, 2H), 7.36 (t, J = 7.9 Hz, 1H), 7.20 – 7.11 (m, 5H), 7.07 (t, J = 2.1 Hz, 1H), 6.89 (ddd, J = 8.2, 2.6, 0.9 Hz, 1H), 5.33 (s, 2H), 5.03 (s, 1H), 4.27 (d, J = 11.0 Hz, 1H), 4.13 – 3.97 (m, 3H), 3.56 (q, J = 5.5 Hz, 2H), 2.65 (s, 3H), 2.41 (s, 3H), 2.21 (dtd, J = 15.2, 7.6, 3.7 Hz, 1H), 1.77 – 1.67 (m, 1H), 1.65 (s, 3H), 1.45 (s, 9H), 1.04 (t, J = 7.4 Hz, 3H). **LCMS** ($ESI^+$) $C_{41}H_{44}ClN_5O_5S^+$ $[M+H]^+$ found 754.1, expected 754.3.

##### (1*R*)-1-(2-(2-((2-((4'-((((2*R*)-2-((6*S*)-4-(4-Chlorophenyl)-2,3,9-trimethyl-6H-thieno[3,2-f][1,2,4]triazolo[4,3-a][1,4]diazepin-6-yl)butanoyl)oxy)methyl)-[1,1'-biphenyl]-3-yl)oxy)ethyl)amino)-2-oxoethoxy)phenyl)-3-(3,4-dimethoxyphenyl)propyl (2*S*)-1-((*S*)-2-(3,4,5-trimethoxyphenyl)butanoyl)-piperidine-2-carboxylate (1l)

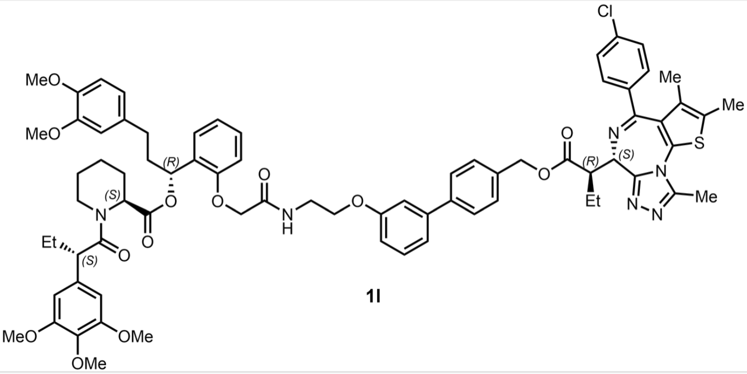

**1l**

Prepared according to **general procedures D and G**. Following **general procedure G**: **int-1l-b** (23 mg, 0.0305 mmol, 1.0 equiv) in formic acid (1 mL, 0.0305 M) for 16 h at room temperature. The reaction mixture was concentrated under reduced pressure and purified by flash column chromatography (C18, 5-95% MeCN in $H_2O$ + 0.1% formic acid) to afford **int-1l-c** 2-((4'-((((2R)-2-((6S)-4-(4-chlorophenyl)-2,3,9-trimethyl-6H-thieno[3,2-f][1,2,4]triazolo[4,3-a][1,4]diazepin-6-yl)butanoyl)oxy)methyl)-[1,1'-biphen-yl]-3-yl)oxy)ethan-1-aminium as a colourless oil, which was used in the next step without further purification. **LCMS** ($ESI^+$) $C_{36}H_{37}ClN_5O_3S+$ $[M+H]^+$ found 654.1, expected 654.2. Following **general procedure D**: *ortho*-AP1867 (18 mg, 0.026 mmol, 1.0 equiv), **int-1l-c** (18 mg, 0.026 mmol, 1.0 equiv), HATU (1.75 eq, 17 mg, 0.046 mmol) and *i*-$Pr_2NEt$ (23 µL, 0.13 mmol, 5.0 equiv) in DMF (1.04 mL, 0.025 M) at room temperature for 16 h. The reaction mixture was concentrated under reduced pressure and purified by flash column chromatography (C18, 5-95% MeCN in $H_2O$ + 0.1% formic acid) to afford the title compound (11.8 mg, 34%) as a white solid qfter freeze-drying. **$^1H$ NMR** (500 MHz, $CDCl_3$) $\delta_H$: 7.52 (d, J = 8.5 Hz, 2H), 7.48 (d, J = 8.3 Hz, 2H), 7.32 – 7.27 (m, 1H), 7.19 – 7.14 (m, 5H), 7.11 (dt, J = 7.8, 1.1 Hz, 1H), 7.02 (q, J = 2.1 Hz, 1H), 6.85 (td, J = 7.5, 1.0 Hz, 1H), 6.81 – 6.70 (m, 4H), 6.65 – 6.59 (m, 2H), 6.45 (s, 2H), 6.15 (dd, J = 8.0, 6.1 Hz, 1H), 5.44 (d, J = 5.1 Hz, 1H), 5.32 (s, 2H), 4.60 – 4.54 (m, 1H), 4.47 (d, J = 15.0 Hz, 1H), 4.26 (dd, J = 11.0, 1.2 Hz, 1H), 4.14 – 3.98 (m, 3H), 3.86 – 3.76 (m, 12H), 3.67 (s, 6H), 3.64 – 3.58 (m, 1H), 3.55 (t, J = 7.2 Hz, 1H), 2.65 (s, 3H), 2.61 – 2.49 (m, 2H), 2.46 – 2.42 (m, 1H), 2.40 (d, J = 0.9 Hz, 3H), 2.24 – 2.15 (m, 2H), 2.11 – 2.03 (m, 1H), 1.91 (ddt, J = 18.1, 14.4, 7.1 Hz, 1H), 1.78 – 1.67 (m, 1H), 1.65 (d, J = 0.9 Hz, 4H), 1.59 – 1.51 (m, 2H), 1.46 (dd, J = 20.2, 11.3 Hz, 1H), 1.38 – 1.22 (m, 2H), 1.15 (d, J = 13.8 Hz, 1H), 1.04 (t, J = 7.4 Hz, 3H), 0.86 (t, J = 7.3 Hz, 3H). **HRMS** ($ESI^+$) $C_{74}H_{82}ClN_6O_{13}S^+$ $[M+H]^+$ found 1329.5380, expected 1329.5344.

#### Synthesis of compound 1m

##### *tert*-Butyl (2-(3-(2-hydroxyethyl)phenoxy)ethyl)carbamate (int-1m-a)

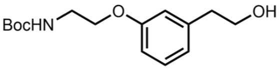

**int-1m-a**

3-(2-Hydroxyethyl)phenol (1.38 g, 10 mmol, 1.0 equiv), tert-butyl (2-bromoethyl)carbamate (2.69 g, 12 mmol, 1.2 equiv) and potassium carbonate (3.45 g, 25 mmol, 2.5 equiv) were combined in acetone (20 mL, 0.5 M). The reaction mixture was allowed to stir at 60 °C for 12 h. The reaction mixture was allowed to cool to ambient temperature, passed through a celite plug, washing with EtOAc and concentrated under reduced pressure. The crude residue was purified by flash column coloumn chromatography ($SiO_2$, 0-100% EtOAc in n-heptane) to afford the title compound (1.86 g, 66%) as a colourless oil. **$^1H$ NMR** (500 MHz, $CDCl_3$) $\delta_H$: 7.23 (t, *J* = 7.7 Hz, 1H), 6.84 (d, *J* = 7.7 Hz, 1H), 6.80 – 6.73 (m, 2H), 4.99 (s, 1H), 4.01 (t, *J* = 5.1

Hz, 2H), 3.86 (q, *J* = 6.3 Hz, 2H), 3.53 (q, *J* = 5.4 Hz, 2H), 2.84 (t, *J* = 6.5 Hz, 2H), 1.48 – 1.41 (m, 10H). **LCMS** ($ESI^-$) $C_{15}H_{22}NO_4^-$ $[M-H]^-$ found 280.1, expected 280.2

##### 3-(2-((*tert*-Butoxycarbonyl)amino)ethoxy)phenethyl (2*R*)-2-((6*S*)-4-(4-chlorophenyl)-2,3,9-trimethyl-6H-thieno[3,2-f][1,2,4]triazolo[4,3-a][1,4]diazepin-6-yl)butanoate (int-1m-b)

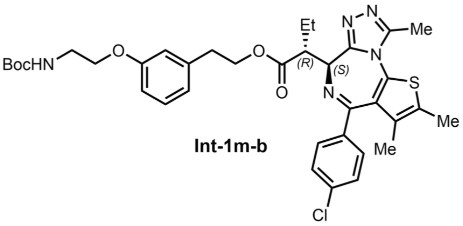

**Int-1m-b**

**General Procedure E**: Et-JQ1 carboxylic acid (28 mg, 0.065 mmol, 1.0 equiv), DIC (43 µL, 0.26 mmol, 4.0 equiv) and DMAP (10 mg, 0.084 mmol, 1.3 equiv) and **int-1m-b** (73 mg, 0.26 mmol, 4 equiv) in $CH_2Cl_2$ (0.8 mL) at room temperature for 30 min then at 40 °C for 16 h. Purification by automated column chromatography (C18, 5-95% MeCN in $H_2O$ + 0.1% formic acid) to afford the title compound (18.7 mg, 42%) as a colourless oil. **$^1H$ NMR** (500 MHz, $CDCl_3$) $\delta_H$: 7.33 – 7.26 (m, 4H), 7.20 (t, *J* = 7.8 Hz, 1H), 6.88 (d, *J* = 7.8 Hz, 1H), 6.82 (t, *J* = 2.0 Hz, 1H), 6.76 (dd, *J* = 8.7, 2.1 Hz, 1H), 4.99 (s, 1H), 4.59 – 4.32 (m, 2H), 4.24 (d, *J* = 11.0 Hz, 1H), 4.09 – 3.88 (m, 3H), 3.50 (q, *J* = 5.4 Hz, 2H), 3.01 (td, *J* = 7.1, 4.0 Hz, 2H), 2.67 (s, 3H), 2.41 (d, *J* = 1.0 Hz, 3H), 2.25 – 2.07 (m, 1H), 2.00 (s, 2H), 1.65 – 1.57 (m, 2H), 1.44 (s, 9H), 0.95 (t, *J* = 7.4 Hz, 3H). **LCMS** ($ESI^+$) $C_{36}H_{43}ClN_5O_5S^+$ $[M+H]^+$ found 691.9, expected 692.3.

##### (1*R*)-1-(2-(2-((2-(3-(2-(((2*R*)-2-((6*S*)-4-(4-Chlorophenyl)-2,3,9-trimethyl-6H-thieno[3,2-f][1,2,4]triazolo[4,3-a][1,4]diazepin-6-yl)butanoyl)oxy)ethyl)phenoxy)ethyl)amino)-2-oxoethoxy)phenyl)-3-(3,4-dimethoxyphenyl)propyl (2*S*)-1-((*S*)-2-(3,4,5-trimethoxyphenyl)butanoyl)piperidine-2-carboxylate (1m)

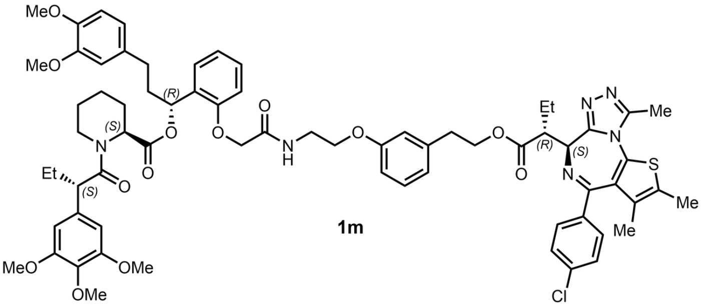

**1m**

Following **general procedure G**: **int-1m-b** (14 mg, 0.023 mmol, 1.0 equiv) in formic acid (1 mL, 0.02 M) for 16 h at room temperature. The reaction mixture was concentrated under reduced pressure and purified by flash column chromatography (C18, 5-95% MeCN in $H_2O$ + 0.1% formic acid) to afford **int-1m-c** 2-(3-(2-(((2R)-2-((6S)-4-(4-chlorophenyl)-2,3,9-trimethyl-6H-thieno[3,2-f][1,2,4]triazolo[4,3-a][1,4]diazepin-6-yl)butanoyl)oxy)ethyl)phenoxy)ethan-1-aminium formate (13.3 mg, quant.) as a pale-yellow oil. **LCMS** ($ESI^+$) $C_{31}H_{35}ClN_5O_3S^+$ $[M+H]^+$ found 592.0, expected 592.2. *ortho* AP-1867 (15 mg, 0.021 mmol, 1.0 equiv), **int-1m-c** (13 mg, 0.021 mmol, 1.0 equiv) and T3P (31 µL, 0.105 mmol, 5.0 equiv) were combined in $CH_2Cl_2$ (1.05 mL, 0.02 M). *i*-$Pr_2NEt$ (37 µL, 0.21 mmol, 10 equiv) was added and the reaction was allowed to stir at room temperature for 16 h. The reaction mixture was concentrated under reduced pressure and purified by flash column chromatography (C18, 5-95% MeCN in $H_2O$ + 0.1% formic acid) to afford the title compound as a white solid after freeze drying. **$^1H$ NMR**

(500 MHz, $CDCl_3$) $\delta_H$: 7.41 – 7.35 (m, 1H), 7.32 – 7.27 (m, 4H), 7.21 – 7.11 (m, 2H), 6.89 – 6.81 (m, 2H), 6.79 – 6.72 (m, 4H), 6.69 – 6.61 (m, 3H), 6.46 (s, 2H), 6.14 (dd, J = 8.0, 6.1 Hz, 1H), 5.55 – 5.38 (m, 1H), 4.55 (d, J = 14.8 Hz, 1H), 4.46 – 4.38 (m, 3H), 4.28 (d, J = 10.9 Hz, 1H), 3.99 – 3.88 (m, 3H), 3.85 – 3.80 (m, 11H), 3.78 (s, 2H), 3.68 (s, 5H), 3.60 – 3.49 (m, 2H), 3.02 – 2.93 (m, 2H), 2.82 (s, 3H), 2.60 – 2.49 (m, 2H), 2.44 (s, 4H), 2.24 – 2.17 (m, 1H), 2.12 – 2.01 (m, 4H), 1.97 – 1.89 (m, 1H), 1.79 – 1.70 (m, 1H), 1.68 (s, 3H), 1.66 – 1.57 (m, 3H), 0.94 (t, J = 7.5 Hz, 4H), 0.86 (t, J = 7.3 Hz, 3H). **HRMS** ($ESI^+$) $C_{69}H_{80}ClN_6O_{13}S^+$ $[M+H]^+$ found 1267.5230, expected 1267.5187.

### Synthesis of Series 2 Compounds

#### Synthesis of (+)-Et-JQ1-azide

##### (2*R*)-2-((6*S*)-4-(4-Chlorophenyl)-2,3,9-trimethyl-6H-thieno[3,2-f][1,2,4]triazolo[4,3-a][1,4]diazepin-6-yl)-*N*-isopropylbutanamide (Et-JQ1-amide)

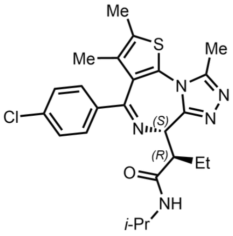

**Et-JQ1-amide**

A solution of (+)-Et-JQ1 carboxylic acid (135 mg, 0.315 mmol, 1.0 equiv), HATU (168 mg, 0.441 mmol, 1.4 equiv) and $i\text{-}Pr_2NEt$ (160 μL, 0.94 mmol, 3.0 equiv) in DMF (3 mL, 0.1 M) was stirred at room temperature for 15 min. Isopropylamine (270 μL, 3.2 mmol, 10 equiv) was then added and the reaction mixture stirred for a further 1 h. The reaction mixture was partitioned between EtOAc and water, the organic layer washed with water twice, then brine. The organic layer was dried over $Na_2SO_4$ and concentrated under reduced pressure to afford the title compound (140 mg, 0.298 mmol, 95%) as a white solid.**$^1$H NMR** (500 MHz, $CDCl_3$) δ 7.36 (d, J = 8.5 Hz, 2H), 7.30 (d, J = 8.8 Hz, 2H), 6.14 (d, J = 8.0 Hz, 1H), 4.28 – 4.17 (m, 2H), 3.42 (td, J = 10.3, 3.7 Hz, 1H), 2.65 (s, 3H), 2.39 (s, 3H), 2.10 – 1.99 (m, 1H), 1.76 – 1.69 (m, 1H), 1.67 (s, 3H), 1.29 (d, J = 6.6 Hz, 3H), 1.21 (d, J = 6.6 Hz, 3H), 1.03 (t, J = 7.4 Hz, 3H); **$^{13}$C NMR** (126 MHz, $CDCl_3$) δ 172.8, 163.1, 155.1, 149.8, 136.8, 136.8, 132.1, 131.1, 130.9, 130.6, 130.0, 128.7, 59.5, 51.4, 41.5, 23.3, 23.1, 14.6, 13.2, 12.0, 12.0; **LCMS** m/z ($ESI^+$) 471 $[M+H]^+$.

##### *tert*-Butyl (4-((6*S*)-6-((*R*)-1-(isopropylamino)-1-oxobutan-2-yl)-2,3,9-trimethyl-6*H*-thieno[3,2-*f*][1,2,4]triazolo[4,3-*a*][1,4]diazepin-4-yl)phenyl)carbamate (Et-JQ1-BocAmine)

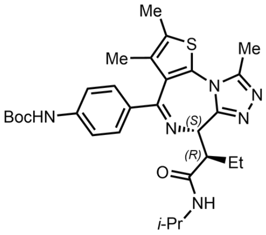

**Et-JQ1-BocAmine**

A degassed suspension of **Et-JQ1-amide** (140 mg, 0.298 mmol, 1.0 equiv), *tert*-butyl carbamate (175 mg, 1.49 mmol, 5 equiv), XPhos Pd G3 (44 mg, 0.18 mmol, 0.18 equiv) and cesium carbonate (680 mg, 2.09 mmol, 7 equiv) in 1,4-dioxane (3 mL, 0.1 M) was heated under microwave irradiation to 120 °C for 30 min. The reaction mixture was diluted with EtOAc, filtered through a pad of celite and concentrated under reduced pressure. The crude residue was purified by flash column chromatography ($SiO_2$, $CH_2Cl_2$/MeOH, 0-15%) to afford the title compound (179 mg, 0.283 mmol, 95%) as an off-white solid. **$^1$H NMR** (500 MHz, $CDCl_3$) δ 7.40 – 7.27 (m, 4H), 6.38 (d, *J* = 8.0 Hz, 1H), 4.64 (s, 2H), 4.28 – 4.16 (m, 2H), 3.46 (td, *J* = 10.4, 3.6 Hz, 1H), 2.77 (s, 1H), 2.62 (s, 2H), 2.35 (d, *J* = 0.9 Hz, 2H), 2.10 – 1.97 (m, 1H), 1.77 – 1.63 (m, 1H), 1.62 – 1.57 (m, 2H), 1.45 (s, 6H), 1.42 (s, 9H), 1.27 (d, *J* = 6.6 Hz, 2H), 1.20 (d, *J* = 6.6 Hz, 2H), 1.00 (t, *J* = 7.4 Hz, 2H); **$^{13}$C NMR** (126 MHz, $CDCl_3$) δ 172.7, 163.4, 156.5,

155.4, 152.6, 149.6, 141.1, 132.4, 131.6, 131.4, 131.2, 130.4, 129.5, 80.7, 79.6, 67.1, 59.3, 51.2, 41.4, 38.7, 28.4, 28.3, 23.2, 23.1, 14.5, 13.1, 12.0, 11.9; **LCMS** *m/z* ($ESI^+$) 552 $[M+H]^+$.

##### (2*R*)-2-((6*S*)-4-(4-Aminophenyl)-2,3,9-trimethyl-6*H*-thieno[3,2-*f*][1,2,4]triazolo[4,3-*a*][1,4]diazepin-6-yl)-*N*-isopropylbutanamide (Et-JQ1-amine)

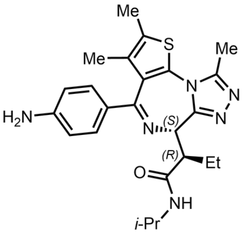

**Et-JQ1-amine**

TFA (0.62 mL, 8.1 mmol, 33 equiv) was added to a solution of **Et-JQ1-BocAmine** in $CH_2Cl_2$ (3 mL, 0.1 M). The reaction mixture was stirred at room temperature for 4 h, then concentrated under reduced pressure. The residue was freebased by SCX column, eluted with 3 M $NH_3$ in MeOH, to afford the title compound (111 mg, 0.246 mmol, quant.) as a tan solid. **$^1$H NMR** (500 MHz, $CDCl_3$) δ 7.24 (d, *J* = 8.0 Hz, 2H), 6.60 – 6.54 (m, 2H), 6.14 (d, *J* = 7.7 Hz, 1H), 4.28 – 4.15 (m, 2H), 3.90 (s, 2H), 3.38 (td, *J* = 10.2, 3.7 Hz, 1H), 2.63 (s, 3H), 2.39 (s, 3H), 2.06 (dqd, *J* = 13.0, 7.5, 3.7 Hz, 1H), 1.78 – 1.65 (m, 4H), 1.29 (d, *J* = 6.6 Hz, 3H), 1.21 (d, *J* = 6.5 Hz, 3H), 1.02 (t, *J* = 7.4 Hz, 3H); **$^{13}$C NMR** (126 MHz, $CDCl_3$) δ 172.7, 163.4, 155.6, 149.5, 148.8, 131.5, 131.5, 131.4, 130.2, 130.1, 128.5, 114.2, 59.0, 51.4, 41.3, 23.1, 23.1, 23.0, 14.4, 13.1, 12.0, 11.8; **LCMS** *m/z* ($ESI^+$) 451 $[M+H]^+$.

##### (2*R*)-2-((6*S*)-4-(4-Azidophenyl)-2,3,9-trimethyl-6*H*-thieno[3,2-*f*][1,2,4]triazolo[4,3-*a*][1,4]diazepin-6-yl)-*N*-isopropylbutanamide (Et-JQ1-azide)

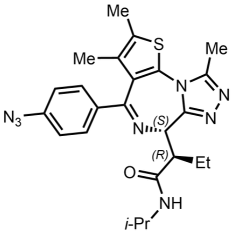

**Et-JQ1-azide**

$TMSN_3$ (48 µL, 0.36 mmol, 2.0 equiv), followed by *t*-BuONO (260 µL, 2.2 mmol, 12 equiv) were added to a solution of **Et-JQ1-amine** (82 mg, 0.18 mmol, 1.0 equiv) in MeCN (3.3 mL, 0.06 M). The reaction mixture was stirred at room temperature for 10 min, then concentrated under reduced pressure afford the title compound (87 mg, 0.18 mmol, quant.) as a yellow foam. **$^1$H NMR** (500 MHz, $CDCl_3$) δ 7.43 (d, *J* = 8.2 Hz, 2H), 6.99 – 6.94 (m, 2H), 5.99 (d, *J* = 7.9 Hz, 1H), 4.30 – 4.20 (m, 2H), 3.42 (td, *J* = 10.4, 3.5 Hz, 1H), 2.66 (s, 3H), 2.40 (s, 3H), 2.06 (dtd, *J* = 14.9, 7.4, 3.5 Hz, 1H), 1.68 (s, 4H), 1.31 (d, *J* = 6.6 Hz, 3H), 1.24 (d, *J* = 6.5 Hz, 3H), 1.04 (t, *J* = 7.4 Hz, 3H); **$^{13}$C NMR** (126 MHz, $CDCl_3$) δ 172.7, 163.0, 155.2, 149.7, 142.4, 135.1, 132.1, 131.2, 130.9, 130.8, 130.3, 119.0, 59.5, 51.6, 41.5, 23.3, 23.2, 14.6, 13.3, 12.1, 12.0; **LCMS** *m/z* ($ESI^+$) 477 $[M+H]^+$; **HRMS** calcd for $C_{24}H_{28}N_8OS+H^+$ 477.21796 found 477.21861.

#### Synthesis of compound 2a

##### (1*R*)-3-(3,4-Dimethoxyphenyl)-1-(2-(2-((2-(2-((1-(4-((6*S*)-6-((*R*)-1-(isopropylamino)-1-oxobutan-2-yl)-2,3,9-trimethyl-6H-thieno[3,2-f][1,2,4]triazolo[4,3-a][1,4]diazepin-4-yl)phenyl)-1H-1,2,3-triazol-4-yl)methoxy)ethoxy)ethyl)amino)-2-oxoethoxy)phenyl)propyl (2*S*)-1-((*S*)-2-(3,4,5-trimethoxyphenyl)butanoyl)piperidine-2-carboxylate (2a)

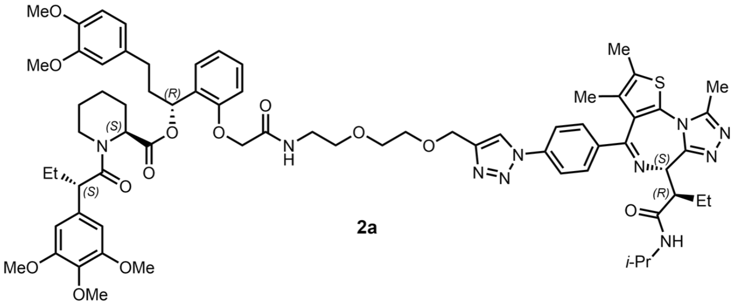

**2a**

The title compound was synthesised according to **General Procedure H**: 2-[2-(2-propynyloxy)ethoxy]ethylamine (7.4 µL, 0.052 mmol) and *ortho*-AP1867 (30 mg, 0.043 mmol). Purification by flash column chromatography ($SiO_2$, $CH_2Cl_2$/MeOH, 0-10%) afforded the intermediate compound (31 mg) as a brown oil. The amide intermediate (16 mg, 0.020 mmol) was reacted in the second step. Purification by preparative HPLC (C18, 5-95% MeCN in $H_2O$ + 0.1% formic acid) afforded the title compound (9.33 mg, 0.0072 mmol, 33% over two steps) as a white solid. **$^1$H NMR** (500 MHz, $CDCl_3$) δ 7.98 (d, *J* = 5.8 Hz, 1H), 7.69 – 7.65 (m, 2H), 7.52 (d, *J* = 8.3 Hz, 2H), 7.41 – 7.21 (m, 1H), 7.18 – 7.06 (m, 1H), 7.02 – 6.91 (m, 1H), 6.82 – 6.56 (m, 5H), 6.41 – 6.31 (m, 2H), 6.28 (dd, *J* = 7.9, 6.0 Hz, 1H), 6.06 (dd, *J* = 8.0, 5.8 Hz, 1H), 5.97 (dd, *J* = 11.7, 7.9 Hz, 1H), 5.47 – 5.38 (m, 1H), 4.67 – 4.33 (m, 5H), 4.25 – 4.16 (m, 2H), 3.81 – 3.73 (m, 9H), 3.70 (s, 2H), 3.60 (s, 4H), 3.58 – 3.32 (m, 8H), 2.61 (s, 3H), 2.59 – 2.30 (m, 5H), 2.27 – 1.80 (m, 4H), 1.78 – 1.42 (m, 9H), 1.39 – 1.22 (m, 3H), 1.18 (dd, *J* = 6.5,

1.9 Hz, 4H), 0.98 (t, *J* = 7.3 Hz, 3H), 0.85 – 0.67 (m, 3H); **$^{13}C$ NMR** (126 MHz, $CDCl_3$) δ 172.6, 172.5, 172.4, 171.3, 168.3, 162.8, 155.1, 154.0, 153.6, 153.4, 149.8, 149.0, 147.5, 146.3, 138.6, 138.4, 137.0, 135.5, 133.6, 132.3, 131.1, 131.0, 130.5, 130.2, 129.4, 128.6, 127.4, 122.2, 120.8, 120.3, 120.2, 120.1, 111.9, 111.8, 111.5, 111.4, 105.2, 104.7, 70.34, 70.26, 70.0, 69.9, 69.6, 67.5, 67.4, 64.7, 61.0, 60.9, 59.7, 56.4, 56.2, 56.08, 56.05, 56.01, 55.98, 55.9, 52.0, 51.6, 51.4, 50.6, 43.7, 41.5, 38.9, 36.9, 36.8, 31.7, 31.4, 28.5, 26.8, 25.5, 23.3, 23.2, 21.0, 14.7, 13.3, 12.8, 12.6, 12.1, 12.0; **LCMS** ($ESI^+$) $C_{69}H_{87}N_{10}O_{13}S^+$ $[M+H]^+$ found 1296, expected 1295.6.

#### Synthesis of compound 2b

**(1*R*)-3-(3,4-Dimethoxyphenyl)-1-(2-((1-(1-(4-((6*S*)-6-((*R*)-1-(isopropylamino)-1-oxobutan-2-yl)-2,3,9-trimethyl-6H-thieno[3,2-f][1,2,4]triazolo[4,3-a][1,4]diazepin-4-yl)phenyl)-1H-1,2,3-triazol-4-yl)-18-oxo-2,5,8,11,14-pentaoxa-17-azanonadecan-19-yl)oxy)phenyl)propyl (2*S*)-1-((*S*)-2-(3,4,5-trimethoxyphenyl)butanoyl)piperidine-2-carboxylate (2b)**

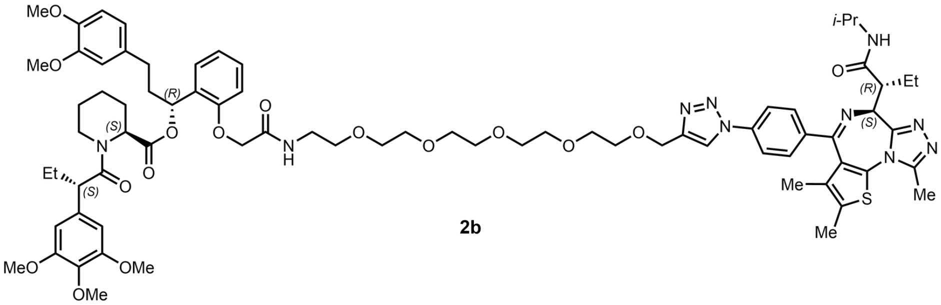

**2b**

The title compound was synthesised according to **General Procedure H:** 2-[2-[2-[2-(2-prop-2-ynoxyethoxy)ethoxy]ethoxy]ethoxy]ethanamine (15 µL, 0.055 mmol) and *ortho*-AP1867 (32 mg, 0.046 mmol). Purification by flash column chromatography ($SiO_2$, $CH_2Cl_2$/MeOH, 0-10%) afforded the intermediate compound (43 mg) as a brown oil. The amide intermediate (23 mg, 0.024 mmol) was reacted in the second step. Purification by preparative HPLC (C18, 5-95% MeCN in $H_2O$ + 0.1% formic acid) afforded the title compound (13.2 mg, 0.0092 mmol, 37% over two steps) as a white solid. **$^{1}H$ NMR** (500 MHz, $CDCl_3$) δ 8.05 (s, 1H), 7.76 – 7.70 (m, 2H), 7.59 (d, *J* = 8.3 Hz, 2H), 7.42 – 7.27 (m, 1H), 7.23 – 6.99 (m, 2H), 6.85 (t, *J* = 7.6 Hz, 1H), 6.80 – 6.72 (m, 2H), 6.71 – 6.62 (m, 2H), 6.48 – 6.38 (m, 2H), 6.37 – 6.05 (m, 2H), 5.48 (dd, *J* = 5.8, 2.2 Hz, 1H), 4.75 (s, 2H), 4.65 – 4.40 (m, 2H), 4.32 – 4.22 (m, 2H), 4.18 – 3.19 (m, 35H), 2.84 – 2.34 (m, 8H), 2.35 – 1.82 (m, 5H), 1.81 – 1.47 (m, 8H), 1.46 – 1.11 (m, 8H), 1.05 (t, *J* = 7.3 Hz, 3H), 0.87 (t, *J* = 7.3 Hz, 2H), 0.79 (t, *J* = 7.3 Hz, 1H); **$^{13}C$ NMR** (126 MHz, $CDCl_3$) δ 172.6, 172.41, 172.37, 171.3, 171.2, 168.3, 168.2, 162.8, 155.1, 154.4, 154.0, 153.6, 153.4, 149.8, 149.1, 149.0, 147.6, 147.4, 146.4, 138.6, 138.4, 137.1, 137.0, 136.1, 135.5, 133.6, 133.4, 132.3, 131.1, 131.0, 130.5, 130.2, 130.0, 129.4, 128.6, 128.4, 127.4, 127.2, 122.2, 120.8, 120.3, 120.2, 120.1, 111.9, 111.7, 111.6, 111.4, 111.3, 105.2, 104.7, 70.70, 70.67, 70.64, 70.60, 70.2, 70.1, 69.9, 69.5, 67.6, 67.5, 64.8, 61.0, 60.9, 59.7, 56.43, 56.37, 56.2, 56.07, 56.05, 56.00, 55.97, 55.8, 53.6, 52.0, 51.5, 51.4, 50.6, 43.7, 41.5, 39.8, 38.9, 38.8, 37.0, 36.8, 31.7, 31.4, 28.5, 26.7, 25.6, 24.6, 23.3, 23.2, 21.0, 20.9, 14.7, 13.3, 12.8, 12.6, 12.1, 12.0; **LCMS** ($ESI^+$) $C_{75}H_{99}N_{10}O_{16}S^+$ $[M+H]^+$ found 1428, expected 1427.7.

#### Synthesis of compound 2c

**(1*R*)-3-(3,4-Dimethoxyphenyl)-1-(2-(2-((2-(1-(4-((6*S*)-6-((*R*)-1-(isopropylamino)-1-oxobutan-2-yl)-2,3,9-trimethyl-6H-thieno[3,2-f][1,2,4]triazolo[4,3-a][1,4]diazepin-4-**

**yl)phenyl)-1H-1,2,3-triazol-4-yl)ethyl)amino)-2-oxoethoxy)phenyl)propyl (2*S*)-1-((*S*)-2-(3,4,5-trimethoxyphenyl)butanoyl)piperidine-2-carboxylate (2c)**

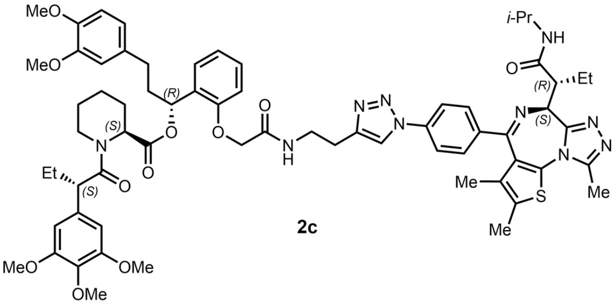

**2c**

The title compound was synthesised according to **General Procedure H**: 1-amino-3-butyne (5.0 µL, 0.061 mmol) and *ortho*-AP1867 (35 mg, 0.050 mmol). Purification by flash column chromatography ($SiO_2$, $CH_2Cl_2$/MeOH, 0-10%) afforded the intermediate compound (37 mg) as a brown oil. The amide intermediate (23 mg, 0.024 mmol) was reacted in the second step. Purification by preparative HPLC (C18, 5-95% MeCN in $H_2O$ + 0.1% formic acid) afforded the title compound (11.7 mg, 0.0096 mmol, 30% over two steps) as a white solid**.** **$^1H$ NMR** (500 MHz, $CDCl_3$) δ 7.98 – 7.82 (m, 1H), 7.80 – 7.70 (m, 2H), 7.66 – 7.58 (m, 2H), 7.45 – 7.30 (m, 1H), 7.26 – 6.94 (m, 1H), 6.88 – 6.48 (m, 6H), 6.46 – 6.31 (m, 2H), 6.15 – 6.08 (m, 1H), 5.45 – 5.40 (m, 1H), 4.71 – 4.20 (m, 4H), 3.93 – 3.79 (m, 9H), 3.75 (s, 2H), 3.65 – 3.46 (m, 7H), 3.30 – 2.75 (m, 5H), 2.71 – 2.37 (m, 6H), 2.37 – 1.83 (m, 5H), 1.80 – 0.70 (m, 20H); **$^{13}C$ NMR** (126 MHz, $CDCl_3$) δ 172.6, 172.5, 171.9, 171.6, 168.3, 154.3, 153.9, 153.6, 153.3, 150.2, 149.1, 149.0, 147.5, 146.4, 139.4, 136.8, 136.0, 135.5, 133.6, 133.4, 133.1, 131.7, 130.8, 130.0, 129.5, 128.5, 127.5, 122.2, 120.4, 120.3, 119.9, 119.5, 111.9, 111.8, 111.5, 111.4, 111.0, 105.1, 104.8, 69.6, 67.0, 61.0, 60.9, 59.0, 56.4, 56.11, 56.09 56.02, 56.00, 53.6, 52.0, 51.3, 50.6, 50.4, 43.7, 41.8, 38.4, 38.1, 36.6, 31.6, 31.3, 28.5, 28.4, 26.8, 25.9, 25.7, 25.5, 23.2, 23.1, 21.1, 14.8, 13.5, 12.7, 12.6, 11.9, 11.7; **LCMS** ($ESI^+$) $C_{66}H_{81}N_{10}O_{11}S^+$ $[M+H]^+$ found 1222, expected 1221.6

#### Synthesis of compound 2d

**(1*R*)-3-(3,4-Dimethoxyphenyl)-1-(2-(2-((5-(1-(4-((6*S*)-6-((*R*)-1-(isopropylamino)-1-oxobutan-2-yl)-2,3,9-trimethyl-6H-thieno[3,2-f][1,2,4]triazolo[4,3-a][1,4]diazepin-4-yl)phenyl)-1H-1,2,3-triazol-4-yl)pentyl)amino)-2-oxoethoxy)phenyl)propyl (2*S*)-1-((*S*)-2-(3,4,5-trimethoxyphenyl)butanoyl)piperidine-2-carboxylate (2d)**

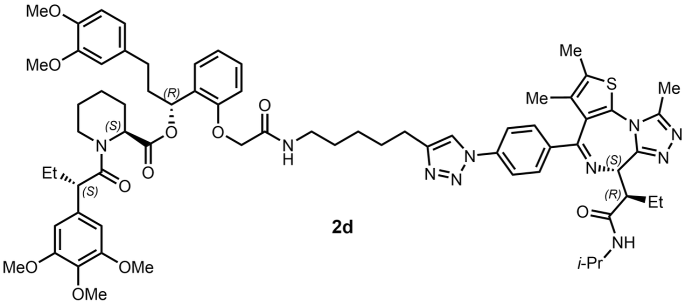

**2d**

The title compound was synthesised according to **General Procedure H**: hept-6-yn-1-amine (7.3 µL, 0.055 mmol) and *ortho*-AP1867 (32 mg, 0.046 mmol). Purification by flash column chromatography ($SiO_2$, $CH_2Cl_2$/MeOH, 0-10%) afforded the intermediate compound (28 mg) as a brown oil. The amide intermediate (19 mg, 0.024 mmol) was reacted in the second step. Purification by preparative HPLC (C18, 5-95% MeCN in $H_2O$ + 0.1% formic acid) afforded the title compound (5.6 mg, 0.0044 mmol, 14% over two steps) as a white solid. **$^1H$ NMR** (500

MHz, $CDCl_3$) δ 8.22 – 7.87 (m, 3H), 7.82 – 7.68 (m, 2H), 7.53 – 7.28 (m, 1H), 7.23 – 6.90 (m, 2H), 6.90 – 6.60 (m, 6H), 6.52 – 6.19 (m, 2H), 6.16 – 6.09 (m, 1H), 5.51 – 5.45 (m, 1H), 4.78 – 4.35 (m, 4H), 4.28 – 4.20 (m, 1H), 4.02 – 3.48 (m, 19H), 3.36 – 3.13 (m, 2H), 2.95 (s, 3H), 2.87 – 2.39 (m, 8H), 2.37 – 1.85 (m, 4H), 1.84 – 1.13 (m, 20H), 1.13 – 0.70 (m, 7H); **$^{13}C$ NMR** (126 MHz, $CDCl_3$) δ 172.4, 171.5, 168.1, 154.0, 153.6, 153.4, 149.2, 149.0, 147.5, 137.0, 135.5, 133.5, 129.6, 128.4, 127.5, 120.4, 119.9, 111.9, 111.3, 111.2, 105.3, 104.7, 69.6, 67.1, 61.0, 60.9, 56.5, 56.2, 56.1, 56.0, 53.6, 52.0, 50.6, 43.7, 42.4, 39.0, 36.5, 31.3, 29.2, 28.7, 28.5, 26.8, 26.3, 25.6, 25.4, 22.9, 22.8, 21.1, 20.4, 14.8, 13.6, 12.7, 12.6, 11.6; **LCMS** ($ESI^+$) $C_{69}H_{87}N_{10}O_{11}S^+$ $[M+H]^+$ found 1264, expected 1263.6

#### Synthesis of compound 2e

**(1*R*)-3-(3,4-Dimethoxyphenyl)-1-(2-(2-(4-((1-(4-((6*S*)-6-((*R*)-1-(isopropylamino)-1-oxobutan-2-yl)-2,3,9-trimethyl-6H-thieno[3,2-f][1,2,4]triazolo[4,3-a][1,4]diazepin-4-yl)phenyl)-1H-1,2,3-triazol-4-yl)methyl)piperazin-1-yl)-2-oxoethoxy)phenyl)propyl (2*S*)-1-((*S*)-2-(3,4,5-trimethoxyphenyl)butanoyl)piperidine-2-carboxylate (2e)**

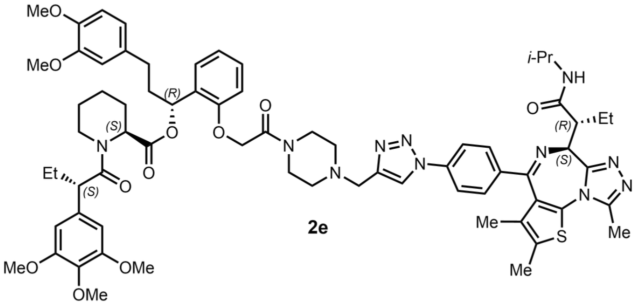

**2e**

The title compound was synthesised according to **General Procedure H**: 1-(prop-2-yn-1-yl)piperazine (6.8 mg, 0.055 mmol) and *ortho*-AP1867 (32 mg, 0.046 mmol). Purification by flash column chromatography ($SiO_2$, $CH_2Cl_2$/MeOH, 0-10%) afforded the intermediate compound (12 mg) as a brown oil. The amide intermediate (12 mg, 0.024 mmol) was reacted in the second step. Purification by preparative HPLC (C18, 5-95% MeCN in $H_2O$ + 0.1% formic acid) afforded the title compound (10 mg, 0.0081 mmol, 34% over two steps) as a white solid. **$^{1}H$ NMR** (500 MHz, $CDCl_3$, mixture of rotamers) δ 8.00 (s, 1H), 7.81 – 7.72 (m, 2H), 7.60 (d, $J$ = 8.6 Hz, 2H), 7.38 – 7.22 (m, 1H), 7.19 – 7.11 (m, 1H), 7.04 – 6.83 (m, 3H), 6.79 – 6.64 (m, 3H), 6.45 – 6.26 (m, 2H), 6.10 – 6.00 (m, 2H), 5.53 – 5.48 (m, 1H), 4.74 – 4.55 (m, 3H), 4.35 – 4.20 (m, 2H), 3.86 – 3.79 (m, 8H), 3.73 (s, 3H), 3.69 – 3.54 (m, 8H), 3.50 – 3.30 (m, 3H), 2.83 (td, $J$ = 13.4, 3.0 Hz, 1H), 2.68 (s, 3H), 2.67 – 2.45 (m, 5H), 2.44 – 2.38 (m, 5H), 2.33 – 2.23 (m, 1H), 2.12 – 1.94 (m, 4H), 1.81 – 1.54 (m, 8H), 1.49 – 1.36 (m, 1H), 1.37 – 1.30 (m, 3H), 1.28 – 1.23 (m, 3H), 1.05 (t, $J$ = 7.4 Hz, 3H), 0.90 (t, $J$ = 7.3 Hz, 2H), 0.80 (t, $J$ = 7.3 Hz, 1H). **$^{13}C$ NMR** (126 MHz, $CDCl_3$, mixture of rotamers) δ 172.9, 172.9, 170.9, 166.6, 163.1, 155.3, 154.3, 153.9, 153.6, 150.1, 149.2, 147.6, 145.4, 138.8, 138.7, 136.9, 135.8, 134.2, 132.6, 131.4, 131.2, 130.8, 130.4, 129.7, 129.1, 126.6, 122.2, 121.3, 120.7, 120.2, 112.3, 111.8, 111.7, 111.6, 105.3, 105.0, 70.6, 68.4, 61.3, 61.1, 60.0, 56.7, 56.3, 56.3, 53.8, 53.7, 53.3, 52.6, 52.4, 51.8, 51.1, 45.6, 43.9, 42.2, 41.8, 37.6, 31.6, 28.8, 27.2, 25.8, 23.5, 23.5, 21.3, 14.9, 13.6, 13.0, 13.0, 12.3, 12.3. **LCMS** ($ESI^+$) $C_{69}H_{86}N_{11}O_{11}S^+$ $[M+H]^+$ found 1277, expected 1276.6.

#### Synthesis of compound 2f

##### *tert*-Butyl (2-(3-ethynylphenoxy)ethyl)carbamate (int-2f-a)

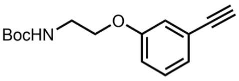

**int-2f-a**

3-Ethynylphenol (1.00 eq, 0.1 mL, 0.8 mmol), *tert*-butyl *N*-(2-bromoethyl)carbamate (2.30 eq, 437 mg, 1.9 mmol), potassium carbonate (3.00 eq, 351 mg, 2.5 mmol) and potassium iodide (1.00 eq, 141 mg, 0.8 mmol) were dissolved in DMF (4 mL) (0.2M) and the reaction mixture was stirred for 24 h at 60 °C. The reaction was filtered through Celite, and the solvent was removed under reduced pressure. Water and 1 M NaOH (10 eq) were added to the residue the aqueous layer was extracted with $CH_2Cl_2$, then the combined extracts were dried and concentrated under reduced pressure to yield an oil, which was purified by flash column chromatography ($SiO_2$, n-heptane/ethyl acetate 0-50%). This afforded the product as a brown oil (208 mg, 94 % yield). **LCMS** m/z (ESI+) 262 ([M+H]+, 100%). **$^1$H NMR** (500 MHz, CDCl3) δ 7.25 – 7.21 (t, 1H), 7.10 (dt, J = 7.6, 1.3 Hz, 1H), 7.00 (s, 1H), 6.89 (d, 1H), 4.98 (s, 1H), 4.00 (t, J = 5.1 Hz, 2H), 3.53 (m, 2H), 3.06 (s, 1H), 1.45 (s, 9H).

##### 2-(3-Ethynylphenoxy)ethan-1-amine (int-2f-b)

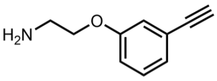

**int-2f-b**

To a solution of **int-2f-a** (1.00 eq, 162 mg, 0.6 mmol) in $CH_2Cl_2$ (3.1ml) was added HCl in 1,4-dioxane (10.0 eq) (4 M) at 0 °C. The reaction mixture was stirred at room temperature over 16 h. The solvent was evaporated then methanol was added to dissolve, the mixture was then purified with an SCX column. This was then concentrated under reduced pressure to give final compound as a colourless oil (18 mg, 18 % yield). LRMS m/z (ESI+) 161 ([M+H]+, 100%). **$^1$H NMR** (500 MHz, CDCl3) δ 7.25 (t, J = 7.9 Hz, 1H), 7.14 – 7.09 (m, 1H), 7.07 – 7.03 (m, 1H), 6.94 (dd, J = 8.3, 2.6 Hz, 1H), 4.01 (t, J = 5.0 Hz, 2H), 3.11 (t, J = 5.2 Hz, 2H), 3.08 (d, J = 1.2 Hz, 1H). **$^{13}$C NMR** (126 MHz, CDCl3) δ 158.64, 129.46, 124.83, 123.12, 117.68, 115.91, 83.51, 70.27, 41.52, 27.97.

**(1*R*)-3-(3,4-Dimethoxyphenyl)-1-(2-(2-((2-(3-(1-(4-((6*S*)-6-((*R*)-1-(isopropylamino)-1-oxobutan-2-yl)-2,3,9-trimethyl-6H-thieno[3,2-f][1,2,4]triazolo[4,3-a][1,4]diazepin-4-yl)phenyl)-1H-1,2,3-triazol-4-yl)phenoxy)ethyl)amino)-2-oxoethoxy)phenyl)propyl (2*S*)-1-((*S*)-2-(3,4,5-trimethoxyphenyl)butanoyl)piperidine-2-carboxylate (2f)**

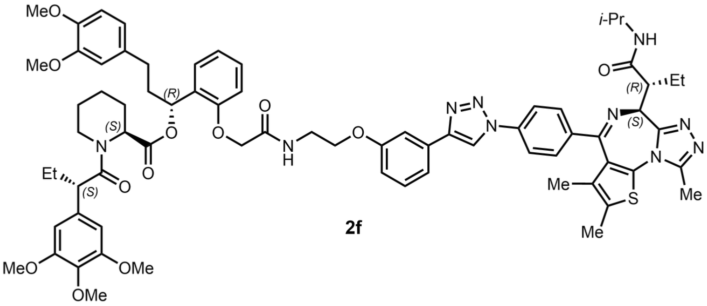

**2f**

The title compound was synthesised according to **General Procedure H**: int-2f-b (9.5 mg, 0.059 mmol, 1.2 equiv) and *ortho*-AP1867 (34 mg, 0.049 mmol, 1.0 equiv) HATU (28 mg, 0.074 mmol, 1.5 equiv) and i-Pr2NEt (26 µL, 0.15 mmol, 3 equiv). Purification by flash column chromatography ($SiO_2$, $CH_2Cl_2$/MeOH, 0-10%) afforded **int-2f-c** (R)-3-(3,4-dimethoxyphenyl)-1-(2-(2-((2-(3-ethynylphenoxy)ethyl)amino)-2-oxoethoxy)phenyl)propyl (S)-1-((S)-2-(3,4,5-trimethoxyphenyl)butanoyl)piperidine-2-carboxylate (19 mg, 47%) . The amide intermediate (19.0 mg, 0.023 mmol, 1.50 equiv) was reacted in the second step. Purification by ACCQPrep (C18, 5-95% MeCN in $H_2O$ + 0.1% formic acid) afforded the title compound. **HRMS** ($ESI^+$) $C_{72}H_{85}N_{10}O_{12}S^+$ $[M+H]^+$ found 1313.6074, expected 1313.6069.

#### Synthesis of compound 2g

**(1*R*)-3-(3,4-Dimethoxyphenyl)-1-(2-(2-(((1*S*,4*R*)-4-((1-(4-((6*S*)-6-((*R*)-1-(isopropylamino)-1-oxobutan-2-yl)-2,3,9-trimethyl-6H-thieno[3,2-f][1,2,4]triazolo[4,3-a][1,4]diazepin-4-yl)phenyl)-1H-1,2,3-triazol-4-yl)methoxy)cyclohexyl)amino)-2-oxoethoxy)phenyl)propyl (2*S*)-1-((*S*)-2-(3,4,5-trimethoxyphenyl)butanoyl)piperidine-2-carboxylate (2g)**

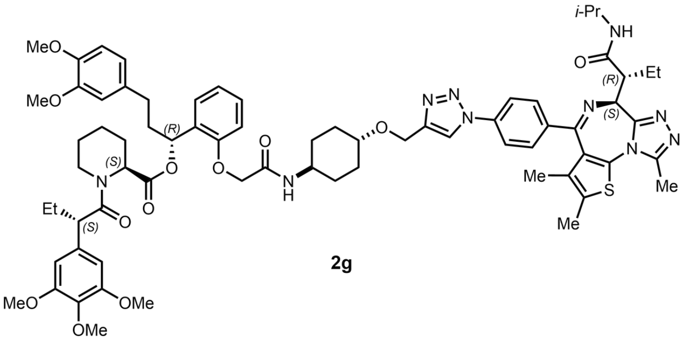

**2g**

The title compound was synthesised according to **General Procedure H**: (1r,4r)-4-(prop-2-yn-1-yloxy)cyclohexan-1-amine (8.1 uL, 0.055 mmol) and *ortho*-AP1867 (32 mg, 0.046 mmol). Purification by flash column chromatography ($SiO_2$, $CH_2Cl_2$/MeOH, 0-10%) afforded the intermediate compound (12 mg) as a brown oil. The amide intermediate (12 mg, 0.024 mmol) was reacted in the second step. Purification by preparative HPLC (C18, 5-95% MeCN in $H_2O$ + 0.1% formic acid) afforded the title compound (10 mg, 0.0073 mmol, 30% over two steps) as a white solid. **$^1H$ NMR** (500 MHz, $CDCl_3$, mixture of rotamers) δ 8.03 (s, 1H), 7.76 – 7.71 (m, 2H), 7.62 – 7.58 (m, 2H), 7.42 – 7.28 (m, 1H), 7.22 – 7.17 (m, 1H), 7.14 – 7.03 (m, 1H), 6.98 (d, *J* = 8.5 Hz, 1H), 6.89 – 6.61 (m, 5H), 6.49 (s, 1H), 6.39 – 6.31 (m, 1H), 6.12 (dd, *J* = 8.1, 6.1 Hz, 1H), 6.03 – 5.97 (m, 1H), 5.54 – 5.44 (m, 1H), 4.77 – 4.37 (m, 5H), 4.33 – 4.22 (m, 2H), 3.86 – 3.77 (m, 11H), 3.70 (s, 3H), 3.61 – 3.32 (m, 3H), 2.68 (s, 3H), 2.65 – 2.37 (m,

6H), 2.23 – 1.87 (m, 8H), 1.85 – 1.66 (m, 6H), 1.68 – 1.48 (m, 5H), 1.44 – 1.30 (m, 6H), 1.27 – 1.13 (m, 5H), 1.05 (t, $J$ = 7.4 Hz, 3H), 0.91 – 0.71 (m, 3H). **$^{13}C$ NMR** (126 MHz, $CDCl_3$, mixture of rotamers) δ 172.6, 172.3, 171.4, 167.3, 162.8, 155.1, 154.0, 153.7, 153.4, 149.8, 149.0, 147.5, 147.1, 138.6, 138.5, 137.1, 135.5, 133.4, 133.2, 132.4, 131.1, 131.0, 130.5, 130.2, 129.6, 128.1, 127.6, 122.1, 120.5, 120.3, 120.3, 120.1, 111.9, 111.7, 111.4, 111.3, 111.1, 105.3, 104.8, 69.2, 67.1, 61.9, 61.0, 60.9, 59.7, 56.5, 56.3, 56.1, 56.0, 56.0, 55.9, 53.6, 51.9, 51.6, 50.5, 47.5, 43.7, 41.6, 36.1, 31.3, 30.9, 30.7, 30.4, 30.3, 28.4, 26.7, 25.6, 23.3, 23.2, 21.1, 14.7, 13.3, 12.7, 12.6, 12.1, 12.0. **LCMS** ($ESI^+$) $C_{71}H_{89}N_{10}O_{12}S^+$ $[M+H]^+$ found 1306, expected 1305.6.

### Synthesis of Series 3 Compounds

#### Synthesis of compound 3a

**2,2-Dimethyl-4-oxo-3,8,11,14,17,20,23,26-octaoxa-5-azaoctacosan-28-yl (2*R*)-2-((6*S*)-4-(4-chlorophenyl)-2,3,9-trimethyl-6H-thieno[3,2-f][1,2,4]triazolo[4,3-a][1,4]diazepin-6-yl)butanoate (int-3a-a)**

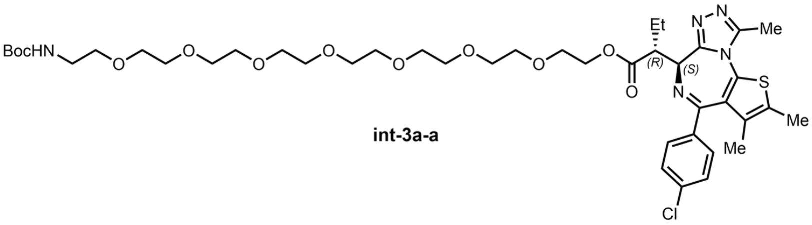

**int-3a-a**

Prepared according to **general procedure E**: Et-JQ1carboxylic acid (21.4 mg, 0.05 mmol, 1.0 equiv), DIC (31 µL, 0.20 mmol, 4.0 equiv), DMAP (15 mg, 0.13 mmol, 2.5 equiv) and tert-butyl N-[2-[2-[2-[2-[2-[2-[2-(2- hydroxyethoxy)ethoxy]ethoxy]ethoxy] ethoxy]ethoxy]ethoxy]ethyl]carbamate (32 µL, 0.28 mmol, 1.5 equiv) in $CH_2Cl_2$ (1 mL, 0.016 M). Purification by flash column chromatography (C18, 5-95% MeCN in $H_2O$ + 0.1% formic acid) afforded the title compound (21 mg, 47%) as a colourless oil. **$^1H$ NMR** (500 MHz, $CDCl_3$) $\delta_H$: 7.39 – 7.27 (m, 4H), 5.09 (s, 1H), 4.48 – 4.40 (m, 1H), 4.40 – 4.33 (m, 1H), 4.26 (d, J = 10.9 Hz, 1H), 3.97 (td, J = 10.7, 3.6 Hz, 1H), 3.88 – 3.74 (m, 3H), 3.72 – 3.57 (m, 20H), 3.52 (t, J = 5.2 Hz, 2H), 3.30 (d, J = 5.4 Hz, 2H), 2.70 (s, 3H), 2.42 (s, 3H), 2.20 – 2.10 (m, 1H), 1.68 (s, 3H), 1.43 (s, 9H), 1.14 (d, J = 6.4 Hz, 4H), 1.02 (t, J = 7.4 Hz, 3H). **LCMS** ($ESI^+$) $C4_2H_{63}ClN_5O_{11}S^+$ $[M+H]^+$ found 880.4, expected 880.4

#### (1*R*)-1-(3-(((29*R*)-29-((6*S*)-4-(4-Chlorophenyl)-2,3,9-trimethyl-6H-thieno[3,2-f][1,2,4]triazolo[4,3-a][1,4]diazepin-6-yl)-2,28-dioxo-6,9,12,15,18,21,24,27-octaoxa-3-azahentriacontyl)oxy)phenyl)-3-(3,4-dimethoxyphenyl)propyl (2*S*)-1-((*S*)-2-(3,4,5-trimethoxyphenyl)butanoyl)piperidine-2-carboxylate (3a)

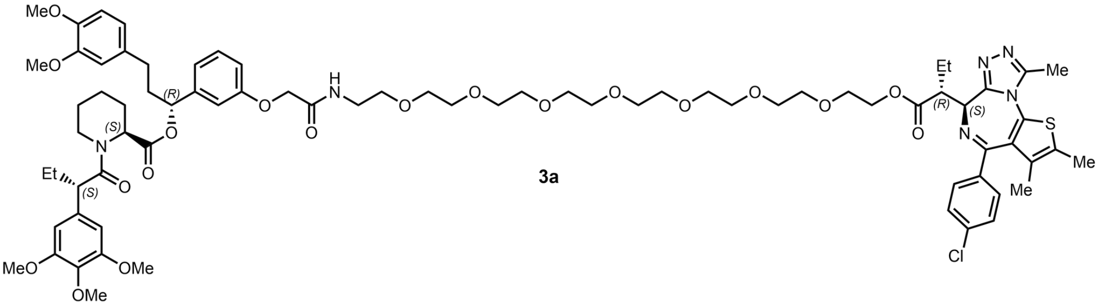

**3a**

Prepared according to **general procedures D** and **G**. Following **general procedure G**: **int-3a-a** (20mg, 0.02 mmol, 1.0 equiv) in formic acid (1 mL, 0.02 M) at room temperature for 16 h. The reaction mixture was concentrated under reduced pressure and purified by automated column chromatography (C18, 5-95% MeCN in $H_2O$ + 0.1% formic acid) to afford the desired product **int-3a-b** (26R)-26-((6S)-4-(4-chlorophenyl)-2,3,9-trimethyl-6H-thieno[3,2-f][1,2,4]triazolo[4,3-a][1,4]diazepin-6-yl)-25-oxo-3,6,9,12,15,18,21,24-octaoxaoctacosan-1-aminium formate (11.1 mg, 62%). **LCMS** ($ESI^+$) $C_{37}H_{55}ClN_5O_9S$ $[M+H]^+$ found 780.3, expected 780.4. Following **general procedure D**: (*meta*-AP1867 (10.7 mg, 0.01 mmol, 1.5 equiv), **int-**3a**-b** (9 mg, 0.01 mmol, 1.0 equiv), HATU (8.6 mg, 0.02 mmol, 1.75 equiv) and *i*-$Pr_2NEt$ (11 µL, 0.07 mmol, 5.0 equiv) in DMF (1 mL, 0.013 M) at room temperature for 16 h. Purification by flash column chromatography (C18, 5-95% MeCN in $H_2O$ + 0.1% formic acid) to afford the title compound (5.6 mg, 30%) as a white solid. to give the title compound (5.6 mg, 30%) as a white solid after freeze-drying. **$^1H$ NMR** (500 MHz, $CDCl_3$) $\delta_H$: 7.38 – 7.28 (m, 3H), 7.21 – 7.12 (m, 1H), 7.09 – 6.86 (m, 2H), 6.83 – 6.74 (m, 3H), 6.70 – 6.58 (m, 3H), 6.42 (d, J = 1.7 Hz, 2H), 5.66 – 5.59 (m, 1H), 5.50 – 5.42 (m, 1H), 4.77 – 4.57 (m, 1H), 4.55 – 4.33 (m, 3H), 3.93 – 3.76 (m, 17H), 3.73 – 3.52 (m, 24H), 3.36 – 3.24 (m, 1H), 3.02 (s, 2H), 2.85 – 2.75 (m, 1H), 2.62 – 2.49 (m, 2H), 2.47 (s, 3H), 2.30 (d, J = 13.7 Hz, 2H), 2.15 – 2.04 (m, 3H), 1.97 – 1.88 (m, 1H), 1.77 – 1.64 (m, 6H), 1.60 (d, J = 13.0 Hz, 2H), 1.49 – 1.36 (m, 4H), 1.34 – 1.17 (m, 6H), 1.03 (t, J = 7.4 Hz, 3H), 0.95 – 0.86 (m, 3H). **LCMS** ($ESI^+$) $C_{75}H_{100}ClN_6O_{19}S$ $[M+H]^+$ found 1456.0, expected 1455.6.

<u>Synthesis of compound 3b</u>

**(1*R*)-3-(3,4-Dimethoxyphenyl)-1-(3-(2-((5-(1-(4-((6*S*)-6-((*R*)-1-(isopropylamino)-1-oxobutan-2-yl)-2,3,9-trimethyl-6H-thieno[3,2-f][1,2,4]triazolo[4,3-a][1,4]diazepin-4-yl)phenyl)-1H-1,2,3-triazol-4-yl)pentyl)amino)-2-oxoethoxy)phenyl)propyl (2*S*)-1-((*S*)-2-(3,4,5-trimethoxyphenyl)butanoyl)piperidine-2-carboxylate (3b)**

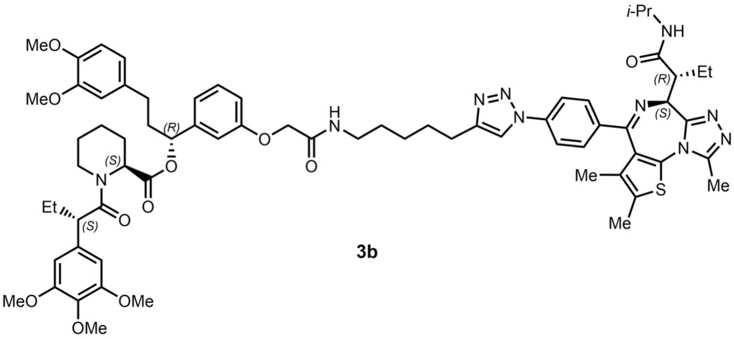

**3b**

The title compound was synthesised according to **General Procedure H**: hept-6-yn-1-amine (4.6 µL, 0.035 mmol) and *meta*-AP1867 (20 mg, 0.029 mmol). Purification by flash column chromatography ($SiO_2$, $CH_2Cl_2$/MeOH, 0-10%) afforded the intermediate compound (10 mg) as a brown oil. The amide intermediate (10 mg, 0.013 mmol) was reacted in the second step. Purification by preparative HPLC (C18, 5-95% MeCN in $H_2O$ + 0.1% formic acid) afforded the title compound (5.7 mg, 0.0044 mmol, 15% over two steps) as a dark yellow solid. **$^1$H NMR** (500 MHz, $CDCl_3$) δ 7.76 (s, 1H), 7.72 (d, *J* = 8.4 Hz, 2H), 7.58 (d, *J* = 8.4 Hz, 2H), 7.32 (t, *J* = 7.6 Hz, 0.2H), 7.18 (t, *J* = 7.6 Hz, 1H), 7.06 – 6.97 (m, 0.2H), 6.93 – 6.89 (m, 0.2H), 6.85 (dd, *J* = 8.1, 2.6 Hz, 0.2H), 6.81 – 6.70 (m, 4H), 6.70 – 6.62 (m, 3H), 6.43 – 6.38 (m, 2H), 6.08 – 6.02 (m, 1H), 5.79 (d, *J* = 7.8 Hz, 0.2H), 5.62 (dd, *J* = 8.3, 5.3 Hz, 1H), 5.49 – 5.42 (m, 1H), 4.67 – 4.63 (m, 0.2H), 4.63 – 4.56 (m, 0.2H), 4.47 (d, *J* = 4.2 Hz, 2H), 4.33 – 4.21 (m, 2H), 3.87 – 3.76 (m, 11H), 3.67 (s, 5H), 3.58 (dd, *J* = 7.8, 6.4 Hz, 1H), 3.46 (td, *J* = 10.4, 3.5 Hz, 1H), 3.42 – 3.29 (m, 2H), 2.87 – 2.73 (m, 3H), 2.68 (s, 3H), 2.64 – 2.37 (m, 5H), 2.32 – 2.25 (m, 1H), 2.18 – 1.87 (m, 4H), 1.84 – 1.50 (m, 12H), 1.51 – 1.37 (m, 3H), 1.29 (dd, *J* = 39.6, 6.5 Hz, 6H), 1.05 (t, *J* = 7.4 Hz, 3H), 0.94 – 0.81 (m, 3H); **$^{13}$C NMR** (126 MHz, $CDCl_3$) δ 172.8, 172.6, 170.8, 168.2, 162.9, 157.4, 155.1, 153.6, 153.3, 149.8, 149.2, 149.0, 147.5, 142.5, 138.6, 138.3, 136.8, 135.4, 133.5, 132.3, 131.1, 131.0, 130.6, 130.2, 130.0, 120.3, 120.0, 119.9, 118.8, 113.6, 113.2, 111.9, 111.8, 111.4, 105.1, 104.8, 75.7, 67.5, 61.0, 60.9, 59.7, 56.4, 56.09, 56.07, 56.0, 55.8, 52.2, 51.6, 50.9, 43.6, 41.5, 39.0, 38.4, 31.4, 29.8, 29.5, 29.0, 28.5, 26.9, 26.5, 25.6, 25.5, 23.3, 23.2, 21.0, 14.7, 13.3, 12.9, 12.7, 12.1, 12.0; **LCMS** ($ESI^+$) $C_{69}H_{87}N_{10}O_{11}S^+$ $[M+H]^+$ found 1264, expected 1263.6.

### Synthesis of Series 4 Compounds

#### Synthesis of compound 4a

**(1*R*)-1-(2-(2-((6-((2*R*)-2-((6*S*)-4-(4-Acrylamidophenyl)-2,3,9-trimethyl-6H-thieno[3,2-f][1,2,4]triazolo[4,3-a][1,4]diazepin-6-yl)butanamido)hexyl)amino)-2-oxoethoxy)phenyl)-3-(3,4-dimethoxyphenyl)propyl (2*S*)-1-((*S*)-2-(3,4,5-trimethoxyphenyl)butanoyl)piperidine-2-carboxylate (4a)**

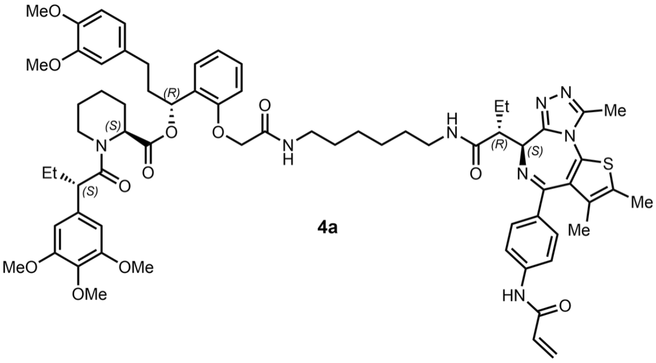

**4a**

A solution of BromoCatch NHS Ester[2] (7 mg, 0.13 mmol, 1 equiv), *meta*-AP1867-C6-$NH_2$ (16 mg, 0.202 mmol, 1.6 equiv) and *i*-$Pr_2NEt$ (7 uL, 0.38 mmol, 3 equiv) in DMF (0.5 mL, 0.03 M) was stirred at room temperature for 16 h, then diluted with 1:1 MeCN/$H_2O$ and purified by preparative HPLC (C18, 5-95% MeCN in $H_2O$ + 0.1% formic acid) to afford the title compound (1.7 mg, 0.0013 mmol, 11%) as a white solid. **$^1H$ NMR** (500 MHz, $CDCl_3$) δ 9.96 (s, 1H), 7.81 (s, 2H), 7.66 – 7.30 (m, 3H), 7.24 – 6.62 (m, 6H), 6.59 – 6.04 (m, 5H), 5.78 – 5.67 (m, 1H), 5.48 (t, $J$ = 9.8 Hz, 1H), 4.77 – 4.14 (m, 3H), 4.06 – 3.35 (m, 19H), 3.31 – 2.91 (m, 3H), 2.71 (s, 3H), 2.69 – 2.49 (m, 1H), 2.43 (s, 3H), 2.38 – 0.68 (m, 21H); **LCMS** ($ESI^+$) $C_{68}H_{85}N_8O_{12}S^+$ $[M+H]^+$ found 1238, expected 1237.6

<u>Synthesis of compound 4b</u>

**1-(2-((*R*)-3-(3,4-Dimethoxyphenyl)-1-(((*S*)-1-((*S*)-2-(3,4,5-trimethoxyphenyl)butanoyl)piperidine-2-carbonyl) oxy)propyl)phenoxy)-2-oxo-6,9,12-trioxa-3-azatetradecan-14-aminium formate (int-4b-a)**

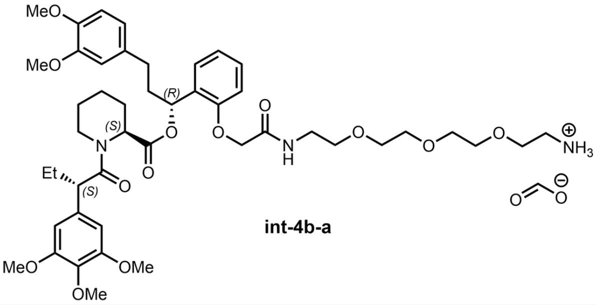

**int-4b-a**

A solution of *ortho*-AP1867 (90 mg (uncorr.), 86 mg (corr.), 123 µmol (corr.)) in $CH_2Cl_2$ (2.0 mL) was treated with DMAP (4 mg, 32.7 µmol), triethylamine (90 µL, 646 µmol) and N,N'-disuccinimidyl carbonate (80 mg, 312 µmol). The reaction mixture was stirred at ambient temperature for 30 minutes before being added to a solution of 2,2'-((oxybis(ethane-2,1-diyl))bis(oxy))bis(ethan-1-amine) (360 mg, 1.87 mmol) in $CH_2Cl_2$ (2.0 mL). The reaction mixture was stirred for a further 20 minutes at ambient temperature before formic acid (0.17 mL, 4.51 mmol) was added and the reaction mixture was concentrated under a stream of $N_2$ (g). Purification by preparative reversed phase HPLC (C18, 10-90% MeCN in $H_2O$ + 0.1% formic acid) and subsequent lyophilisation afforded the title compound as a hygroscopic white solid (80 mg (corr.), 87.5 µmol, 71%). $^1H$ NMR (400 MHz, DMSO-d6): δ 8.41 (s, 1H), 8.06 – 7.87 (m, 1H), 7.38 – 7.16 (m, 1H), 7.07 – 6.73 (m, 5H), 6.73 – 6.64 (m, 1H), 6.63 – 6.55 (m, 2H), 6.28 – 6.00 (m, 1H), 5.38 – 5.03 (m, 1H), 4.62 – 4.48 (m, 2H), 4.47 – 4.02 (m, 2H), 3.91 – 3.85 (m, 2H), 3.77 – 3.69 (m, 7H), 3.64 (s, 1H), 3.60 – 3.53 (m, 7H), 3.53 – 3.39 (m, 12H), 3.34 – 3.21 (m, 2H), 2.87 – 2.79 (m, 2H), 2.68 – 2.55 (m, 1H), 2.48 – 2.32 (m, 1H), 2.25 – 1.82 (m, 4H), 1.69 – 1.49 (m, 4H), 1.46 – 0.95 (m, 2H), 0.86 – 0.70 (m, 3H).

**(1*R*)-1-(2-(((17*R*)-17-((6*S*)-4-(4-acrylamidophenyl)-2,3,9-trimethyl-6H-thieno[3,2-f][1,2,4]triazolo[4,3-a][1,4]diazepin-6-yl)-2,16-dioxo-6,9,12-trioxa-3,15-diazanonadecyl)oxy)phenyl)-3-(3,4-dimethoxyphenyl)propyl (2*S*)-1-((*S*)-2-(3,4,5-trimethoxyphenyl)butanoyl)piperidine-2-carboxylate (4b)**

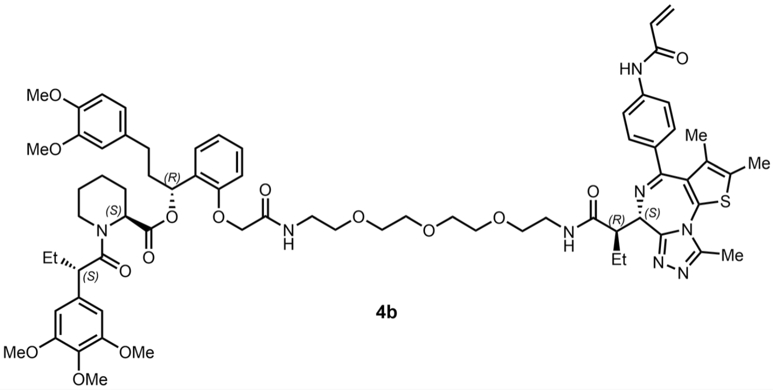

**4b**

A solution of (2,5-dioxopyrrolidin-1-yl) (2*R*)-2-[(9S)-4,5,13-trimethyl-7-[4-(prop-2-enoylamino)phenyl]-3-thia-1,8,11,12-tetrazatricyclo[8.3.0.02,6]trideca-2(6),4,7,10,12-pentaen-9-yl]butanoate[2] (50 mg (uncorr.), 46 mg (corr.), 83.8 µmol) in $CH_2Cl_2$ (1.0 mL) was treated with (*R*)-1-(2-((14-amino-2-oxo-6,9,12-trioxa-3-azatetradecyl)oxy)phenyl)-3-(3,4-dimethoxyphenyl)propyl (*S*)-1-((*S*)-2-(3,4,5-trimethoxyphenyl)butanoyl)piperidine-2-carboxylate formate (80 mg (uncorr.), 78 mg (corr.), 85.8 µmol) followed by further $CH_2Cl_2$ (4.0 mL) and triethylamine (60 µL, 430 µmol). The reaction mixture was stirred at ambient temperature for 16 hours before being concentrated under reduced pressure. Purification by preparative reversed phase HPLC (C18, 10-90% MeCN in $H_2O$ + 0.1% formic acid) and subsequent lyophilisation afforded the title compound as a white solid (79 mg (uncorr.), 78 mg (corr.), 71%). **$^1H$ NMR** (400 MHz, DMSO-d6): δ 10.32 (s, 1H), 8.36 (t, J = 5.6 Hz, 1H), 7.97 – 7.80 (m, 1H), 7.68 (d, J = 8.9 Hz, 2H), 7.33 (d, J = 8.5 Hz, 2H), 7.30 – 7.15 (m, 1H), 7.04 – 6.71 (m, 5H), 6.71 – 6.51 (m, 3H), 6.43 (dd, J = 16.9, 10.1 Hz, 1H), 6.26 (dd, J = 17.0, 1.9 Hz, 1H), 6.27 – 5.98 (m, 1H), 5.76 (dd, J = 10.1, 1.8 Hz, 1H), 5.36 – 5.03 (m, 1H), 4.60 – 4.45 (m, 2H), 4.45 – 4.00 (m, 2H), 3.90 – 3.60 (m, 9H), 3.60 – 3.34 (m, 22H), 3.29 – 3.19 (m, 2H), 2.68 – 2.53 (m, 4H), 2.53 – 2.45 (m, 2H), 2.47 – 2.31 (m, 4H), 2.25 – 1.79 (m, 5H), 1.68 – 1.52 (m, 6H), 1.52 – 1.28 (m, 2H), 1.27 – 0.97 (m, 1H), 0.89 (t, J = 7.4 Hz, 3H), 0.85 – 0.69 (m, 3H). **$^{13}C$ NMR** (101 MHz, DMSO-d6): δ 172.87 (s), 172.06 (s), 171.98 (s), 170.40 (s), 170.15 (s), 167.54 (s), 163.33 (s), 162.34 (s), 154.60 (s), 154.44 (s), 154.08 (s), 152.83 (s), 152.65 (s), 149.55 (s), 148.62 (s), 148.59 (s), 147.04 (s), 146.99 (s), 140.98 (s), 136.20 (s), 136.19 (s), 135.98 (s), 135.56 (s), 133.49 (s), 133.34 (s), 132.82 (s), 131.63 (s), 130.73 (s), 130.23 (s), 129.95 (s), 129.12 (s), 129.03 (s), 129.01 (s), 128.81 (s), 128.62 (s), 128.44 (s), 127.36 (s), 125.99 (s), 121.20 (s), 121.12 (s), 119.94 (s), 119.88 (s), 118.61 (s), 112.15 (s), 112.11 (s), 112.04 (s), 111.85 (s), 111.81 (s), 105.05 (s), 104.82 (s), 70.86 (s), 69.85 (s), 69.74 (s), 69.70 (s), 69.60 (s), 69.57 (s), 69.53 (s), 69.42 (s), 68.82 (s), 67.13 (s), 67.06 (s), 60.00 (s), 59.76 (s), 59.06 (s), 55.90 (s), 55.49 (s), 55.47 (s), 55.31 (s), 55.29 (s), 51.42 (s), 49.34 (s), 48.68 (s), 48.53 (s), 42.88 (s), 38.47 (s), 38.32 (s), 38.26 (s), 36.39 (s), 36.22 (s), 30.78 (s), 30.54 (s), 28.07 (s), 27.70 (s), 26.29 (s), 26.17 (s), 24.95 (s), 24.19 (s), 22.46 (s), 20.55 (s), 20.49 (s), 14.05 (s), 12.69 (s), 12.34 (s), 12.27 (s), 11.58 (s), 11.25 (s). **LCMS** ($ESI^+$) $C_{70}H_{89}N_8O_{15}S^+$ $[M+H]^+$ found 1313.6, expected 1313.6.

### Synthesis of Supplementary Compounds

#### Synthesis of compound 1g-ve

**(*R*)-3-(3,4-Dimethoxyphenyl)-1-(2-(2-oxo-2-(pentylamino)ethoxy)phenyl)propyl (*S*)-1-((*S*)-2-(3,4,5-trimethoxyphenyl)butanoyl)piperidine-2-carboxylate (1g-ve)**

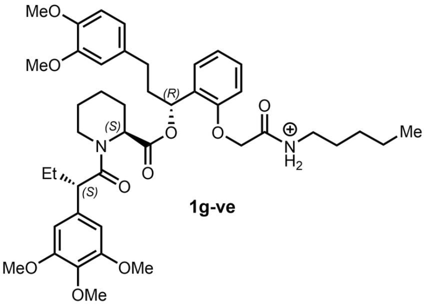

**1g-ve**

Prepared according to **general procedure D**: *ortho*-AP1867 (35 mg, 0.05 mmol, 1.0 equiv), Pentan-1-amine (8.7 mg, 0.10 mmol, 2 equiv), HATU (38.2 mg, 0.1 mmol, 2 equiv) and *i*-$Pr_2NEt$ (26 µL, 0.15 mmol, 3 equiv) in DMF (0.5 mL, 0.1 M) at room temperature for 16 h. The reaction mixture was concentrated under reduced pressure and purified by flash column chromatography (C18, 5-95% MeCN in $H_2O$ + 0.1% formic acid) to afford the title compound (21.2 mg, 56%) as a white solid after freeze dyring. **$^1H$ NMR** (500 MHz, DMSO) $\delta_H$: 7.67 (t, J = 5.8 Hz, 1H), 7.20 (ddd, J = 8.7, 6.6, 2.5 Hz, 1H), 6.87 (d, J = 8.3 Hz, 1H), 6.84 – 6.77 (m, 3H), 6.74 (d, J = 2.0 Hz, 1H), 6.64 (dd, J = 8.2, 2.0 Hz, 1H), 6.55 (s, 2H), 6.03 (dd, J = 8.3, 4.9 Hz, 1H), 5.32 (dd, J = 6.0, 2.4 Hz, 1H), 4.49 (q, J = 14.6 Hz, 2H), 4.05 (d, J = 13.4 Hz, 1H), 3.92 – 3.82 (m, 1H), 3.77 – 3.68 (m, 9H), 3.59 – 3.51 (m, 9H), 3.11 – 3.01 (m, 2H), 2.65 – 2.54 (m, 1H), 2.44 – 2.34 (m, 1H), 2.15 (d, J = 13.8 Hz, 1H), 2.04 – 1.84 (m, 2H), 1.66 – 1.49 (m, 3H), 1.43 – 1.30 (m, 3H), 1.25 – 1.08 (m, 5H), 0.80 (td, J = 7.9, 2.5 Hz, 6H). **LCMS** ($ESI^+$) $C_{43}H_{59}N_2O_{10}$ $[M+H]^+$ found 763.0, expected 763.4.

#### Synthesis of compound T1

**(*R*)-3-(3,4-Dimethoxyphenyl)-1-(2-((2,2-dimethyl-4,21-dioxo-3,8,11,14,17-pentaoxa-5,20-diazadocosan-22-yl)oxy)phenyl)propyl (*S*)-1-((*S*)-2-(3,4,5-trimethoxyphenyl)butanoyl)piperidine-2-carboxylate (Int-T1)**

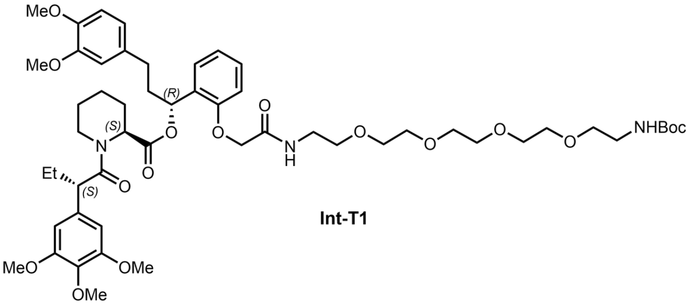

**Int-T1**

A solution of Boc-NH-PEG4-amine (19 mg, 0.057 mmol, 1.2 equiv), *ortho*-AP1867 (33 mg, 0.048 mmol, 1.0 equiv), HATU (27 mg, 0.071 mmol, 1.5 equiv) and *i*-$Pr_2NEt$ (25 µL, 0.143 mmol. 3 equiv) in DMF (0.5 mL, 0.1 M) was stirred at room temperature for 1 h. The reaction mixture was partitioned between EtOAc and water, the organic layer washed with water twice, then brine. The organic layer was dried over $Na_2SO_4$ and concentrated under reduced pressure. The crude residue was purified by flash column chromatography ($SiO_2$, $CH_2Cl_2$/MeOH, 0-10%) to afford the title compound (38 mg, 0.0038 mmol, 79%) as a colourless oil. **$^1H$ NMR** (500 MHz, $CDCl_3$) δ 7.40 – 7.27 (m, 1H), 7.22 – 7.01 (m, 2H), 6.88 – 6.81 (m, 1H), 6.80 – 6.71 (m, 2H), 6.71 – 6.61 (m, 2H), 6.44 (s, 1H), 6.43 – 6.32 (m, 1H), 6.16 – 6.10 (m, 1H), 5.52 – 5.45 (m, 1H), 5.04 (s, 1H), 4.67 – 4.38 (m, 2H), 3.89 – 3.80 (m, 9H), 3.78 – 3.71 (m, 2H), 3.66 (s, 4H), 3.61 – 3.19 (m, 19H), 2.80 – 2.76 (m, 1H), 2.68 – 2.38 (m, 3H), 2.33 – 1.86 (m, 3H), 1.78 – 1.51 (m, 4H), 1.41 (s, 9H), 1.32 – 1.00 (m, 2H), 0.94 – 0.73 (m, 3H); $^{13}C$ NMR (126 MHz, $CDCl_3$) δ 172.4, 172.3, 171.2, 168.3, 168.2, 156.1, 154.3, 154.0, 153.6, 153.4, 153.3, 149.0, 148.9, 147.6, 147.4, 137.1, 136.9, 136.0, 135.4, 133.6, 133.3, 129.9, 129.4, 128.6, 128.3, 127.3, 127.1, 122.2, 122.1, 120.3, 120.2, 111.8, 111.7, 111.6, 111.4, 111.3, 105.2, 104.8, 104.7, 79.2, 70.6, 70.3, 70.2, 69.9, 69.5, 67.5, 67.4, 61.0, 60.8, 56.4, 56.3, 56.1, 56.0, 55.9, 55.8, 53.5, 52.2, 51.9, 51.3, 50.8, 50.6, 43.6, 40.4, 39.7, 38.9, 38.8, 38.7, 36.9, 36.8, 32.0, 31.6, 31.5, 31.3, 28.5, 28.4, 28.2, 26.7, 25.5, 24.6, 23.6, 22.8, 21.0, 20.8, 14.2, 12.7, 12.5; **LCMS** *m/z* ($ESI^+$) 912 $[M-Boc+H]^+$.

**(*R*)-1-(2-((21-(5,5-Difluoro-7-(1H-pyrrol-2-yl)-5H-5l4,6l4-dipyrrolo[1,2-c:2',1'-f][1,3,2]diazaborinin-3-yl)-2,19-dioxo-6,9,12,15-tetraoxa-3,18-diazahenicosyl)oxy)phenyl)-3-(3,4-dimethoxyphenyl)propyl (*S*)-1-((*S*)-2-(3,4,5-trimethoxyphenyl)butanoyl)piperidine-2-carboxylate (T1)**

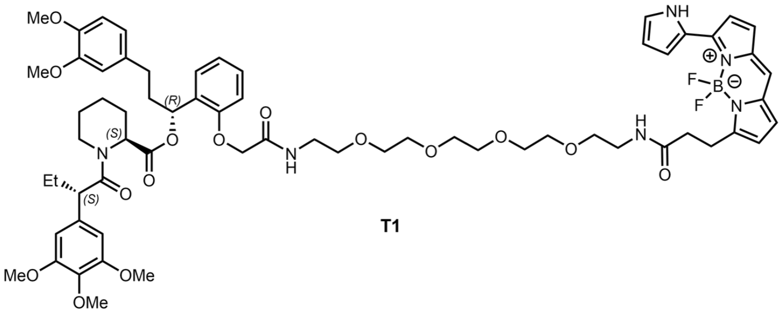

**T1**

TFA (30 µL, 0.4 mmol, 30 equiv) was added to a solution of **Int-T1** (11 mg, 0.011 mmol, 1.0 equiv)) in $CH_2Cl_2$ (0.2 mL, 0.08 M). The reaction mixture was stirred at room temperature for 20 min, then concentrated under reduced pressure. The intermediate was redissolved in DMF (0.5 mL) and Py-BODIPY-NHS ester (5 mg, 0.011 mmol, 1.0 equiv) followed by *i*-$Pr_2NEt$ (5 µL, 0.030 mmol, 3 equiv) were added. Reaction mixture stirred in the dark at room temperature for 1 h. Purification by preparative HPLC (C18, 5-95% MeCN in $H_2O$ + 0.1% formic acid) afforded the title compound (11 mg, 0.0087 mmol, 88% over two steps) as a deep purple solid. **$^1H$ NMR** (500 MHz, $CDCl_3$) δ 10.40 (s, 1H), 8.60 – 7.28 (m, 1H), 7.21 – 7.11 (m, 3H), 7.08 – 7.01 (m, 2H), 7.01 – 6.95 (m, 2H), 6.89 – 6.81 (m, 4H), 6.79 – 6.71 (m, 3H), 6.71 – 6.61 (m, 2H), 6.45 (s, 2H), 6.40 – 6.33 (m, 2H), 6.31 – 6.24 (m, 2H), 6.17 – 6.10 (m, 1H), 5.51 – 5.46 (m, 1H), 4.66 – 4.38 (m, 3H), 3.88 – 3.81 (m, 10H), 3.77 (s, 3H), 3.67 (s, 5H), 3.61 – 3.22 (m, 24H), 2.71 – 2.38 (m, 6H), 2.31 – 1.88 (m, 5H), 1.80 – 1.13 (m, 9H), 0.99 – 0.68 (m, 5H); $^{13}C$ NMR (126 MHz, $CDCl_3$) δ 172.4, 171.9, 171.3, 171.2, 168.4, 155.8, 154.4, 154.0, 153.6, 153.4, 150.5, 149.1, 149.0, 147.6, 147.4, 137.4, 137.0, 136.1, 135.5, 133.6, 133.4, 131.6, 130.0, 129.4, 128.6, 127.3, 127.1, 126.5, 125.9, 123.8, 123.5, 122.2, 120.4, 120.3, 120.2, 117.8, 117.0, 111.9, 111.7, 111.6, 111.4, 111.3, 105.2, 104.7, 70.7, 70.6, 70.3, 70.2, 70.0, 69.5, 67.6, 67.5, 61.0, 60.9, 56.4, 56.2, 56.1, 56.0, 55.9, 52.0, 51.4, 50.7, 43.7, 39.8, 39.4, 38.9, 38.8, 37.0, 36.8, 35.9, 31.7, 31.4, 29.8, 28.6, 28.5, 26.7, 25.6, 24.8, 21.0, 20.9, 12.8, 12.6; **$^{11}B$ NMR** (160 MHz, $CDCl_3$) δ 1.55 (t, $J$ = 36.6 Hz); **$^{19}F$ NMR** (471 MHz, $CDCl_3$) δ -140.03 (d, $J$ = 35.8 Hz, 1F), -140.19 (d, $J$ = 35.6 Hz, 1F); **LCMS** *m/z* ($ESI^+$) 1223 $[M+H]^+$; **HRMS** calcd for $C_{64}H_{81}BF_2N_6O_{15}$ +$H^+$ 1223.58938 found 1223.59421.

### Synthesis References

**1.** J. Zhao, N. Shpiro, Sathe G, A. Brewer, T. J. Macartney,N. T. Wood, F. Negoita, K. Sakamoto, G. P. Sapkota, *iScience*, **2024**; 27.

**2.** M. Rodriguez-Rios, C. Craigon, M. A. Nakasone, G. Sathe, A. G. Bond, M. Dorward, A. K. Edmonds, M. C. Norley, R. E. Arnold, P. M. Wood, S. J. Reynolds, J. O. Cresser-Brown, G. P. Marsh, H. J. Maple, A. Ciulli, *at Commun*, **2026**, *17*, 6406.

### NMR Spectra

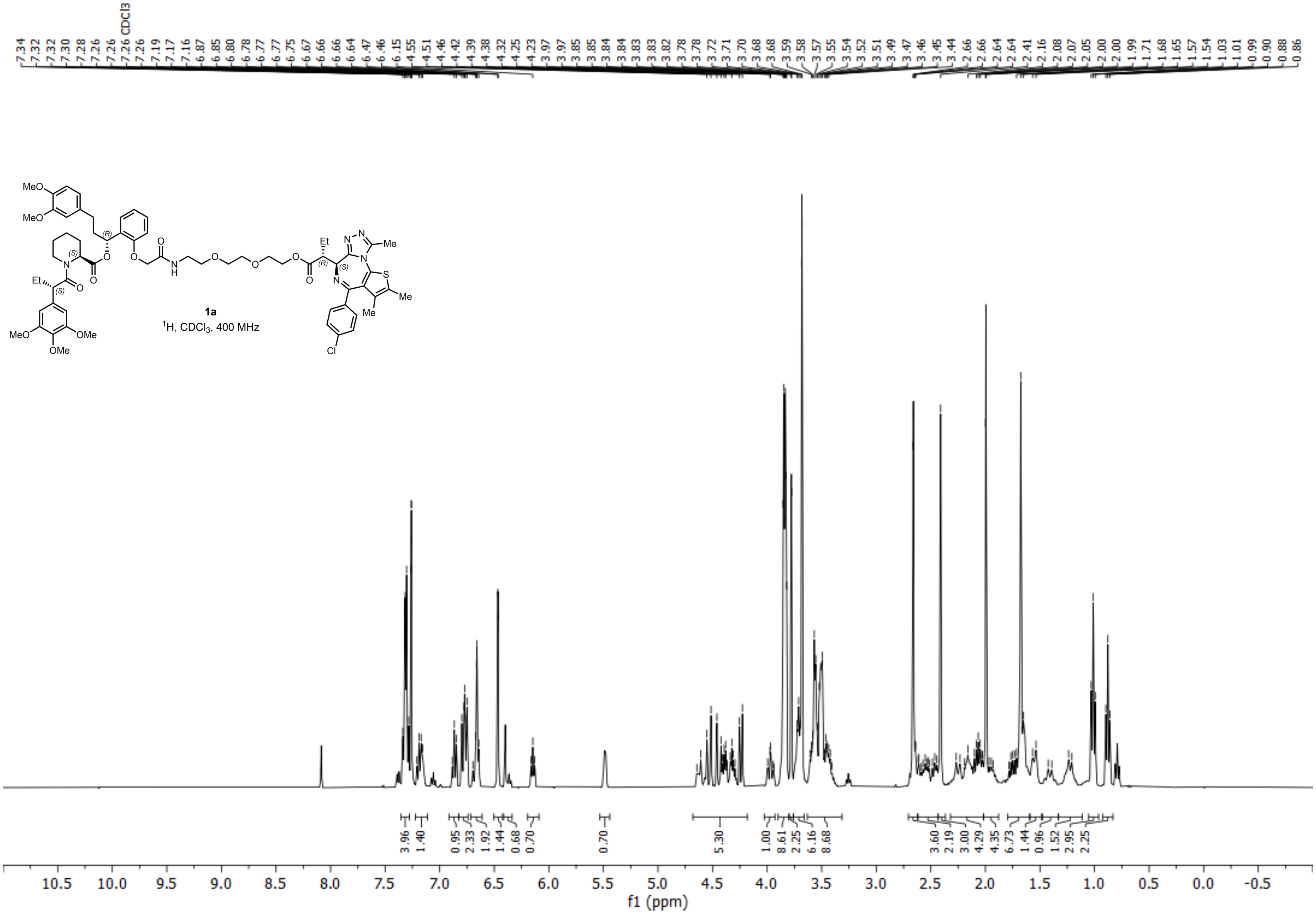

**1a**

$^1H$, $CDCl_3$, 400 MHz

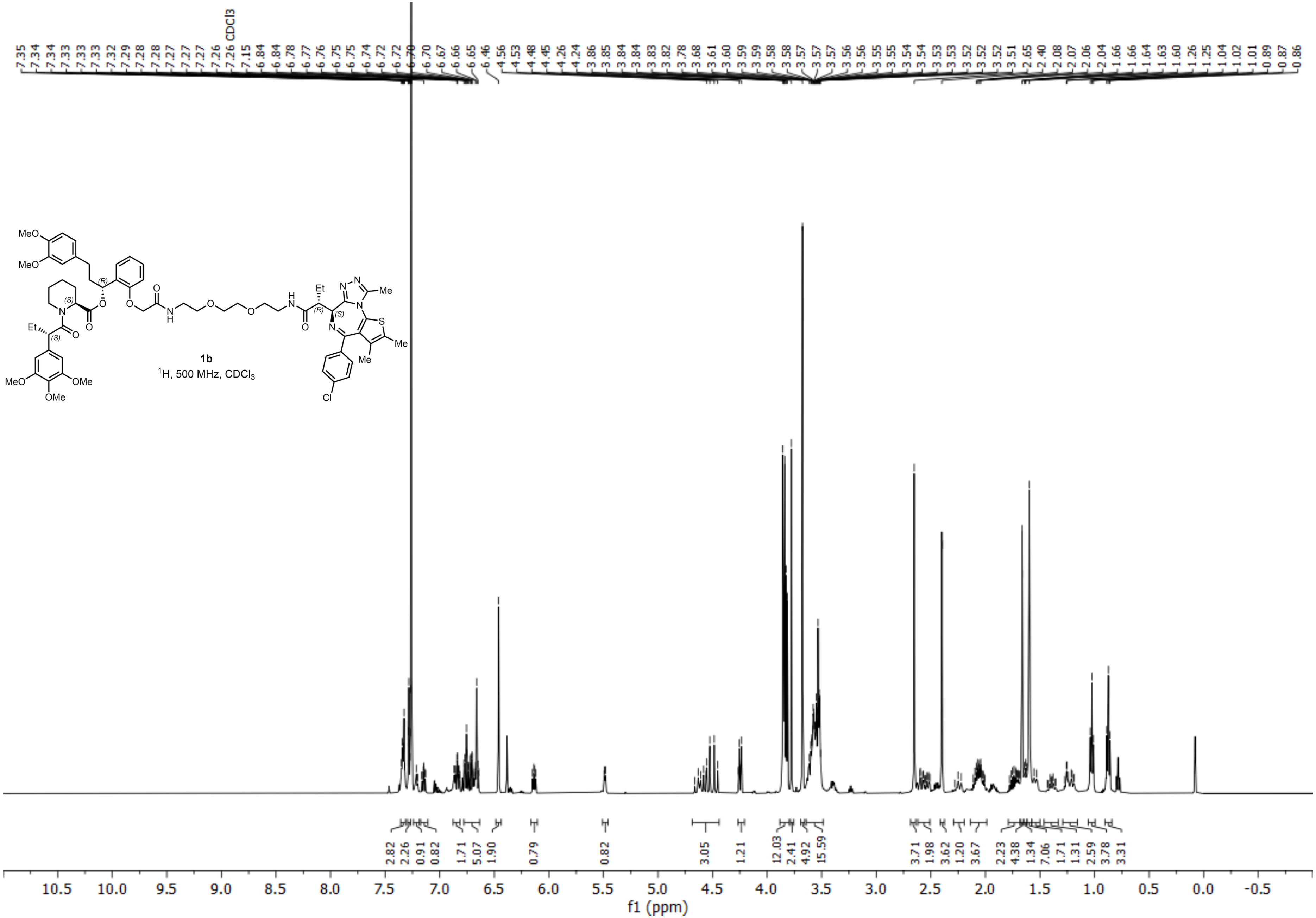

**1b**

$^{1}H$, 500 MHz, $CDCl_3$

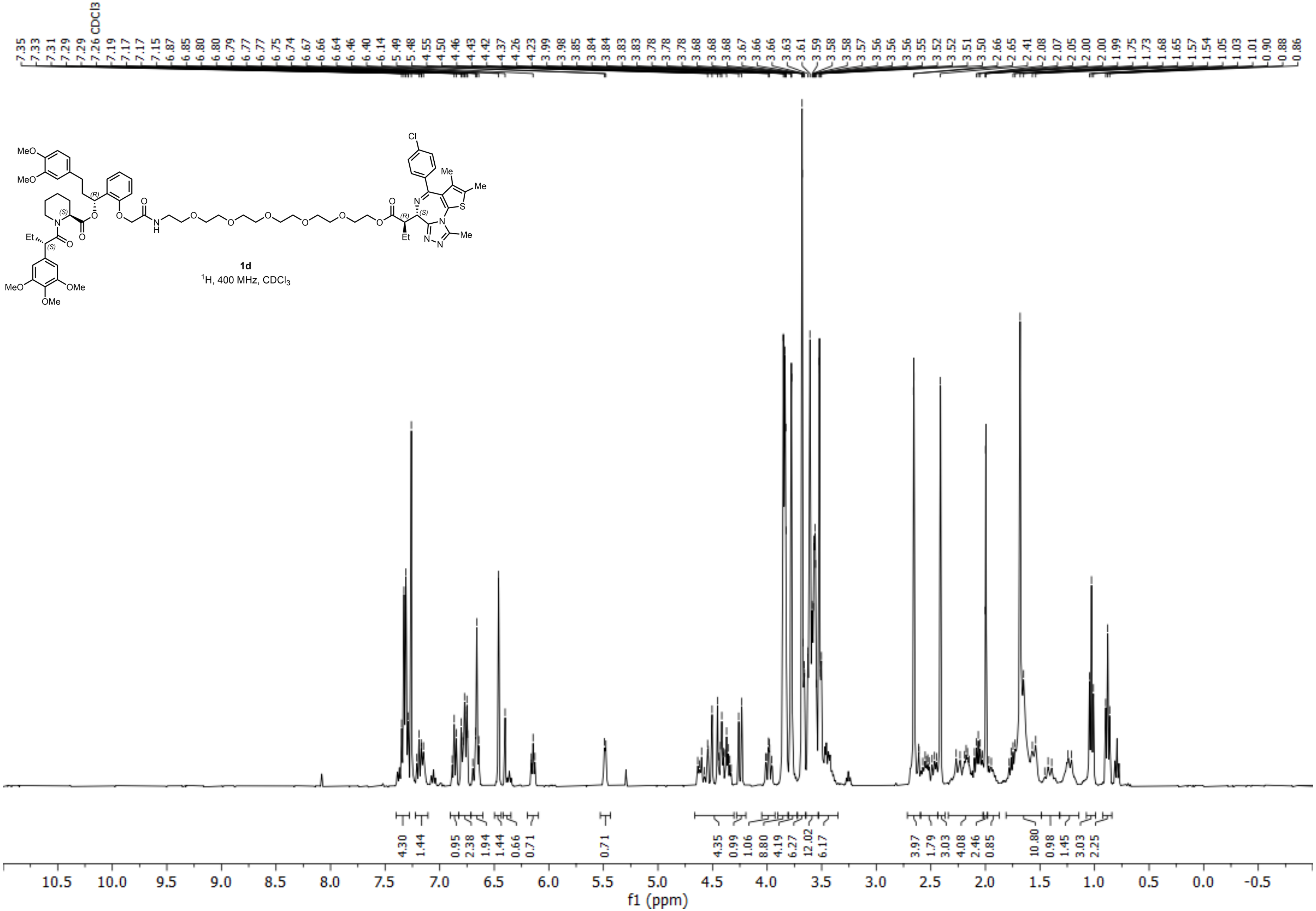

**1d**
$^{1}H$, 400 MHz, $CDCl_3$

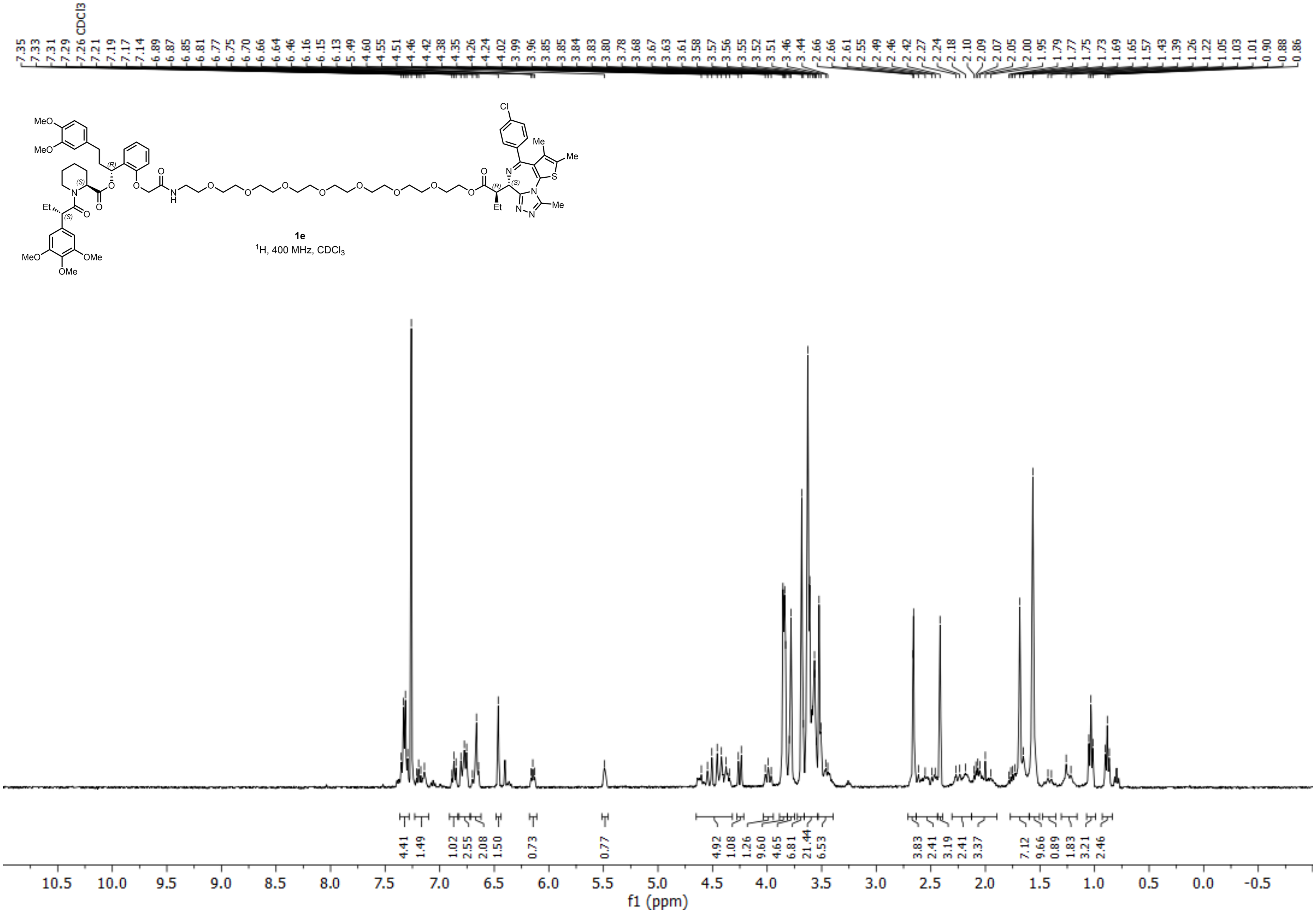

**1e**

$^{1}H$, 400 MHz, $CDCl_3$

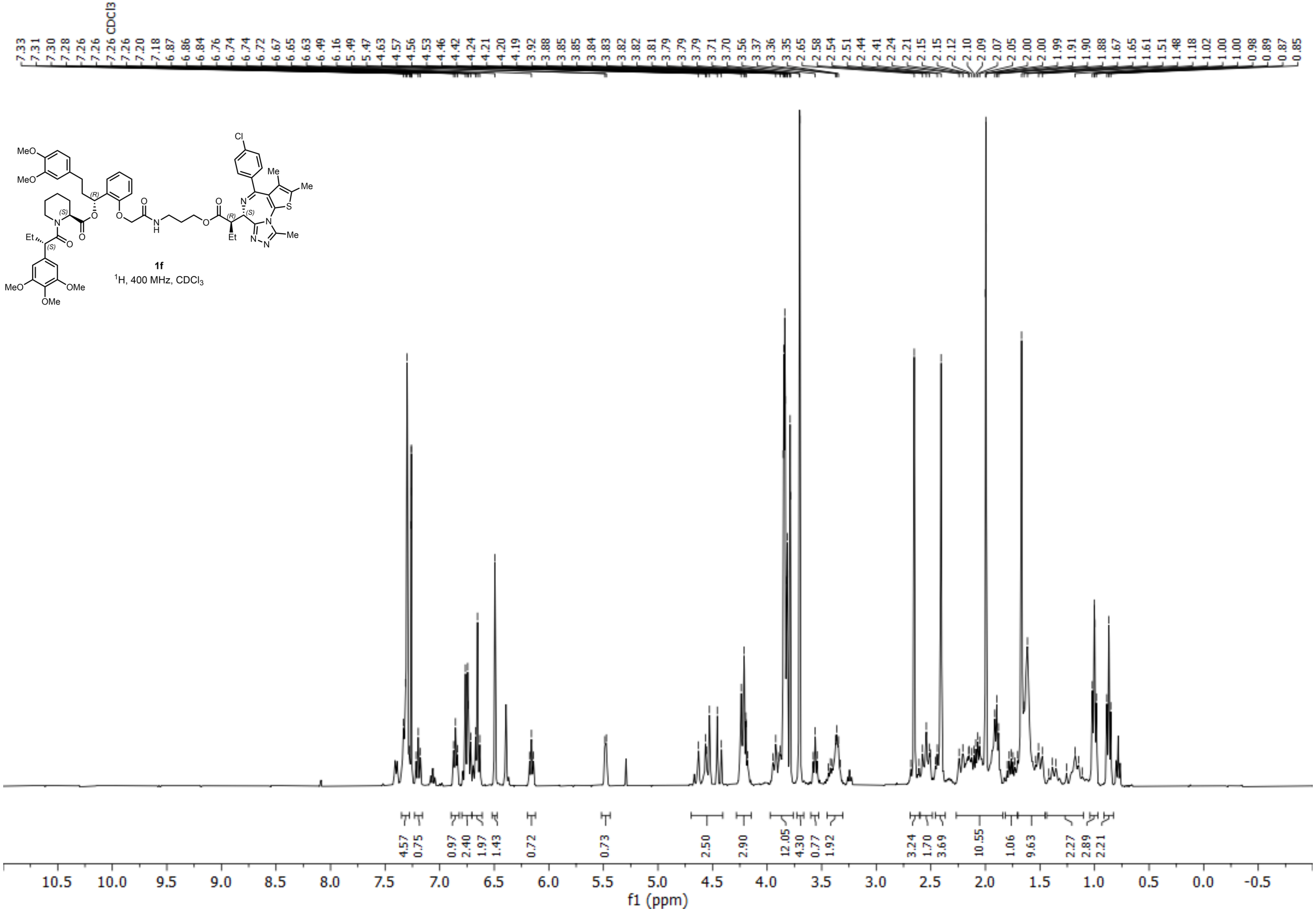

**1f**

$^1H$, 400 MHz, $CDCl_3$

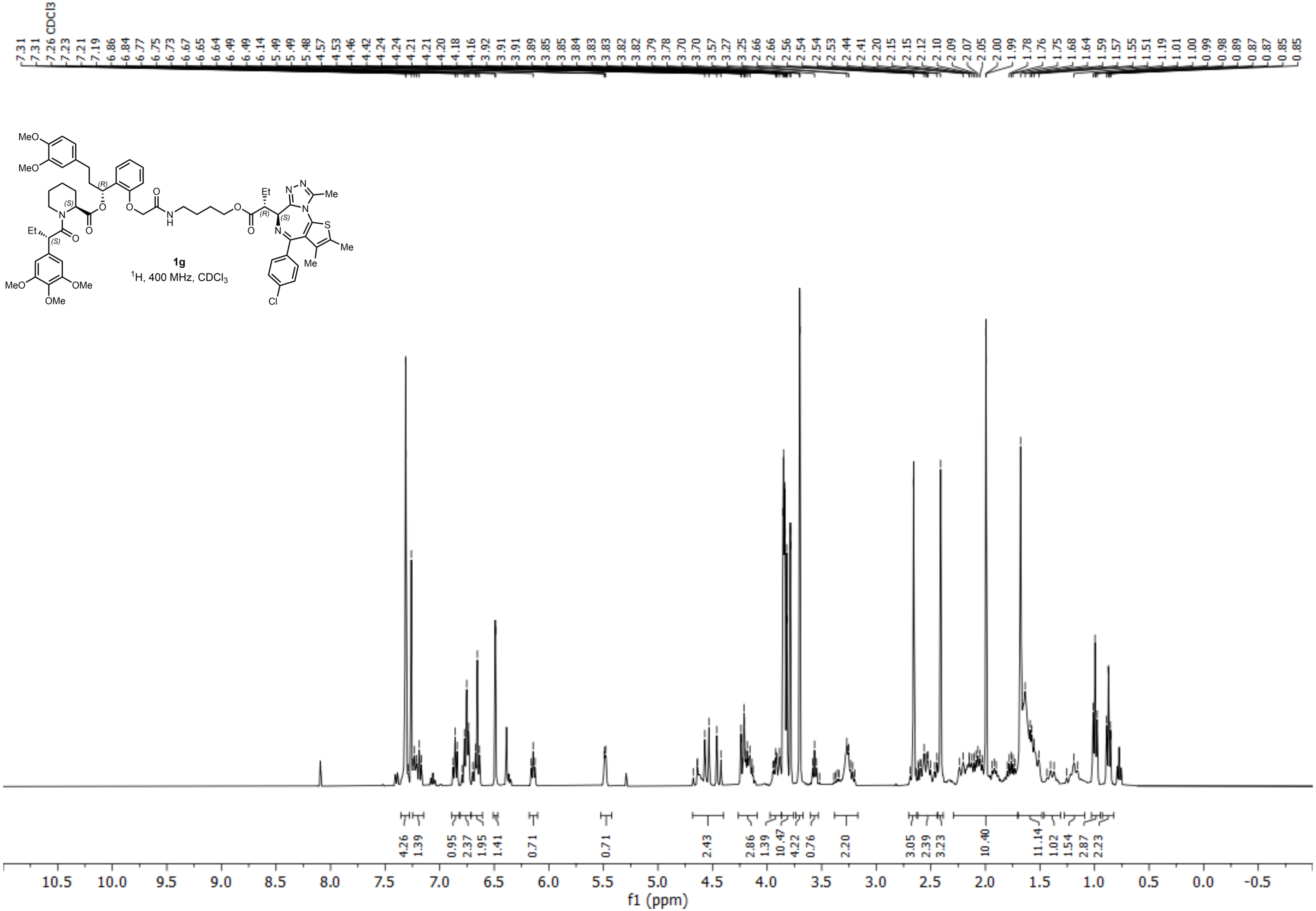

7.31 7.31 7.26 CDCl3 7.23 7.21 7.19 6.86 6.84 6.77 6.75 6.73 6.67 6.65 6.64 6.49 6.49 6.14 5.49 5.49 5.48 4.57 4.53 4.46 4.42 4.24 4.24 4.21 4.21 4.20 4.18 4.16 3.92 3.91 3.91 3.89 3.85 3.85 3.84 3.83 3.83 3.82 3.82 3.79 3.78 3.70 3.70 3.57 3.27 3.25 2.66 2.66 2.56 2.54 2.54 2.53 2.44 2.41 2.20 2.15 2.15 2.12 2.10 2.09 2.07 2.05 2.00 1.99 1.78 1.76 1.75 1.68 1.64 1.59 1.57 1.55 1.51 1.19 1.01 1.00 0.99 0.98 0.89 0.87 0.87 0.85 0.85
MeO
MeO
(R)
(S)
N
O
O
O
O
NH
O
O
Et
(R)
(S)
N
N
N
Me
N
S
Me
Me
Cl
Et
(S)
O
MeO
OMe
OMe
**1g**
$^{1}H$, 400 MHz, $CDCl_3$
4.26 1.39 0.95 2.37 1.95 1.41 0.71 0.71 2.43 2.86 1.39 10.47 4.22 0.76 2.20 3.05 2.39 3.23 10.40 11.14 1.02 1.54 2.87 2.23
10.5 10.0 9.5 9.0 8.5 8.0 7.5 7.0 6.5 6.0 5.5 5.0 4.5 4.0 3.5 3.0 2.5 2.0 1.5 1.0 0.5 0.0 -0.5
f1 (ppm)

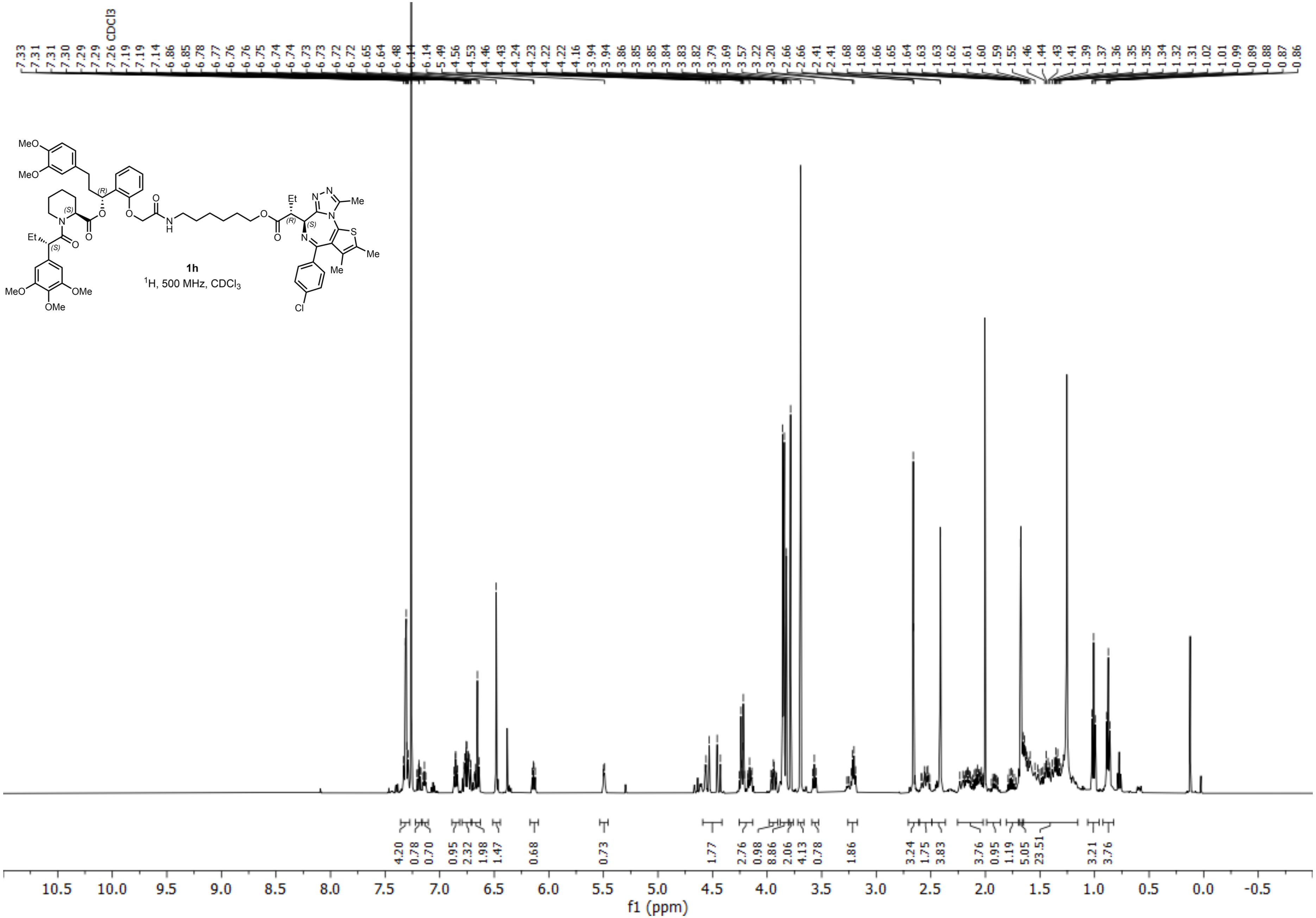

7.33 7.31 7.31 7.30 7.29 7.29 7.26 CDCl3 7.19 7.19 7.14 6.86 6.85 6.78 6.77 6.76 6.76 6.75 6.74 6.74 6.73 6.73 6.72 6.72 6.65 6.64 6.48 6.14 6.14 5.49 4.56 4.53 4.46 4.43 4.24 4.23 4.22 4.22 4.16 3.94 3.94 3.86 3.85 3.85 3.84 3.83 3.82 3.79 3.69 3.57 3.22 3.20 2.66 2.66 2.41 2.41 1.68 1.68 1.66 1.65 1.64 1.63 1.63 1.62 1.61 1.60 1.59 1.55 1.46 1.44 1.43 1.41 1.39 1.37 1.36 1.35 1.35 1.34 1.32 1.31 1.02 1.01 0.99 0.89 0.88 0.87 0.86
MeO
MeO
(R)
O
(S)
N
O
O
Et
(S)
O
MeO
OMe
OMe
O
N
H
O
O
Et
(R)
(S)
N
N
N
Me
N
S
Me
Me
Cl
**1h**
$^1H$, 500 MHz, $CDCl_3$
4.20 0.78 0.70 0.95 2.32 1.98 1.47 0.68 0.73 1.77 2.76 0.98 8.86 2.06 4.13 0.78 1.86 3.24 1.75 3.83 3.76 0.95 1.19 5.05 23.51 3.21 3.76
10.5 10.0 9.5 9.0 8.5 8.0 7.5 7.0 6.5 6.0 5.5 5.0 4.5 4.0 3.5 3.0 2.5 2.0 1.5 1.0 0.5 0.0 -0.5
f1 (ppm)

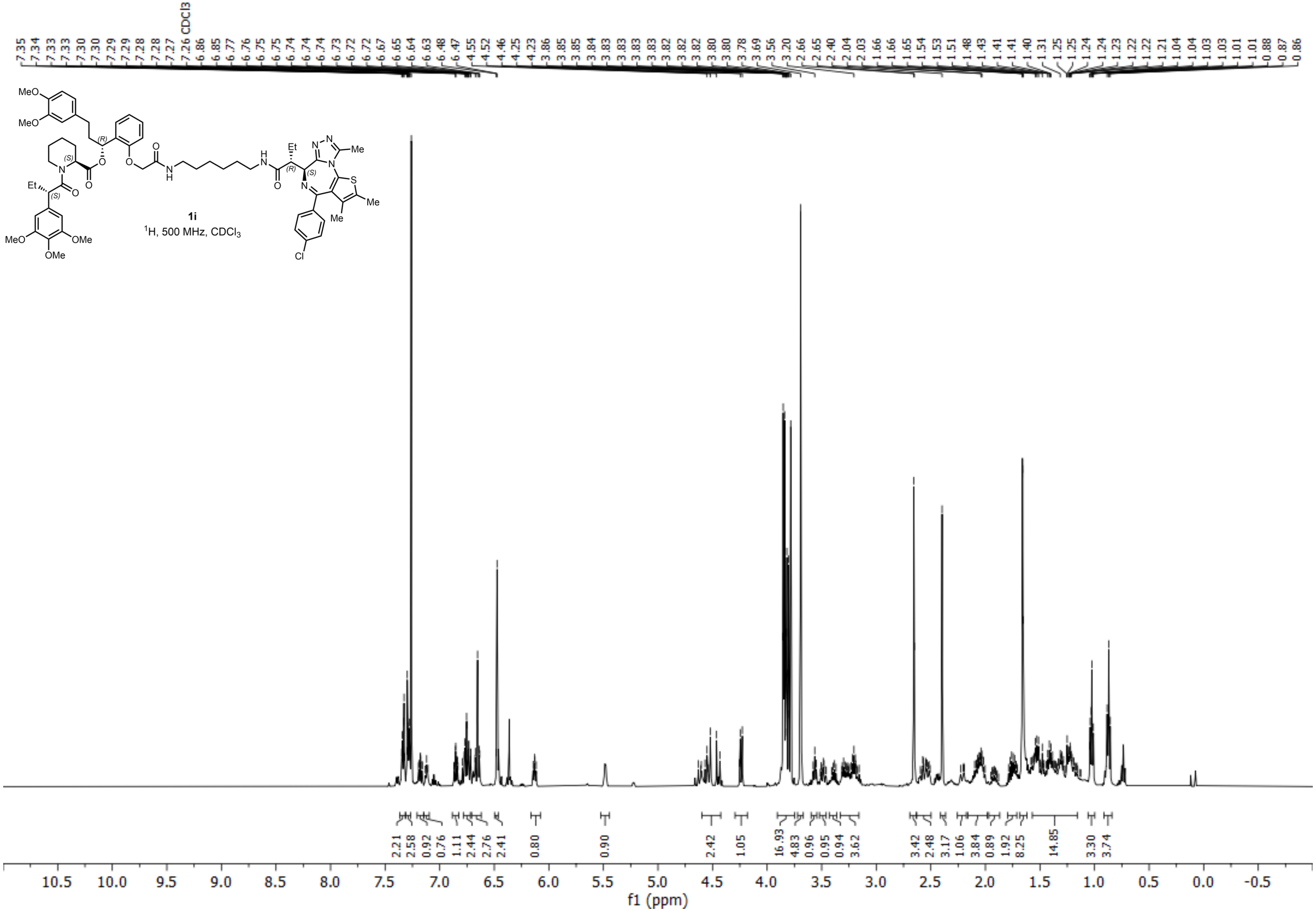

7.35
7.34
7.33
7.33
7.30
7.30
7.29
7.29
7.28
7.28
7.27
7.26 CDCl3
6.86
6.85
6.77
6.76
6.75
6.75
6.74
6.74
6.74
6.73
6.72
6.72
6.67
6.65
6.64
6.63
6.48
6.47
4.55
4.52
4.46
4.25
4.23
3.86
3.85
3.85
3.84
3.83
3.83
3.83
3.83
3.82
3.82
3.82
3.80
3.80
3.78
3.69
3.56
3.20
2.66
2.65
2.40
2.04
2.03
1.66
1.66
1.65
1.54
1.53
1.51
1.48
1.43
1.41
1.41
1.40
1.31
1.25
1.25
1.24
1.24
1.23
1.22
1.22
1.21
1.04
1.04
1.03
1.03
1.01
1.01
0.88
0.87
0.86
MeO
MeO
(R)
(S)
O
O
N
O
Et
(S)
MeO
OMe
OMe
O
O
N
H
H
N
O
Et
(R)
(S)
N
N
N
Me
N
S
Me
Me
Cl
**1i**
$^{1}H$, 500 MHz, $CDCl_3$
2.21
2.58
0.92
0.76
1.11
2.44
2.76
2.41
0.80
0.90
2.42
1.05
16.93
4.83
0.96
0.95
0.94
3.62
3.42
2.48
3.17
1.06
3.84
0.89
1.92
8.25
14.85
3.30
3.74
10.5
10.0
9.5
9.0
8.5
8.0
7.5
7.0
6.5
6.0
5.5
5.0
4.5
4.0
3.5
3.0
2.5
2.0
1.5
1.0
0.5
0.0
-0.5
f1 (ppm)

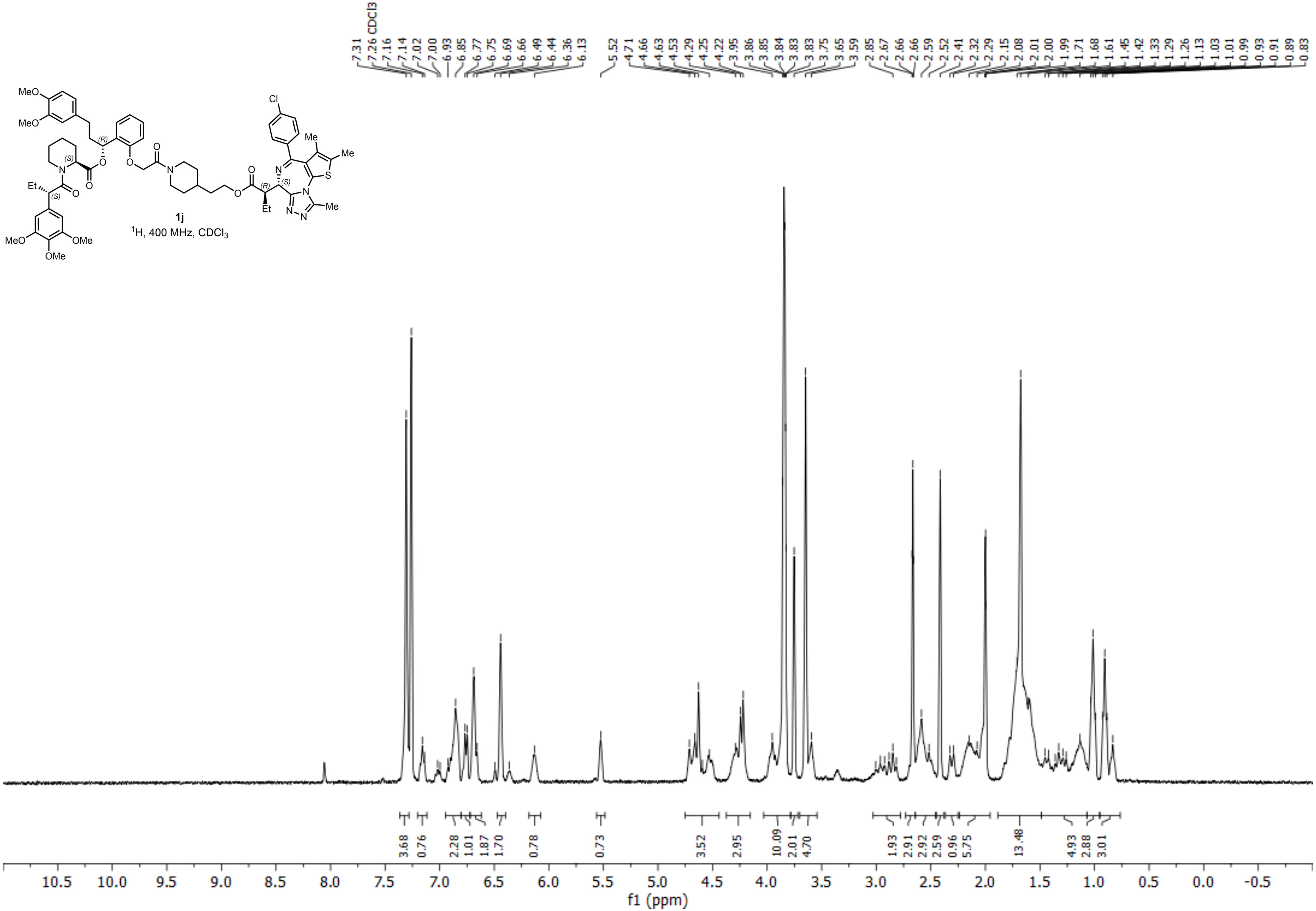

**1j**

$^1H$, 400 MHz, $CDCl_3$

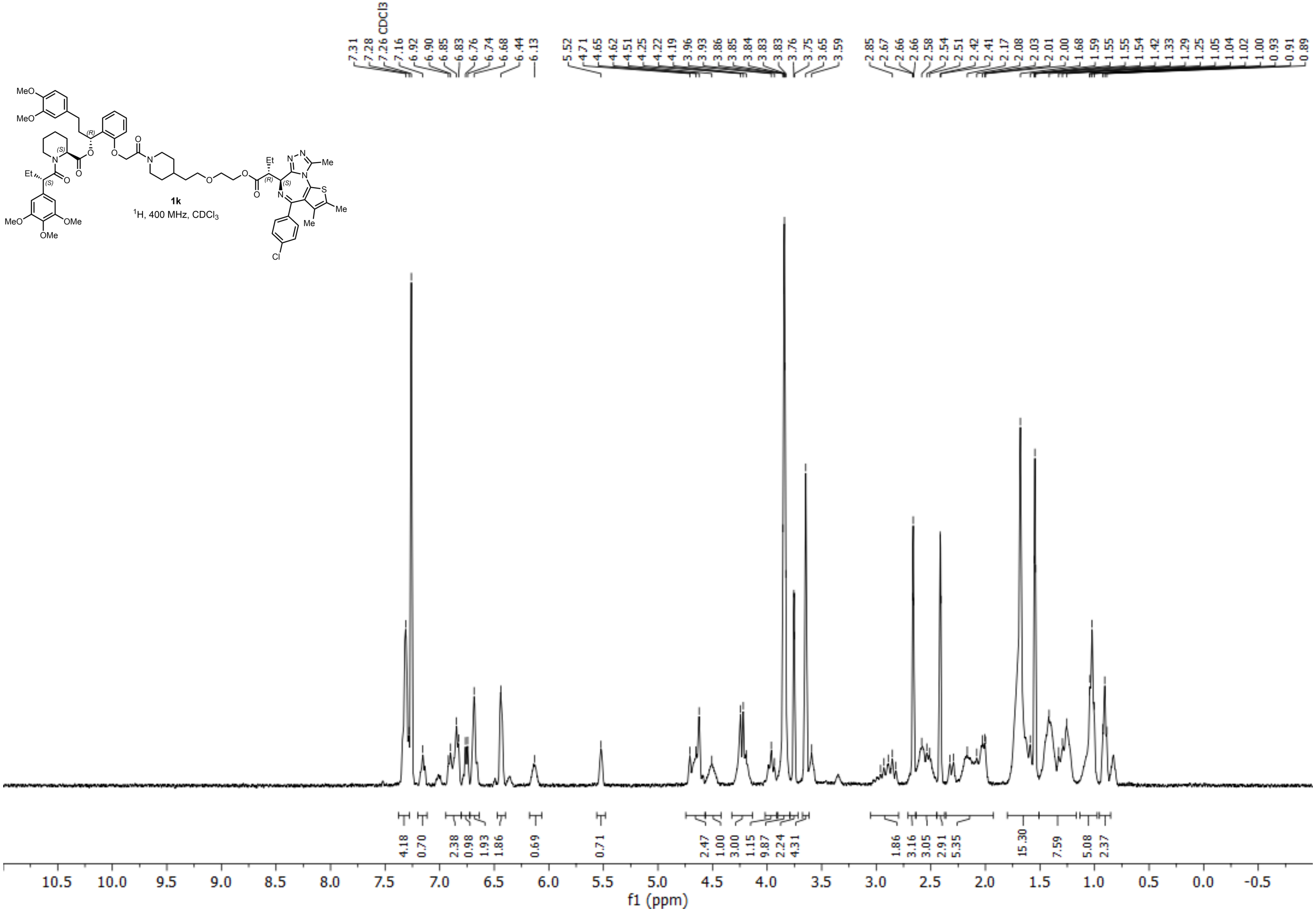

**1k**

$^1H$, 400 MHz, $CDCl_3$

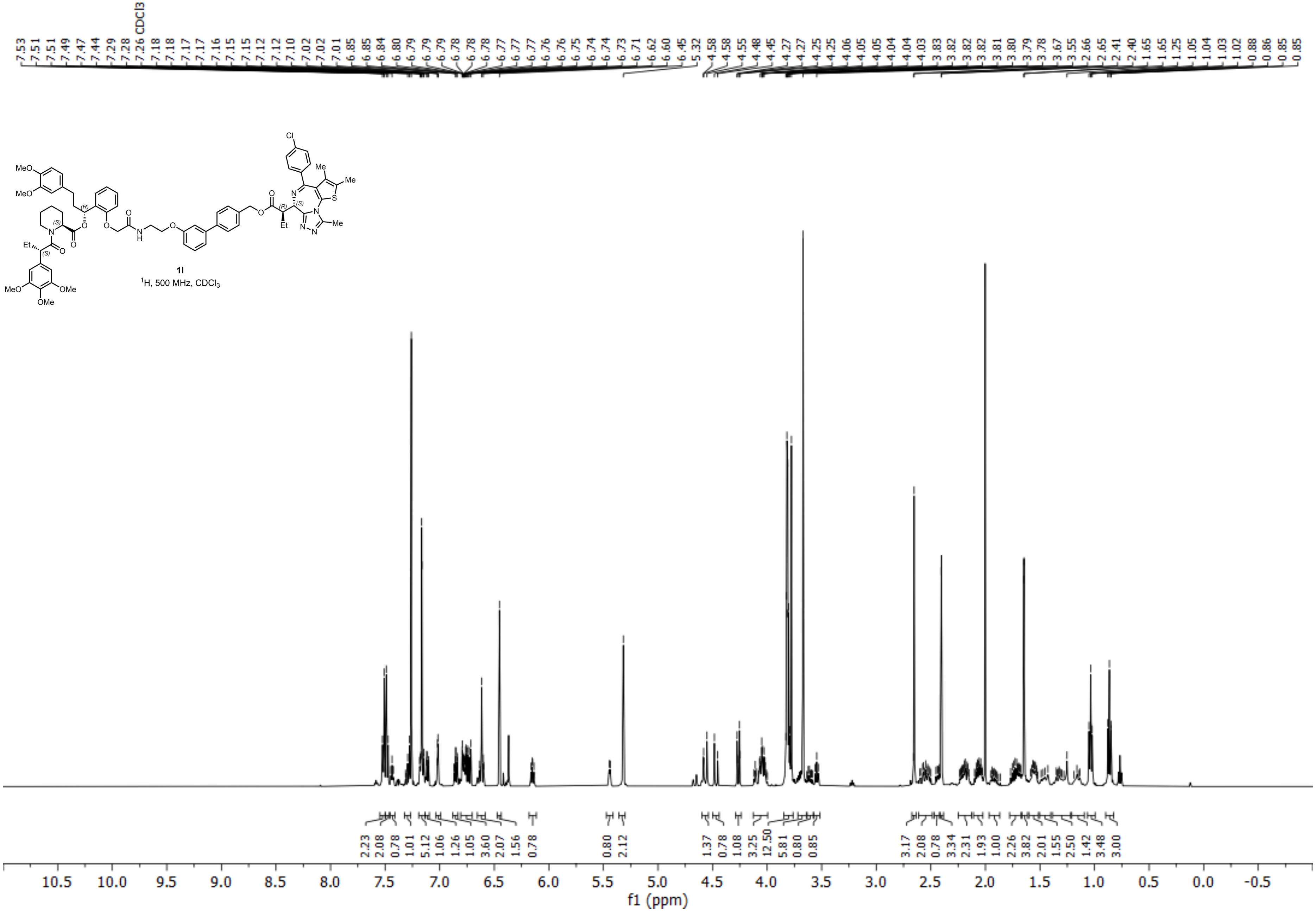

**1l**

$^{1}H$, 500 MHz, $CDCl_3$

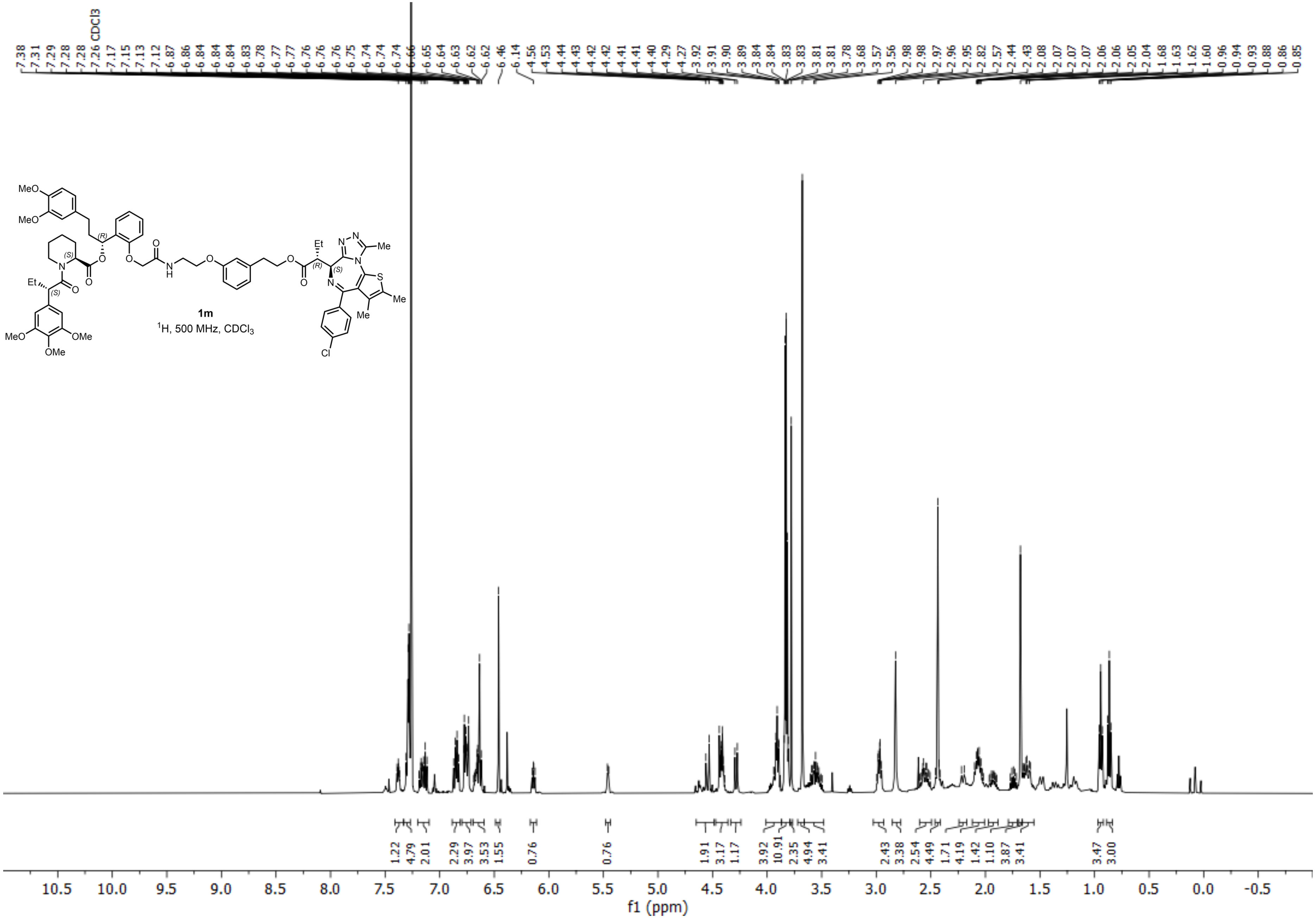

**1m**

$^1H$, 500 MHz, $CDCl_3$

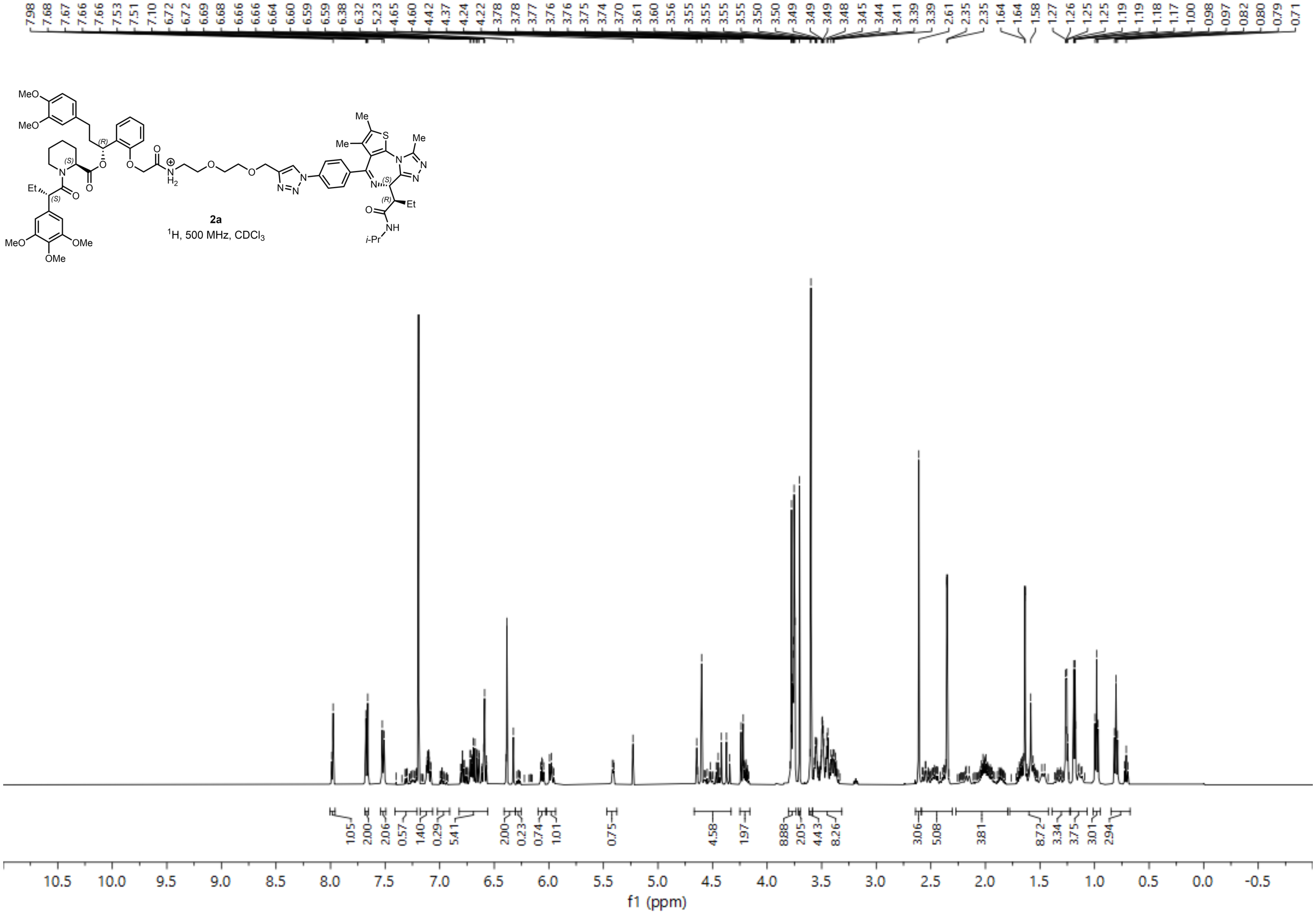

**2a**

$^1H$, 500 MHz, $CDCl_3$

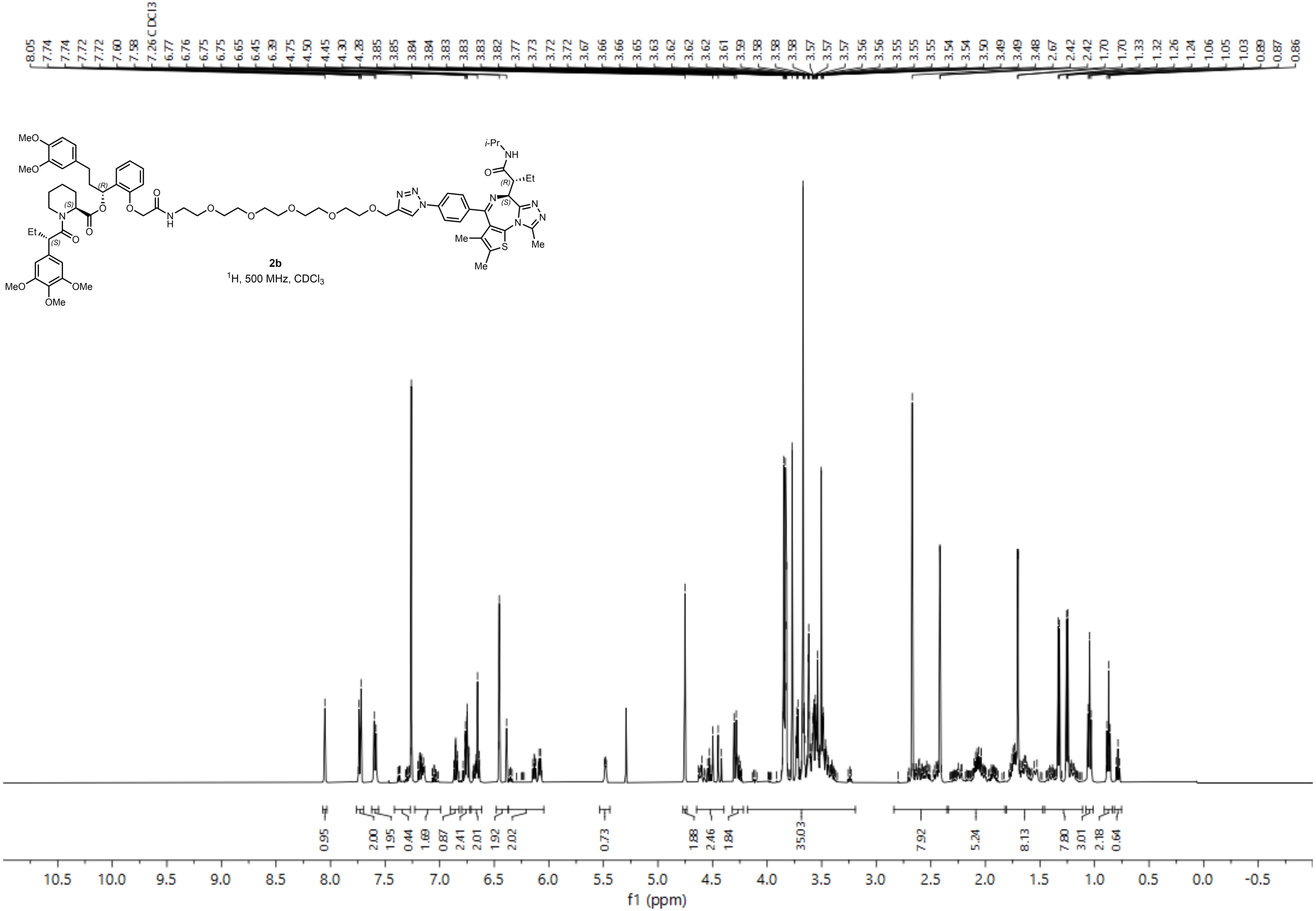

**2b**
$^1H$, 500 MHz, $CDCl_3$

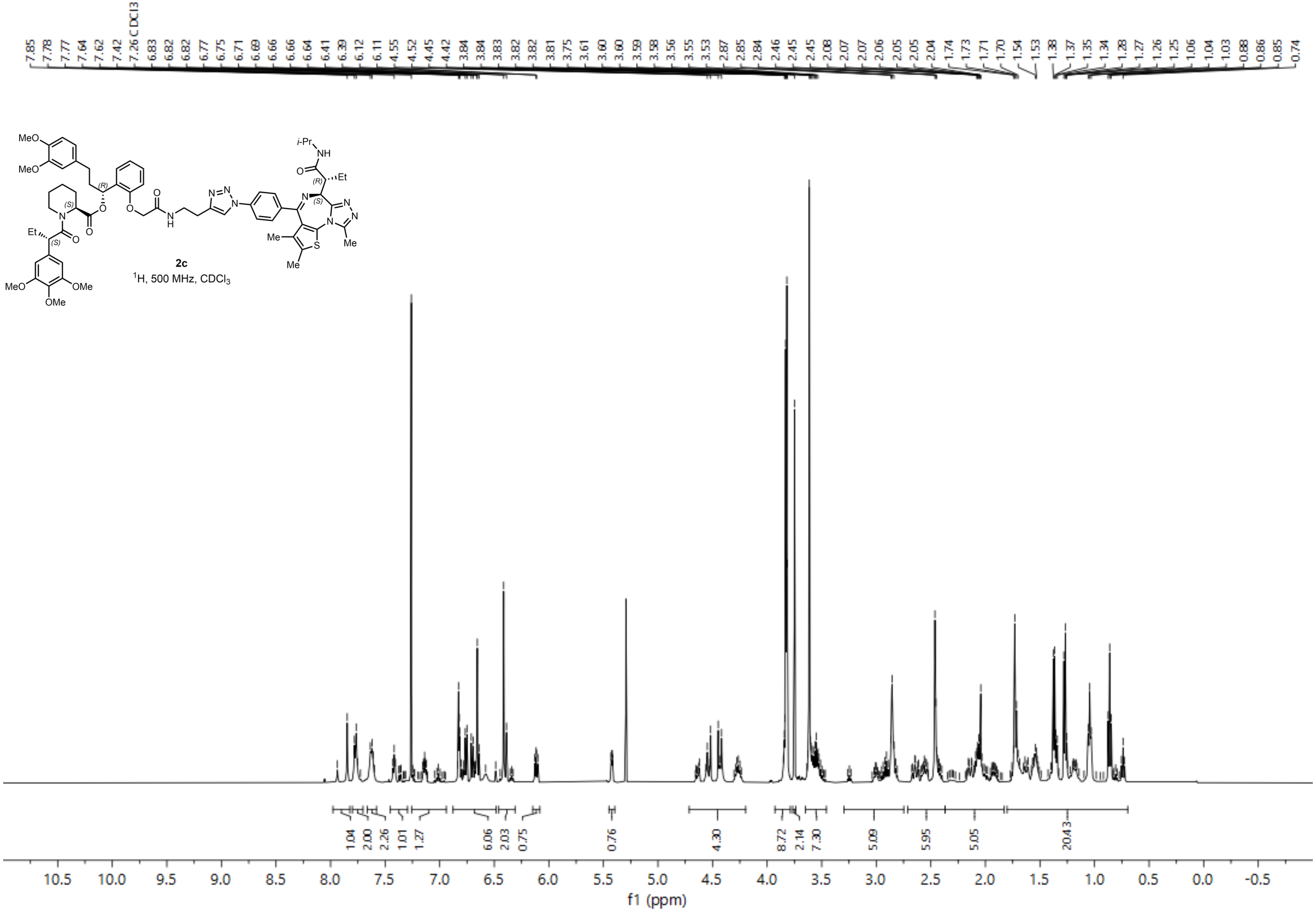

**2c**

$^{1}H$, 500 MHz, $CDCl_3$

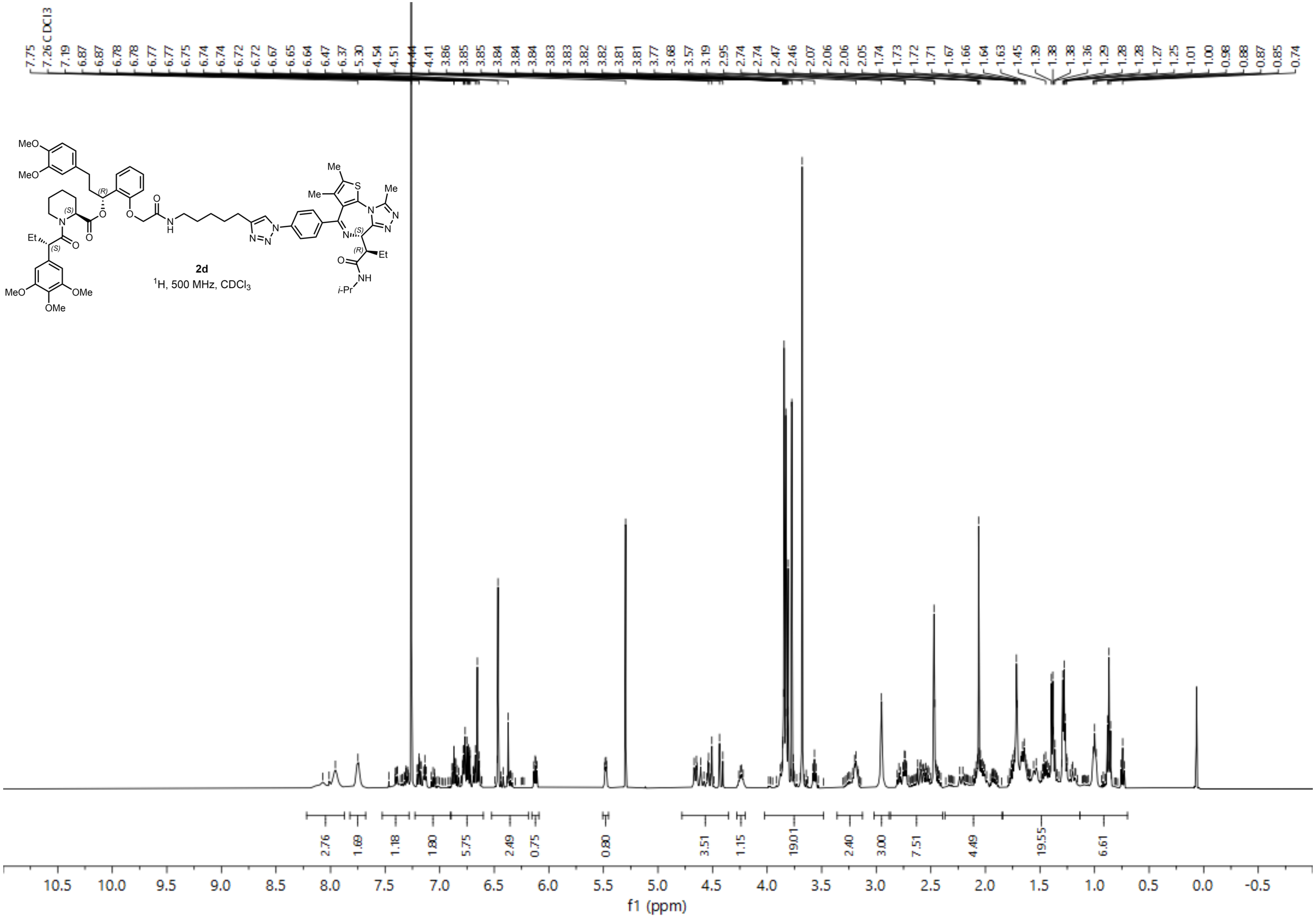

**2d**

$^1H$, 500 MHz, $CDCl_3$

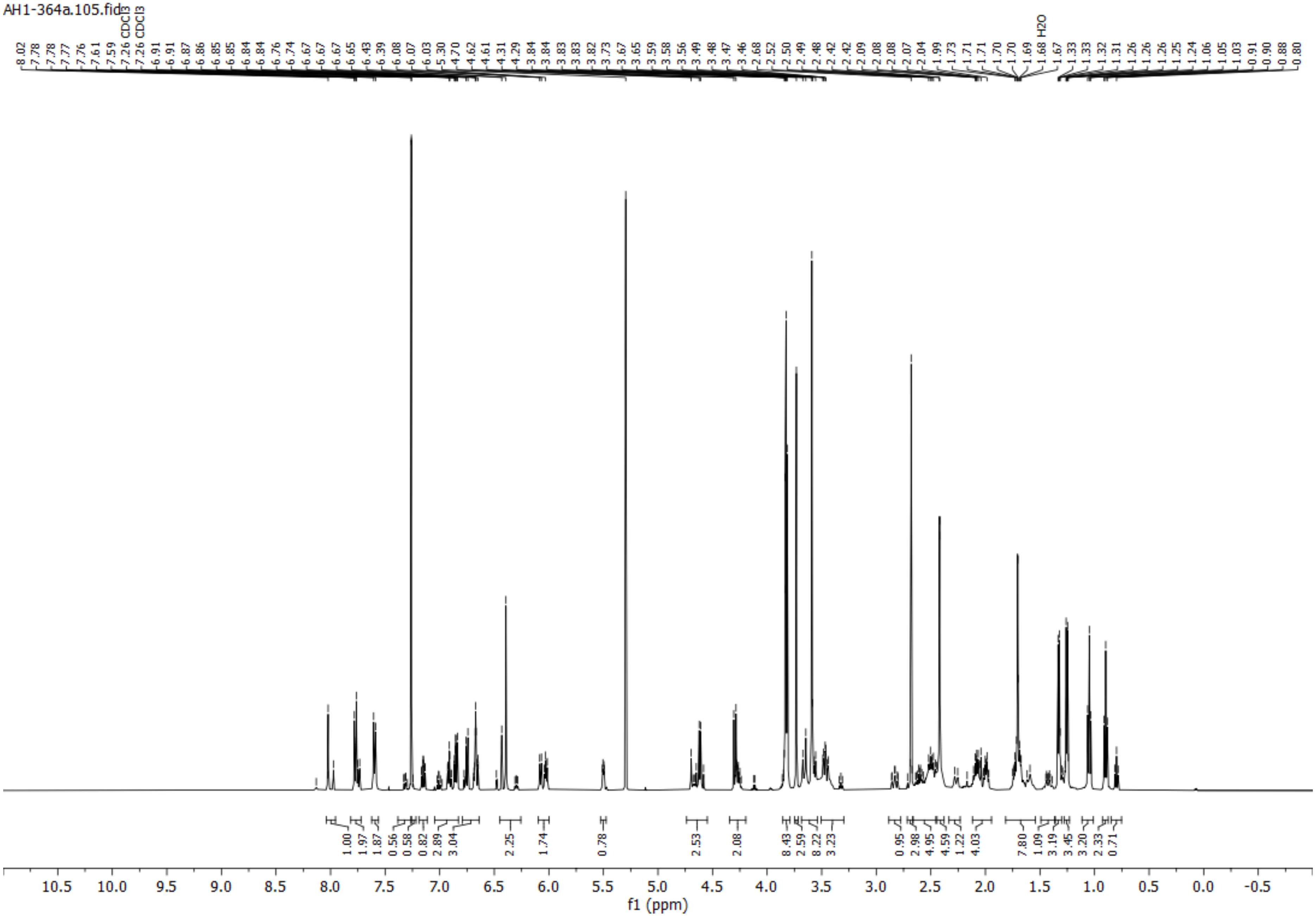

AH1-364a.105.fid
8.02
7.78
7.78
7.77
7.76
7.61
7.59
7.26 CDCl3
7.26 CDCl3
6.91
6.91
6.87
6.86
6.85
6.85
6.84
6.84
6.76
6.74
6.67
6.67
6.67
6.65
6.43
6.39
6.08
6.07
6.03
5.30
4.70
4.62
4.61
4.31
4.29
3.84
3.84
3.83
3.83
3.82
3.73
3.67
3.65
3.59
3.58
3.56
3.49
3.48
3.47
3.46
2.68
2.52
2.50
2.49
2.48
2.42
2.42
2.09
2.08
2.08
2.07
2.04
1.99
1.73
1.71
1.71
1.70
1.70
1.69
1.68 H2O
1.67
1.33
1.33
1.32
1.31
1.26
1.26
1.26
1.25
1.24
1.06
1.05
1.03
0.91
0.90
0.88
0.80
1.00
1.97
1.87
0.56
0.58
0.82
2.89
3.04
2.25
1.74
0.78
2.53
2.08
8.43
2.59
8.22
3.23
0.95
2.98
4.95
4.59
1.22
4.03
7.80
1.09
3.19
3.45
3.20
2.33
0.71
10.5 10.0 9.5 9.0 8.5 8.0 7.5 7.0 6.5 6.0 5.5 5.0 4.5 4.0 3.5 3.0 2.5 2.0 1.5 1.0 0.5 0.0 -0.5
f1 (ppm)

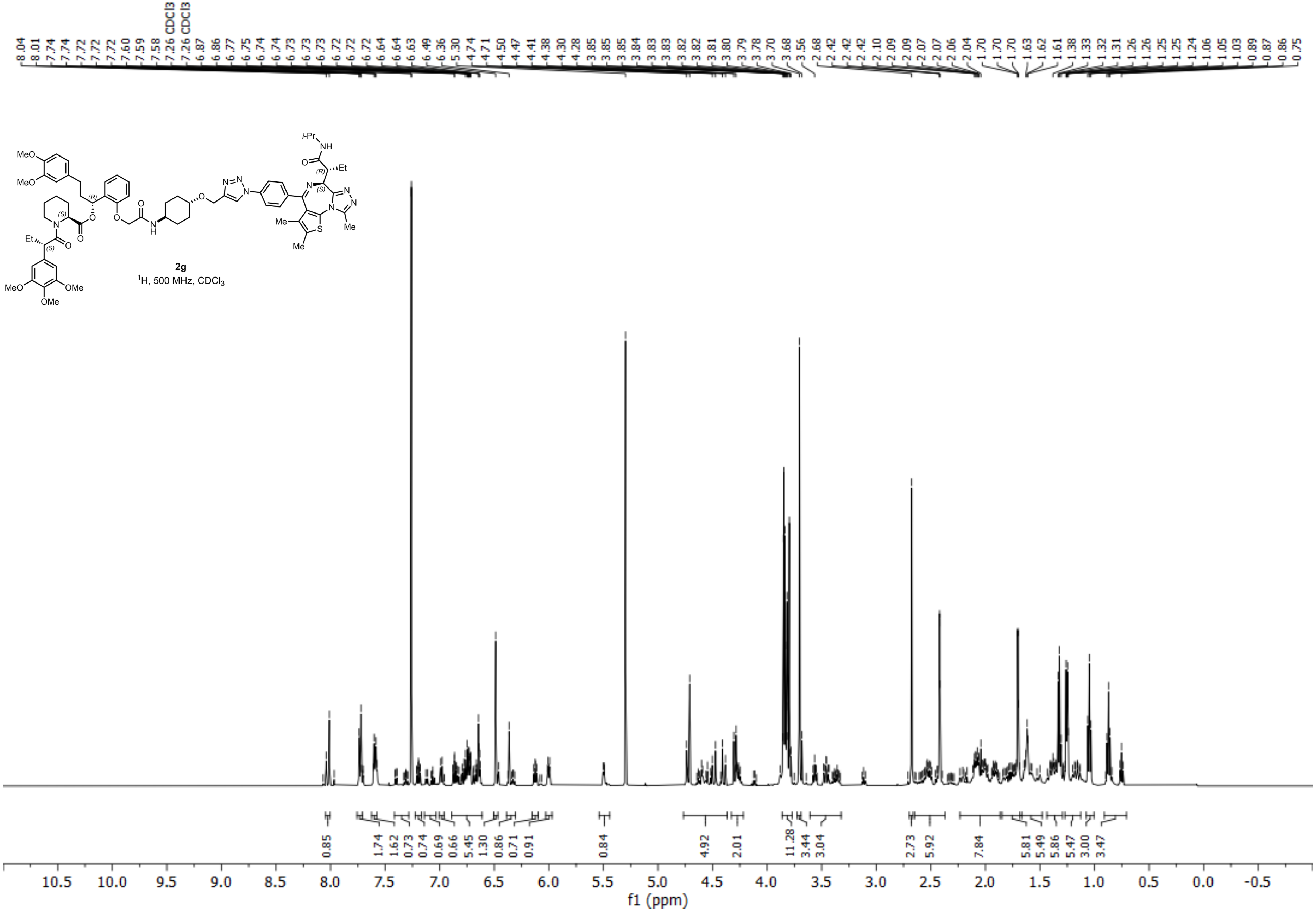

**2g**

$^1H$, 500 MHz, $CDCl_3$

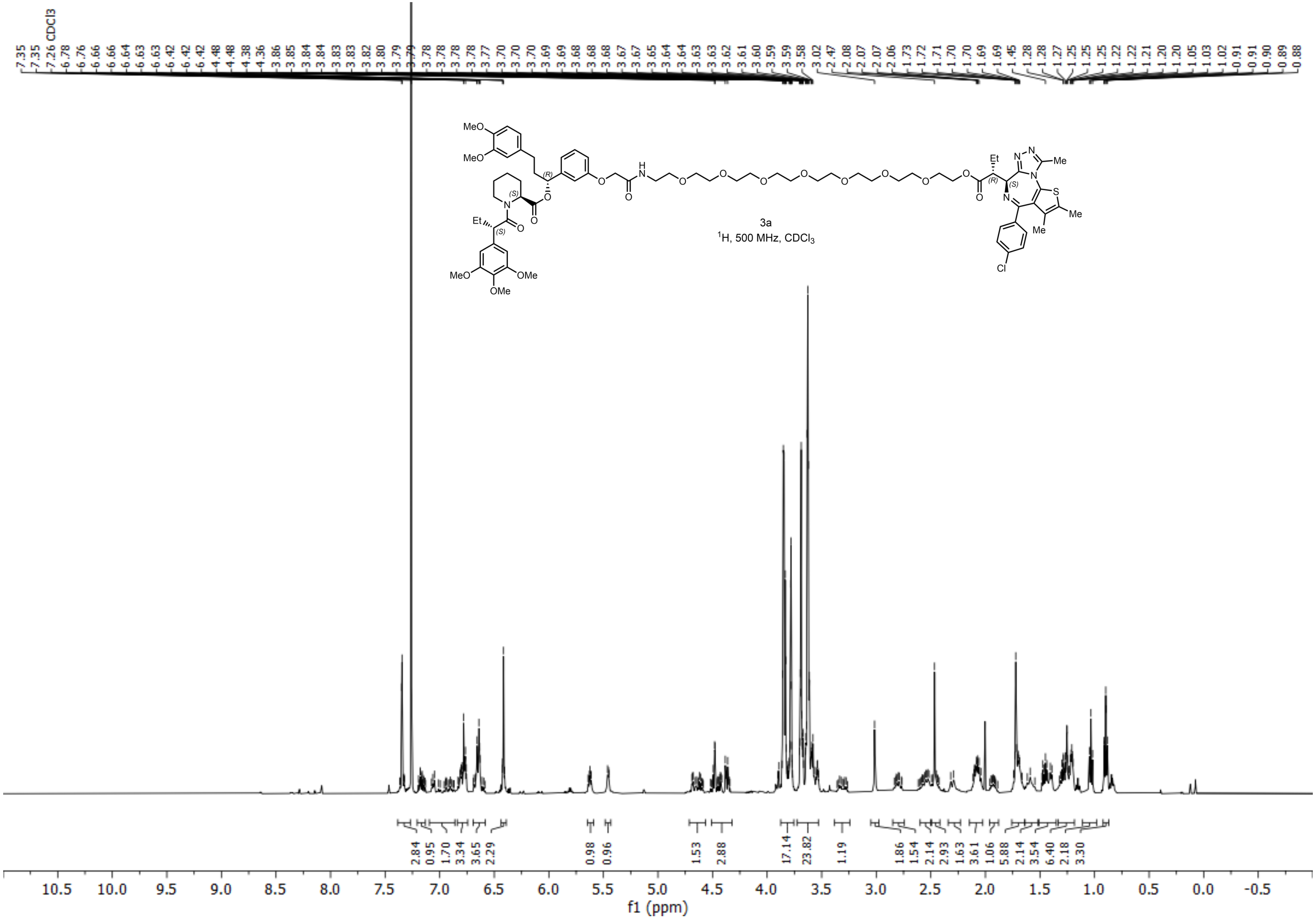

7.35 7.35 7.26 CDCl3 6.78 6.76 6.66 6.66 6.64 6.63 6.63 6.42 6.42 6.42 4.48 4.48 4.38 4.36 3.86 3.85 3.84 3.84 3.83 3.83 3.82 3.80 3.79 3.79 3.78 3.78 3.78 3.78 3.77 3.70 3.70 3.70 3.69 3.69 3.68 3.68 3.68 3.67 3.67 3.65 3.64 3.64 3.63 3.63 3.62 3.61 3.60 3.59 3.59 3.58 3.02 2.47 2.08 2.07 2.07 2.06 1.73 1.72 1.71 1.70 1.70 1.69 1.69 1.45 1.28 1.28 1.27 1.25 1.25 1.25 1.22 1.22 1.21 1.20 1.20 1.05 1.03 1.02 0.91 0.91 0.90 0.89 0.88
MeO
MeO
(R)
O
O
N
H
O
O
O
O
O
O
O
O
O
(R)
Et
(S)
N
N
N
Me
S
Me
Me
N
Cl
(S)
N
O
O
Et
(S)
O
MeO
OMe
OMe
3a
$^1H$, 500 MHz, $CDCl_3$
2.84 0.95 1.70 3.34 3.65 2.29 0.98 0.96 1.53 2.88 17.14 23.82 1.19 1.86 1.54 2.14 2.93 1.63 3.61 1.06 5.88 2.14 3.54 6.40 2.18 3.30
10.5 10.0 9.5 9.0 8.5 8.0 7.5 7.0 6.5 6.0 5.5 5.0 4.5 4.0 3.5 3.0 2.5 2.0 1.5 1.0 0.5 0.0 -0.5
f1 (ppm)

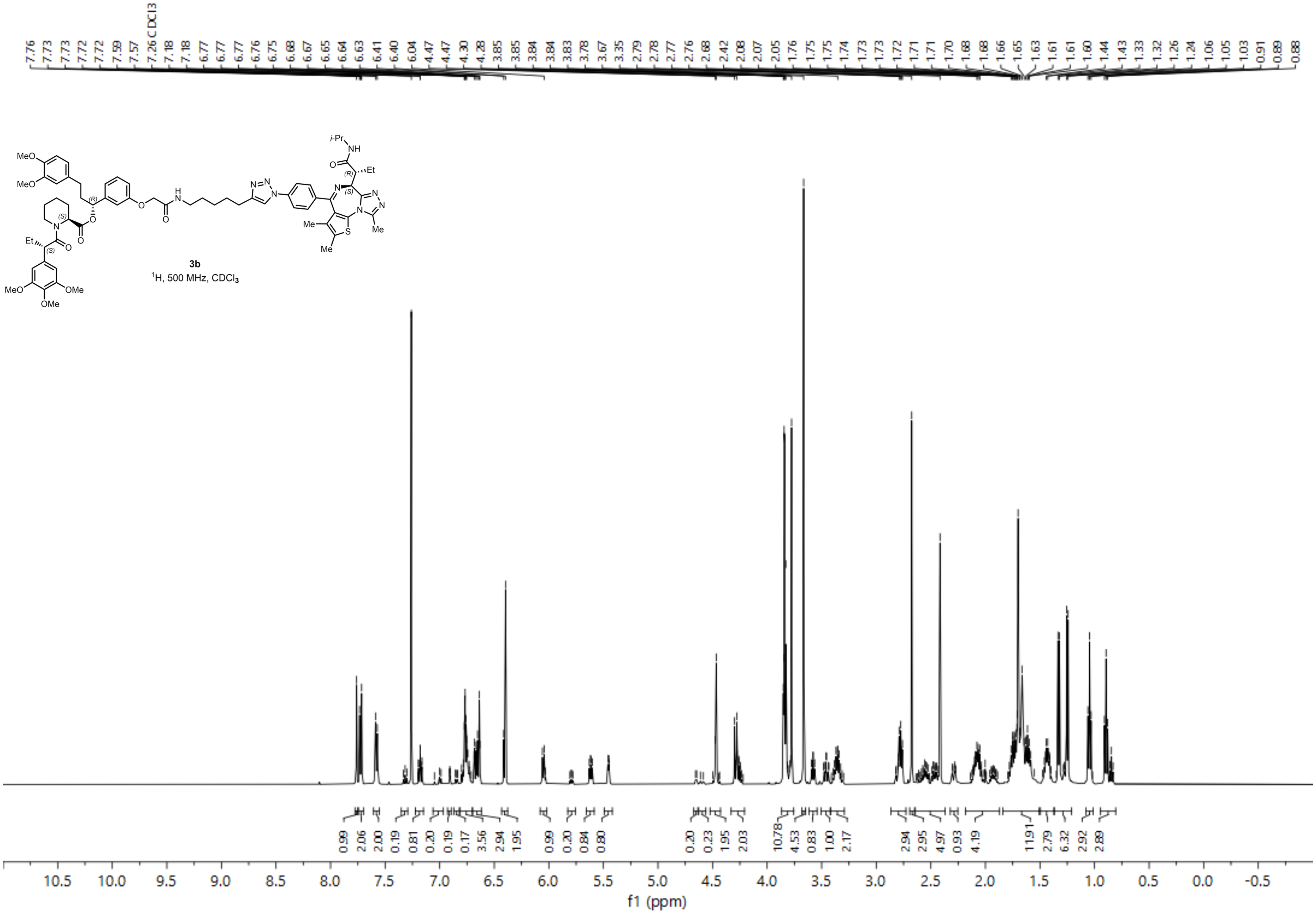

7.76 7.73 7.73 7.72 7.72 7.59 7.57 7.26 CDCl3 7.18 7.18 6.77 6.77 6.77 6.76 6.75 6.68 6.67 6.65 6.64 6.63 6.41 6.40 6.04 4.47 4.47 4.30 4.28 3.85 3.85 3.84 3.84 3.83 3.78 3.67 3.35 2.79 2.78 2.77 2.76 2.68 2.42 2.08 2.07 2.05 1.76 1.75 1.75 1.74 1.73 1.73 1.72 1.71 1.71 1.70 1.68 1.68 1.66 1.65 1.63 1.61 1.61 1.60 1.44 1.43 1.33 1.32 1.26 1.24 1.06 1.05 1.03 0.91 0.89 0.88
MeO
MeO
(R)
O
O
N
(S)
O
O
Et
(S)
MeO
OMe
OMe
O
H
N
N
N
N
i-Pr
NH
O
(R)
Et
N
(S)
N
N
N
S
Me
Me
Me
**3b**
$^1H$, 500 MHz, $CDCl_3$
0.99 2.06 2.00 0.19 0.81 0.20 0.19 0.17 3.56 2.94 1.95 0.99 0.20 0.84 0.80 0.20 0.23 1.95 2.03 10.78 4.53 0.83 1.00 2.17 2.94 2.95 4.97 0.93 4.19 11.91 2.79 6.32 2.92 2.89
10.5 10.0 9.5 9.0 8.5 8.0 7.5 7.0 6.5 6.0 5.5 5.0 4.5 4.0 3.5 3.0 2.5 2.0 1.5 1.0 0.5 0.0 -0.5
f1 (ppm)

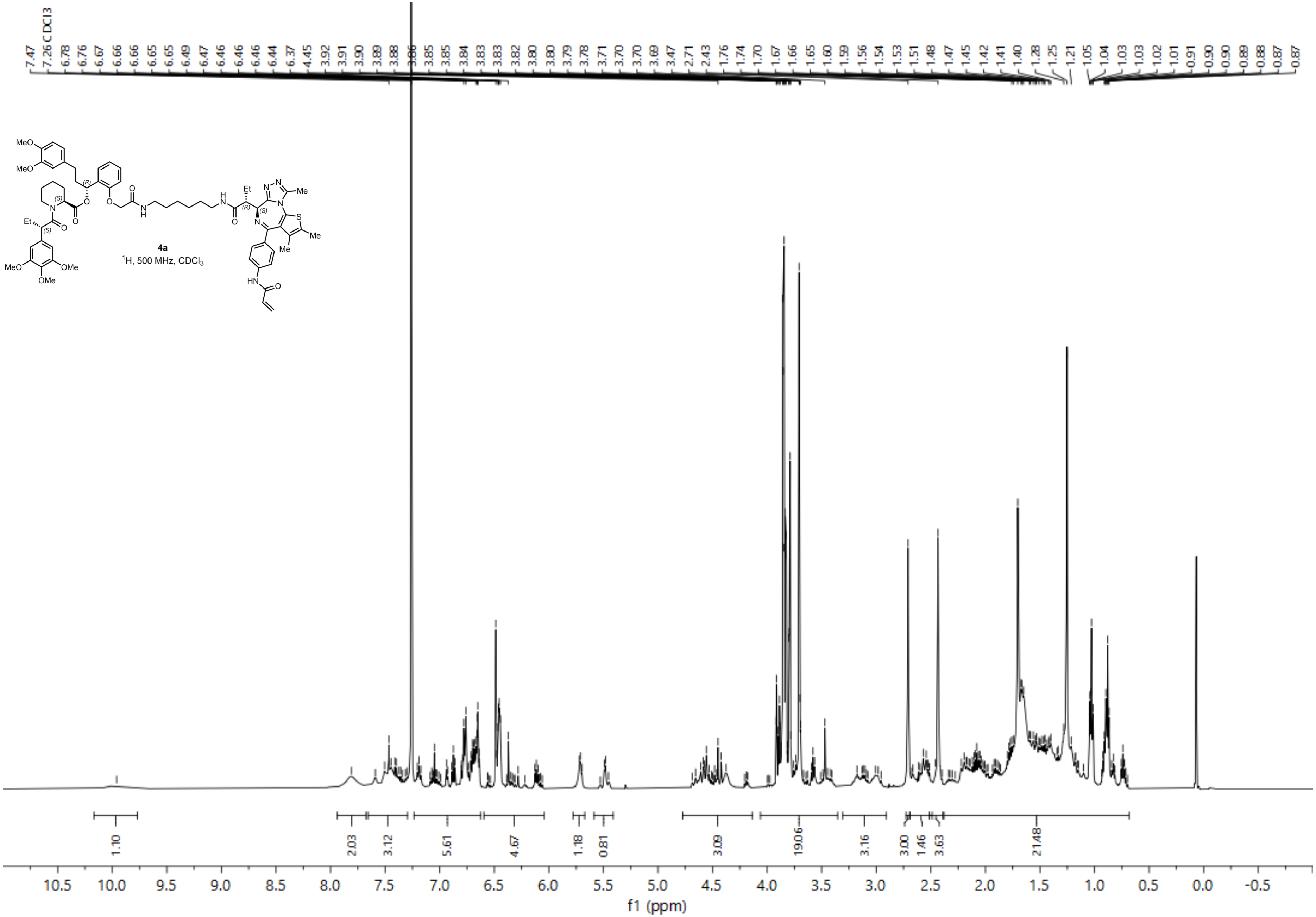

7.47
7.26 CDCl3
6.78
6.76
6.67
6.66
6.66
6.65
6.65
6.49
6.47
6.46
6.46
6.46
6.44
6.37
4.45
3.92
3.91
3.90
3.89
3.88
3.86
3.85
3.85
3.84
3.83
3.83
3.82
3.80
3.80
3.79
3.78
3.71
3.70
3.70
3.69
3.47
2.71
2.43
1.76
1.74
1.70
1.67
1.66
1.65
1.60
1.59
1.56
1.54
1.53
1.51
1.48
1.47
1.45
1.42
1.41
1.40
1.28
1.25
1.21
1.05
1.04
1.03
1.03
1.02
1.01
0.91
0.90
0.90
0.89
0.88
0.87
0.87
MeO
MeO
(R)
(S)
N
O
O
O
O
Et
(S)
MeO
OMe
OMe
O
N
H
H
N
O
Et
(R)
(S)
N
N
N
Me
N
S
Me
Me
HN
O
**4a**
$^1H$, 500 MHz, $CDCl_3$
1.10
2.03
3.12
5.61
4.67
1.18
0.81
3.09
19.06
3.16
3.00
1.46
3.63
21.48
10.5 10.0 9.5 9.0 8.5 8.0 7.5 7.0 6.5 6.0 5.5 5.0 4.5 4.0 3.5 3.0 2.5 2.0 1.5 1.0 0.5 0.0 -0.5
f1 (ppm)

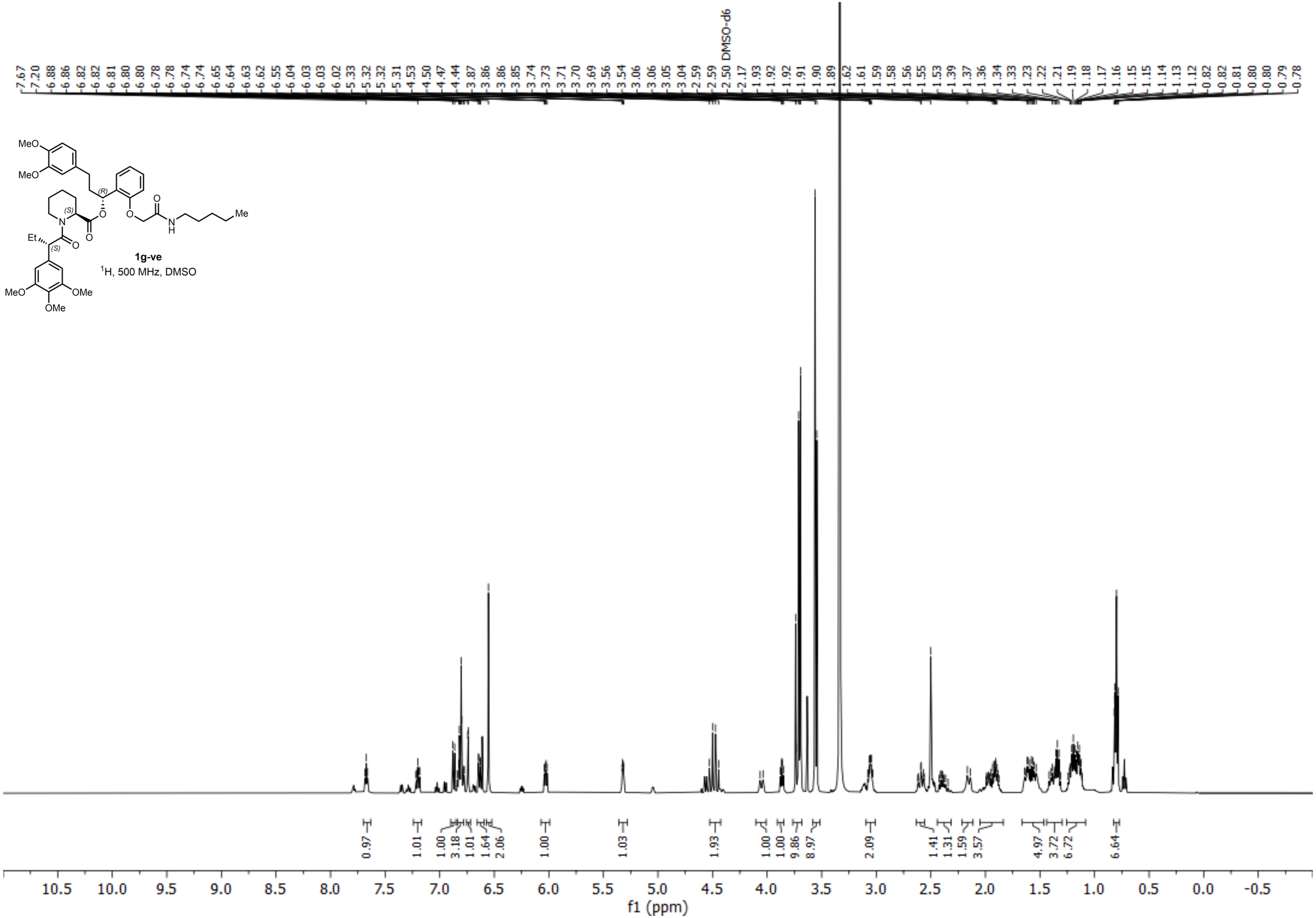

**1g-ve**

$^{1}H$, 500 MHz, DMSO

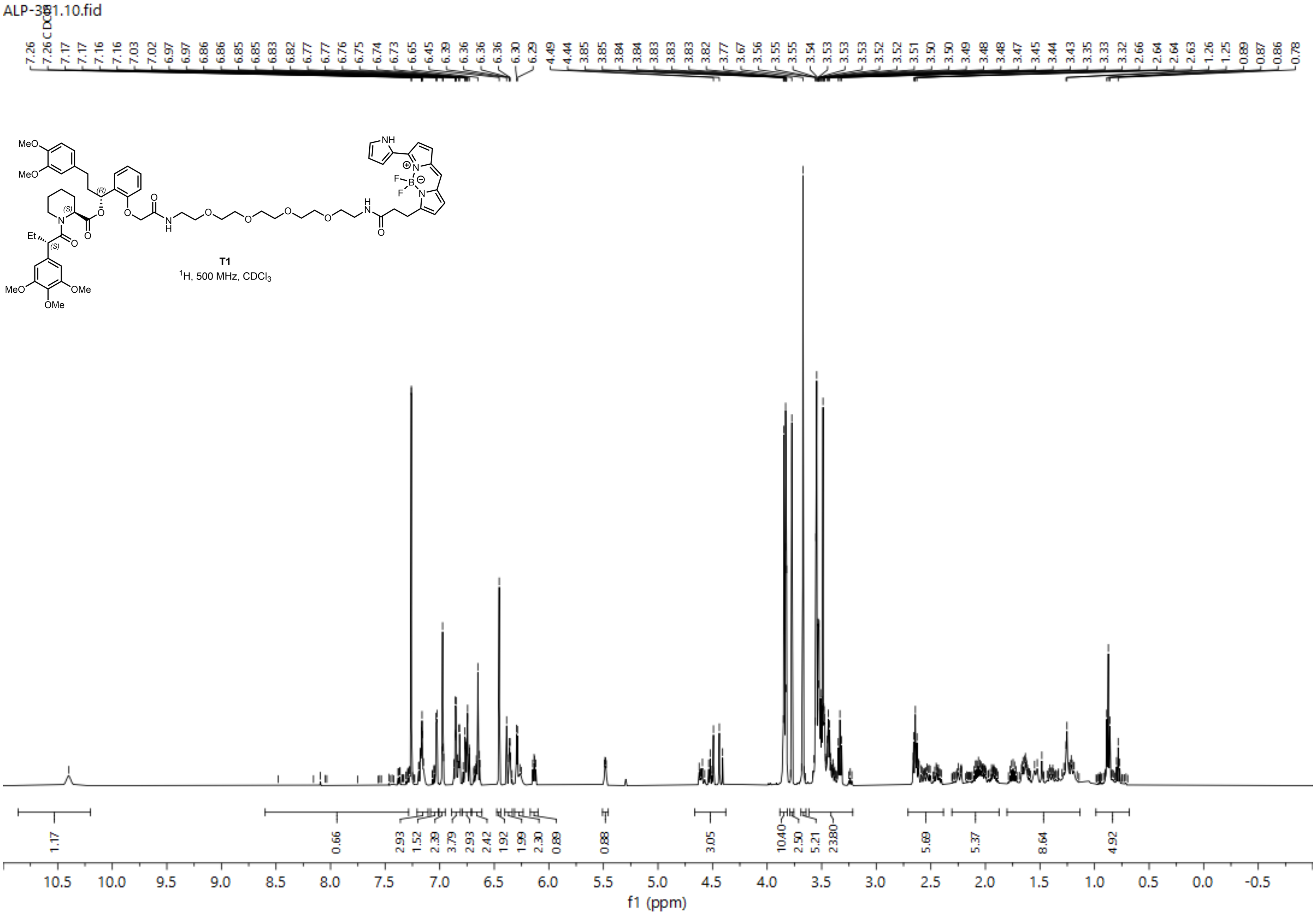

ALP-3[illegible]1.10.fid
7.26
7.26 CDCl3
7.17
7.17
7.16
7.16
7.03
7.02
6.97
6.97
6.86
6.86
6.85
6.85
6.83
6.82
6.77
6.77
6.76
6.75
6.74
6.73
6.65
6.45
6.39
6.36
6.36
6.36
6.30
6.29
4.49
4.44
3.85
3.85
3.84
3.84
3.83
3.83
3.83
3.82
3.77
3.67
3.56
3.55
3.55
3.54
3.53
3.53
3.53
3.52
3.52
3.51
3.50
3.50
3.49
3.48
3.48
3.47
3.45
3.44
3.43
3.35
3.33
3.32
2.66
2.64
2.64
2.63
1.26
1.25
0.89
0.87
0.86
0.78
MeO
MeO
(R)
(S)
N
O
O
O
O
N
H
O
O
O
O
H
N
O
NH
N
⊕
F
F
B
⊖
N
Et
(S)
O
MeO
OMe
OMe
**T1**
$^1H$, 500 MHz, $CDCl_3$
1.17
0.66
2.93
1.52
2.39
3.79
2.93
2.42
1.92
1.99
2.30
0.89
0.88
3.05
10.40
2.50
5.21
23.80
5.69
5.37
8.64
4.92
10.5
10.0
9.5
9.0
8.5
8.0
7.5
7.0
6.5
6.0
5.5
5.0
4.5
4.0
3.5
3.0
2.5
2.0
1.5
1.0
0.5
0.0
-0.5
f1 (ppm)
